# Population mean can stabilize away from the selection optimum when offspring variance scales with parental traits

**DOI:** 10.64898/2026.12.16.774497

**Authors:** Matěj Jirout, Petr Tureček

**Author notes:** Corresponding author (M. Jirout). Department of Zoology, Stockholm University, SciLifeLab, Tomtebodavägen 23A, 171 65 Solna, Sweden (Matěj Jirout).

## Abstract

Typically evolutionary biology assumes offspring variance to be constant across different parental pairs. In cultural evolution, this assumption is violated by Weber’s psychophysical law, which states that perception error increases with stimulus magnitude; in biological evolution, it can be disrupted when the effects of alleles determining a given trait do not sum but multiply. In both cases, offspring variance increases with the mean trait value of the parents (or sources of inspiration in social transmission). To characterize the evolutionary dynamics under these conditions within a continuous inheritance model, we utilized individual-based simulations and a continuous mathematical model. We find that, at equilibrium, the trait distribution within the population is skewed, and location statistics, such as the mean or median, deviate from the selection optimum. In addition, even in this simple model, the trait value that maximizes an individual’s long-term number of descendants can differ from the one preferred by selection within a single generation. Similar phenomena occur even with constant variance if the adaptive landscape is skewed. Our results emphasize that the evolutionary outcome is always determined by the interaction between selection and reproduction and cannot be predicted from either component alone.

**Highlights:**

- Offspring variance proportional to parental traits changes evolutionary dynamics.
- This arises from multiplicative alleles in biology or Weber’s law in culture.
- Short-term selection optima can differ from long-term evolutionary optima.
- Similar discrepancies occur when the adaptive landscape is asymmetric.
- The result of evolution cannot be predicted from selection dynamics alone.

## 1. Introduction

In 1877, Francis Galton published his study on the heredity of the size of sweet pea seeds (*Lathyrus odoratus*), which was one of the first attempts at a quantitative and statistical characterization of the inheritance of quantitative traits. In his paper, Galton stated:

*I was certainly astonished to find the family variability of the produce of the little seeds to be equal to that of the big ones; but so it was, and I thankfully accept the fact; for if it had been otherwise, I cannot imagine, from theoretical considerations, how the typical problem could be solved*. (Galton, 1877)

Galton’s delight arose from the fact that the variability of the offspring remained constant regardless of the size of the parents’ seeds. This observation is not self-evident. In theory, it is possible to consider alternative inheritance mechanisms: the variability of the offspring could be directly proportional to the variability of the parents (parental variability-dependent inheritance, PVDI) (Tureček et al., 2019). Alternatively—and this lies at the core of the present study—offspring variability could depend on the absolute magnitude of the parental traits. In single-parent systems, such as the self-pollinating sweet pea, this would mean that the bigger the parental sead, the larger the variance of offspring. In multi-parent systems, the offspring variance would increase with parental mean (mean proportional variance inheritance, MPVI).

Galton’s empirical findings led to the formulation of a foundational statistical description of continuous trait inheritance. In this non-particulate framework, the phenotypic values of offspring are assumed to be normally distributed around the parental average with a constant variance. Following the rediscovery of Mendel’s laws, R.A. Fisher (1919) unified this continuous view with particulate Mendelian genetics. Fisher demonstrated that constant offspring variance emerges as a limit case when a trait is influenced by a large number of underlying genes, with infinitesimally small effects. Under the assumption that these allelic effects are additive the normal distribution of offspring phenotypes is justified. Purely phenotypic effects that come from another independent normal distribution are then just added to the resulting sum. This concept was recently reformulated in modern mathematical language by Barton et al. (2017), which provides a justification and shows the limitations of the non-particulate approximation of inheritance. This approximation is at the core of classical quantitative genetics methods and heritability estimations, allowing for assumptions such as normal residuals in parent-offspring regressions.

Nevertheless, offspring variance is not universally constant. In biological inheritance, variability frequently scales with phenotypic values. In empirical quantitative genetics, this challenge is conventionally addressed by applying a logarithmic transformation to the measured data (Brown et al., 2003; Chen et al., 2020; Couto Alves et al., 2019; Kim et al., 2015; Stopher et al., 2012; Van Rijn et al., 2007; Vattikuti et al., 2012). From a Mendelian perspective, the log-transformation implies a straightforward mechanistic interpretation: rather than acting additively, the underlying allelic effects multiply (details provided in Supplementary Material 1, ch. 1).

### 1.1. Non-particulate inheritance and Cultural evolution

Non-particulate inheritance (i.e. inheritance of a continuous quantitative trait that cannot be decomposed to effects of discrete particles, alleles or memes), rejected and used only as a statistical assumption by genetics, has proven to be a practical modeling tool in cultural evolution (Boyd and Richerson, 1988; Cavalli-Sforza and Feldman, 1981; Tureček et al., 2019, 2023).

Assuming a trait with values in ℝ, a general version of the non-particulate model of cultural inheritance can be written as:

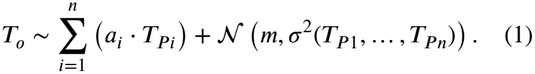

*T*_*o*_ represents the offspring’s trait value, *T*_*Pi*_ denotes the trait value of the *i*-th cultural parent (inspiration source), and *a*_*i*_ signifies the relative importance (weight) of that source, where Σ *a*_*i*_= 1. The second term represents the normally distributed newly arisen variability during cultural transmission, with a systematic shift *m* caused by cultural attraction (biased transformation during transmission, see Sperber (2002) also Hillerová and Tureček (2026)), and a standard deviation modeled as a function of the parental trait values. The exact shape of this function remains an open empirical and theoretical question, which was recently investigated by (Hillerova and Tureček, 2025).

### 1.2. Weber’s law and beyond

One source of variability in cultural evolution stems from perceptual imperfections, which affect both the construction of mental representations and the subsequent production of their pulic counterpars (using the sperberian dichotomy of reciprocal causation in the transmission of culture).

The most well-known and also the oldest result of psychophysics, Weber’s law, states that the *just noticable difference*, the smallest difference between two stimuli that an individual can perceive, scales linearly with the stimulus intensity. Formally:

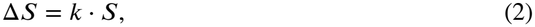

where Δ*S* represents the *just noticable difference* defined as *S*−*S*′ (assuming *S* > *S*′ without loss of generality), *S* and *S*′ denote the magnitudes of the stimuli, and *k* is a coefficient that indicates the constant proportion of the original stimulus magnitude that is required for a change to be perceptible (often referred to as the Weber fraction) (Algom, 2021).

If this holds true, then even the mechanistic copying of a material artifact will be inaccurate. The error of this origin will increase (in absolute terms) with the magnitude of the artifact.

Although human cultural evolution introduced measurements to mitigate perceptual errors, the actual measurement error still scales with the magnitude of the measured quantity. According to Swyt (1992), the measurement error for length Δ*l* can be expressed as:

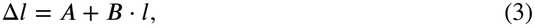

where *A* is the additive error, *B* is the multiplicative error, and *l* is the actual measured length. This formula is identical to Weber’s law with the addition of an absolute constant term.

If one takes into account other sources of variability and, for simplicity, model it following Cavalli-Sforza and Feldman (1981) as a normal distribution, then, according to Weber’s law, it seems reasonable that the standard deviation (*sd*) of the offspring will have a component linearly dependent on the trait values of the cultural parents. Whether this is the case remains an empirical question, much like the validity of Weber’s law, which is known to hold only within a limited range (Algom, 2021), for example, the width of human hair and spiders silk is difficult to distinguish by the naked eye, even that the spider silk is typically ten times thinner (Wikipedia contributors, 2025b,a).

This magnitude-dependent error structure aligns with recent empirical findings by Hillerova and Tureček (2025) on the parametrization of cultural transmission, who analyzed a less general version of Equation 1. Their results demonstrate that applying a logarithmic transformation to trait data substantially improves model performance, providing strong evidence for Weber’s law in cultural transmission. This is analogous to biological contexts, where a log-transformation converts multiplicative allelic effects into additive ones and stabilizes residuals (see Supplementary Material 1, ch. 1). Additionally, the study suggests that an additional term scaling transmission error with parental trait values might be important.

Based on the considerations above, the MPVI inheritance mechanism seems to play an important role in cultural evolution and holds potential relevance for biological inheritance.

This study aims to characterize how this seemingly minor change in inheritance affects the evolutionary process.

### 2. Models design

To investigate the evolutionary dynamics of systems where the offspring variance increases with the magnitude of parental traits, an individual-based simulations was built and investigated following logic of Fig. 1. Subsequently, the process was formalized using probability density functions (PDF) of simulated populations and individuals’ offspring (continuous density-based modeling); this approach effectively simulates the process in an infinite population (a population at the thermodynamic limit). This formalization was then numerically analyzed. Since the evolutionary dynamics in this model are independent of population size (see Fig. 3, panels A-C), both approaches yield identical results (see Supplementary Material 1, ch. 4). Consequently, the remainder of the text focuses on the continuous model.

**Figure 1:**
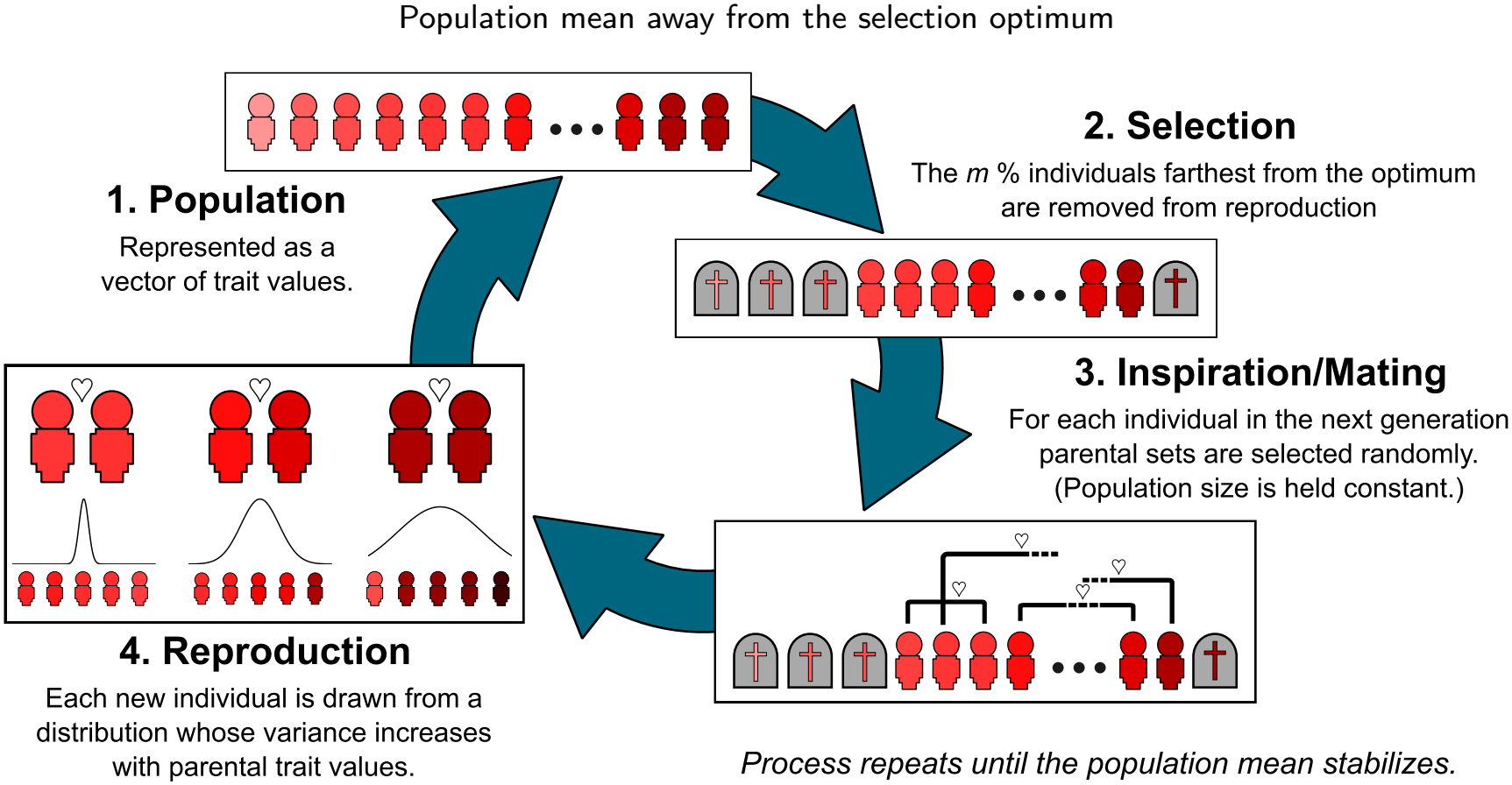
Illustration of the individual-based model. A soft selection scenario is presented; Step 2 can be replaced with different selection scenarios (see Table 1). Although the continuous density-based model is formalized differently, the evolutionary process follows the exact same logic.

**Figure 2:**
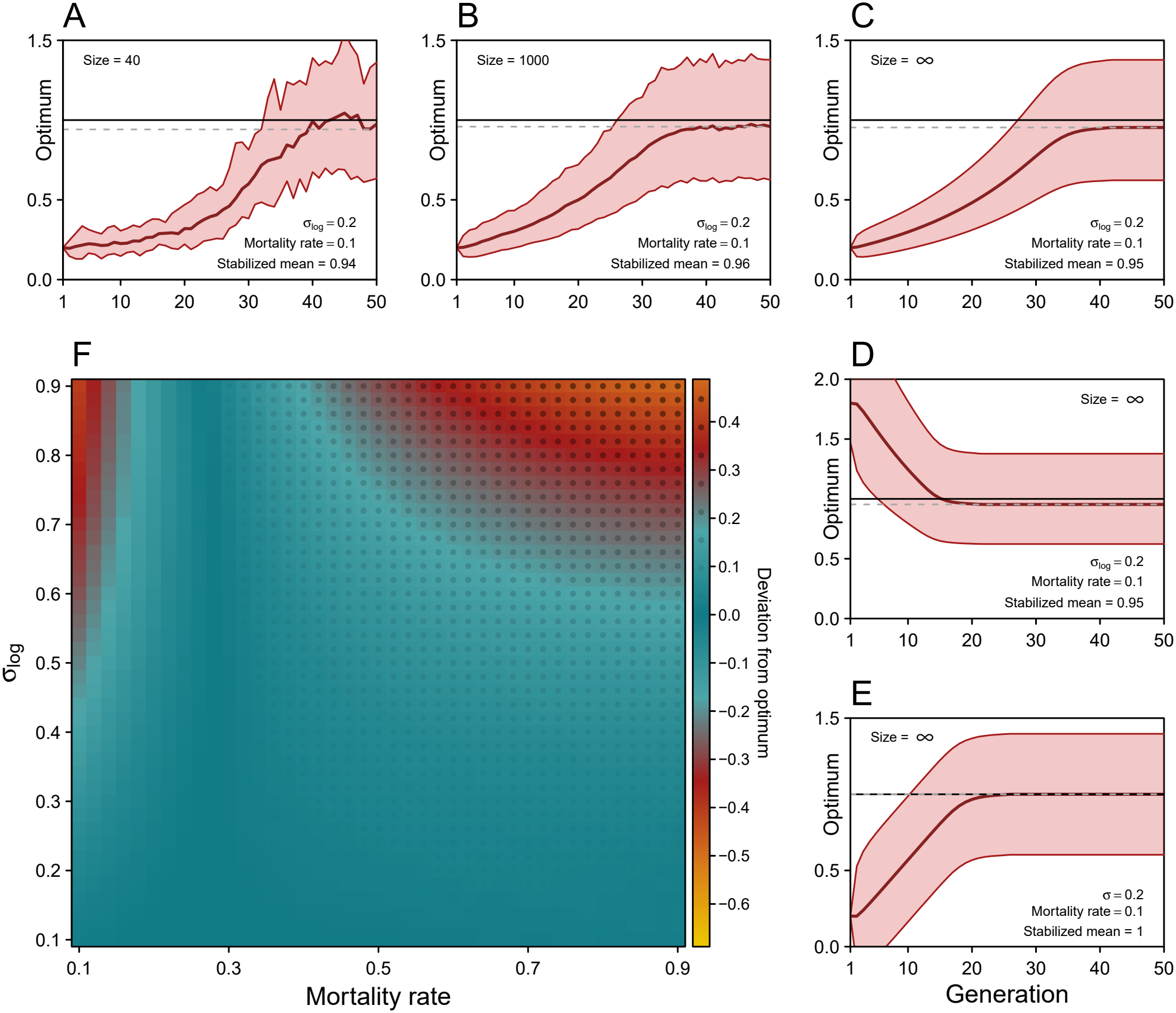
Evolutionary dynamics when offspring variance increases with parental mean. Panels **A** to **E** show the evolution of a quantitative trait (*y*-axis) over 50 generations (*x*-axis). The dark red line represents the population mean, the red area contains 90% of individuals closest to the mean, the gray dashed line shows the mean of the stabilized population, and the black horizontal line shows the trait value favored by selection. Panels **A–D** show the evolution of a trait inherited under the Galton-Pearson (Fisher’s infinitesimal) model on a logarithmic scale. In this case, the response to selection increases with the trait value, and the population mean does not stabilize at the value favored by selection. Deviations from the selection optimum for various combinations of selection strength (mortality rate) and the offspring variance parameter (*σ*_log_) are depicted in panel **F**, where dotted regions distinguish positive deviations from negative ones (as the color scale is symmetrical). Higher *σ*_log_ is associated with larger deviations; for a low mortality rate, deviations tend to be negative, whereas for a high mortality rate, they are positive. These deviations are consistent whether the population approaches the optimum from lower or higher trait values (compare **C** and **D**). These properties can be compared to the canonical Galton-Pearson model with similar parameters showed in panel **E**, where the response to selection is constant and the population stabilizes perfectly at the selection optimum. Panels **A–C** show the invariance of the evolutionary process to population size and the correspondence between results obtained by individual-based models (**A, B, F**) and continuous density-based models (**C–D**, effectively infinite population). In all presented panels, soft truncation selection was used.

**Figure 3:**
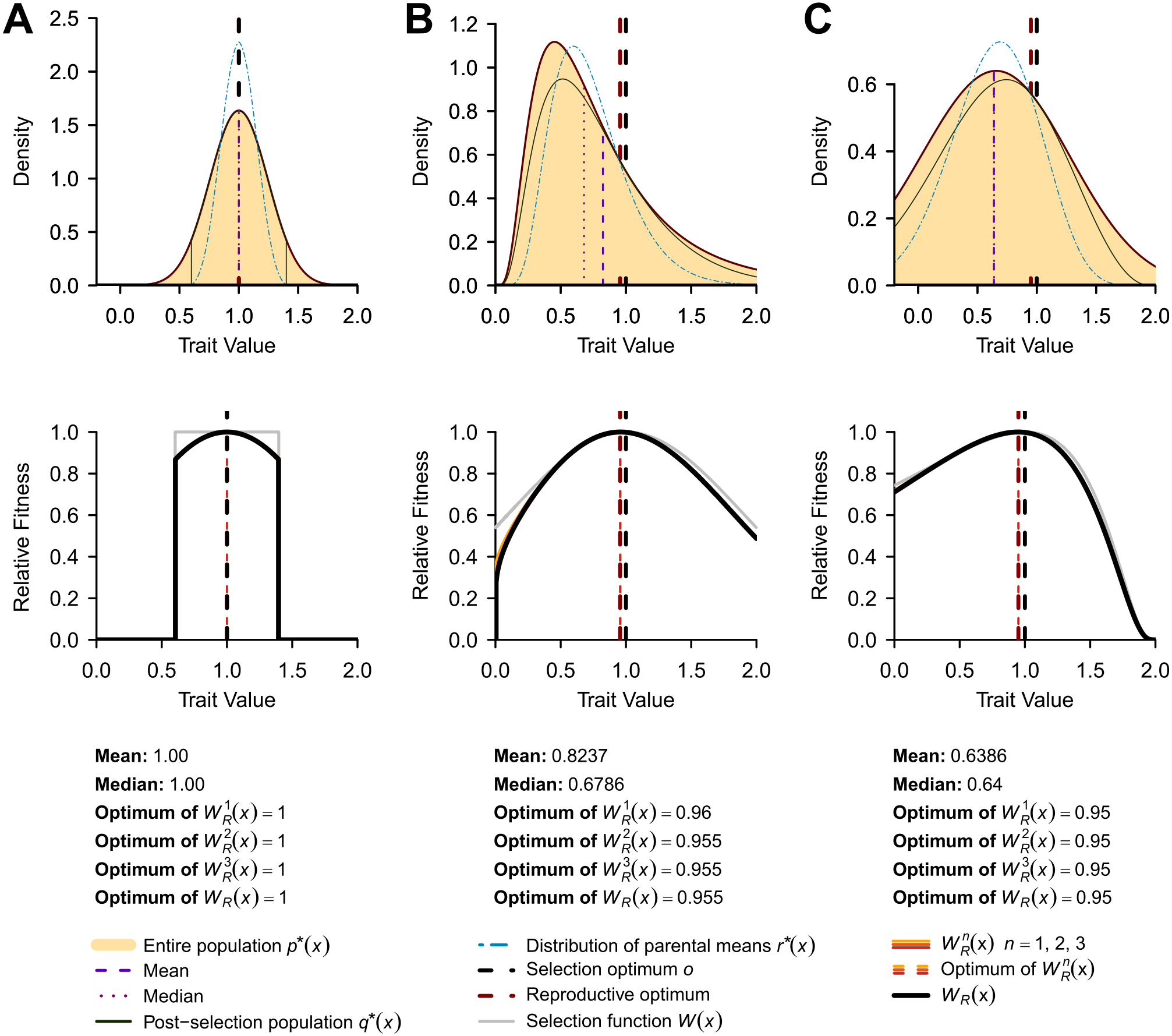
Analysis of equilibrial population distribution and reproductive fitness. The first row of panels depicts the equilibrial population distribution (yellow area) with its mean (vertical purple dashed line) and median (vertical red dotted line), the post-selection distribution (thin black line), and the distribution of parental pair means (blue dash-dotted line). The thick black dashed line represents the trait value favored by selection, and the similar red dashed line represents the trait value optimal for long-term reproductive success. Detailed fitness analyses are presented in the second row. The gray line represents the strength of selection acting on an individual with a given trait value, while the black line depicts long-term reproductive success (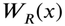). Colored curves and overlapping vertical dashed lines show how the reproductive fitness function (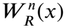) and its optimal phenotype change over subsequent generations (*n* = 1, 2, 3); these values are also explicitly stated below the graphs. Column **A** represents the canonical Galton-Pearson (Fisher infinitesimal, offspring standard deviation *σ* = 0.2) model of reproduction with truncation soft selection (*m* = 0.1), where all optima are perfectly aligned with the population summary statistics. Column **B** depicts the Galton-Pearson model on a logarithmic scale (*σ*_log_ = 0.5) with symmetrical Gaussian selection (*ω* = 0.9). It can be seen that the trait value preferred by selection differs from the one optimal for long-term reproduction; furthermore, the trait value with the maximal number of offspring in a given generation slightly changes. A similar, yet weaker, effect can be observed in column **C**, where the variance of offspring is constant (*σ* = 0.5) as in case **A**, but the fitness landscape is skewed (*ω*_log_ = 0.9).

**Figure 4:**
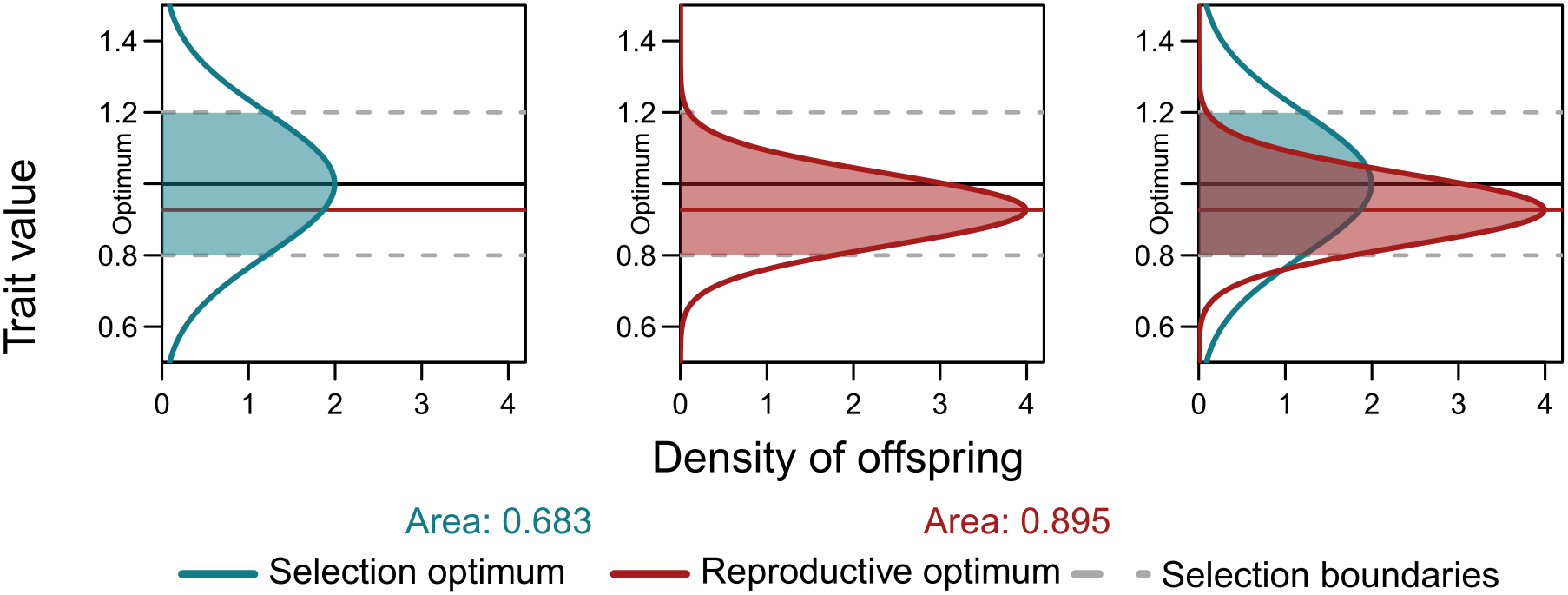
Illustration of the trade-off between being at the optimum and offspring variance. Offspring variance is a trait that is always under selection—for an individual with the optimal trait, in stable conditions, it is beneficial to have all offspring with optimal values. This drives trade-off dynamics when offspring variance increases with the trait value. The proportion of reproducing offspring can be represented as the area bounded by the offspring density curve (blue and red curves) and the selection boundaries (dashed gray lines, in the case of truncation selection). The figure illustrates that this area can be larger when the parental mean is not at the selection optimum (black horizontal line), but lower where offspring variance is smaller (red horizontal line). The left panel represents the density of offspring of parents with their mean at the selection optimum, and the middle one represents the offspring density of a parental pair with a lower mean, and therefore lower variance. In the right panel, these two distributions are overlapped to visually show that the red area is larger. Distribution parameters were chosen arbitrarily for illustrative purposes.

Comprehensive details regarding the simulation architecture, mathematical formalizations, fitness analysis, and numerical discretization schemes are provided in Supplementary Material 1, ch. 2 and 3.

**Table 1.** Overview of selection functions, their principles, and key parameters.

| **Selection type** | **Mechanism Description** | **Parameters** | **Illustration** |
|---|---|---|---|
| Soft selection | *m* % of individuals with trait values furthest from the optimum *o* are removed from reproduction. The rest have an equal probability of being chosen as a parent in a randomly drawn parental set of a next generation individual. | *m* (mortality)<br>*o* (optimum) | optimum<br>100 – *m* % |
| Gaussian fitness | Each individual is assigned a reproduction probability based on a Gaussian curve centered around the optimum *o* with the standard deviation *ω* determining the strength of selection. A smaller means stronger selection. | *ω* (*sd*)<br>*o* (optimum) | optimum<br>ω |
| Log-normal fitness | Each individual is assigned a reproduction probability based on the PDF of a log-normal distribution with its mode at *o*. The scale parameter, *ω*<sub>log</sub>, controls the selection strength and the level of skewness. This selection function can be applied as right- or left-skewed (mirrored around *o*). | *ω*<sub>log</sub> (scale)<br>*o* (optimum) | optimum<br>ω<sub>log</sub> |

Our model can be schematically written as follows (see also Fig. 1):

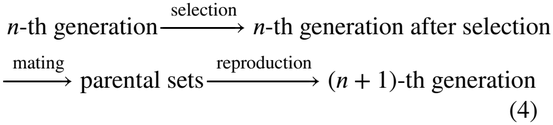

This schematic view can be easily translated to the mathematical language of functions:

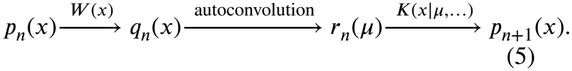

Here, *p*_*n*_(*x*) represents the population density function, which assigns a probability density to the trait value *x* in the *n*-th generation. The rest of the diagram formalize how subsequent population *p*_*n*+1_ is produces is explained in the following two sections. The next generation is produced by three distinct mathematical steps:

### 2.1. Selection

Selection is represented by a fitness function *W* (*x*), which assigns a relative probability of reproduction (or survival) to an individual with a trait value *x*. Therefore, *W* (*x*) ∈ [0, ∞) for all *x* ∈ ℝ. In the case of stabilizing selection, there exists an optimal trait value *x*^∗^ such that *W* (*x*^∗^) = max *W* (*x*) < ∞. Applying selection equates to weighting the initial population density *p*_*n*_(*x*) by the fitness function *W* (*x*), producing after selection the unnormalized density function *q*_*n*_(*x*). The chosen selection functions are detailed in Table 1.

### 2.2. Inspiration/Mating

During the inspiration process, parental sets (i.e. sets of role models in the context of cultural transmission) are formed. Random pairing and equal parental influence are employed as a baseline null model to maintain a straightforward interpretation of the evolutionary outcomes. In our model, the only information taken from the parental sets is their mean (in the presented case the geometric mean, see next paragraph). The distribution of the means of parental sets *r*_*n*_(*x*), under the assumption of random mating, can be achieved by the autoconvolution of the after-selection population’s unnormalized density function *q*_*n*_(*x*) with proper scaling.

### 2.3. Reproduction

The dependence of offspring variance on the (arithmetic or geometric) mean of the parents occurs during the reproduction step, making it the most specific part of our model. Each parental set has its own probability distribution of offspring. The classical Galton-Pearson model assumes that the trait value of the offspring, *T*_*o*_, is normally distributed around the parental arithmetic mean *µ* with a constant variance *σ*^2^:

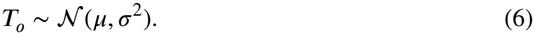

The most reasonable way to introduce the dependency of offspring variance on the magnitude of parental trait values is to assume that the logarithm of offspring trait values, ln *T*_*o*_, is normally distributed around the arithmetic mean of the logarithms of parental values, *µ*_log_, with a constant variance 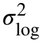 :

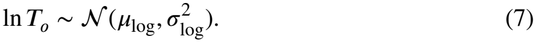

This specific parametrization of MDVI is effectively Galton-Pearson on logarithmic scale (GP-log), and we refer to it accordingly. This relationship inherently introduces a linear dependency between offspring variance and the magnitude of parental trait values, consistent with Weber’s law and the multiplicative effects of alleles (a formal derivation is provided in Supplementary Material 1, together with alternative reproduction scenarios, their corresponding outcomes, and the argumentation for why the presented scenario is the most reasonable one).

Equation 7 defines the reproduction kernel *K*(*x* ∣ *µ*_log_, *σ*_log_). The population PDF *p*_*n*+1_(*x*) can then be obtained by integrating the properly weighted offspring PDFs over all parental means. This composition is formally expressed, for a kernel derived from Equation 6, as the integral:

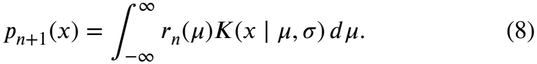

An analogous formulation applies to the model with a constant variance on a logarithmic scale, provided that the trait values are log-transformed prior to the mating and reproduction steps, and subsequently transformed back to the original scale.

An equilibrial population PDF *p*^∗^(*x*) is defined as a PDF that, after one round of the described evolutionary process, produces again *p*^∗^(*x*). If the sequence of functions {*p*_*n*_(*x*)} converges point-wise, then lim_*n*→∞_ *p*_*n*_(*x*) = *p*^∗^(*x*).

### 2.4. Fitness Analysis

Once the equilibrium population PDF *p*^∗^(*x*) is obtained, the progeny lineage of an individual with a fixed trait value *x*_ind_ can be computed. The process follows exactly the same logic as described above. The only difference lies in the mating step, where the parental means are produced by mating either the initial individual orthe distribution of their subsequent progeny with the equilibrium population. By tracking the selection acting on this lineage across generations, we can formalize the generational change in the relative abundance of the progeny (Δ_*n*_*W*) and define the reproductive fitness in the *n*-th generation as:

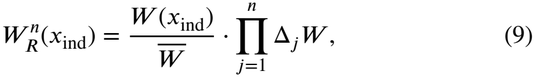

where *W* (*x*_ind_) is the probability of an individual with trait value *x*_ind_ becoming a parent, and 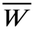 is the mean population fitness. The long-term relative contribution of a specific phenotype to the equilibrium population is then captured by the limit value:

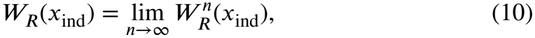

which we term the *multi-generational reproductive relative fitness* (MGRF).

### 2.5. Numerical Approximation

Since finding exact analytical solutions for the continuous processes described above is generally intractable, a numerical algorithm was developed in the programming language R to compute both the evolutionary dynamics and the subsequent fitness analysis. The continuous infinite framework was discretized using numerical integration techniques, allowing for the iterative approximation of the population’s equilibrium state *p*^∗^(*x*) as well as the tracking of specific progeny lineages to determine long-term fitness values across different trait values.

## 3. Results

*Evolutionary Dynamics* Similarly to evolution under the Galton-Pearson model, the evolutionary dynamics are independent of population size (Fig. 3, panels A–C) and yield a highly deterministic outcome even in finite populations. However, a major difference lies in the trajectory of adaptation. While the constant variance in the Galton-Pearson model leads to a linear adaptive trajectory over time under directional selection, the MPVI mechanism causes the response to selection to scale with the trait value. Consequently, this amplification leads to an exponential rate of adaptation under directional soft selection (a detailed derivation is provided in Supplementary Material 1, ch. 4.2; see also Fig. 3). Analogs of all presented figures across investigated scenarios and a wide range of parameter combinations are provided in Supplementary Material 2.

The most puzzling difference emerges in the equilibrium state. Under the Galton-Pearson model with a symmetric selection function (such as soft selection or Gaussian fitness), the adapted population stabilizes with its mean exactly at the selection optimum, exhibiting a perfectly symmetric distribution around it (Fig. 3, panel C). In contrast, when offspring variance increases with parental trait values, the equilibrium population mean is frequently shifted away from the selection optimum, either above or below (see Fig. 3, panel F), and the equilibrium distribution becomes heavily right-skewed (see Fig. 3, panel B). Interestingly, an equilibrium population produced by Galton-Pearson inheritance exhibits similar qualities when the adaptive landscape is asymmetric around the optimum (Fig. 3, panel C).

Analogs of Fig. 3 (panel F) and Fig. 3 across investigated scenarios and a wide range of parameter combinations, along with detailed comparisons of equilibrium population distributions between the individual-based and continuous models, are provided in Supplementary Material 2. Evolutionary trajectories for arbitrary parameter settings can be generated using the demonstration code available in our Open Science Framework repository (see Data Availability).

*Fitness analysis* While positive deviations of the population mean from the selection optimum can be explained by the skewness of the distribution, negative deviations have a clear adaptive explanation. For an individual with a trait value at the selection optimum, it is evolutionarily advantageous to minimize offspring variance, thereby ensuring that the progeny remains as close to the optimum as possible. The strict relationship between offspring variance and the trait value in our model necessitates a trade-off between maintaining the optimal trait value and reducing offspring dispersion. This trade-off for uniparental inheritance is illustrated in Fig. 3. Optimizing this trade-off maximizes the number of grand-offspring individuals. Under biparental (or multiparental) inheritance, the optimal trait value depends fundamentally on the distribution of the entire population. Crucially, the trait value that maximizes the number of descendants can shift depending on whether one looks at the second, third, or subsequent generations. These multi-generational considerations directly motivate the formalization of the MGRF presented above.

Fitness analysis of equilibrial population (row 2 of Fig 3) showed, that within Galton-Pearson model under symmetrical selection function the optimum of the selection function perfectly match with optima for all sub-sequential generations as expected. When the selection function was skewed, the MGRF is slightly shifted to the heavy tail. This shift increase with the skewness of the selection function. The number of grandchildren however almost completly explain long term evolutionary success. The MGRF in GP-log is generally lower (or the same within approximation grid). The discrepancy between the selection optimum and the MGRF scales positively with the variance parameter *σ*_log_ and decreases with selection strength, indicating that weaker selection pressure allows for a greater deviation from the optimum. This can be interpreted simply as that the weaker selection allows bigger discrepancy. Intuitively, if strong selection removes any individual deviating from the optimum by more than 0.1 units, the resulting discrepancy is strictly bounded by this threshold; a broader selection boundary naturally permits larger deviations. In this log-scale scenario, the number of grand-offspring still accounts for the majority of long-term evolutionary success; however, unlike in the standard Galton-Pearson model under skewed selection, fitness differences in subsequent generations remain noticeable.

An important finding is that none of the standard summary statistics—such as the arithmetic mean, geometric mean, median, or mode—generally match any of the theoretical optima. The only exception occurs under classical Galton-Pearson inheritance with a symmetric selection function, where all these statistics align perfectly with the only evolutionary optimum.

## 4. Discussion

Over a century and a half ago, F. Galton was pleased with his finding that the variance in seed weight of sweet peas is constant across all parental sizes (Galton, 1877), which made the analysis of first inheritance models simple. This study utilizes contemporary computational power to characterize the evolution of systems where offspring variability depends on the magnitude of parental traits within a non-particulate inheritance framework. We demonstrate that this small and often theoretically justified twist produces evolutionary dynamics distinct from the canonical Galton-Pearson model. Specifically, adaptation accelerates with higher trait values, and populations stabilize at skewed equilibrium distributions with a heavy right tail and the population mean different from selection optimum. For scenarios with high relative offspring variance and weak selection, for instance, the mean lies below the optimum. This demonstrates that the outcome of evolution cannot be predicted strictly from the topology of the adaptive landscape; rather, the specific mechanism of inheritance and selection play a fundamentally equal role in shaping the evolutionary dynamics and the final population equilibrium.

These results, together with theoretical considerations, have led to the formalization of multi-generational fitness, which highlights a fundamental discrepancy between the selection (phenotypic) optimum and the optimum in terms of the long-term size of the progeny.

### 4.1. Cultural evolution implications

The primary motivation for our theoretical framework lies in its practical application to the non-particulate modeling of cultural transmission. When investigating MPVI, the formalization fundamentally depends on the mathematical nature of the cultural trait under consideration, specifically whether it operates on a ratio scale or an interval scale.

For ratio-scale traits—which possess a strictly meaningful, absolute zero (such as artifact dimensions, e.g. spear length)—the classical Galton-Pearson model on logarithmic scale emerges as the most adequate framework. It directly mirrors the psychophysical mechanics of Weber’s law, where transmission errors naturally scale with intensity. Attempts to model ratio traits using alternative setups, such as a direct log-normal formulation with directly controlled variance, face severe parameterization artifacts (see Supplementary Material 1, ch. 4, 5 and 8).

Conversely, for interval-scale traits—which lack an absolute zero but possess a meaningful reference center—the standard normal distribution remains appropriate. One such conceptual scenario with a theoretically meaningful zero center is the position on a political compass. Under an MPVI framework, one could hypothesize that extreme cultural parents inspire greater offspring variance (either pushing offspring further to the extremes or causing a regression to the neutral center), while the political center produces very tight, low-variance transmission^2^. Yet, this apparent MPVI dynamic could easily be an effect generated by PVDI dynamics. Since the number of cultural parents (peers, inspirational sources) can be enormous and parental contributions are unequal, an extreme individual might be influenced by a few highly extreme inspirational sources mixed with an enormous number of much less influential sources from the near-zero region. This mixture produces a high “weighted variance” within the cultural parental set. Under PVDI, this directly translates to high offspring variance for such a parental set. Conversely, if an individual’s primary inspirational sources—along with the vast majority of their minor background influences—are concentrated near the neutral center, the “weighted variance” of their cultural parental set remains small, producing low variance in their cultural progeny.

This demonstrates that MPVI and PVDI inheritance can easily mask each other if the majority of individuals are near zero and weighted multi-parental inheritance—which is probably the most common case in cultural evolution—is assumed. This theoretical masking effect directly mirrors the empirical difficulties encountered in real-world data analysis. For instance, recent empirical work by Hillerova and Tureček (2025) underscores that statistically distinguishing a constant variance term from a weak magnitude-dependent effect proves to be highly difficult. Consequently, together with the logical problem with the application of Weber’s law to interval scales, parametrization of MPVI, by normal distribution with linearly increasing *sd* with the trait values is likely of limited practical use for empirical cultural modeling, unlike the GP-log parametrization of MVPI.

The empirical difficulty of distinguishing between PVDI and MPVI (e.g GP-log) dynamics—especially under a condition where the majority of individuals are clustered near zero, as illustrated by the political compass example above— makes the possibility of distinguishing them based on their emergent populational implications particularly compelling. This is because the evolutionary dynamics of these systems are fundamentally distinct. The differences could hardly be greater. In the case of PVDI, population size plays a crucial role, influencing the speed of adaptation and even the probability that adaptation will occur at all. In the limiting case of an infinite population, the trajectory of adaptation is strictly exponential across all models. However, in finite populations, PVDI loses this exponential dynamic as it becomes heavily dependent on stochasticity, whereas the exponential adaptation in MVPI is invariant to population size. The evolutionary outcomes are also markedly different: evolution under PVDI results in a uniform population exactly at the optimum, provided that the evolutionary process is successful. Alternatively, the population may experience variance explosion or complete variance loss, which are typical outcomes for certain regions of the parameter space (Tureček et al., 2019). In contrast MPVI produce an asymmetric distribution, with the mean and median at different positions than either the selection optimum or the optimum in terms of reproducing offspring.

Beyond the mechanics of inheritance, selection is as fundamental as reproduction—or, in this context, cultural transmission. However, the specific shapes of the selection functions employed in this work remain strictly speculative. The actual fitness landscape could follow a Gaussian, log-normal, or classical soft selection curve, or it could take the form of any arbitrary function shaped by cultural attraction, cognitive biases, and selective processes operating at the level of public representations. The exact topology of the fitness landscape is an empirical question that must be addressed separately for different cultural traits. While integrating cultural attraction and selection within a single formal model is mathematically straightforward, systematic efforts to acquire empirical data that would allow for disentangling their respective contributions are currently missing. However, this distinction is essential for the purposes of modeling cultural evolution.

Another promising direction for future research—shared with biological evolution—is to relax the assumption of random mating. Incorporating such dynamics would yield a significantly more nuanced and realistic representation of multi-parental inheritance. Introducing non-random (e.g., assortative) mating would likely alter multigenerational reproductive fitness, since the mating potential of offspring would depend on their specific phenotype. This implementation, however, presents a significant challenge: the current formal framework for defining multigenerational fitness relies on a continuous formalism that cannot be straightforwardly generalized to accommodate assortative (or disassortative) mating. In the cultural context, it would be particularly interesting to link this dynamic to the unequal weighting of parental influences (see Equation 1). If such a system were formalized and simulated, it could provide critical theoretical insights for distinguishing between PVDI, MPVI, and Galton-Pearson dynamics. This is especially relevant given the confounding issues discussed above, which make these inheritance mechanisms incredibly difficult to decouple using empirical data alone.

### 4.2. General evolutionary implications

The investigated models highlight several general properties of evolutionary systems. First, our findings underscore that even the simplest adaptive landscapes can produce highly distinct evolutionary dynamics—differing in the speed and acceleration of adaptation, as well as the final equilibrium state—following seemingly minor changes in the reproduction mechanism or a scale mismatch between selection and reproduction. Furthermore, the models demonstrate how non-symmetrical, skewed adaptive landscapes lead to fundamentally distinct outcomes. Specifically, within skewed fitness landscapes, the optimum in terms of long-term reproductive success is slightly shifted away from the selection (phenotypic) optimum and towards the heavy tail (Fig. 3, panel C).

A highly similar effect has been documented in the context of ectothermic thermo-regulation. Empirical data show that the body temperature preferred by lizards is slightly below their physiologically optimal temperature. Their physiological performance curve increases slowly towards the optimum but suffers a rapid, steep decline immediately above it. Consequently, an individual situated precisely at the physiological optimum risks crossing into a highly detrimental range if the ambient temperature rises even slightly. Conversely, an individual maintaining a temperature slightly below the optimum will experience smaller, less dangerous reductions in physiological function if the temperature fluctuates (Martin and Huey, 2008). Our results perfectly align with this principle, but formally translate it from within-generation physiology to trans-generational evolutionary dynamics.

This principle was previously adapted for phenotypic evolution. Yoshimura and Shields (1987) realized that since even the same genotype leads to different phenotypes in quantitative traits, the fitness of a genotype is determined by the entire distribution of phenotypes it produces. This fundamental distinction between phenotypic and genotypic fitness was later applied to body size analysis (Yoshimura and Shields, 1995) and expanded into a population dynamics framework by Vercken et al. (2012), who provided both a theoretical model and empirical examples. In their study, a continuous population model of individuals with varying phenotypes was developed. The authors showed that in a population with two distinct genotypes, one will eventually completely replace the other, allowing them to define the evolutionarily stable strategy (ESS). This approach elegantly sidestepped the complexities of reproduction, which is the core of our model. Their results, however, were highly similar to ours. The genotype that represents the evolutionarily stable strategy differs depending on the extent of phenotypic variance around a given genotype. Furthermore, the optimal phenotypic (selection) fitness aligns with the genotypic fitness (the weighted fitness of the entire phenotypic distribution produced by that genotype) only in the case of a symmetric fitness landscape and symmetric phenotypic variability (or potentially if the skewnesses of both parameters perfectly compensate each other).

Our findings also underscore the fact that the amount of heritable variability shapes the adaptation process. Previously, it was found that systems with high mutation rates tend to occupy the “flattest” rather than the “highest” hills in an adaptive landscape. This was shown *in silico* using “digital organisms” (Wilke et al., 2001) as well as in viroids (biological subviral pathogenic entities) (Codoñer et al., 2006). Populations with a high mutation rate tend to occupy flatter (less steep) hills in the adaptive landscape because the survival and reproduction rates of their highly dispersed offspring tend to be higher than on higher but steeper hills. Although we examined only adaptive landscapes with a single hill, our results demonstrate that the higher the dispersion of the offspring, the greater the benefit of occupying the less steep regions of the adaptive landscape.

While the preceding paragraphs distinguish between “non-genetic” phenotypic variation and mutation rates, they fundamentally represent two sides of the same coin. The formalism introduced by Vercken et al. (2012) holds even if every genotype has its own arbitrary phenotype distribution; therefore, it is entirely valid to view the phenotypic distribution itself as an inherited genetic property. Furthermore, a genotype in one generation inherently determines the probability distribution of genotypes in the next generation (interacting, in sexually reproducing species, with the genomic distribution of the entire population). These two aspects are naturally intertwined under the non-particulate inheritance framework used in our study. However, despite its conceptual simplicity and mathematical elegance, the reliance on strong assumptions regarding non-particulate inheritance represents a major limitation to the biological applicability of our work. Unlike the classical infinitesimal model described by Barton et al. (2017), our GP-log model lacks a similarly exhaustive theoretical foundation. Nevertheless, the empirical justification for the GP-log inheritance model remains strong, as evidenced by the routine usage of logarithmic transformations in quantitative genetics analysis.

Long-term evolutionary success, as opposed to short-term success, is discussed mainly in the context of stochastic environments (Gillespie, 1977; Frank and Slatkin, 1990; Yoshimura and Clark, 1991; Starrfelt and Kokko, 2012; Haaland et al., 2019). Because our fitness function was time-invariant, our study does not directly address this specific problem; however, it demonstrates that even within a stable adaptive landscape, the scenario in which the optimal phenotype for maximizing the number of progeny differs across generations (Fig. 3, Panel B) can be mediated simply by a change in the inheritance mechanism (e.g., GP-log). On the other hand, our study shows that in a stable environment with reasonable reproduction (Galton-Pearson, GP-log) and selection functions (soft selection, Gaussian fitness function, log-normal fitness function), the number of grandchildren (i.e., the number of reproductively successful offspring) is a better indicator of the evolutionary optimum than just the immediate number of offspring alone. This is conceptually parallel to the core finding from stochastic environment models: a better indicator of long-term fitness is the geometric mean of the number of offspring rather than the arithmetic mean. It is worth noting that this refers to the geometric mean of reproductive output across generations, not to the geometric mean of the final phenotypic distribution within the population.

These findings carry important methodological implications for empirical evolutionary biology: they show that when the symmetry of inheritance or selection is broken, standard summary statistics fail to align with the long-term evolutionary optimum, as well as with the optimal phenotype for an individual. Consequently, even in a stable population, we cannot infer what is favored by selection simply from the population mean. For mathematical biologists and biostatisticians, this underscores the necessity of moving beyond simple summary metrics and examining full population distributions.

## CRediT authorship contribution statement

**Matěj Jirout:** Conceptualization, Methodology, Software, Formal analysis, Investigation, Data curation, Visualization, Writing – original draft, Writing – review & editing. **Petr Tureček:** Conceptualization, Methodology, Resources, Supervision, Validation, Writing – review & editing.

## Data availability

The simulation code, demo scripts that allow to reproduce the figures, and raw simulation data are available in the Open Science Framework (OSF) repository at osf.io/3gdwu

## Acknowledgements

We thank Pavel Payne for his insightful review of the Master’s thesis on which this work is based, Jakub Slavík for valuable comments on the continuous mathematical model, and several colleagues and friends for helpful feedback on earlier versions of the manuscript.

## Declaration of generative AI and AI-assisted technologies in the manuscript preparation process

During the preparation of this work, the authors used OpenAI’s ChatGPT and Google Gemini to improve the readability and language of the manuscript and to assist with coding and L^A^TEX formatting. After using these tools/services, the authors reviewed and edited the content as needed and take full responsibility for the content of the published article.

## Footnotes

2 It should be noted, however, that the Weber principle does not logically apply to such a construct.

## References

Algom, D., 2021. The Weber–Fechner law: A misnomer that persists but that should go away. Psychological Review 128, 757–765. URL: https://doi.apa.org/doi/10.1037/rev0000278, doi:10.1037/rev0000278.

Barton, N., Etheridge, A., Véber, A., 2017. The infinitesimal model: Definition, derivation, and implications. Theoretical Population Biology 118, 50–73. URL: https://linkinghub.elsevier.com/retrieve/pii/S0040580917300886, doi:10.1016/j.tpb.2017.06.001.

Boyd, R., Richerson, P.J., 1988. Culture and the evolutionary process. Paperback ed ed., University of Chicago Press, Chicago.

Brown, W.M., Beck, S.R., Lange, E.M., Davis, C.C., Kay, C.M., Langefeld, C.D., Rich, S.S., 2003. Age-stratified heritability estimation in the Framingham Heart Study families. BMC Genetics 4, S32. URL: https://bmcgenet.biomedcentral.com/articles/10.1186/1471-2156-4-S1-S32, doi:10.1186/1471-2156-4-S1-S32.

Cavalli-Sforza, L.L., Feldman, M.W., 1981. Cultural transmission and evolution: a quantitative approach. Number 16 in Monographs in population biology, Princeton Univ. Press, Princeton, N.J.

Chen, H.H., Petty, L.E., Gamazon, E.R., Wells, Q.S., Below, J.E., 2020. Optimizing Genetic Analyses of Serum Lipids in Longitudinal Data. Circulation Research 127, 1337–1339. URL: https://www.ahajournals.org/doi/10.1161/CIRCRESAHA.120.317569, doi:10.1161/CIRCRESAHA.120.317569.

Codoñer, F.M., Darós, J.A., Solé, R.V., Elena, S.F., 2006. The Fittest versus the Flattest: Experimental Confirmation of the Quasispecies Effect with Subviral Pathogens. PLoS Pathogens 2, e136. URL: https://dx.plos.org/10.1371/journal.ppat.0020136, doi:10.1371/journal.ppat.0020136.

Couto Alves, A., De Silva, N.M.G., Karhunen, V., Sovio, U., Das, S., Taal, H.R., Warrington, N.M., Lewin, A.M., Kaakinen, M., Cousminer, D.L., Thiering, E., Timpson, N.J., Bond, T.A., Lowry, E., Brown, C.D., Estivill, X., Lindi, V., Bradfield, J.P., Geller, F., Speed, D., Coin, L.J.M., Loh, M., Barton, S.J., Beilin, L.J., Bisgaard, H., Bønnelykke, K., Alili, R., Hatoum, I.J., Schramm, K., Cartwright, R., Charles, M.A., Salerno, V., Clément, K., Claringbould, A.A.J., BIOS Consortium, Van Duijn, C.M., Moltchanova, E., Eriksson, J.G., Elks, C., Feenstra, B., Flexeder, C., Franks, S., Frayling, T.M., Freathy, R.M., Elliott, P., Widén, E., Hakonarson, H., Hattersley, A.T., Rodriguez, A., Banterle, M., Heinrich, J., Heude, B., Holloway, J.W., Hofman, A., Hyppönen, E., Inskip, H., Kaplan, L.M., Hedman, A.K., Läärä, E., Prokisch, H., Grallert, H., Lakka, T.A., Lawlor, D.A., Melbye, M., Ahluwalia, T.S., Marinelli, M., Millwood, I.Y., Palmer, L.J., Pennell, C.E., Perry, J.R., Ring, S.M., Savolainen, M.J., Rivadeneira, F., Standl, M., Sunyer, J., Tiesler, C.M.T., Uitterlinden, A.G., Schierding, W., O’Sullivan, J.M., Prokopenko, I., Herzig, K.H., Smith, G.D., O’Reilly, P., Felix, J.F., Buxton, J.L., Blakemore, A.I.F., Ong, K.K., Jaddoe, V.W.V., Grant, S.F.A., Sebert, S., Mc-Carthy, M.I., Järvelin, M.R., Early Growth Genetics (EGG) Consortium, 2019. GWAS on longitudinal growth traits reveals different genetic factors influencing infant, child, and adult BMI. Science Advances 5, eaaw3095. URL: https://www.science.org/doi/10.1126/sciadv.aaw3095, doi:10.1126/sciadv.aaw3095.

Fisher, R.A., 1919. XV.-The Correlation between Relatives on the Supposition of Mendelian Inheritance. Transactions of the Royal Society of Edinburgh 52, 399–433. URL: https://www.cambridge.org/core/product/identifier/S0080456800012163/type/journal_article, doi:10.1017/S0080456800012163.

Frank, S.A., Slatkin, M., 1990. Evolution in a Variable Environment. The American Naturalist 136, 244–260. URL: https://www.journals.uchicago.edu/doi/10.1086/285094, doi:10.1086/285094.

Galton, F., 1877. Typical Laws of Heredity. Nature 15, 492–533. URL: https://galton.org/essays/1870-1879/galton-1877-roy-soc-typical-laws-heredity.pdf.

Gillespie, J.H., 1977. Natural Selection for Variances in Offspring Numbers: A New Evolutionary Principle. The American Naturalist 111, 1010–1014. URL: https://www.journals.uchicago.edu/doi/10.1086/283230, doi:10.1086/283230.

Haaland, T.R., Wright, J., Tufto, J., Ratikainen, I.I., 2019. Short-term insurance versus long-term bet-hedging strategies as adaptations to variable environments. Evolution; International Journal of Organic Evolution 73, 145–157. URL: https://pmc.ncbi.nlm.nih.gov/articles/PMC6590291/, doi:10.1111/evo.13659.

Hillerova, P., Tureček, P., 2025. Social transmission is conformist, variation is guided, variance is proportional. URL: https://osf.io/rh3n5_v1, doi:10.31235/osf.io/rh3n5_v1.

Hillerová, P., Tureček, P., 2026. Cultural Attraction as One of the Pillars of Cultural Evolution, in: Toman, J., Havlíček, J., Hermann, T., Kundt, R., Švorcová, J. (Eds.), Culture Evolving. Springer Nature Switzerland, Cham. volume 10, pp. 299–324. URL: https://link.springer.com/10.1007/978-3-032-16124-6_11, doi:10.1007/978-3-032-16124-6_11. series Title: Biosemiotics.

Kim, Y., Lee, Y., Lee, S., Kim, N.H., Lim, J., Kim, Y.J., Oh, J.H., Min, H., Lee, M., Seo, H.J., Lee, S.H., Sung, J., Cho, N.H., Kim, B.J., Han, B.G., Elston, R.C., Won, S., Lee, J., 2015. On the Estimation of Heritability with Family-Based and Population-Based Samples. BioMed Research International 2015, 1–9. URL: http://www.hindawi.com/journals/bmri/2015/671349/, doi:10.1155/2015/671349.

Martin, T.L., Huey, R.B., 2008. Why “suboptimal” is optimal: Jensen’s inequality and ectotherm thermal preferences. The American Naturalist 171, E102–118. doi:10.1086/527502.

Sperber, D., 2002. Explaining culture: a naturalistic approach. [repr.], 1. publ. 1996 ed., Blackwell, Oxford.

Starrfelt, J., Kokko, H., 2012. Bet-hedging—a triple trade-off between means, variances and correlations. Biological Reviews 87, 742–755. URL: https://onlinelibrary.wiley.com/doi/10.1111/j.1469-185X.2012.00225.x, doi:10.1111/j.1469-185X.2012.00225.x.

Stopher, K.V., Walling, C.A., Morris, A., Guinness, F.E., Clutton-Brock, T.H., Pemberton, J.M., Nussey, D.H., 2012. Shared spatial effects on quantitative genetic parameters: accounting for spatial autocorrelation and home range overlap reduces estimates of heritability in wild red deer. Evolution 66, 2411–2426. URL: https://academic.oup.com/evolut/article/66/8/2411/6851617, doi:10.1111/j.1558-5646.2012.01620.x.

Swyt, D.A., 1992. New Concepts of Precision Dimensional Measurement for Modern Manufacturing, in: Control and Dynamic Systems. Elsevier. volume 45, pp. 111–162. URL: https://linkinghub.elsevier.com/retrieve/pii/B9780120127450500103, doi:10.1016/B978-0-12-012745-0.50010-3.

Tureček, P., Kozák, M., Slavík, J., 2023. How subcultures emerge. Evolutionary Human Sciences 5, e24. URL: https://www.cambridge.org/core/product/identifier/S2513843X23000191/type/journal_article, doi:10.1017/ehs.2023.19.

Tureček, P., Slavík, J., Kozák, M., Havlíček, J., 2019. Non-particulate inheritance revisited: evolution in systems with Parental Variability-Dependent Inheritance. Biological Journal of the Linnean Society 127, 518–533. URL: https://academic.oup.com/biolinnean/article/127/2/518/5475672, doi:10.1093/biolinnean/blz041.

Van Rijn, M.J.E., Schut, A.F., Aulchenko, Y.S., Deinum, J., Sayed-Tabatabaei, F.A., Yazdanpanah, M., Isaacs, A., Axenovich, T.I., Zorkoltseva, I.V., Zillikens, M.C., Pols, H.A., Witteman, J.C., Oostra, B.A., Van Duijn, C.M., 2007. Heritability of blood pressure traits and the genetic contribution to blood pressure variance explained by four blood-pressure-related genes. Journal of Hypertension 25, 565–570. URL: https://journals.lww.com/00004872-200703000-00013, doi:10.1097/HJH.0b013e32801449fb.

Vattikuti, S., Guo, J., Chow, C.C., 2012. Heritability and GeneticCorrelations Explained by Common SNPs for Metabolic Syndrome Traits. PLoS Genetics 8, e1002637. URL: https://dx.plos.org/10.1371/journal.pgen.1002637, doi:10.1371/journal.pgen.1002637.

Vercken, E., Wellenreuther, M., Svensson, E.I., Mauroy, B., 2012. Don’t Fall Off the Adaptation Cliff: When Asymmetrical Fitness Selects for Suboptimal Traits. PLoS ONE 7, e34889. URL: https://pmc.ncbi.nlm.nih.gov/articles/PMC3324540/, doi:10.1371/journal.pone.0034889.

Wikipedia contributors, 2025a. Hair’s breadth. URL: https://en.wikipedia.org/w/index.php?title=Hair%27s_breadth&oldid=1315674855.tex.howpublished: Wikipedia, The Free Encyclopedia.

Wikipedia contributors, 2025b. Spider silk. URL: https://en.wikipedia.org/w/index.php?title=Spider_silk&oldid=1323413997.tex.howpublished: Wikipedia, The Free Encyclopedia.

Wilke, C.O., Wang, J.L., Ofria, C., Lenski, R.E., Adami, C., 2001. Evolution of digital organisms at high mutation rates leads to survival of the Øattest.

Yoshimura, J., Clark, C.W., 1991. Individual adaptations in stochastic environments. Evolutionary Ecology 5, 173–192. URL: https://doi.org/10.1007/BF02270833, doi:10.1007/BF02270833.

Yoshimura, J., Shields, W.M., 1987. Probabilistic optimization of phenotype distributions: a general solution for the effects of uncertainty on natural selection? Evolutionary Ecology 1, 125–138. URL: http://link.springer.com/10.1007/BF02067396, doi:10.1007/BF02067396.

Yoshimura, J., Shields, W.M., 1995. Probabilistic optimization of body size: a discrepancy between genetic and phenotypic optima. Evolution 49, 375–378. URL: https://academic.oup.com/evolut/article/49/2/375/6870209, doi:10.1111/j.1558-5646.1995.tb02250.x.

