## Supplementary material for "Population mean can stabilize away from the selection optimum when offspring variance scales with parental traits": Suplemental material 1

### Supplementary Material 1

This document provides supplementary material for the manuscript **Population mean can stabilize away from the selection optimum when offspring variance scales with parental traits**, submitted to the *Journal of Theoretical Biology*.

Most of the text in this supplement is based on the Master's thesis of Matěj Jirout, which is accessible (together with its reviews) in the Charles University Digital Repository (http://hdl.handle.net/20.500.11956/209552).

- **Chapter 1** shows how the logarithmic transformation of quantitative genetic data implies multiplicative allelic effects and how this connects to offspring variance increasing with parental trait values.

- **Chapters 2 and 3** provide details of the model design and mathematical formulation.

- **Chapters 4–8** present detailed simulation results and their interpretation.

Analogs of the equilibrium heatmaps and fitness analyses across a wide range of scenarios and parameter combinations, along with detailed comparisons between the individual-based and continuous models, are provided in *Supplementary Material 2*.

All source code and interactive demonstration scripts for generating evolutionary trajectories are accessible in the project's Open Science Framework (OSF) repository (see the *Data Availability* section of the main manuscript).

**5 Continuous model results** **43**

**6 Fitness analysis results** **48**

**7 Evolution under skewed selection functions** **49**

**8 Why is best from investigated scenarios** **50**

**References** **53**

### List of Abbreviations

| ***Abbreviation*** | ***Description*** |
| --- | --- |
| *sd* | standard deviation |
| AM | additive model of inheritance |
| CDBM | continuous density-based modeling |
| GFF | Gaussian fitness function |
| GP | Galton–Pearson inheritance model |
| IBS | individual-based simulations |
| log-GP | Galton–Pearson inheritance model on the logarithmic scale |
| MGRF | multi-generational reproductive relative fitness |
| MM | multiplicative model of inheritance |
| MPVI | mean proportional variance inheritance |
| PDF | probability density function |
| PVDI | parental variability-dependent inheritance |
| QG | quantitative genetics |
| TVD | total variation distance |
| UDF | unnormalized density function |

### 1 Multiplicative model of gene action

The multiplicative model of inheritance (MM) assumes that the genotypic value is the product of the individual allelic effects and the population mean $\overline{z}$. Formally speaking, if the genotypic value $G$ of the trait $t$ is determined by $n$ loci, the effect of the $i$-th locus on $G$ is $\beta_i$, and the geometric population mean of $G$ is $\overline{g}$, then

$$G = \overline{g} \cdot \prod_{i=1}^{n} \beta_i. \tag{1}$$

In a diploid organism, the effect of a single locus $\alpha_i$ is the result of the interaction of two sequences on homologous chromosomes; therefore, this formalization inherently includes all possible forms of dominance.

Taking the logarithm of both sides of Equation 1 yields:

$$\ln(G) = \ln\left( \sqrt[k]{\prod_{j=1}^{k} G_j} \cdot \prod_{i=1}^{n} \beta_i \right), \tag{2}$$

where $G_j$ is the $j$-th individual's genotypic value of the initial population. Rewriting the logarithm of a product as a sum of logarithms gives:

$$\ln(G) = \frac{1}{k} \cdot \sum_{j=1}^{k} \ln(G_j) + \sum_{i=1}^{n} \ln\left(\beta_i\right). \tag{3}$$

Let us define a new variable, $G_l = \ln(G)$, which represents the genotypic value on a logarithmic scale. Accordingly, the phenotypic value on this new scale is given by $P_l = \ln(P)$[1]. Under this transformation, Equation 3 takes on exactly the same structure as description of the additive model of gene action. Since the first term in Equation 3 is simply the arithmetic mean of $\ln(G_j)$, we can denote it as $\overline{z_l}$:

[1] For the standard additive phenotypic model ($P_l = G_l + E_l$) to hold on this transformed scale, the environmental effects in the original scale must act multiplicatively, i.e., $P = G \cdot E$. Taking the logarithm yields $\ln(P) = \ln(G) + \ln(E)$, which allows us to apply Equation **??**. This assumption is just as reasonable for the MM as the standard additive assumption is for the additive model of inheritance (AM), and has been empirically supported by Gimelfarb [1994].

$$G_l = \overline{z_l} + \sum_{i=1}^{n} \ln\left(\beta_i\right) \tag{4}$$

This formalization is extremely useful; it shows that the multiplicative model of gene action is pseudo-additive and allows us to use the results derived for the AM. This also justifies the use of additive quantitative genetics (QG) on the logarithms of the phenotypic values of multiplicative traits and, consequently, connects traits whose logarithms seem to follow additive QG to the MM. However, this transition of results from the AM to the MM is complex. We must be aware that we are referring to the logarithms of the phenotypic and genotypic values, as well as the logarithms of gene effects, and that this transformation can mask certain properties, especially when the raw phenotype — rather than its logarithm — is perceived by the environment or other individuals, as this thesis demonstrates (see Chapter 4).

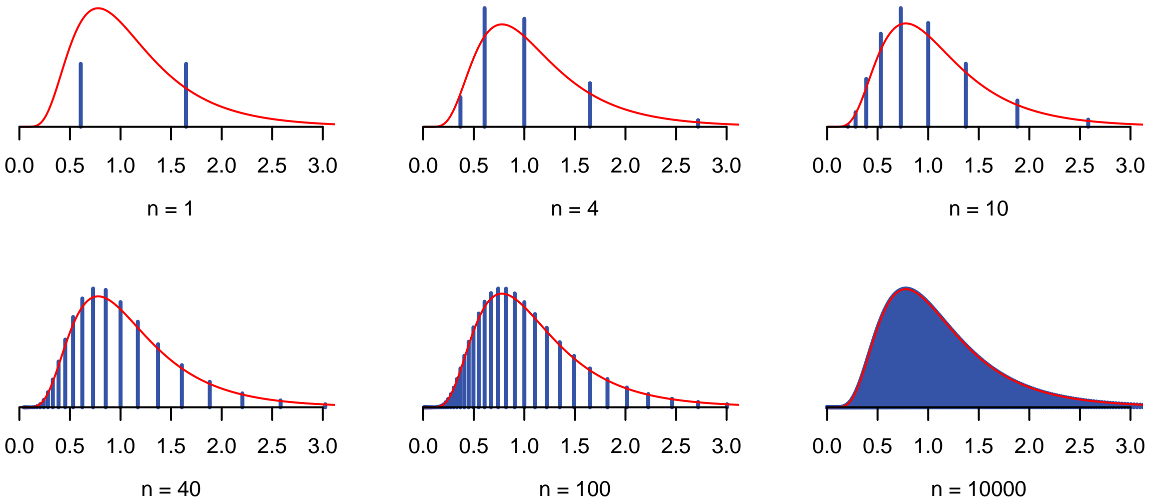

Figure 1: **Convergence of the distribution of genotypic values of a multiplicative trait to the log-normal distribution.** The $x$-axis represents the genotypic values $G$; the $y$-axis denotes the probability density of these values. The blue needles represent the discrete genotypic values derived from the multiplicative model (1), where the effect size of individual alleles is scaled by $1/\sqrt{n}$ to maintain a constant variance of the log-transformed values. The red line represents the theoretical density of the log-normal distribution, towards which the discrete values converge. The parameter $n$ denotes the number of underlying loci of the trait.

As shown by Barton, Etheridge, and Véber [2017], the $G_l$ distribution of the initial population converges to the normal distribution. Since the logarithms of genotypic values converge to the normal distribution, the genotypic values of a trait with multiplicative genetic architecture converge to the log-normal distribution. This can be demonstrated directly by assigning the densities of the binomial distribution (which the phenotypes follow in case of haploid organism) to the genotypic values given by Equation 1. The effect of the alleles is scaled so that the variance of the logarithm of the genotypic values is constant. This is shown in Fig. 1.

Similarly to the additive model, for a trait with a large number of underlying genes, we can continuously approximate the statistical distribution of offspring from a parental pair. Here, we have two options. The first is to work with the logarithms of the parental genotypic values and derive the logarithms of the offspring genotypic values from a normal distribution, with the mean being the mean value of the logarithms of the parental values, along with trait- and population-specific variance. Then, we exponentiate these values to obtain the actual genotypic values. This approach is consistent with the statistical approach to QG with its, more or less, agnostic use of the log transformation in heritability estimation studies, where logarithmic transformation makes a trait that has a potentially multiplicative genetic architecture look additive, applies results from additive QG, and then transfers them back to the multiplicative world by exponentiation. The second approach is to work directly with the log-normal distribution.

A final feature of the MM that I want to mention is its convergence to the AM for decreasing allelic effects $\alpha$. In Fig. 2, we can see that for a constant $n$, the smaller the effect $\alpha$ of each underlying allele, the more similar the distribution of genotypic values is to the normal distribution. This implies that if allelic effects are small relative to their number, we can observe a trait that is on the phenotypic level indistinguishable from a trait with an additive genetic architecture.

#### 1.1 Relationship between patental trait values and offspring variance under GP on the logarithmic scale

There are two distinct approaches to how to implement GP reproduction on a logarithmic scale within a non-particulate framework. The first, more intuitive approach involves log-transforming the parental trait values prior to GP reproduction, followed by back-exponentiation to determine the final offspring trait values. This approach is consistent with the use of the log-transformation for QG data, as described in Chapter 1, and the

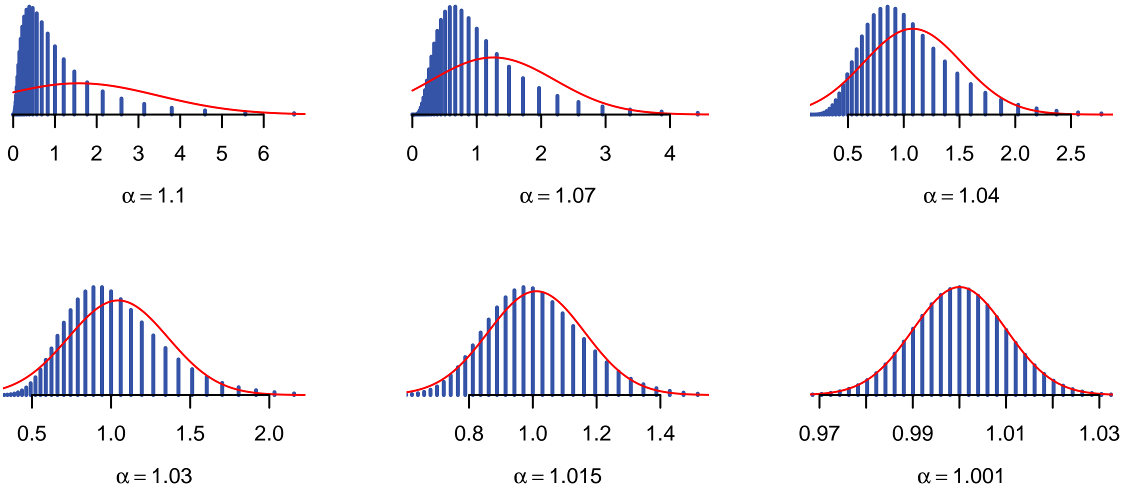

Figure 2: **Convergence of MM to the AM**. The $x$-axis represents genotypic values, and the blue line represents the probability of the genotypic values. The red line denotes the density of a normal distribution with the same mean and variance as the distribution of genotypic values. $\alpha$ is the effect of each allele from Equation 1, the number of involved loci is $n = 100$ and is held constant.

transformation used by Hillerova and Tureček [2025]. The second approach is to find the right parameterization of the log-normal distribution to achieve the same outcome using raw parental values. While this work strictly employs the first approach, it is beneficial to derive how the offspring variance changes with parental trait values to gain further insights.

The standard parameterization of the log-normal distribution, $X \sim \text{Lognorm}(\mu_{\log}, \sigma^2_{\log})$, is defined such that the natural logarithm of the variable follows a normal distribution, $\ln X \sim \mathcal{N}(\mu_{\log}, \sigma^2_{\log})$.

In our context, the random variable $X$ represents the offspring trait value $T_O$. The location parameter $\mu_{\log}$ (the log-mean) is defined as the arithmetic mean of the log-transformed parental traits. By a simple rearrangement, we obtain:

$$\mu_{\log} = \frac{1}{n} \sum_{i=1}^{n} \ln(T_{Pi}) = \ln \left( \prod_{i=1}^{n} T_{Pi} \right)^{\frac{1}{n}} = \ln(\text{GM}(T_P)) \tag{5}$$

where $n$ denotes the number of parents, $T_{Pi}$ represents the trait value of the $i$-th parent, and $\text{GM}(T_P)$ is the geometric mean of the parental set $T_P$. Therefore, the parameter $\mu_{\log}$

is mathematically equivalent to the logarithm of the geometric mean of the parental trait values.

In both approaches, the dependence of the variance on parental trait values is not immediately apparent. The variance of log-normally distributed offspring trait values, $T_O \sim \text{Lognorm}(\mu_{\log}, \sigma^2_{\log})$, is given by:

$$\text{Var}(T_O) = \left(\exp(\sigma^2_{\log}) - 1\right) \exp(2\mu_{\log} + \sigma^2_{\log}) \tag{6}$$

where $\text{Var}(\cdot)$ denotes the variance operator and $e$ represents Euler's number (the base of the natural logarithm). By substituting our previous result for the location parameter, $\mu_{\log} = \ln(\text{GM}(P))$, we can express the variance as a function of the parental trait values:

$$\text{Var}(T_O) = \left(\exp(\sigma^2_{\log}) - 1\right) \exp\left(2\ln(\text{GM}(T_P)) + \sigma^2_{\log}\right) \tag{7}$$

Since $\exp(2\ln(\text{GM}(T_P))) = (\text{GM}(T_P))^2$, the expression simplifies to:

$$\text{Var}(T_O) = \underbrace{(\text{GM}(T_P))^2}_{\text{scaling factor}} \cdot \underbrace{\exp(\sigma^2_{\log})(\exp(\sigma^2_{\log}) - 1)}_{\text{constant term}} \tag{8}$$

This shows that while $\sigma^2_{\log}$ remains constant, the absolute variance of the offspring is not constant. Instead, it scales quadratically with the geometric mean of the parents. [Crow and Shimizu 1988]

As can be seen above, the concept of additivity on a logarithmic scale and the parental trait proportionality of offspring variance generated by it are difficult to explain in their depth. Therefore, for presentation to a wider audience, we also investigate the behavior of systems where offspring are generated from normal and slightly more nuanced, yet less intuitive, log-normal distributions whose expected values are the same as the parental average and whose standard deviation is linearly increasing with the parental mean.

### 2 Individual-based simulation – design

individual-based simulations (IBS) were defing following this scheme:

$$
\begin{aligned}
n\text{-th generation} \xrightarrow{\text{selection}} n\text{-th generation after selection} \xrightarrow{\text{mating}} \\
\longrightarrow \text{parental sets} \xrightarrow{\text{reproduction}} (n+1)\text{-th generation}
\end{aligned}
\tag{9}
$$

Implying that generations do not overlap. This choice facilitates the generation of easily interpretable and traceable time series of subsequent populations. We also decided to maintain a constant population size to eliminate the influence of fluctuating population dynamics.

#### 2.1 Population representation

Individuals are viewed simply as sets of their quantitative characteristics, or commonly as a single quantitative characteristic, as is also the case in this study.

The population of $N$ individuals (where $N$ denotes the population size) in each generation can be, and in our simulation is, represented as an $N$-dimensional vector of trait values.

#### 2.2 Selection

Selection can be introduced to the system as a function that assigns to each trait value a probability of reproduction. For description and parameterization of used seleciton functions, see Table 2.

After the selection step, the population is represented by an $s \times 2$ matrix, where the first column is the vector of trait values defining individuals and the second column is the probability of reproduction of the individual within the same row.

Table 2: **Overview of selection mechanisms**, their principles, and key parameters.

| Selection type | Mechanism Description | Parameters | Code ID |
| --- | --- | --- | --- |
| Soft selection | $m\%$ of individuals with trait values furthest from the optimum $o$ are removed from reproduction. The rest have an equal probability of being chosen for the parental set. | $m$ (mortality)<br>$o$ (optimum) | `"soft_sel"` |
| Hard selection | Individuals with trait values within the interval $[o - w, o + w]$ reproduce with an equal probability. The rest are removed from reproduction. | $w$ (width)<br>$o$ (optimum) | `"hard_sel"` |
| Gaussian fitness | Each individual is assigned a reproduction probability based on a Gaussian curve centered around the optimum $o$ with the standard deviation $\omega$ determining the strength of selection. A smaller $\omega$ means stronger selection. | $\omega$ (*sd*)<br>$o$ (optimum) | `"GFF_sel"` |
| Log-normal fitness | Each individual is assigned a reproduction probability based on the PDF of a log-normal distribution with its mode at $o$. The scale parameter, $\omega_{\log}$, controls the selection strength and the level of skewness. This selection function can be applied as right- or left-skewed (mirrored around $o$). | $\omega_{\log}$ (scale)<br>$o$ (optimum) | `"LFF_sel"`<br>`"RFF_sel"` |

#### 2.3 Inspiration/Mating

Before reproduction can occur, parental sets must be formed. We employ random pairing as a baseline null model to avoid complicating the interpretation of the evolutionary outcomes. To maintain a constant population size while incorporating probabilistic selection, we utilize a stochastic sampling procedure to form parental sets for each individual in the subsequent generation. The probability of an individual being chosen for the parental set is given by the selection function described in the previous section 2.2. The size of the parental set $p$ is a parameter of the model. The sets of parents are represented by an $s \times p$ matrix, where each row is used as parental set in the reproduction step.

#### 2.4 Reproduction

Reproduction is the most distinctive part of our model, since the studied phenomenon of the variance dependence of offspring trait values on parental trait values appears during this step. Offspring variance dependency can be formalize in many ways. Find the proper parametrization was one of the motivations for this study. Bellow are described, and is Table 3, all considers parametrization.

**Galton-Pearson model** As a reference model, the classical GP model was used. In this scenario, the offspring are generated from a normal distribution with the mean of the parental set and constant variance.

**Galton-Pearson model on the log-scale** The most biologically and culturally relevant scenario is the application of the GP model on a logarithmic scale.

**Mean Proportional Variance - Normal** The most intuitive way to implement offspring variance proportionality to parental trait values is by using a normal distribution with a mean equal to the parental average and a standard deviation that is linearly proportional to that mean. This approach is the easiest to explain; however, it has no plausible biological and only hardly imaginable cultural interpretation. A significant limitation involves the treatment of parental sets with non-positive mean values. For practical implementation, we have decided to generate offspring with the same trait value as the parental average in these cases. This is a non-optimal approach, it introduce parametrization artifact; however, it is sufficient for illustrative purposes.

**Mean Proportional Variance - Log-normal** A similar, yet slightly more relevant approach in a cultural context–since it cannot produce negative values–is to generate offspring from a log-normal distribution with an expected value equal to the parental average and a standard deviation that is linearly proportional to the parental mean. This requires a reparameterization of the log-normal distribution.

#### 2.5 Description of the whole model

The entire model is composed of the previously described parts. For the reproduction and selection components, different scenarios can be chosen (see Tables 2 and 3). The

Table 3: **Overview of reproduction models and their stochastic formulations.** The table compares the reference Galton–Pearson inheritance model (GP) model with Galton–Pearson inheritance model on the logarithmic scale (log-GP), and mean proportional variance inheritance (MPVI) models. Symbols: $T_o$ denotes offspring trait value; $P$ is the set of parental trait values; $\mu$ is the arithmetic mean of parental traits; $\mathrm{GM}(T_P)$ is the geometric mean of the parental traits; $\sigma$ is a constant noise term; and $\zeta, a$ are scaling coefficients. Models generating log-normal distributions are parameterized directly by their location ($\mu_{\log}$) and scale ($\sigma_{\log}$) parameters as defined in the associated script.

| Model Acronym | Mathematical Formulation | Parameters | Code ID |
|---|---|---|---|
| **GP** | $T_o \sim \mathcal{N}(\mu, \sigma^2)$ | $\sigma$ | `"gp_add"` |
| **log-GP** | $\ln(T_o) \sim \mathcal{N}(\ln(\mathrm{GM}(T_P)), \sigma_{\log}^2)$ | $\sigma_{\log}$ | `"gp_log"` |
| **MPV Normal** | $T_o \sim \mathcal{N}(\mu, (\zeta \cdot \mu)^2)$ | $\zeta$ | `"mpv_norm"` |
| **MPV Lognormal** | $T_o \sim \mathrm{Lognorm}(\mu_{\log}, \sigma_{\log}^2)$<br>$\sigma_{\log} = \sqrt{\ln(1 + \zeta^2)}$<br>$\mu_{\log} = \ln\left(\frac{\mu}{\sqrt{1+\zeta^2}}\right)$ | $\zeta$ | `"mpv_log"` |

simulation, implemented in the R programming language[2], repeats the process described in Scheme 2 until the population reaches equilibrium. A population is considered to be in equilibrium when the population mean does not change for a given number of generations (for *full simulations*, 200 generations; for *minimalist simulations*, 50 generations; see below); this is tested using linear regression with a $p$-value $> 0.05$.

Besides the selection and reproduction scenarios, the parameters of the model are:

- the population size $N$
- the initial generation values
- the number of parents for each parental set $p$
- selection parameters (see Table 2)
- reproduction parameters (see Table 3).

Two implementations of the simulation were used. First, the *full simulation* stores all the trait values in every generation for a detailed analysis of evolutionary dynamics. The second, the *minimalist simulation*, utilizes the same algorithm but stores only the summary statistics of the final population to compare the results of the adaptive process.

[2] The complete source code for all models presented in this work, alongside raw simulation datasets and scripts for data visualization, is available on the Open Science Framework (OSF) at https://osf.io/3gdwu.

For all simulation runs presented in this work, a trait value of 1 was used as the selection (phenotypic) optimum. The system is scale-invariant; for any selection optimum, a corresponding set of parameters exists that yields identical evolutionary dynamics. To ensure comparability of all presented results, the selection optimum is set to $o = 1$ for all simulation runs.

The initial population was set to a uniform trait value of 0.2, as preliminary simulations indicated that the initial population structure does not influence long-term dynamics.

### 3 Continuous density-based modeling – design

In this approach, the population is not represented as a vector of individual trait values, but as a PDF of trait values within the population. This formulation represents the deterministic limit derived under the assumption of an infinite population size [Champagnat, Ferrière, and Méléard 2006]. This allows us to deterministically find the population structure at equilibrium; that is, a population that, after undergoing all steps in one generation, results in the same population. This population structure can then be used in the analysis of fitness, in terms of the size of reproductively successful offspring.

Under the assumption of an infinite population size, the population state is fully characterized by a continuous probability density function (PDF). We can therefore rewrite the discrete evolutionary steps form Scheme 2 into a continuous framework using functional mappings:

$$p_n(x) \xrightarrow{W(x)} q_n(x) \xrightarrow{\text{autoconvolution}} r_n(\mu) \xrightarrow{K(x|\mu,\ldots)} p_{n+1}(x) \tag{10}$$

Here, $p_n(x)$ represents the population density function, which assigns a probability density to the trait value $x$ in the $n$-th generation. The next generation is produced by three distinct mathematical steps:

#### 3.1 Selection

Selection is represented by a fitness function $W(x)$, which assigns a relative probability of reproduction (or survival) to an individual with a trait value $x$. Therefore, $W(x) \in [0, \infty)$

for all $x \in \mathbb{R}$. In the case of stabilizing selection, there exists an optimal trait value $x^*$ such that $W(x^*) = \max W(x) < \infty$. We have used the same selection functions $W(x)$ as in the case of individual-based simulations (IBS) (see Table 2).

In the continuous limit, applying selection equates to weighting the initial population density $p_n(x)$ by the fitness function (see Fig. **??**). Note that $q_n(x)$ is an unnormalized density function (UDF), not a strict PDF, as its integral does not equal one.

#### 3.2 Mating

The only input derived from the parental sets that is required by the reproduction functions (see Table 3) is the parental mean. Therefore, in the mating step, we must derive the continuous UDF of these parental means $r_n(\mu)$[3].

Assuming random mating, the trait values $X$ and $Y$ of any two reproducing individuals are sampled independently from $q_n(x)$. Our objective is to determine the distribution of their mean $M = \frac{X+Y}{2}$.

The UDF of the sum $S = X + Y$, denoted by $p_S(s)$, is given by the autoconvolution of $q_n(x)$, denoted as $(q_n * q_n)(s)$:

$$p_S(s) = (q_n * q_n)(s) = \int_{-\infty}^{\infty} q_n(x) q_n(s - x)\, dx. \tag{11}$$

Since $M = S/2$, we apply a change of variables. The relationship between the differentials is $ds = 2\, d\mu$, leading to the UDF for the parental means $r_n(\mu)$:

$$r_n(\mu) = 2\, p_S(2\mu) = 2(q_n * q_n)(2\mu) = 2 \int_{-\infty}^{\infty} q_n(x) q_n(2\mu - x)\, dx. \tag{12}$$

This concept can be generalized to $k$ parents, which is particularly relevant in models of cultural evolution. For $k$ parents, the distribution of the mean $\mu = \frac{1}{k} \sum_{i=1}^{k} x_i$ can be expressed using a $(k-1)$-fold autoconvolution, where $r_n(\mu) = k \cdot (q_n^{*k})(k\mu)$. This requires

[3] This is not generally the case. For instance, in the parental variability-dependent inheritance (PVDI) model, a two-dimensional PDF must be generated, representing the parental mean on one axis and the parental variance on the other. This, however, can be approached in a similar mathematical manner.

a $(k-1)$-dimensional integral over the product of $k$ densities:

$$r_n(\mu) = k \int_{\mathbb{R}^{k-1}} \left( \prod_{i=1}^{k-1} q_n(x_i) \right) q_n \left( k\mu - \sum_{i=1}^{k-1} x_i \right) dx_1 \cdots dx_{k-1}. \tag{13}$$

In the case of the Galton–Pearson inheritance model on the logarithmic scale (log-GP) model, the trait values are assumed to be additive on the logarithmic scale. Therefore, the convolution representing the mating step is inherently evaluated over the log-transformed variables[4].

#### 3.3 Reproduction

Every parental tuple with a mean $\mu$ produces offspring whose trait values follow a distribution defined by a continuous reproduction kernel $K(x \mid \mu, \dots)$. This kernel inherently depends on the parental mean $\mu$ and additional model-specific parameters governing the variance (e.g., $\sigma$, $\zeta$, or $a$).

The overall population density in the next generation, $p_{n+1}(x)$, is obtained by integrating the reproduction kernel over the entire distribution of parental means $r_n(\mu)$:

$$p_{n+1}(x) = \int_{-\infty}^{\infty} r_n(\mu) K(x \mid \mu, \dots) \, d\mu. \tag{14}$$

The choice of the reproduction kernel $K$ depends on the reproduction scenario. The continuous reproduction kernels for all investigated models are defined as follows:

- **GP:** Variance is independent of the parental mean, yielding a constant standard deviation $\sigma$.

$$K(x \mid \mu, \sigma^2) = \mathcal{N}(x \mid \mu, \sigma^2) \tag{15}$$

- **log-GP:** Reproduction is additive on the logarithmic scale[4]. $y$ denotes the offspring

[4] While the theoretical formulation involves transforming the probability density back and forth between the linear and logarithmic domains in each generation, the numerical implementation executes the entire evolutionary loop directly on the logarithmic scale to prevent interpolation errors (see Chapter 3.5).

trait value in logarithmic domain.

$$K(y \mid \mu_{\text{log}}, \sigma^2_{\text{log}}) = \mathcal{N}(y \mid \mu_{\text{log}}, \sigma^2_{\text{log}}) \tag{16}$$

- **mean proportional variance inheritance (MPVI) Normal:** The standard deviation scales linearly with the parental mean.

$$K(x \mid \mu, \zeta) = \begin{cases} \mathcal{N}(x \mid \mu, (\zeta \cdot \mu)^2), & \text{for } \mu > 0, \\ \delta(x - \mu), & \text{for } \mu \leq 0, \end{cases} \tag{17}$$

  where $\delta(x - \mu)$ represents the Dirac delta distribution centered at $\mu$.

- **MPVI Lognormal:** The parameters are transformed so that the mean and standard deviation of the distribution scale linearly with $\mu$:

$$\begin{aligned} & K(x \mid \mu, \zeta) = \text{Lognorm}(x \mid \mu_{\text{log}}, \sigma^2_{\text{log}}), \\ & \text{where} \quad \sigma_{\text{log}} = \sqrt{\ln(1 + \zeta^2)} \quad \text{and} \quad \mu_{\text{log}} = \ln\left(\frac{\mu}{\sqrt{1 + \zeta^2}}\right). \end{aligned} \tag{18}$$

To maintain consistency with the individual-based model, the Dirac delta $\delta(x - \mu)$ is used in cases where the calculated standard deviation drops to or below zero. Although this choice is not theoretically ideal (see Chapter 5), it is sufficient for the illustrative purposes of these reproduction scenarios.

#### 3.4 Summary of the recurrence relation

Depending on our interest, the resulting density $p_{n+1}(x)$ can either be left unnormalized to model absolute population dynamics (e.g., population growth or extinction), or it can be normalized. If we assume a constant population size, we normalize the distribution at the end of each generation to ensure it remains a valid PDF (i.e., its integral equals one).

By chaining the selection, mating (for the standard two-parent scenario), and reproduction steps, we can construct a recurrence formula for the sequence of population distributions. Including the normalization constant $C$, the entire evolutionary process is formalized as a sequence of PDFs:

$$
\begin{aligned}
p_0(x) &= f(x), \\
p_{n+1}(x) &= \frac{1}{C} \int_{-\infty}^{\infty} \left[ 2 \int_{-\infty}^{\infty} \Big( p_n(y) W(y) \Big) \Big( p_n(2\mu - y) W(2\mu - y) \Big) \, dy \right] K(x \mid \mu, \dots) \, d\mu,
\end{aligned}
\tag{19}
$$

where $f(x)$ is the given initial population PDF, and $C$ is the total population size before normalization, defined as the integral of the unnormalized $p_{n+1}(x)$ over $\mathbb{R}$.

The ultimate goal of the subsequent numerical analysis is to investigate the convergence of this sequence and to deterministically find its limit $p^*(x) = \lim_{n \to \infty} p_n(x)$. This limit mathematically captures the stable population structure at evolutionary equilibrium. The iterative process is visualized in Fig. 3.

Since finding an exact analytical solution is generally intractable, a numerical approximation was developed instead.

#### 3.5 Numerical Implementation of continuous model

Since finding an exact analytical solution for recurrence relation defined in Equation 19 is generally intractable, a numerical algorithm was developed in the programming language `R` to approximate the evolutionary process and find the equilibrium state $p^*(x)$. The continuous infinite framework was discretized and solved using numerical integration techniques.

**Discretization of the Trait Space** Since any meaningful population PDF (or UDF) must quickly decay to zero as $x \to \pm\infty$ to maintain a finite integral over $\mathbb{R}$, the probability mass outside a sufficiently wide interval becomes negligible. This mathematically justifies truncating the infinite domain. Therefore, the continuous trait space $\mathbb{R}$ can be bounded and discretized into a finite, uniformly spaced grid vector $\mathbf{x} = [x_{\min}, \dots, x_{\max}]$ with a constant resolution step $\Delta x$ (typically set to 0.001). Consequently, the continuous population density function $p_n(x)$ in the $n$-th generation is represented as a probability density vector $\mathbf{p}_n$ of length $m$. Integrals over the trait space are then approximated using the rectangular method (Riemann sum), such that $\int_{\mathbb{R}} f(x) \, dx \approx \sum_{i=1}^{m} f(x_i) \Delta x$.

To ensure that no significant probability mass is lost due to domain truncation, the

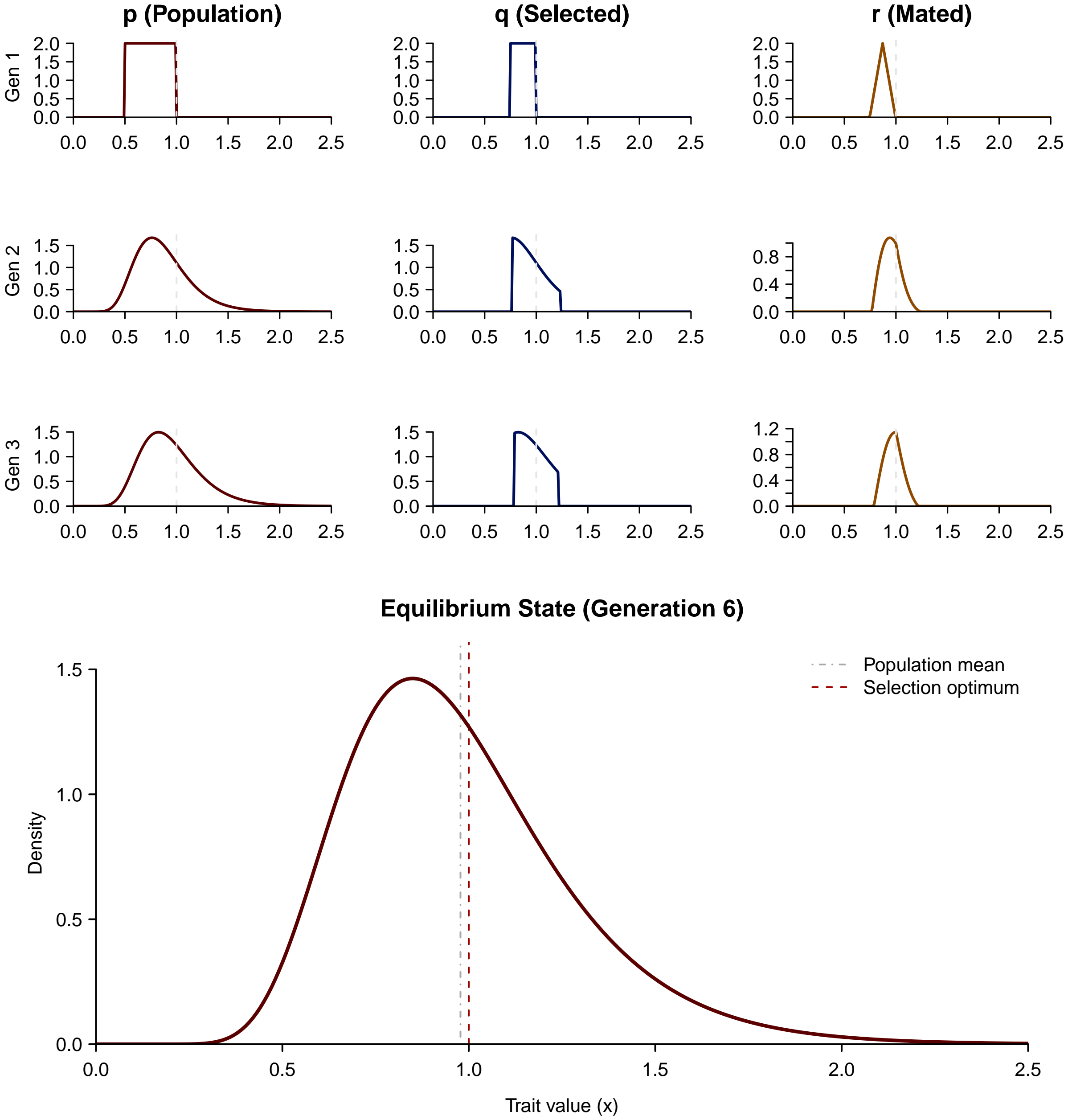

Figure 3: **Visualization of the continuous density-based modeling (CDBM) algorithm.** The figure shows the outcomes of every step of the algorithm described in Chapter 3.5 for the first three generations and the final population PDF. The left column of the top part shows the population PDF, the middle column shows the population UDF after selection, and the right column shows the PDF of the parental means. The depicted panels are generated using the lognormal MPVI model under soft selection ($\zeta = 0.3$, $m = 0.5$).

omitted tail areas are monitored for every approximated PDF. The missing mass is estimated directly from the values and local discrete derivatives of the two outermost grid points on each side. To provide a conservative upper bound on this truncation error, we utilize a polynomial decay approximation. In all cases, the error was held below $10^{-5}$.

**Precomputation of Invariant Values** To ensure computational efficiency, the time-invariant components of the model were precomputed. The selection function $W(x)$ was evaluated across the grid to form a selection vector $\mathbf{w}$ (for models with fixed selection, such as hard selection or Gaussian fitness function (GFF)). Crucially, the reproduction kernel $K(x \mid \mu, \dots)$ was precomputed into an $m \times m$ transition matrix $\mathbf{K}$. Each entry $K_{i,j}$ represents the probability density of an offspring inheriting the trait value $x_i$ given a parental mean $\mu = x_j$. The Kronecker delta was used as a discrete analog of the Dirac delta function to handle cases of zero variance within the transition matrix.

**Logarithmic Scale Transformation** In the case of the log-GP model, mating and reproduction are additive on the logarithmic scale, whereas selection operates on the observable linear scale. In our continuous numerical framework, repeatedly transforming the density back and forth between scales would introduce severe interpolation and numerical errors in each generation. To avoid this, the iterative process is executed entirely on a logarithmic grid $y = \ln(x)$. On this transformed scale, the evolutionary loop is mathematically identical to the standard GP model, with an adjustment required only during the selection step. Because selection is a simple point-wise multiplication, the linear selection function $W(x)$ can be easily mapped onto the logarithmic grid by exponentiating the grid values, becoming $W(\exp(y))$. The final equilibrium distribution is then transformed back to the linear scale for visualization and subsequent analysis.

**Iterative Evolutionary Loop** With the trait space discretized and invariant values precomputed, the evolutionary steps from generation $n$ to $n+1$ were executed using vector operations:

1. **Selection:** The post-selection vector $\mathbf{q}_n$ is calculated by element-wise multiplication: $\mathbf{q}_n = \mathbf{p}_n \odot \mathbf{w}$. For soft selection, $\mathbf{w}$ is updated in each generation based on the density vector $\mathbf{p}_n$.

2. **Mating (Numerical Autoconvolution):** Deriving the density of parental means, $\mathbf{r}_n$, requires iterative numerical autoconvolution. For a generalized model with $k$ parents, we first determine the probability distribution of the sum of parental traits by a $(k-1)$-fold discrete linear convolution of the post-selection vector $\mathbf{q}_n$. To obtain the density of the parental mean $\mu = S/k$, this resulting convolution must be evaluated at $S = k\mu$. Because $k\mu$ does not align with the nodes of the expanded convolution grid, linear interpolation is used to map the values to the original grid $\mathbf{x}$. Finally, the interpolated values are multiplied by $k$, representing the Jacobian of the transformation, to ensure the strict conservation of probability mass.

3. **Reproduction:** The offspring generation is computed by matrix multiplication, integrating the mating distribution with the reproduction matrix: $\mathbf{p}_{n+1} = (\mathbf{r}_n \Delta x)\mathbf{K}$.

4. **Normalization:** To prevent numerical drift and simulate a constant population size, $\mathbf{p}_{n+1}$ is normalized at the end of the loop such that $\sum (\mathbf{p}_{n+1})_i \Delta x = 1$.

**Convergence Criterion and Equilibrium** The simulation recursively updates the population PDF through the iterative loop until an evolutionary equilibrium is reached. Convergence is evaluated by calculating the total variation distance (TVD) between the population distributions of two consecutive generations:

$$\Delta = \sum_{i=1}^{m} |p_{n+1}(x_i) - p_n(x_i)| \Delta x. \tag{20}$$

The TVD metric represents the absolute difference between the areas under the PDFs of the $n$-th and $(n+1)$-th generations, which is equivalent to the total change in probability mass across the entire trait space. The population is considered to have reached a stable equilibrium state $p^*(x)$ when $\Delta$ (TVD) falls below the desired tolerance threshold, set to $10^{-6}$. If this criterion is not met within $2,000$ generations, the simulation is terminated to prevent infinite loops.

#### 3.6 Skewed selection functions

The architecture of the numerical approximation for the continuous log-GP model reveals that the discrepancy between the selection and reproductive optima arises from the selection function operating on an additive scale, while reproduction occurs on a logarithmic scale. When viewed through a logarithmic lens, the previously symmetric selection functions undergo a transformation that renders the fitness landscape inherently skewed. This implies that a discrepancy between the selection and reproductive optima can be achieved through skewed fitness landscapes.

Building on this logic, we simulated a canonical GP model using a log-normal distribution as the selection function. This function is characterized by a location parameter $\mu_{\text{log}}^{\text{sel}} = \ln(x_{\text{opt}}) + \sigma^2$, allowing the selection optimum $x_{\text{opt}}$ to be directly controlled, and a scale parameter $\omega_{\text{log}}$. This selection function can be applied as either right- or left-skewed (see the last row of Table 2). In selection functions defined in this way, the scale parameter $\omega_{\text{log}}$ simultaneously affects both the strength of selection and the skewness of the fitness function. When using this selection function, however, one must remain mindful that at a constant $\omega_{\text{log}}$, the variance increases quadratically with $x_{\text{opt}}$, effectively weakening the selection pressure, while the skewness remains constant[5].

#### 3.7 Reproductive fitness evaluation

Once the population PDF $p^*(x)$ at equilibrium is obtained (see Chapter 5), it is possible to calculate fitness in terms of reproductively successful progeny for any individual with a given trait value $x_{\text{ind}}$. From $p^*(x)$ and $x_{\text{ind}}$, it is possible to calculate the PDF of their offspring. From this PDF, it is then possible to find the PDF of their grandchildren, then great-grandchildren, and so on. This yields a sequence of population PDFs of the progeny of the individual $x_{\text{ind}}$. As the results show, for reproduction, this sequence generally converges to $p^*(x)$. This sequence enables the calculation of the proportion of reproducing individuals within each descendant generation relative to the total population. The product of these relative values gives us the multi-generational reproductive relative fitness (MGRF) $W_R(x_{\text{ind}})$, a metric introduced in this work to quantify the long-term evolutionary success.

[5] The quadratic scaling property is derived by substituting $\mu_{\text{log}}^{\text{sel}}$ into the log-normal variance formula (Eq. 6), following the logic presented in Supplementary Information 1, section 1.1. The formula for the skewness of the log-normal distribution, $\gamma_1 = (\exp(\sigma^2) + 2)\sqrt{\exp(\sigma^2 - 1})$, is invariant to the location parameter $\mu_{\text{log}}^{\text{sel}}$.

#### 3.8 First Progeny Generation

The PDF of the first progeny generation of an individual with the trait value $x_{\text{ind}}$ is calculated by assuming that the individual enters the equilibrium population $p^*(x)$. Since the objective is to determine the progeny PDF of a specific individual, we do not consider the current abundance of its trait value within the population. The individual undergoes the following two steps:

**Mating:** The individual forms a parental tuple with $k-1$ partners sampled from the equilibrium post-selection density $q^*(x) = W(x) \cdot p^*(x)$. Mathematically, this involves the $(k-2)$-fold autoconvolution of $q^*(x)$, which is subsequently shifted and scaled to account for the fixed trait value $x_{\text{ind}}$. This yields a distribution of parental means $r_{\text{ind}}^{(0)}(\mu)$ specific to the individual with the trait value $x_{\text{ind}}$.

$$
\begin{aligned}
q_S^{(0)}(s) &= (\underbrace{q^* * \cdots * q^*}_{k-1 \text{ times}})(s - x_{\text{ind}}), \\
r_{\text{ind}}^{(0)}(\mu) &= k \cdot q_S^{(0)}(k\mu).
\end{aligned}
\tag{21}
$$

Here, $q_S^{(0)}(s)$ represents the density function of the sum of traits for the initial mating set, and $r_{\text{ind}}^{(0)}(\mu)$ is the UDF of the distribution of parental means for the parental sets involving the given individual $x_{\text{ind}}$.

**Reproduction:** The offspring produced by these parental tuples are modeled using the same reproduction kernels as described in Chapter 3.3, forming the offspring density $p_{\text{ind}}^{(1)}(x)$.

$$
p_{\text{ind}}^{(1)}(x) = \frac{1}{C} \int_{\mathbb{R}} r_{\text{ind}}^{(0)}(\mu) K(x \mid \mu, \dots) \, d\mu, \tag{22}
$$

where $C$ is a constant chosen such that $p_{\text{ind}}^{(1)}(x)$ has the properties of a PDF.

The reproductive fitness in the first generation $W_R^1(x_{\text{ind}})$ is then defined as the total mass of the offspring that survive the subsequent selection step multiplied by the relative probability of reproduction of an individual with the trait value $x_{\text{ind}}$:

$$
W_R^1(x_{\text{ind}}) = \frac{W(x_{\text{ind}})}{\overline{W}} \cdot \frac{\int_{\mathbb{R}} W(x) \cdot p_{\text{ind}}^{(1)}(x) \, dx}{\overline{W}} \tag{23}
$$

where $\overline{W}$ is the mean fitness of the population at equilibrium $p^*(x)$, given by

$$\overline{W} = \int_{\mathbb{R}} W(x) \cdot p^*(x)\, dx. \tag{24}$$

#### 3.9 Subsequent progeny generations

Similarly, once we have the progeny PDF of the individual in the $n$-th generation $p_{\text{ind}}^{(n)}(x)$, we can obtain $p_{\text{ind}}^{(n+1)}(x)$ through a process similar to the one described in the previous paragraph. The progeny generation must undergo selection using the equilibrium selection function $W(x)$:

$$q_{\text{ind}}^{(n)}(x) = W(x) \cdot p_{\text{ind}}^{(n)}(x), \tag{25}$$

and the resulting density $q_{\text{ind}}^{(n)}(x)$ must be convolved with already selected equilibrium population $q^*(x)$ and adjusted to obtain the PDF of parental means:

$$\begin{aligned} q_S^{(n)}(s) &= (q_{\text{ind}}^{(n)} * \underbrace{q^* * \cdots * q^*}_{k-1 \text{ times}})(s), \\ r_{\text{ind}}^{(n)}(\mu) &= k \cdot q_S^{(n)}(k\mu), \end{aligned} \tag{26}$$

Finally, the reproduction kernel is used to determine $p_{\text{ind}}^{(n+1)}(x)$

$$p_{\text{ind}}^{(n+1)}(x) = \frac{1}{C} \int_{\mathbb{R}} r_{\text{ind}}^{(n)}(\mu) \cdot K(x \mid \mu, \dots)\, d\mu, \tag{27}$$

where $C$ is a constant chosen such that $p_{\text{ind}}^{(n+1)}(x)$ has the properties of a PDF.

The change in fitness from the $n$-th to the $(n+1)$-th generation is given by the integral:

$$\Delta_n W = \frac{\int_{\mathbb{R}} W(x) \cdot p_{\text{ind}}^{(n)}(x)\, dx}{\overline{W}} \tag{28}$$

The reproductive fitness in the $i$-th generation $W_R^i(x_{\text{ind}})$ of the individual with the trait value $x_{\text{ind}}$ can then be defined as:

The limit value

$$W_R(x_{\text{ind}}) = \lim_{i \to \infty} W_R^i(x_{\text{ind}}) \tag{29}$$

is called *multi-generational reproductive relative fitness*.

#### 3.10 Numerical implementation of the fitness evaluation

The numerical evaluation of reproductive fitness was implemented similarly to the main population model described in Chapter 3.5, with a necessary modification for the mating step. For the first progeny generation, the fixed trait value $x_{\text{ind}}$ of the focal individual is mapped onto a discrete grid, and its mating with the equilibrium population is computed directly as a shifted convolution, bypassing the standard numerical autoconvolution. For all subsequent generations, the discretized post-selection lineage density $\mathbf{q}_{\text{ind}}^{(n)}$ is numerically convolved with the precomputed $(k-1)$-fold autoconvolution of the equilibrium post-selection density $\mathbf{q}^*$.

During each iteration $n$, the relative step fitness $\Delta_n W$ is calculated and continuously accumulated into a running product. As the sequence of the progeny PDFs $\mathbf{p}_{\text{ind}}^{(n)}$ asymptotically converges to the equilibrium distribution $\mathbf{p}^*$, $\Delta_n W$ approaches 1, causing the cumulative product to stabilize. This mathematical property allows us to obtain a highly accurate numerical estimate of the limiting *multi-generational reproductive relative fitness* $W_R(x_{\text{ind}})$. The iterative calculation is terminated once the progeny distribution is sufficiently close to $\mathbf{p}^*$, which is evaluated using the same TVD tolerance criterion as in the main population model.

#### 3.11 Unsuccessful adaptation

In biological evolution, there exists a variety of reasons why a population cannot reach the optimal phenotype, such as trade-off dynamics, developmental constraints, or outbreeding depression. For a comprehensive summary, see Table 4. In the context of cultural evolution, important factors include trade-offs, trait covariance, local optima, and moving targets; demographic and spatial constraints can be, to some extent, present due to the PVDI [Hillerova and Tureček 2025; Kutsos 2025; Tureček, Kozák, and Slavík 2023; Tureček et al. 2019], although the underlying mechanisms differ.

Most of these reasons described in Table 4 are, however, precluded by the simplicity of our model. The assumption of a limitlessly high number of involved genes in the biological case, combined with the inherent production of variability in the cultural evolution

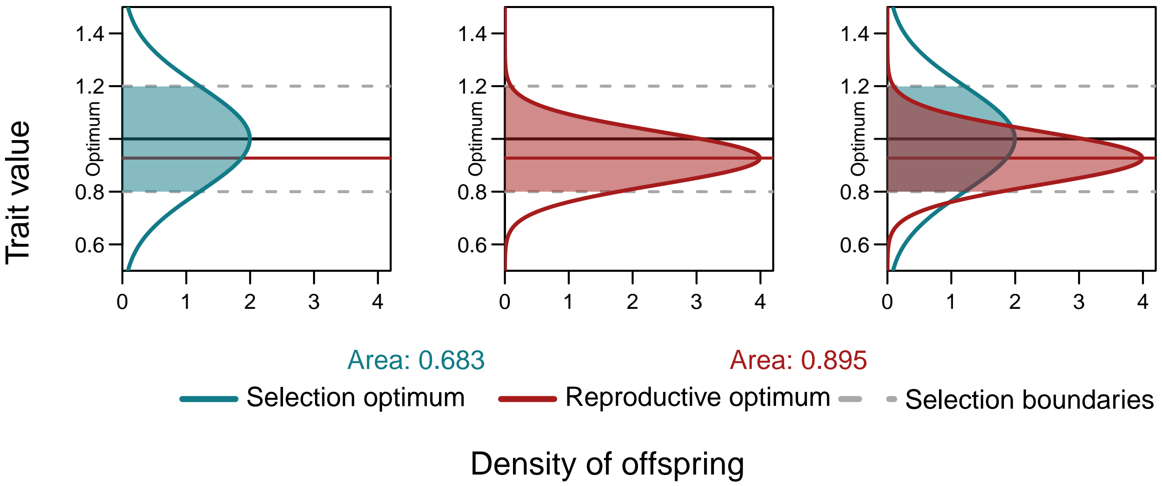

Figure 4: **Trade-off between optimal trait value and offspring variability**. This figure shows the difference in reproductive fitness in the first progeny generation between two parental sets: one with a mean at the selection (phenotypic) optimum and another with a mean below that optimum. The number of reproductively successful offspring corresponds to the area bounded by the PDF of the offspring and the selection boundaries (we assume hard selection, or soft selection at equilibrium). For illustrative purposes, the trade-off is shown using a reproductive function where the offspring trait is drawn from $\mathcal{N}(\mu, (1.375\mu - 1.175)^2)$, making the difference in area clearly visible to the naked eye.

process, ensures that there is always enough genetic variance. The adaptive landscape is a simple one-dimensional function with exactly one stable global maximum, and the demography of our model is as simple as possible — a single panmictic population. Furthermore, neither developmental nor historical constraints are present. The only effects present in our model are the oversupply of variability and genetic covariance, namely between the trait $t$ and the variance of offspring. Since an individual at the selection optimum maximizes fitness by minimizing offspring variance, the inherent covariance between the mean and variance necessitates a trade-off between maintaining the optimal trait value and reducing offspring dispersion. This trade-off is illustrated in Fig. 4. In the case of uniparental inheritance, the solution is straightforward: it involves identifying the trait value that maximizes the offspring density after selection. Mathematically, this corresponds to finding the parental mean $\mu^*$ that maximizes the integral of the offspring's probability density function, for MPVI normal $\mathcal{N}(x|\mu, \zeta \cdot \mu)$, over the symmetric viability window defined by the selection function. For simplicity, let us assume hard selection defined by a width parameter $w$ (or equivalent soft selection at equilibrium):

$$\mu^* = \arg\max_{\mu} \int_{1-w}^{1+w} \mathcal{N}(x|\mu, \zeta \cdot \mu) \, dx \tag{30}$$

By substituting the corresponding probability density function into the integral, an analogous formulation is obtained for the MPVI log-normal distribution. Because these optimization problems lack straightforward analytical solutions, the values of $\mu^*$ were determined numerically, and the resulting relationships for different selection strengths are visualized in Fig. 5. The MPVI normal model produces the expected behavior across the entire range of selection strengths, with the optimum for reproductively successful offspring located slightly below the selection optimum. In contrast, the counterintuitive placement of the optimal parental mean above the selection optimum for the MPVI log-normal model is driven by the right-skewed nature of the distribution. If selection is too strong, the peak of the offspring density distribution falls outside the selection boundaries. Shifting the parental mean to a higher value forces more of this probability mass back into the viability window. This dynamic can be visualized in the middle panel of Fig. 6, which illustrates the log-normal distribution.

In biparental or multiparental systems, an analogous ’optimal parental set’ can be identified. Here, the optimal trait value for an individual is the one that maximizes the probability of forming the fittest parental combinations. Consequently, this optimal value is dependent on the current population state. Since this trade-off is most critical for individuals near the optimum, the ideal population structure for investigating its solution is an equilibrium population, i.e., a population in which the selection-reproduction process produces a generation with an identical PDF.

This sheds light on a fundamental limitation of traditional fitness concepts [Wikipedia contributors 2025], which often equate fitness merely with the average number of offspring, the so-called Wrightian (or after transformation also Malthusian) fitness [Wu et al. 2013]. While these fitness frameworks are useful, they prove insufficient when the "quality" of offspring—defined by their probability of falling within selection boundaries—varies. In our model, even when two individuals share the same potential fecundity — as defined by the selection function $W(t)$ — their offspring distributions differ. Specifically, an individual with a trait value further from the optimum produces offspring with lower

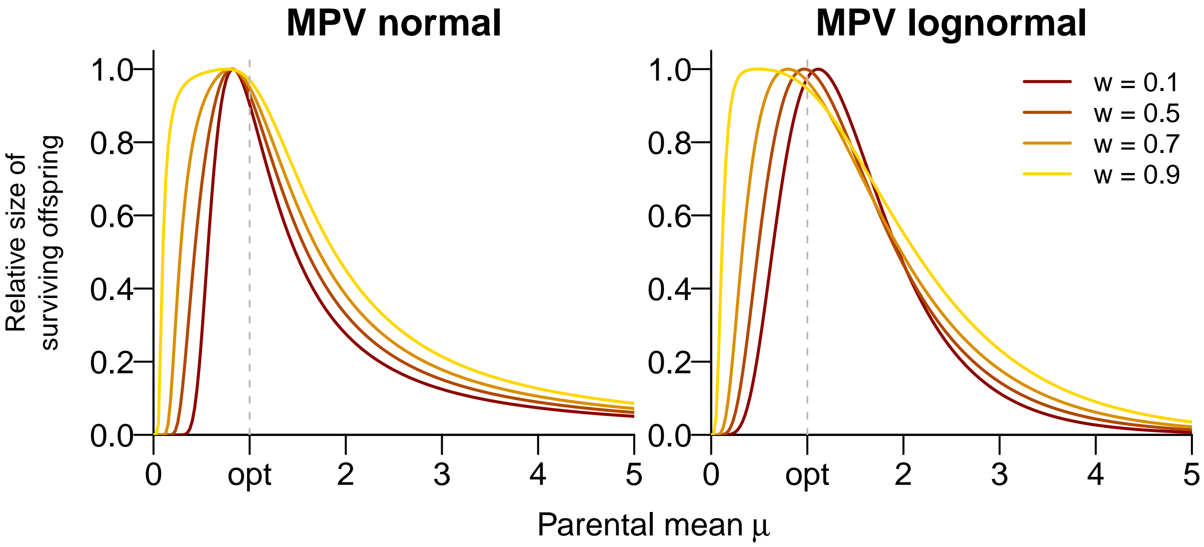

Figure 5: **The effect of the parental mean $\mu$ on the relative size of reproductively successful offspring under hard selection.** In the case of the MPVI normal distribution, the optimal parental mean is located slightly below the selection (phenotypic) optimum. The major difference across various selection strengths (where a smaller $w$ means stronger selection) is how rapidly the reproductive success decreases away from the peak. For the MPVI log-normal distribution, however, the optimal parental mean changes with the strength of selection. Interestingly, under strong selection, this optimal value is pushed above the selection optimum. All curves are normalized to a maximum value of 1 for visual clarity. The label "opt" on the x-axis and the dashed gray line indicate the selection optimum.

dispersion, whereas an individual closer to the optimum produces more symmetrically selected offspring. This provides an alternative formulation of the trade-off discussed in the previous paragraph and visualized at Fig. 4.

The inadequacy of a simple mean-based fitness is best illustrated by a genetic example. Consider a hypothetical pair of genes where an epistatic interaction between dominant alleles ($A$,$B$) renders an individual infertile. A cross between homozygous $AAbb$ and $aaBB$ individuals could produce an arbitrarily large number of offspring (high Wrightian fitness), yet because the entire progeny is infertile, the lineage faces immediate extinction. In this context, the parents possess no true evolutionary fitness.

A complementary explanation for the discrepancy between the selection (phenotypic) optimum and the population mean lies in the mathematical nature of probability distributions. The mean is not always the most representative descriptor of a distribution's behavior. For certain types of distributions—such as multimodal distributions (where the population may be split between several distinct phenotypes), or heavy-tailed distributions (where extreme values occur more frequently than in a normal distribution)—the mean can provide deeply misleading information (see Fig. 6). In extreme cases, some probability distributions do not even have a well-defined mean.

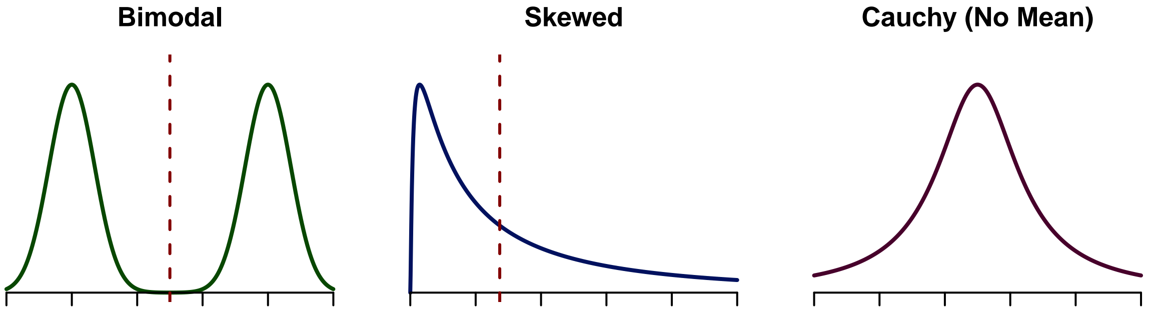

Figure 6: **Limitations of the arithmetic mean in non-standard probability distributions.** Red dashed line indicates expected value of given distribution. *Left:* PDF of a bimodal distribution where the mean falls into a low-density region between peaks, representing no "typical" individual. *Center:* PDF of a right-skewed (a lognormal in this case) distribution where the mean is pulled towards the heavy tail; consequently, the majority of observations lie below the mean. *Right:* PDF of the Cauchy distribution, where the mean is undefined. Intuitively, the expected value integral (mean) diverges into an indeterminate form of $\infty - \infty$, as the "average" of the right tail tends to positive infinity while the left tail tends to negative infinity. Practically, the more data we have, the bigger the fluctuation of the mean.

This issue is further amplified when the population mean is used as the indicator of successful adaptation. As the results from log-GP indicate, the equilibrium population follows a heavy-tailed distribution. In such cases, relying on the mean as a definitive measure of adaptation may obscure the underlying evolutionary dynamics, potentially failing to capture the true state of the population.

Although the equilibrium population PDF can be guessed from the results of IBS, for further analysis it is beneficial to formalize our model in such a way that we can work directly with the PDF in a deterministic manner. The advantages of this approach can be fully utilized due to the low dependency of evolutionary dynamics on population size. Such a formalization, as well as a detailed examination of the aforementioned trade-offs, is provided in the next chapter (3).

Table 4: **Overview of mechanisms which prevent optimal adaptation**, their principles, and references. While not exhaustive, this table summarizes the primary constraints on adaptive evolution.

| Phenomena | Mechanism Description | References |
| --- | --- | --- |
| Trade-off dynamics | An organism cannot be the best in all characteristics. One cannot be the fastest while simultaneously having the strongest armor. This often leads to compromise solutions — good enough in both, but not perfect in either. | Garland [2014] |
| *Genetic and developmental constraints* | | |
| Pleiotropy | A single gene can influence multiple traits. The optimal allele for one trait might be sub-optimal for another trait, creating a trade-off. | Zhang [2023] |
| Covariance between traits | Arises from linkage disequilibrium, pleiotropy, or geometric constraints. Selection acting on one trait causes a correlated response in another trait. This correlated response can be maladaptive, which drives trade-off dynamics. | Price and Langen [1992] |
| Developmental constraints | The ontogenetic development of an organism is orchestrated by a complex, highly canalized system of developmental pathways. Some adaptations are simply not possible because of the structure of these developmental pathways. | Smith et al. [1985] |
| *Demographic and spatial constraints* | | |
| Inbreeding depression | Reduction in fitness due to mating between close relatives. This increases homozygosity, reducing overall population viability and adaptive potential. | Charlesworth and Charlesworth [1987] |
| Outbreeding depression and Gene flow swamping | Mating between individuals from genetically distinct populations disrupts adaptive gene complexes or introduces alleles unsuited to the local environment, lowering offspring fitness. | Lenormand [2002] and Whitlock et al. [2013] |
| *Historical, ecological, and environmental constraints* | | |
| Phylogenetic inertia | Evolution can only work with existing ancestral structures. Future adaptations are constrained by this inherited blueprint, limiting the ability to evolve completely novel optimal solutions. | Blomberg and Garland [2002] and Shanahan [2011] |
| Local optima | In a complex fitness landscape, a population may reach a local adaptive peak. To reach a higher global optimum, it would have to cross a "fitness valley" of lower fitness, which natural selection generally opposes. | Obolski, Ram, and Hadany [2018] |
| Moving targets | Driven by fluctuating environments or co-evolution (Red Queen dynamics). Because the environment or interacting species constantly change, the population must continually evolve just to survive, never achieving stable optimality. | Brockhurst et al. [2014] |

### 4 Individual based simulation results

The results of IBS show a series of similarities and differences in the evolutionary dynamics between models with mean-dependent variance and the classical GP model and PVDI model.

#### 4.1 Similarities and differences to GP

The GP model under soft selection produces a very simple evolutionary dynamic, which is shown in the left column of Fig. 7. The population distribution quickly stabilizes [Bulmer 1971] and then undergoes a constant shift toward the selection (phenotypic) optimum in each generation [Falconer and Mackay 2009, Chap. 11]. Once the population mean reaches the optimum, the population enters an equilibrium state. This process is highly predictable; even for a very small population (e.g., 40 individuals), where stochasticity plays a more prominent role in the evolutionary process, the overall trend remains consistent. Population size appears to have a negligible impact on the rate of adaptation (see also the supplementary material to Tureček et al. [2019]). log-GP, as well as MPVI, share with the GP a low dependency on population size (see Figs. 8 and 13) and high predictability. The first difference lies in the speed of adaptation. The constant shift of the GP is replaced by accelerating adaptation (see Fig. 7). If the variability of the population increases with the trait value, this leads to an increase in the response to selection and faster adaptation. A detailed derivation of the adaptation speed is provided in Chapter 4.2. The most striking and puzzling difference is that the population mean does not stabilize at the selection optimum, raising the question of whether the adaptation is successful. This phenomenon is discussed in detail in Chapter 4.3, and its interpretation is provided in Chapters 3.11 and **??**.

#### 4.2 The adaptation process under directed soft selection

In GP (under soft selection), the same amount of heritable variance is present in every generation; this leads to the same evolutionary response under directed selection (i.e., until the population starts to reach the optimum). This produces a constant change in the mean in every generation, resulting in linear adaptation [Falconer and Mackay 2009, Chapter 11].

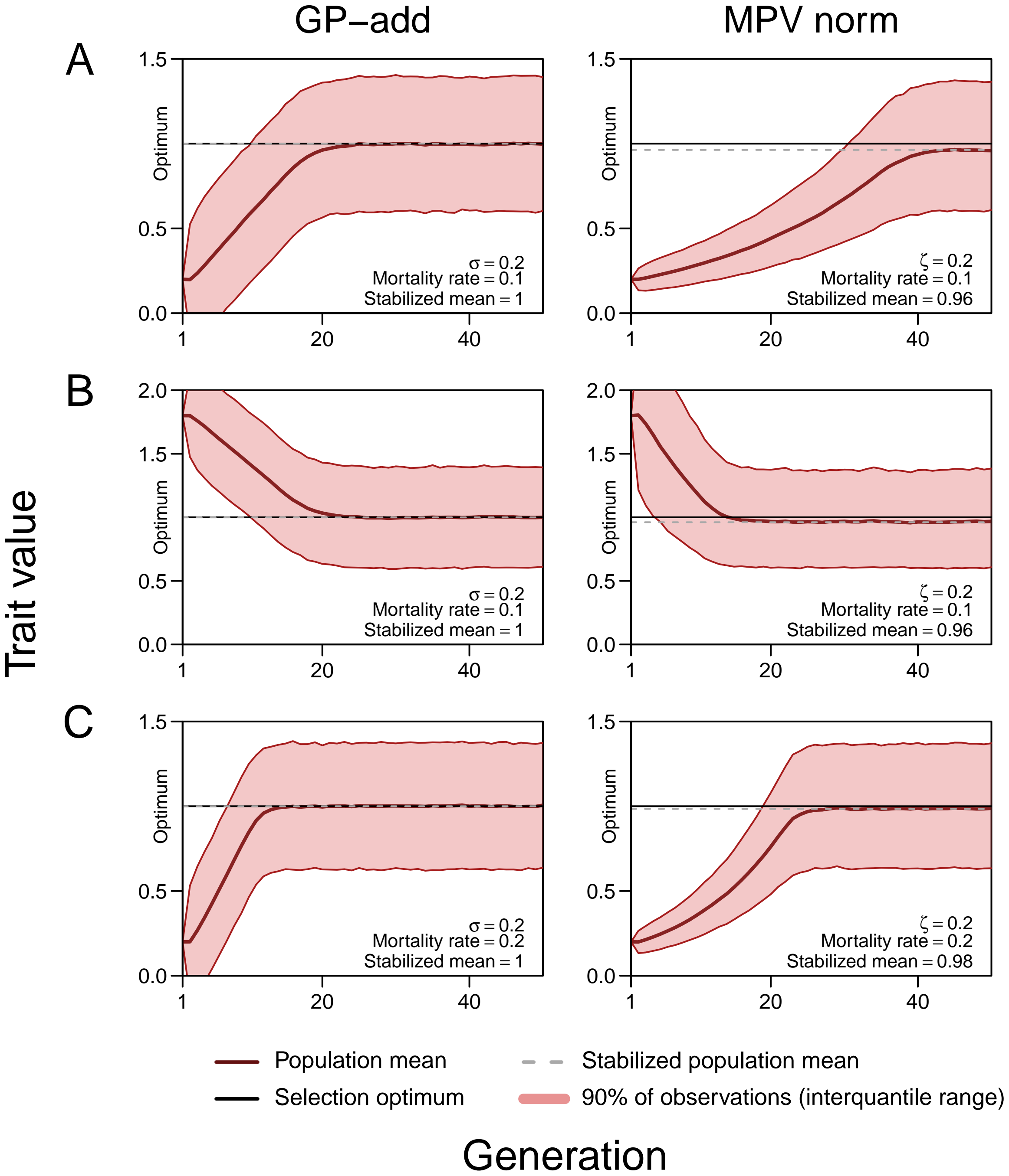

Figure 7: **Comparison of constant offspring variance and mean proportional variance inheritance (MPVI).** The left panel shows population evolution under soft selection with standard Galton–Pearson inheritance model (GP) inheritance (constant offspring variance). During directional selection, the trait mean shifts linearly and stabilizes perfectly at the optimum. The right column shows a similar scenario, but the offspring variance depends linearly on the parental mean ($\mathrm{Var}_{\text{offs}} = \zeta \cdot \mu$). Here, adaptation accelerates, producing an exponential trajectory. The population mean does not stabilize at the optimum, but at a specific, typically lower, point determined solely by the selection and reproduction parameters, regardless of the initial population. In all panels, the population size is $N = 10,000$.

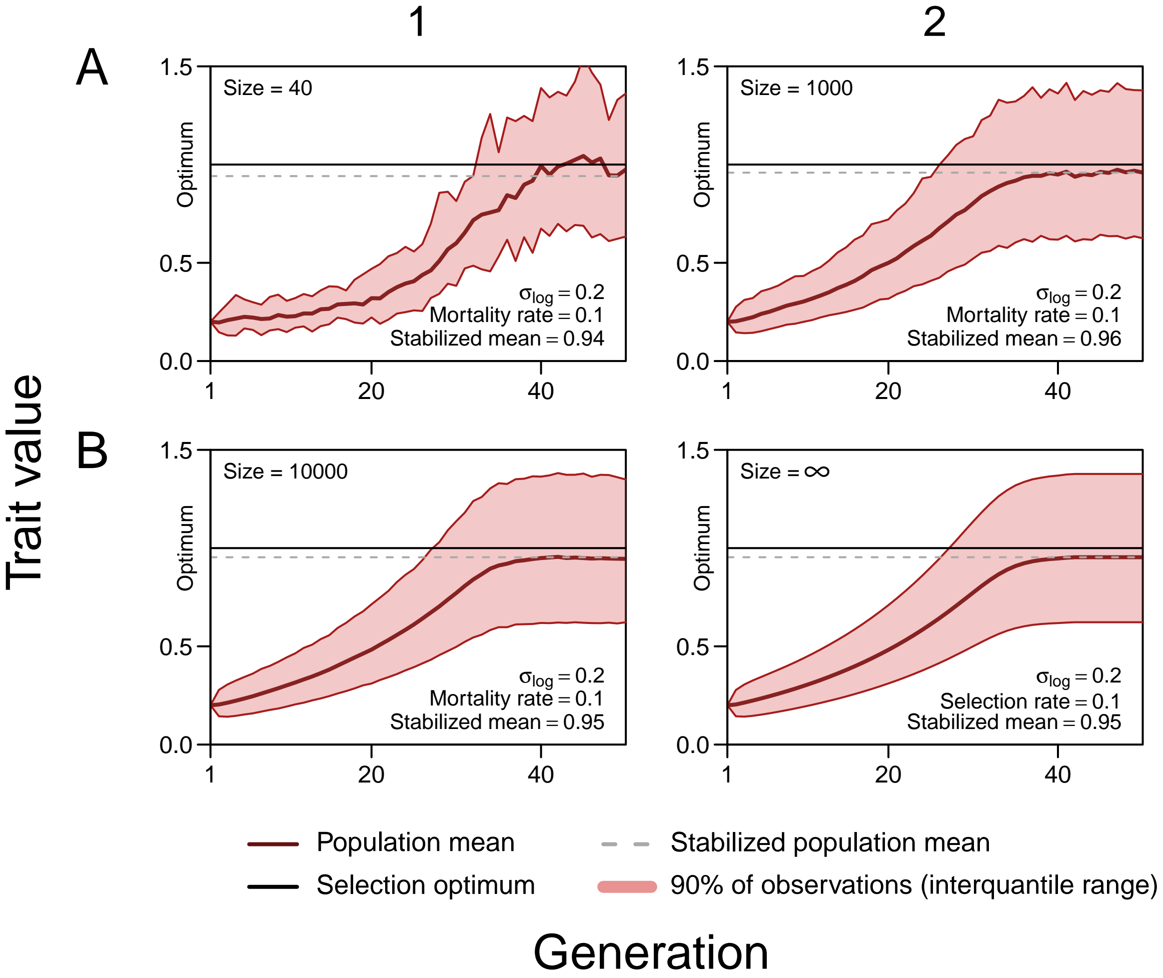

Figure 8: **Evolutionary dynamics across different population sizes.** All four panels illustrate the evolutionary dynamics under Galton–Pearson inheritance model on the logarithmic scale reproduction ($\sigma_{\log} = 0.2$) and weak soft selection ($m = 0.1$). The panels represent different population sizes: (A1) $N = 40$, (A2) $N = 1,000$, (B1) $N = 10,000$, and (B2) depicts the limiting case for an infinite population, obtained by the continuous density-based modeling as described in Chapter 3. Both the overall trajectory and the stabilized mean remain consistent across all tested population sizes, indicating that the equilibrium state is independent of the population scale.

In the case of log-GP, an exponential increase in the trait value can be observed in subsequent generations under directional selection. Under strictly directional soft selection, where all individuals reside below or above the selection (phenotypic) optimum, the selection processes on normal and logarithmic scales are equivalent, as a fixed proportion of the population fails to reproduce. Because the process is additive on the logarithmic scale, it increases linearly on that scale, resulting in an exponential increase on the normal scale. This perfectly matches the results of our simulation (see Fig. 10).

In the case of MPVI models, we can follow a similar derivation as for classical GP adaptation. The response to selection is given by the Breeder's equation

$$R_n = h^2 \cdot S_n, \tag{31}$$

where $S_n$ is the selection differential and $h^2$ is the narrow-sense heritability. $h^2$ is given by the slope of the regression line, regardless of the fact that the residuals are heteroskedastic. The regression coefficient is determined to be 1 since the offspring are chosen from $\mathcal{N}(\mu, \mu \cdot \zeta)$ and no additional environmental variance is added. For truncation selection, the selection differential $S$ can be expressed as:

$$R_n = 1 \cdot S_n = i \cdot \sigma_n = i \cdot \sqrt{V_n}, \tag{32}$$

where $i$ is the selection intensity and $\sigma_n$ is the standard deviation of the trait values in the population in the $n$-th generation [Falconer and Mackay 2009, p. 189]. The population variance in the $n$-th generation, $V_n = \sigma_n^2$, can be decomposed using the law of total variance into the variance of the parental means $\mu$ and the mean value of the variance of the offspring around these means, which is defined in the MPVI model as $(\zeta \cdot \mu)^2$:

$$V_n = \text{Var}(\mu) + \mathbb{E}[(\zeta \cdot \mu)^2] \tag{33}$$

$\zeta$ can be taken out of the expected value since it is a constant. From the formula for the calculation of variance ($\text{Var}(X) = \mathbb{E}[X^2] - (\mathbb{E}[X])^2$), we can express $\mathbb{E}[\mu^2]$:

$$V_n = \text{Var}\,(\mu) + \zeta^2 \cdot \left((\mathbb{E}[\mu])^2 + \text{Var}(\mu)\right) \tag{34}$$

$$V_n = \text{Var}(\mu) \cdot \left(1 + \zeta^2\right) + \zeta^2 \cdot (\mathbb{E}[\mu])^2 \tag{35}$$

$\mathbb{E}[\mu]$ is just the population mean $\overline{Z_n}$. The variance term can be decomposed into the variance of each parent, yielding:

$$V_n = \text{Var}\left(\frac{P_1 + P_2}{2}\right) \cdot (1 + \zeta^2) + \zeta^2 \cdot \overline{Z_n}^2$$

$$V_n = \left(\frac{1}{4}\,\text{Var}(P_1) + \frac{1}{4}\,\text{Var}(P_2)\right) \cdot (1 + \zeta^2) + \zeta^2 \cdot \overline{Z_n}^2$$

$$V_n = \frac{1}{2} V_{S,n-1} \cdot (1 + \zeta^2) + \zeta^2 \cdot \overline{Z_n}^2 \tag{36}$$

The population variance in the $n$-th generation depends recursively on the variance of the selected parents from the previous generation $V_{S,n-1}$ and on the mean of the population in the current generation $\overline{Z}_n$. Assuming a constant variance reduction factor $k$ due to directional soft truncation selection, we can express this as:

$$V_n = \frac{1}{2}(1 - k)(1 + \zeta^2) \cdot V_{n-1} + \zeta^2 \cdot \overline{Z_n}^2 \tag{37}$$

Obtaining a closed-form analytical solution for this trajectory would require solving a non-linear difference equation. Furthermore, since the standard Bulmer's [Bulmer 1971] approximation for the variance reduction factor ($k = i(i - x)$) cannot be reliably applied due to the skewness of the phenotype distribution caused by MPVI inheritance, the terms of this sequence were instead computed numerically for various combinations of $k$ and $i$. The results consistently showed an exponential adaptation trajectory; a numerical approximation is illustrated in Fig. 10, which is consistent with the adaptation trajectory obtained from the directional soft selection MPVI IBS simulations (depicted in the middle panel of Fig. 10).

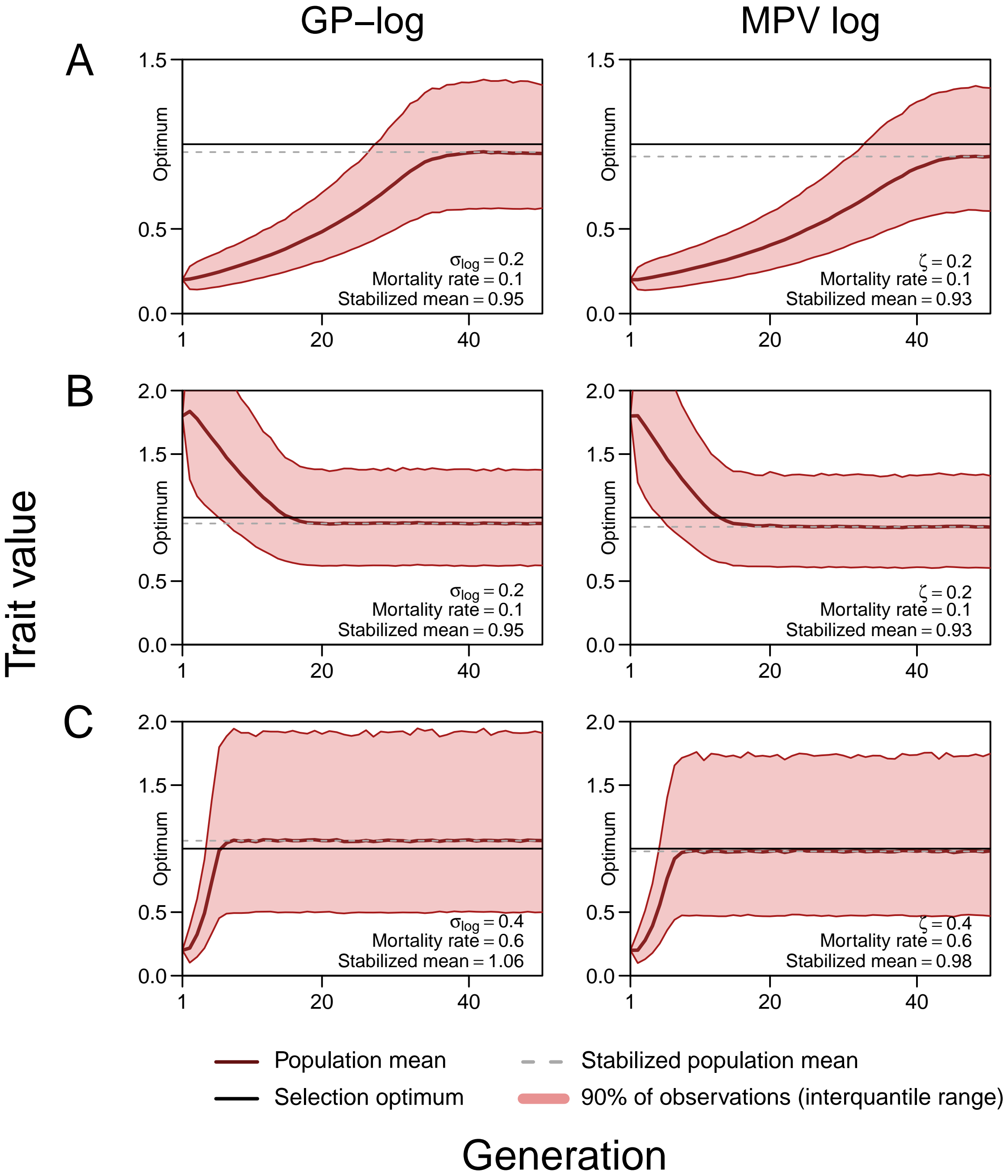

Figure 9: **Comparison of Galton–Pearson inheritance model on the logarithmic scale (log-GP) and mean proportional variance inheritance (MPVI) log-normal.** The left panels show evolution under soft selection with log-GP inheritance. During directional selection, the trait mean shifts linearly and stabilizes perfectly at the optimum. The right column shows a similar scenario, but the offspring variance depends linearly on the parental mean ($\text{Var}_{\text{offs}} = \zeta \cdot \mu$). Here, adaptation accelerates, producing a parabolic trajectory. The population mean does not stabilize at the optimum, but at a specific, typically lower, point determined solely by the selection and reproduction parameters, regardless of the initial population. In all panels, the population size is $N = 10,000$.

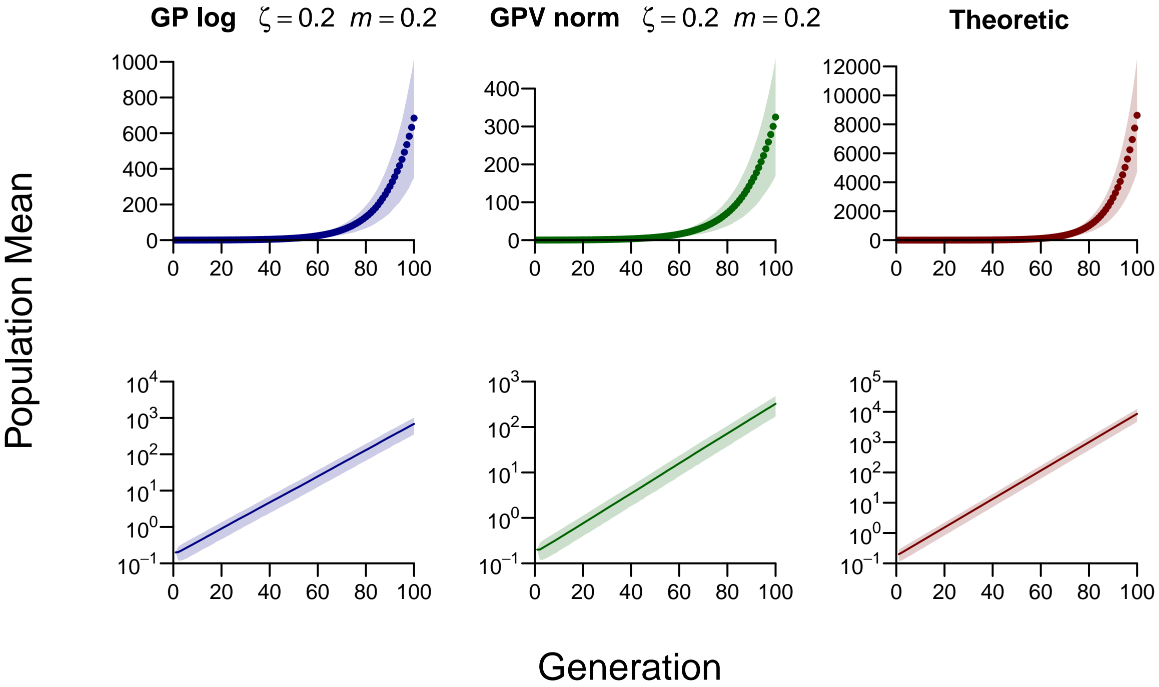

Figure 10: **Evolutionary trajectories under directional soft selection.** Simulated results from the Galton–Pearson inheritance model on the logarithmic scale (log-GP) model (blue) and the mean proportional variance inheritance (MPVI) model with a normal distribution (green) — both with a population size of $N = 10,000$ — are compared with the theoretical MPVI model (red) over 100 generations. The top row shows population means on a linear scale, while the bottom row uses a logarithmic scale to illustrate the exponential growth phase. Solid lines and points denote the mean; shaded regions represent $\pm 2$ standard deviation. The theoretical trajectory (red) represents a single iterative computation using parameters $\zeta = 0.2$, $i = 0.5$, and an adjusted $k = 0.45$. Similar dynamics were observed across other parameter combinations.

#### 4.3 Deviation of population mean from optimum

While in the case of GP inheritance under soft or GFF selection, the population mean stabilizes perfectly at the selection (phenotypic) optimum (see the left column of Fig. 7 and panel $A$ in the left column of Fig. 12) for all parameter combinations, this does not generally hold for the other investigated models. The point at which the population mean stabilizes depends on the reproduction and selection functions and their respective parameters. This point remains the same regardless of the population size (see Fig. 13) and whether the population approaches equilibrium from below or from above (see the first two rows of Figs. 7 and 9). A comprehensive analysis of this deviation dependence was performed. For a given reproduction function, selection function, and number of parents, the dependence of the deviation on the selection parameter and the variance parameter of the reproduction function was investigated. The results are shown in Figs. 11, 12, and 13[6]

**MPVI** See Fig. 11. Under soft selection, MPVI exhibits a simple pattern across varying selection parameters and the variance dependence parameter $\zeta$. The deviation increases with higher $\zeta$ and weaker selection (i.e., small $m$ for soft selection or high $\omega$ for GFF). This deviation is strictly negative, and parameter combinations yielding a specific outcome form an approximately straight line. For a small $\zeta$ and weak selection, the deviations are negligible. Interestingly, for a low $\zeta$ and stronger selection, a cluster of extremely small positive deviations emerges (up to $\sim 0.01$).

Negative deviations are more pronounced under log-normal MPVI reproduction, whereas the cluster of positive deviations is larger under normal MPVI; however, the maximum magnitude of these positive deviations remains roughly the same. When considering more than two parents, the deviations decrease (compare the first and second rows of Fig. 11).

When the system is under GFF selection, the overall pattern remains similar: weak selection and a high $\zeta$ cause the population mean to stabilize below the selection (phenotypic) optimum. However, the shape of this relationship differs (compare the right panel of Fig. 12 with Fig. 11). Negative deviations span a broader area, and the con-

[6] The analogous plots for all analyzed parameter combinations are provided in Supplementary information 4.

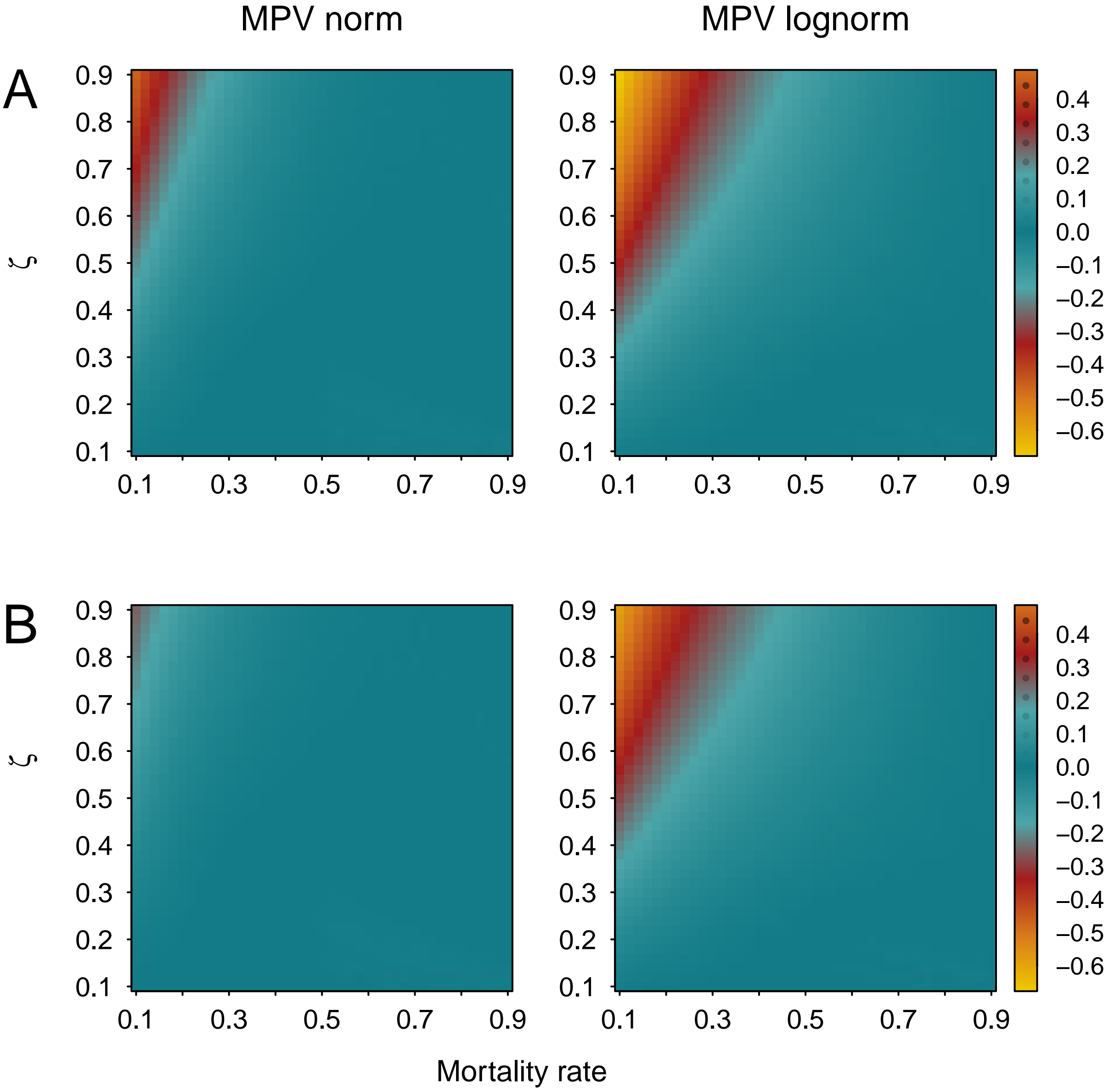

Figure 11: **mean proportional variance inheritance (MPVI) deviances from the selection optimum.** The figure displays the population mean deviance from the selection optimum for various combinations of $\zeta$ and $m$ (mortality) under mean proportional variance inheritance (MPVI) reproduction and soft selection. In all panels, the population size is $N = 10,000$. Row **A** shows results for biparental inheritance, while Row **B** displays the case with four parents. Note that weaker selection (lower $m$) and a higher proportionality of offspring variance to the parental mean ($\zeta$) result in a greater deviation. This effect is slightly attenuated in the case of multiparental inheritance.

tours of equal deviation are more circular, although the maximum negative deviation is smaller. Positive deviations are restricted to a smaller area of the parameter space, but their maximum magnitude remains the same ($\sim 0.01$).

**log-GP** See Fig. 13. In the case of log-GP, the pattern is more complex. While the negative deviations under weak selection (small $m$ for soft selection, high $\omega$) and high offspring dispersion ($\sigma_{\log}$, a constant value of offspring variance on the logarithmic scale, which on the normal scale determines that the offspring variance depends on the magnitude of parental traits) remain, they occupy a smaller area of the parameter space, and the deviations are less pronounced; however, under strong selection, the population mean stabilizes high above the selection (phenotypic) optimum. Positive deviations occupy most of the investigated parameter space.

With an increasing number of parents, both the area and magnitude of positive deviations shrink. The area of negative deviations increases; however, their magnitude decreases.

Under GFF, the area of negative deviations increases; on the other hand, their magnitude decreases significantly. The area of positive deviations shrinks slightly, and the contours of equal deviation are straighter; their maximum magnitude, however, stays roughly the same (compare the left panel of Fig. 12 with Fig. 13).

**Equilibrium population distribution** Equilibrium population distributions are specific to the given reproduction and selection scenarios, as well as their parameterization. Generally, the larger the deviation of the population mean from the selection (phenotypic) optimum, the more highly skewed the distributions become. Interestingly, this applies not only to the inherently skewed log-GP and log-normal MPVI models, but also to the normal MPVI model (despite it being composed of normal distributions). Conversely, when the deviation from the optimum remains small, even the typically skewed log-GP and log-normal MPVI distributions appear approximately normal. Some examples are shown as histograms in Fig. 14. Similar figures for all corners and the middle of the parameter space can be found in Supplementary information 4.

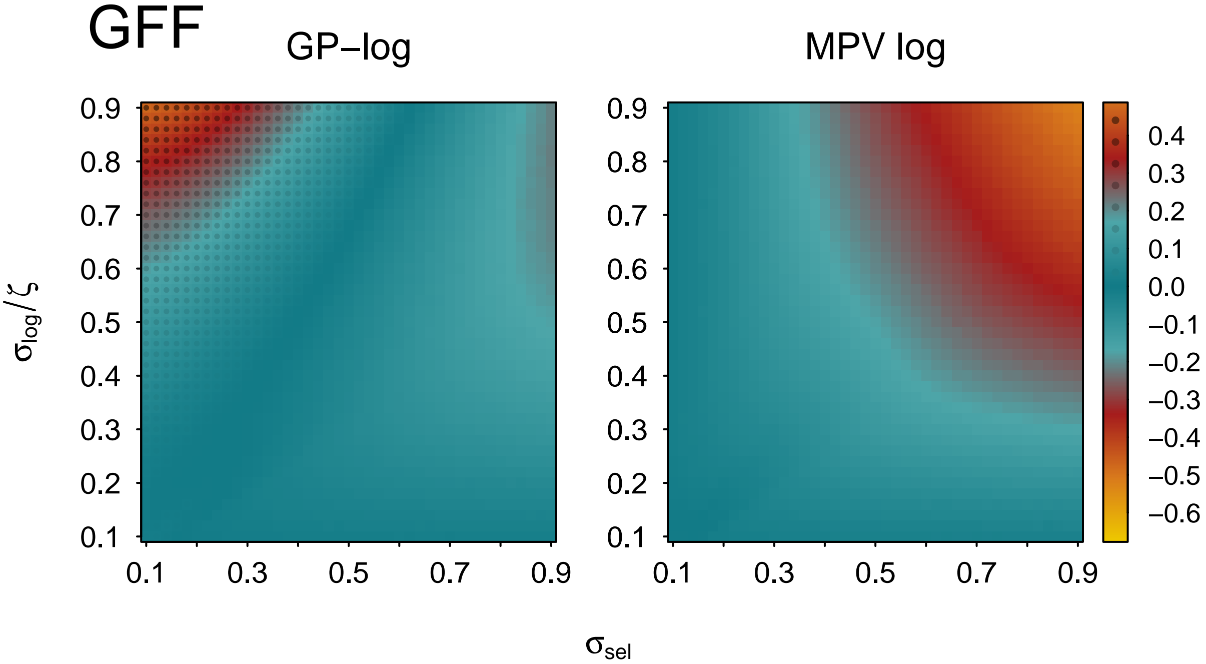

Figure 12: **Deviations from the selection (phenotypic) optimum under Gaussian fitness function (GFF) selection.** In all panels, the population size is $N = 10,000$. The left figure shows deviations from the selection optimum for biparental Galton–Pearson inheritance model on the logarithmic scale (log-GP) inheritance under GFF selection across a range of $\sigma_{\log}$ and $\omega$ (higher $\omega$ indicates weaker selection). The right figure is analogous but features mean proportional variance inheritance (MPVI) log-normal biparental MPVI reproduction. For high values of $\sigma_{\log}$ or $\zeta$, weaker selection leads to greater negative deviations from the optimum. In the case of log-GP, strong selection leads to a positive deviation from the optimum. Low $\sigma_{\log}$ or $\zeta$ values result in the population mean stabilizing at the selection optimum. This pattern is consistent with observations from scenarios involving soft selection; however, the observed shape of these patterns differs slightly.

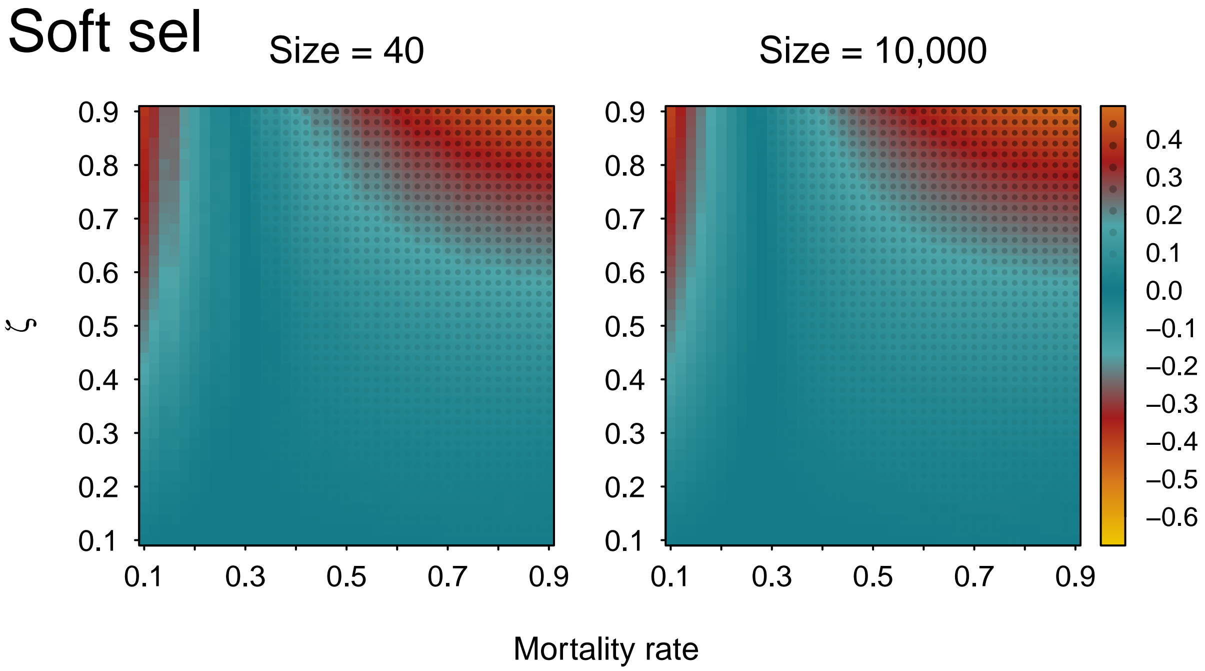

Figure 13: **Galton–Pearson inheritance model on the logarithmic scale (log-GP) deviations under soft selection.** The heatmaps illustrate the deviation of the population mean from the selection optimum as a function of the inheritance parameter $\zeta$ and the mortality rate $m$. Results are compared for two distinct population sizes: $N = 40$ (left panel) and $N = 10,000$ (right panel). The high degree of similarity between the two plots indicates that the observed evolutionary dynamics are robust and largely independent of the population scale.

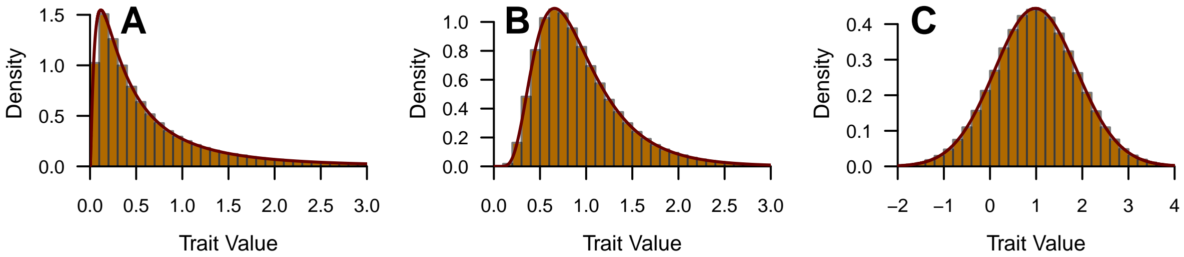

Figure 14: **Comparison of the final populations from the individual-based simulations (IBS) and the continuous density-based modeling (CDBM)**. The histogram shows the distribution of individuals over the last 10 generations from the IBS runs. The dark red line represents the theoretical distribution of individuals in the population obtained by the CDBM, as described in Chapter 3. **A:** Galton–Pearson inheritance model on the logarithmic scale under Gaussian fitness function selection, $\sigma_{\log} = 0.9,\ \omega = 0.9$; **B:** mean proportional variance inheritance (MPVI) log-normal under soft selection, $\zeta = 0.5,\ m = 0.5$; **C:** MPVI normal under soft selection, $\zeta = 0.9,\ m = 0.1$.

### 5 Continuous model results

To comprehensively explore the parameter space while managing computational demands, the equilibrium population distributions and their deviations from the optimum were analyzed on a sparse parameter grid ($\zeta, \sigma_{\log}, m, \omega \in [0.1, 0.9]$ with a step size of 0.2). The trait values $x$ were discretized over the interval $[0.001, 20]$ for the log-GP and MPVI log-normal models, and $[-9, 11]$ for the MPVI normal and GP models, using a step size of $dx = 0.01$. The full results for all analyzed parameter combinations are provided in Supplementary information 4. For detailed visualizations, such as those shown in the main text, a finer resolution with $dx = 0.001$ was used.

The CDBM provides results that perfectly match the outcomes of the IBS, as can be seen in Figs. 14[7] and 8. The log-GP produces strongly skewed equilibrium population PDFs under weak selection and high $\sigma_{\log}$ (panels *B* and *C* on the left of Fig. 15 and the entire Fig. 16). Similarly, in the case of MPVI models, the high proportionality of the offspring variance to the parental mean trait values leads to heavily skewed PDFs across the entire range of selection pressures (see Fig. 16).

The results highlight an artifact caused by the handling of offspring variance for parents with a negative mean in the normal MPVI model. The uniform offspring of these parents produce a spike directly above zero under high $\zeta$ and weak selection in both the GFF and soft selection scenarios (see Fig. 16, *C*). The rapid increase in offspring variance in scenarios with high $\zeta$, linked to the lack of proportionality between offspring variance and the parental mean below zero, causes two different patterns of the offspring distribution across the entire population. Their transition manifests as a sharp spike just above zero. Since this reproduction scenario primarily serves as a simplified theoretical baseline to explain the investigated phenomena and does not have a meaningful cultural or biological interpretation, this distributional artifact is of little practical concern. Notably, out of all analyzed parameter combinations, the extreme scenario ($\zeta = 0.9, m = 0.1$) was the only one that failed to converge under the TVD convergence criterion of $\Delta < 10^{-6}$. In this case, the population oscillates, with differences remaining on the order of $\Delta \sim 10^{-3}$. Nevertheless, despite failing to meet an arbitrarily chosen convergence criterion,

[7] A comparison of equilibrium populations obtained from the IBS and the CDBM for a representative sample of the investigated parameter space is provided in Supplementary information 4

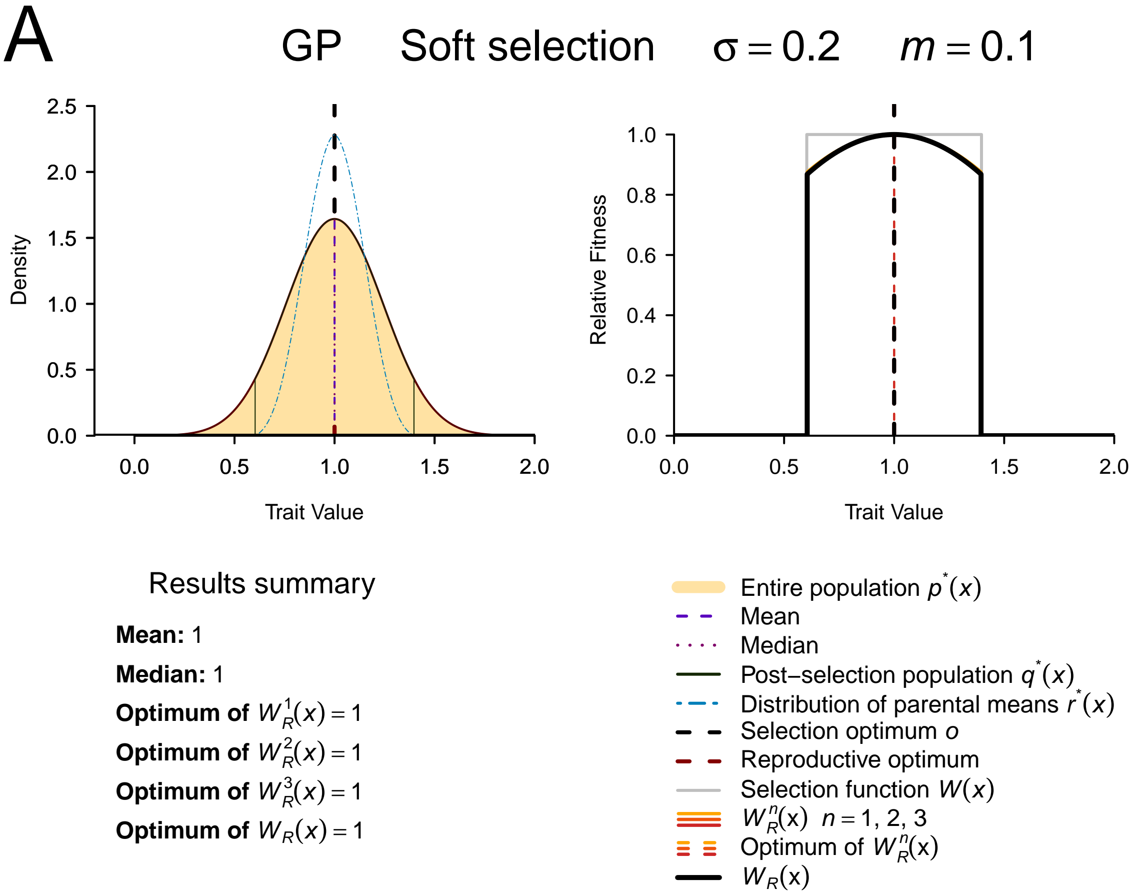

Figure 15: **CDBM results of GP models.** The left figure in each panel shows a summary of the CDBM, while the right figure depicts the results of the fitness analysis; below these, a legend and a numerical summary of the fitness analysis are provided. Here, $W_R^n$ denotes fitness in terms of reproducing descendants in the $n$-th generation, while $W_R$ represents the limiting case. Panel $A$ shows the results for additive GP. The equilibrium population is perfectly normal; the population mean and reproductive optima align perfectly with the selection optimum. In panels $B$ and $C$ the results of the GP on the log scale are depicted; the top panel shows results under soft selection, and the bottom panel shows results under GFF selection. Notably, in both cases, the population at equilibrium deviates from a log-normal distribution. The reproductive optimum does not match the selection optimum, but the optima for all subsequent generations coincide at the same point. In the log-GP model, these various optima cannot generally be predicted from summary statistics such as the mean or median.

### B GP–log Soft selection $\sigma_{\log} = 0.5$ $m = 0.5$

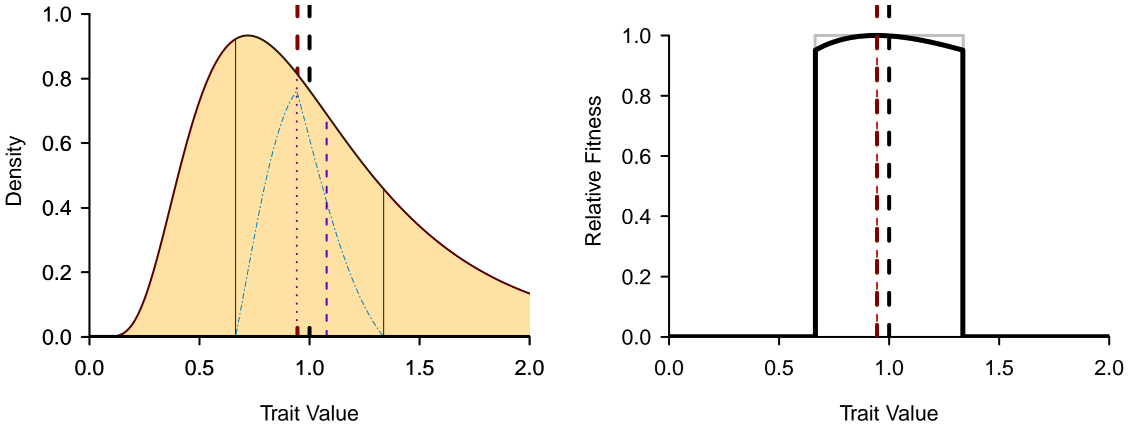

Results summary

**Mean:** 1.0777

**Median:** 0.942

**Optimum of** $W_R^1(x) = 0.945$

**Optimum of** $W_R^2(x) = 0.945$

**Optimum of** $W_R^3(x) = 0.945$

**Optimum of** $W_R(x) = 0.945$

### C GP–log GFF selection $\sigma_{\log} = 0.5$ $\sigma_{\text{sel}} = 0.9$

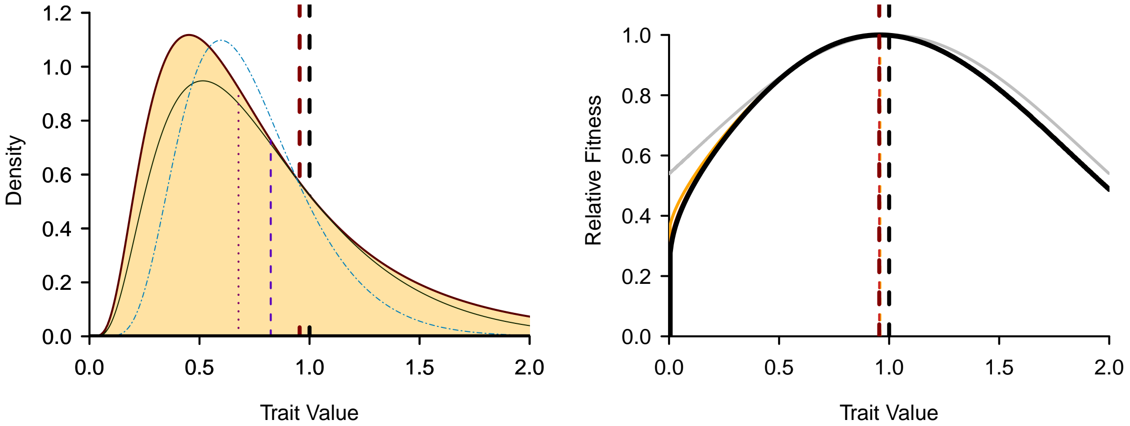

Results summary

**Mean:** 0.8237

**Median:** 0.6772

**Optimum of** $W_R^1(x) = 0.96$

**Optimum of** $W_R^2(x) = 0.955$

**Optimum of** $W_R^3(x) = 0.955$

**Optimum of** $W_R(x) = 0.955$

### A  MPV lognormal  Soft selection  $\zeta = 0.5$  $m = 0.7$

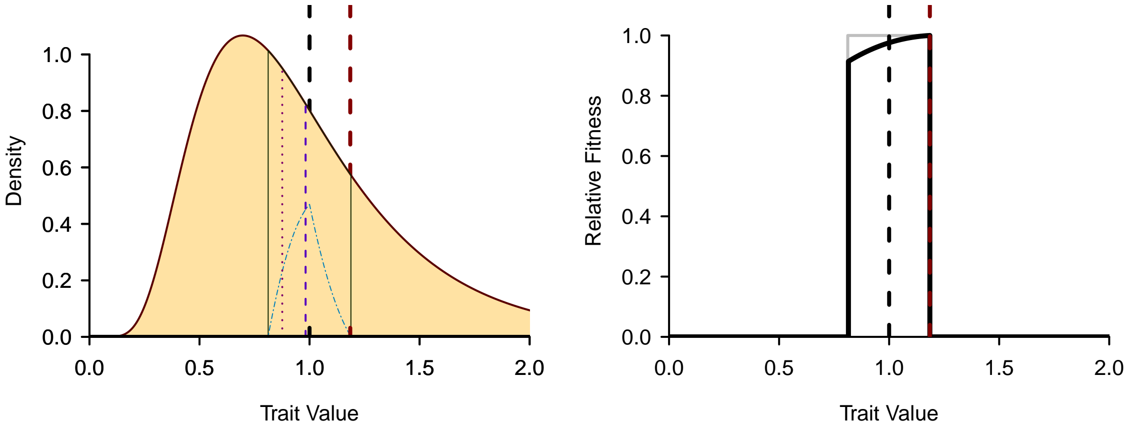

Results summary

**Mean:** 0.9821
**Median:** 0.876
**Optimum of** $W_R^1(x) = 1.185$
**Optimum of** $W_R^2(x) = 1.185$
**Optimum of** $W_R^3(x) = 1.185$
**Optimum of** $W_R(x) = 1.185$

Entire population $p^*(x)$
Mean
Median
Post−selection population $q^*(x)$
Distribution of parental means $r^*(x)$
Selection optimum $o$
Reproductive optimum
Selection function $W(x)$
$W_R^n(x)$ $n = 1, 2, 3$
Optimum of $W_R^n(x)$
$W_R(x)$

### B  MPV lognormal  Soft selection  $\zeta = 0.9$  $m = 0.1$

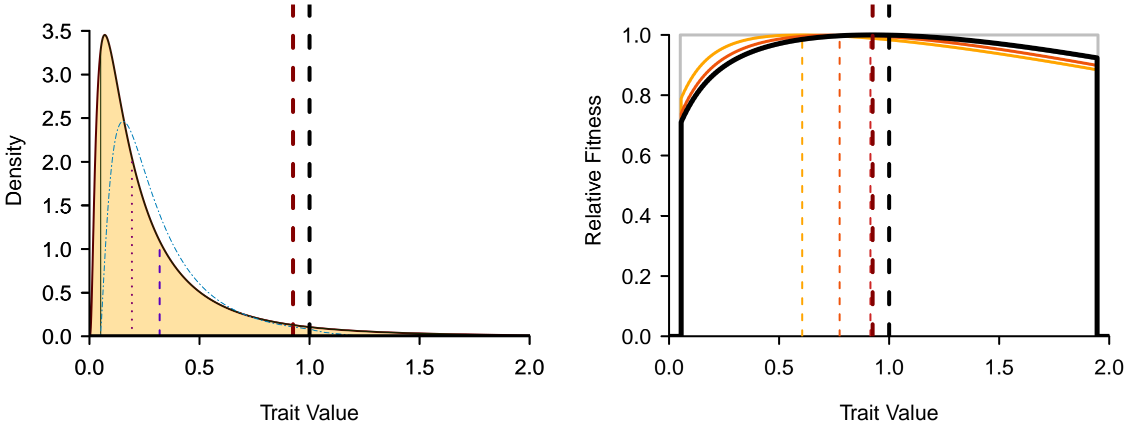

Results summary

**Mean:** 0.3189
**Median:** 0.193
**Optimum of** $W_R^1(x) = 0.605$
**Optimum of** $W_R^2(x) = 0.775$
**Optimum of** $W_R^3(x) = 0.865$
**Optimum of** $W_R(x) = 0.925$

Entire population $p^*(x)$
Mean
Median
Post−selection population $q^*(x)$
Distribution of parental means $r^*(x)$
Selection optimum $o$
Reproductive optimum
Selection function $W(x)$
$W_R^n(x)$ $n = 1, 2, 3$
Optimum of $W_R^n(x)$
$W_R(x)$

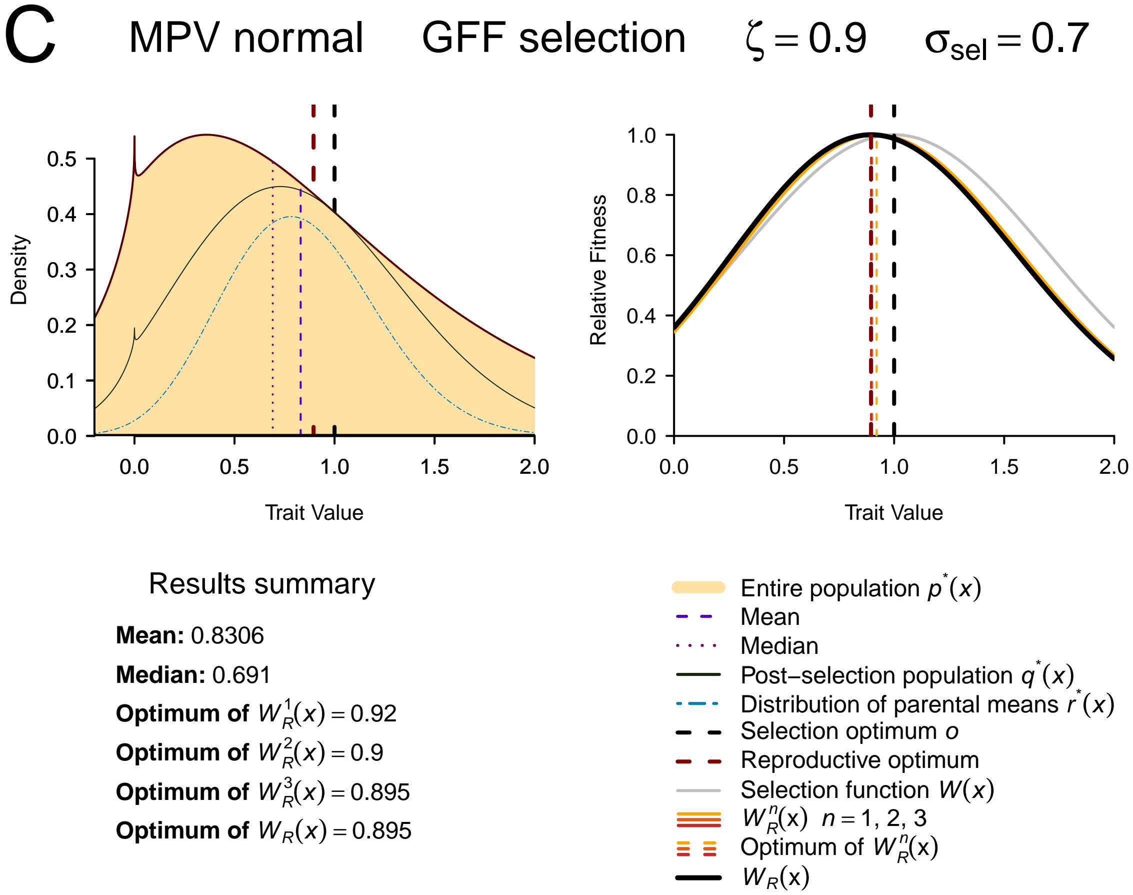

Figure 16: **CDBM results of MPVI models.** For a detailed description of the panel layout and the notation, see the caption of Figure 15. Results for the MPVI log-normal reproduction function under soft selection are shown in panels *A* and *B*. The equilibrium population does not match any canonical probability distribution. Panel *A* illustrates a scenario where reproductive fitness increases beyond the selection optimum, consistent with the findings detailed in Chapter 3.11. In panel *B*, we can see that under MPVI models, the phenotype maximizing reproductive success in a single generation may prove suboptimal in subsequent generations. A similar but weaker effect is present under the GFF scenario (not shown, see Supplementary information 4). In panel *C*, the results of the MPVI normal distribution under GFF selection are depicted. Fitness optima in subsequent generations differ, but they are always below (or equal to) the selection optimum. In the left figure, we can see a spike caused by the way the offspring variance for parental sets with a negative mean is handled. In any scenario, reproductive optima cannot generally be predicted from summary statistics such as the mean or median.

the resulting PDF still accurately captures the outcomes observed in the IBS simulations (the corresponding figure is provided in Supplementary information 4, page 28).

The deterministic outcome in the form of a discretized PDF of the equilibrium population under the given conditions allows for a comprehensive analysis of fitness in terms of reproductively successful progeny in subsequent generations.

### 6 Fitness analysis results

The MGRF was calculated using the CDBM results described in the previous chapter. For the broad analysis presented in Supplementary information 4, fitness was evaluated on a grid from 0 to 1.2 with a step size of 0.02. For the results shown in the main text (Figs. 15, 16, and 17), fitness was evaluated from 0 to 2 with a step size of 0.005.

The canonical GP model produces exactly the expected behavior. The fitness maximum in every generation is located exactly at the selection optimum and decreases slowly and symmetrically with increasing distance from the selection optimum (see Fig. 15, panel *A*). In the case of GFF selection, this occurs across the entire range of phenotypic values. In the case of soft selection, this decrease occurs only until the selection boundaries are reached, at which point fitness drops to zero; the decrease is also slower because all reproducing individuals have an equal probability of becoming a parent.

For scenarios where offspring variance depends on the magnitude of parental traits (log-GP and MPVI models), the fitness optimum in terms of reproductively successful offspring was only occasionally located at the selection optimum and was never perfectly symmetrical. Symmetry and reproductive fitness at the optimum were enhanced by strong selection and low offspring variance parameters ($\zeta$ and $\sigma_{\log}$), especially in case of the GFF model. Soft selection was more prone to a deviation of the maximum reproductive fitness from the selection optimum, due to the fact that all selected individuals reproduce with the same probability (compare in Fig. 15).

For the log-GP, depicted in Fig. 15 panels *A* and *B*, the reproductive optimum was always less than or equal to the selection (phenotypic) optimum, consistent with our prior knowledge described in Chapter 3.11 and visualized on Fig. 4. The exact location of this optimum cannot be predicted using simple summary statistics such as the mean or median. Furthermore, no differences were observed in the maximal fitness across subsequent generations. The shape of $W_R^i(x)$ differs only minimally; with increasing $i$, the values of $W_R^i(x)$ decrease as the number of offspring is propagated through the generations. The overall shape, however, remains the same. These differences are more pronounced under GFF, although the deviation of the maximal reproductive fitness from the selection optimum was smaller under GFF.

A more interesting situation arises with the MPVI models. The major difference is that $W_R^i(x)$ can change in such a way that the fitness optimum in terms of reproductively successful progeny shifts over generations, as can be seen in Fig. 16, although this effect is weaker under GFF. For the normal MPVI model, it is still true that the reproductive fitness optimum is situated below the selection optimum, as expected. For the log-normal MPVI model, the fitness in terms of reproductively successful individuals can be above or below the selection (phenotypic) optimum (Fig. 16), as a simple preliminary analysis of fitness in the first progeny generation for given parental mean $\mu$ suggests (Fig. 5). However, the optima of multigenerational fitness differ slightly, since the distribution of the reproducing population is asymmetric. Once again, summary statistics fail to approximate these optima.

### 7 Evolution under skewed selection functions

The implementation of the additive GP model under a left-skewed selection function (Fig. 17) reveals a significant divergence between population statistics and evolutionary optima. Specifically, the equilibrium population mean is positioned considerably below the selection optimum. In contrast, the reproductive optima across all generations coincide at a single point located only slightly beneath the selection peak. This discrepancy increases with both the offspring dispersion ($\sigma$) and the level of skewness of the selection function ($\omega_{\log}$). Because the population mean—along with the median, mode, and geometric mean—lies below both the reproductive and selection optima, it does not resolve the trade-off between them. Such a trade-off is illusory, since the reproductive optima already maximize the number of progeny in a given generation. The summary statistics of the equilibrium population distribution do not reflect the optima at all. The distribution, and in turn its summary statistics, are simply the result of the interaction between the reproduction mechanism and the selection function. While this holds true for reproductive optima as well, the mechanism of their emergence is fundamentally distinct from that of the equilibrium population distribution. This prevents the summary statistics from reflecting the reproductive optima.

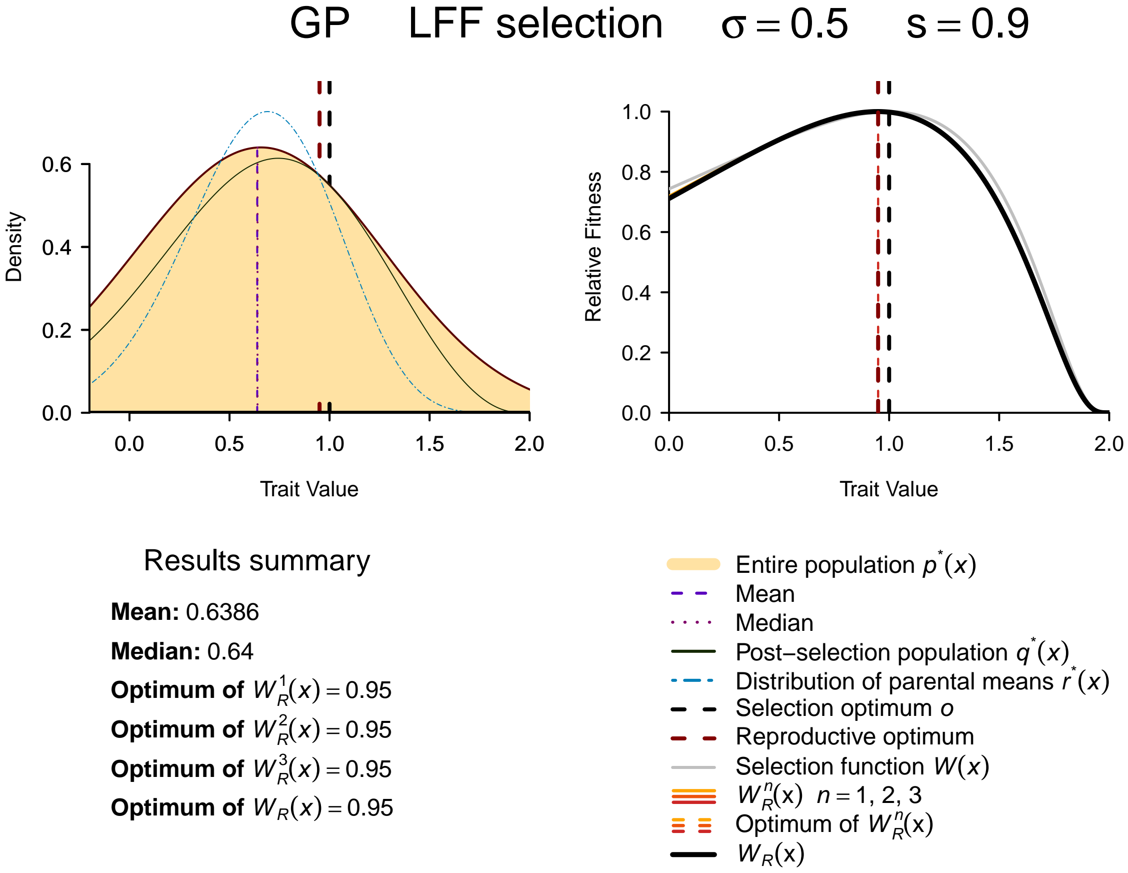

Figure 17: **CDBM results of the additive GP model under left-skewed selection.** For a detailed description of the panel layout and the notation, see the caption of Figure 15. The equilibrium population does not match a normal distribution; it is slightly left-skewed. Its mean is located considerably below the selection optimum, while all reproductive optima lie at the same point, slightly beneath it. Neither the summary statistics of the population at equilibrium nor those of the post-selection population serve as predictors for the reproductive optima.

### 8 Why is best from investigated scenarios

The most straightforward MPVI model operating under a normal distribution encounters a fundamental flaw: positioning a meaningful zero and handling negative values. Our approach to handling the offspring variance of parental sets with a negative mean by applying a uniform offspring distribution introduces an artifact — specifically, a spike immediately adjacent to zero for scenarios with large values of the variance parameter ($\zeta$) and weak selection. This could be resolved simply by increasing the offspring variance symmetrically about the real axis. This is a straightforward approach if we notice that the variance is a square and parameterize it as $(\zeta \cdot \mu)^2$. However, for this to be culturally meaningful, we would need to have a trait with a truly meaningful zero and expect the variance to increase in both directions (political compass scenario mentioned in disscusion of the main text).

For strictly positive cultural traits (e.g., sizes), which inherently possess a meaningful zero, employing a log-normal distribution can overcome these negative-value problems. However, the problem with the direct usage of a log-normal distribution is parameterization. The most straightforward parameterization — simply maintaining the mean of the offspring distribution at the parental mean and making the standard deviation proportional to it — is fundamentally flawed. The core issue is that the mean and standard deviation do not interact in a log-normal distribution in the intuitive manner we expect from Gaussian models. In a log-normal framework, if the variance increases while the arithmetic mean is held constant (or increases relatively slowly), the distribution does not simply widen symmetrically. While a moderate increase in variance initially broadens the "hill" of the distribution, a continued increase, however, narrows it again as the peak is pushed toward zero, where it eventually narrows into a steep spike. Simultaneously, the right tail becomes increasingly heavy. Consequently, the variance is driven by extreme outliers in the right tail rather than a symmetrical spread, meaning that the most probable offspring phenotype (the mode) deviates significantly from the parental mean. This is visualized in Fig. 18. This dynamic causes the majority of the offspring to fall far from the parental mean, primarily below it. This seems highly improbable for a cultural reproduction function, although it might be reasonable for small values of $\zeta$. Overall, this parameterization remains highly speculative. Furthermore, it leads to highly unintuitive behavior regarding fitness in terms of reproducing progeny, which, under strong selection, tends to shift higher than the selection optimum.

Given these speculative dynamics, a more adequate framework, as demonstrated by Hillerova and Tureček [2025], is the classical GP model applied on a logarithmic scale.

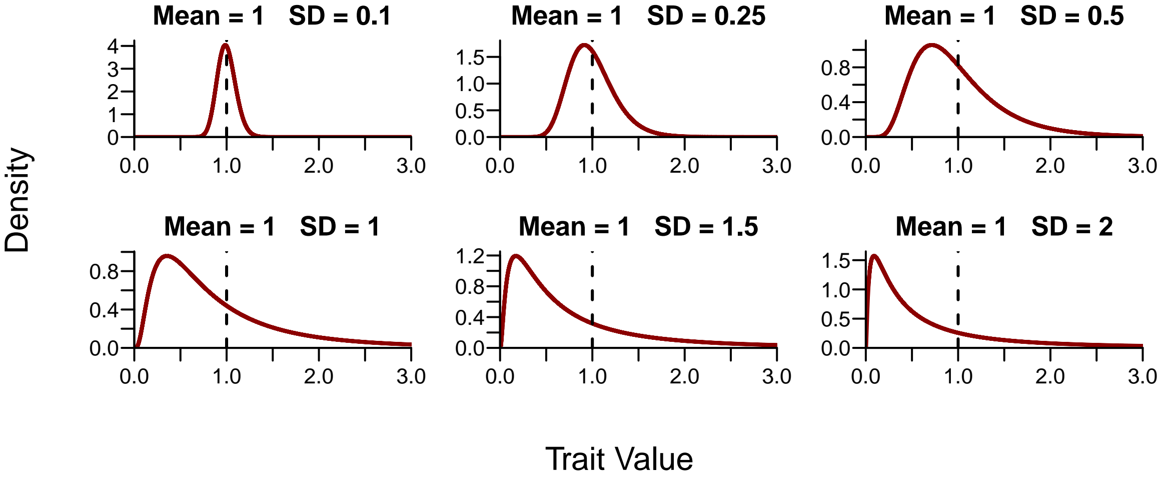

Figure 18: **Dynamics of a log-normal distribution with a constant arithmetic mean.** Increasing the standard deviation from 0.1 to 2 while maintaining a fixed mean (1, dashed lines) does not symmetrically widen the distribution. While it initially broadens, the mode is eventually pushed toward zero into a narrow spike, and the right tail becomes heavily skewed.

This approach perfectly aligns with the theoretical expectations of Weber's law. While their study indicates that offspring variance can potentially increase slightly beyond what is inherently given by a simple logarithmic transformation, the empirically observed MPVI term is exceedingly weak ($\zeta \sim 0.05$). It is worth noting that when the empirical data were analyzed on a non-logarithmic scale, the estimated $\zeta$ values spanned the entire range investigated in this work; however, these non-logarithmic models consistently performed worse than most of the models with logarithmically transformed data.

### References

Barton, N.H., A.M. Etheridge, and A. Véber [Dec. 2017]. “The infinitesimal model: Definition, derivation, and implications”. In: *Theoretical Population Biology* 118, pp. 50–73. ISSN: 00405809. DOI: 10.1016/j.tpb.2017.06.001. URL: https://linkinghub.elsevier.com/retrieve/pii/S0040580917300886 [visited on 01/28/2026].

Blomberg, S. P. and T. Garland Jr [Nov. 1, 2002]. “Tempo and mode in evolution: phylogenetic inertia, adaptation and comparative methods”. In: *Journal of Evolutionary Biology* 15.6, pp. 899–910. ISSN: 1010-061X. DOI: 10.1046/j.1420-9101.2002.00472.x. URL: https://doi.org/10.1046/j.1420-9101.2002.00472.x [visited on 03/18/2026].

Brockhurst, Michael A. et al. [Dec. 22, 2014]. “Running with the Red Queen: the role of biotic conflicts in evolution”. In: *Proceedings of the Royal Society B: Biological Sciences* 281.1797, p. 20141382. ISSN: 0962-8452, 1471-2954. DOI: 10.1098/rspb.2014.1382. URL: https://royalsocietypublishing.org/doi/10.1098/rspb.2014.1382 [visited on 03/18/2026].

Bulmer, M. G. [1971]. “The Effect of Selection on Genetic Variability”. In: *The American Naturalist* 105.943, pp. 201–211. ISSN: 0003-0147. URL: https://www.jstor.org/stable/2459550 [visited on 04/04/2026].

Champagnat, Nicolas, Régis Ferrière, and Sylvie Méléard [May 2006]. “Unifying evolutionary dynamics: From individual stochastic processes to macroscopic models”. In: *Theoretical Population Biology* 69.3, pp. 297–321. ISSN: 00405809. DOI: 10.1016/j.tpb.2005.10.004. URL: https://linkinghub.elsevier.com/retrieve/pii/S0040580905001632 [visited on 03/11/2026].

Charlesworth, D. and B. Charlesworth [1987]. “Inbreeding Depression and its Evolutionary Consequences”. In: *Annual Review of Ecology and Systematics* 18, pp. 237–268. ISSN: 00664162. URL: http://www.jstor.org/stable/2097132 [visited on 03/18/2026].

Crow, Edwin L. and Kunio Shimizu [1988]. *Lognormal distributions: theory and applications*. Statistics, textbooks and monographs 88. New York Basel: M. Dekker. ISBN: 978-0-8247-7803-3.

Falconer, Douglas S. and Trudy Mackay [2009]. *Introduction to quantitative genetics*. 4. ed., [16. print.] Harlow: Pearson, Prentice Hall. 464 pp. ISBN: 978-0-582-24302-6.

Garland, Theodore [Jan. 2014]. “Trade-offs”. In: *Current Biology* 24.2, R60–R61. ISSN: 09609822. DOI: 10.1016/j.cub.2013.11.036. URL: https://linkinghub.elsevier.com/retrieve/pii/S0960982213014553 [visited on 03/18/2026].

Gimelfarb, A [Dec. 1, 1994]. “Additive-multiplicative approximation of genotype-environment interaction.” In: *Genetics* 138.4, pp. 1339–1349. ISSN: 1943-2631. DOI: 10.1093/genetics/138.4.1339. URL: https://academic.oup.com/genetics/article/138/4/1339/6012654 [visited on 02/10/2026].

Hillerova, Pavlina and Petr Tureček [Oct. 12, 2025]. *Social transmission is conformist, variation is guided, variance is proportional*. DOI: 10.31235/osf.io/rh3n5_v1. URL: https://osf.io/rh3n5_v1 [visited on 10/20/2025].

Kutsos, Bc Peter [2025]. “Inheritance of culturally transmitted shape”. PhD thesis. Prague: Charles University.

Lenormand, T [Apr. 1, 2002]. “Gene flow and the limits to natural selection”. In: *Trends in Ecology & Evolution* 17.4, pp. 183–189. ISSN: 01695347. DOI: 10.1016/S0169-5347(02)02497-7. URL: https://linkinghub.elsevier.com/retrieve/pii/S0169534702024977 [visited on 03/18/2026].

Obolski, Uri, Yoav Ram, and Lilach Hadany [Jan. 1, 2018]. “Key issues review: evolution on rugged adaptive landscapes”. In: *Reports on Progress in Physics* 81.1, p. 012602. ISSN: 0034-4885, 1361-6633. DOI: 10.1088/1361-6633/aa94d4. URL: https://iopscience.iop.org/article/10.1088/1361-6633/aa94d4 [visited on 03/18/2026].

Price, Trevor and Tom Langen [Sept. 1992]. “Evolution of correlated characters”. In: *Trends in Ecology & Evolution* 7.9, pp. 307–310. ISSN: 01695347. DOI: 10.1016/0169-5347(92)90229-5. URL: https://linkinghub.elsevier.com/retrieve/pii/0169534792902295 [visited on 03/18/2026].

Shanahan, Timothy [Mar. 2011]. “Phylogenetic inertia and Darwin’s higher law”. In: *Studies in History and Philosophy of Science Part C: Studies in History and Philosophy of Biological and Biomedical Sciences* 42.1, pp. 60–68. ISSN: 13698486. DOI: 10.1016/j.shpsc.2010.11.013. URL: https://linkinghub.elsevier.com/retrieve/pii/S1369848610001068 [visited on 03/18/2026].

Smith, J. Maynard et al. [Sept. 1985]. “Developmental Constraints and Evolution: A Perspective from the Mountain Lake Conference on Development and Evolution”. In: *The Quarterly Review of Biology* 60.3, pp. 265–287. ISSN: 0033-5770, 1539-7718. DOI: 10.1086/414425. URL: https://www.journals.uchicago.edu/doi/10.1086/414425 [visited on 03/18/2026].

Tureček, Petr, Michal Kozák, and Jakub Slavík [2023]. “How subcultures emerge”. In: *Evolutionary Human Sciences* 5, e24. ISSN: 2513-843X. DOI: 10.1017/ehs.2023.19. URL: https://www.cambridge.org/core/product/identifier/S2513843X23000191/type/journal_article [visited on 02/26/2026].

Tureček, Petr et al. [May 22, 2019]. “Non-particulate inheritance revisited: evolution in systems with Parental Variability-Dependent Inheritance”. In: *Biological Journal of the Linnean Society* 127.2, pp. 518–533. ISSN: 0024-4066, 1095-8312. DOI: 10.1093/biolinnean/blz041. URL: https://academic.oup.com/biolinnean/article/127/2/518/5475672 [visited on 10/06/2025].

Whitlock, Raj et al. [June 26, 2013]. “A systematic review of phenotypic responses to between-population outbreeding”. In: *Environmental Evidence* 2.1, p. 13. ISSN: 2047-2382. DOI: 10.1186/2047-2382-2-13. URL: https://doi.org/10.1186/2047-2382-2-13.

Wikipedia contributors [Oct. 21, 2025]. *Fitness (biology)*. In: *Wikipedia*. Page Version ID: 1317997546. URL: https://en.wikipedia.org/w/index.php?title=Fitness_(biology)&oldid=1317997546 [visited on 03/18/2026].

Wu, Bin et al. [May 2013]. “Interpretations arising from Wrightian and Malthusian fitness under strong frequency dependent selection”. In: *Ecology and Evolution* 3.5, pp. 1276–1280. ISSN: 2045-7758, 2045-7758. DOI: 10.1002/ece3.500. URL: https://onlinelibrary.wiley.com/doi/10.1002/ece3.500 [visited on 03/18/2026].

Zhang, Jianzhi [Nov. 2, 2023]. “Patterns and Evolutionary Consequences of Pleiotropy”. In: *Annual Review of Ecology, Evolution, and Systematics* 54.1, pp. 1–19. ISSN: 1543-592X, 1545-2069. DOI: 10.1146/annurev-ecolsys-022323-083451. URL: https://www.annualreviews.org/doi/10.1146/annurev-ecolsys-022323-083451 [visited on 03/18/2026].
