## Supplementary material for "Population mean can stabilize away from the selection optimum when offspring variance scales with parental traits": Suplemental material 2

### Supplementary Material 2

**Atlas of Simulation Dynamics, Equilibrium Distributions, and Fitness Analyses Across Scenarios and Parameter Ranges**

This document provides a comprehensive graphical overview of the model behavior across all investigated evolutionary scenarios, selection regimes, and parameter combinations referenced in the main text (*Journal of Theoretical Biology*). All page numbers below reflect the pagination of the combined document including this cover page.

#### Table of Contents



| Section | Description of Contents | Pages |
| --- | --- | --- |
| **1. Equilibrium Heatmaps** | Analogs of Fig. 2 (panel F) illustrating the deviation of the equilibrium population mean from the selection optimum across broad ranges of inheritance parameters and selection intensities under different scenarios. | 2–31 |
| **2. Equilibrium Distributions & Fitness Analyses** | Analogs of Fig. 3 derived from the continuous model, showing stabilized trait distributions, summary statistics, selection function, and multi-generational reproductive fitness functions ($W_R^n(x)$). | 32–194 |
| **3. Individual-Based vs. Continuous Model** | Comparisons of equilibrium population distributions generated by finite individual-based simulations and the analytical continuous model across parameter regimes. | 194–224 |



#### Additional Resources

- **Mathematical Derivations:** Detailed analytical derivations, model equations, and numerical discretization schemes, together with detailed result interpretations are provided in *Supplementary Material 1*.
- **Interactive Trajectories & Source Code:** Evolutionary trajectories over time (analogs of Fig. 2, panels A–E) for arbitrary parameter combinations can be generated using the interactive demonstration scripts in our Open Science Framework (OSF) repository (see the *Data Availability* section in the main manuscript).

**DATA RECORD INFORMATION:**

| | |
|---|---|
| **selFce:** | GFF_sel |
| **repFce:** | gp_log |
| **size:** | 1000 |
| **num_Parents:** | 2 |

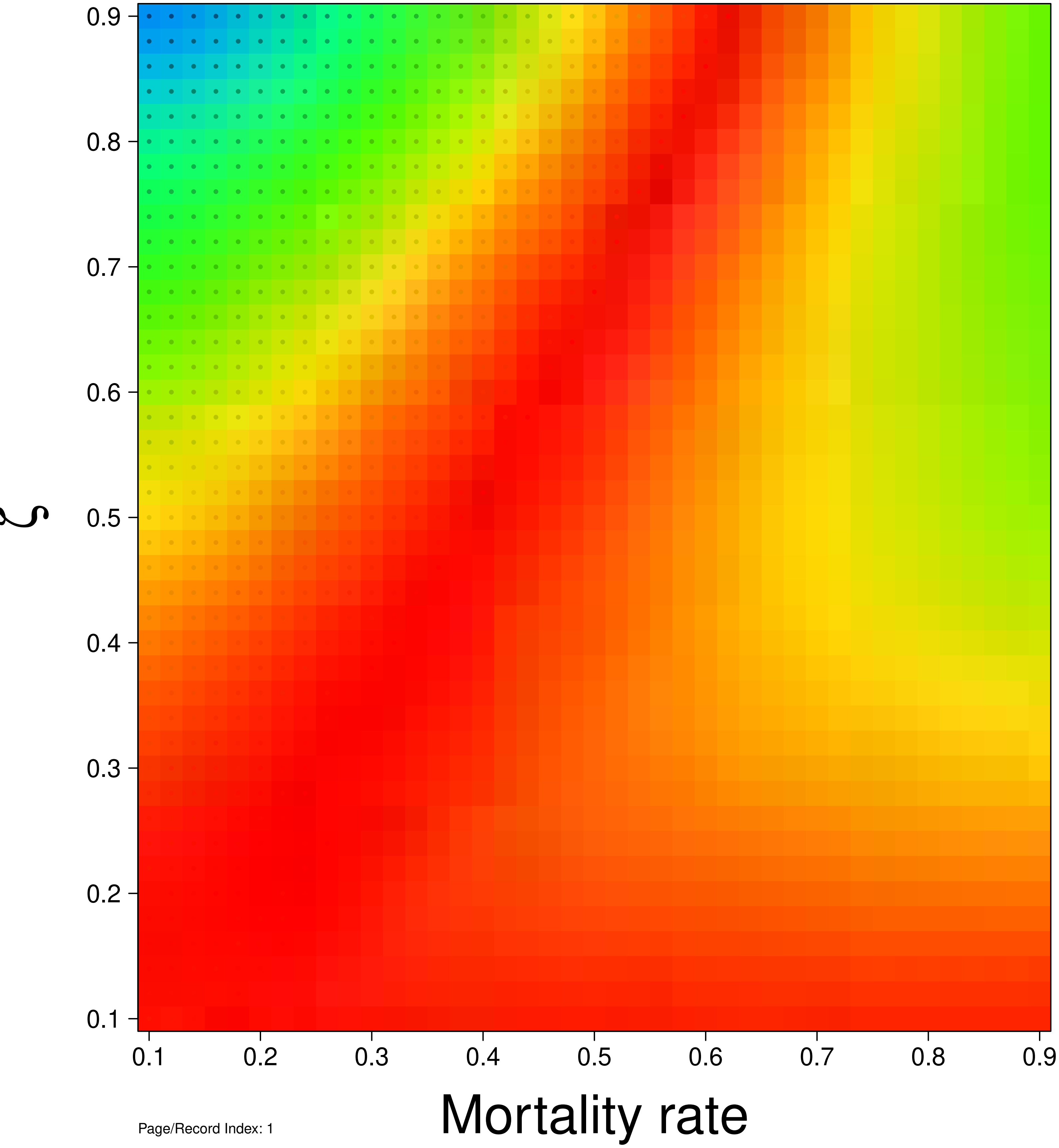

**DATA RECORD INFORMATION:**

| | |
|---|---|
| **selFce:** | GFF_sel |
| **repFce:** | mpv_log |
| **size:** | 1000 |
| **num_Parents:** | 2 |

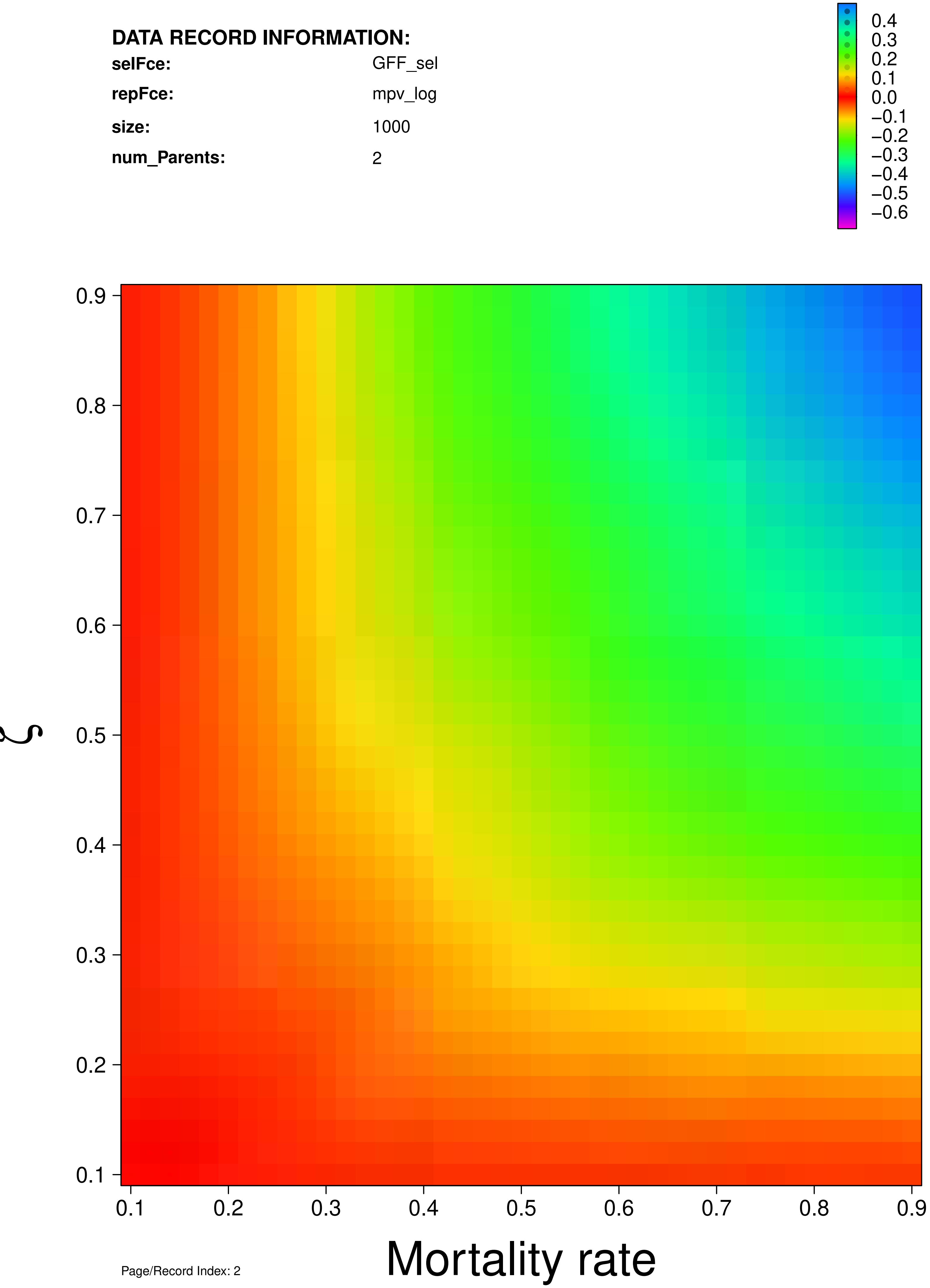

**DATA RECORD INFORMATION:**

| | |
| --- | --- |
| **selFce:** | GFF_sel |
| **repFce:** | mpv_norm |
| **size:** | 1000 |
| **num_Parents:** | 2 |

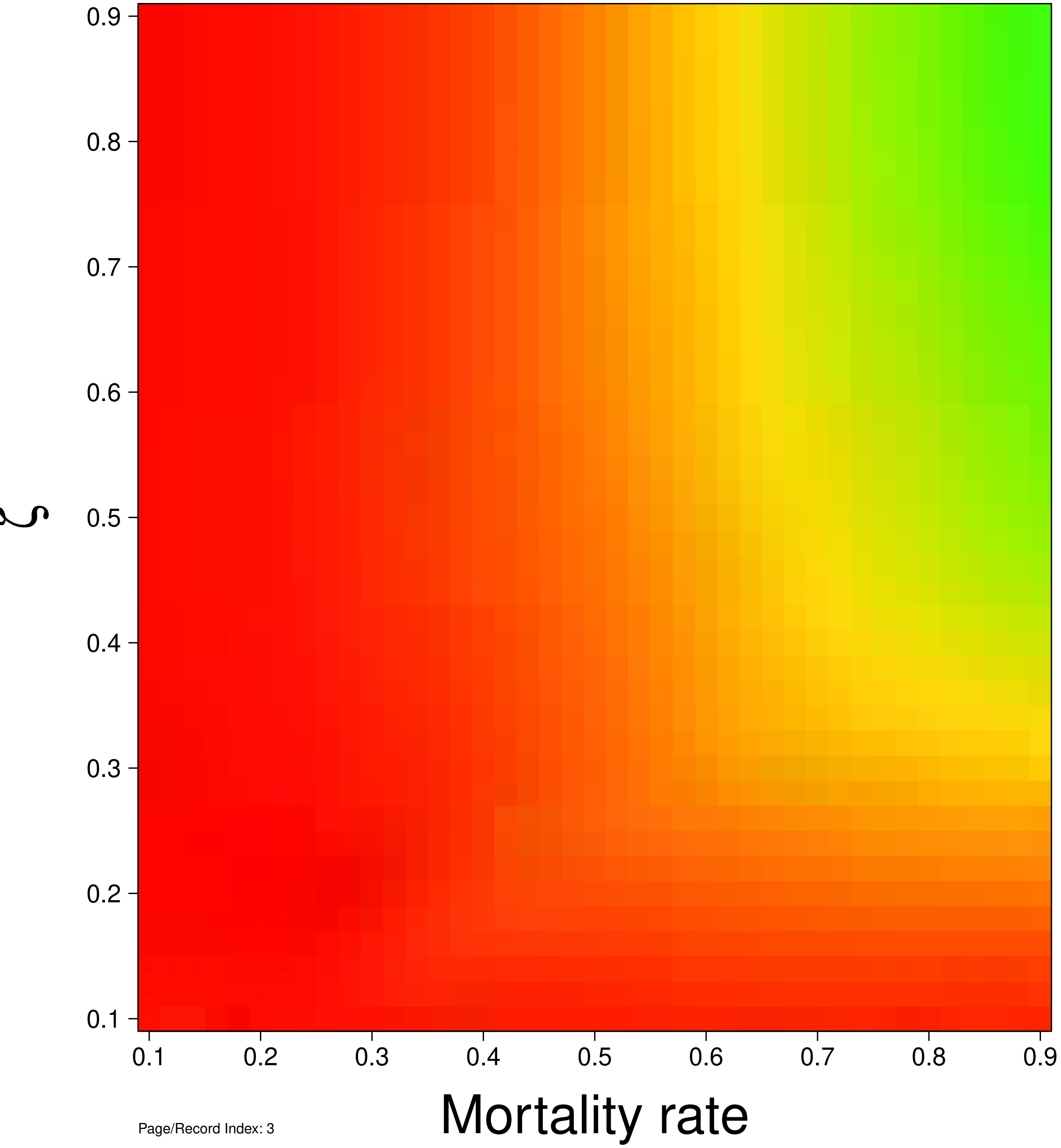

**DATA RECORD INFORMATION:**

| | |
|---|---|
| **selFce:** | soft_sel |
| **repFce:** | GP_log |
| **size:** | 40 |
| **num_Parents:** | 2 |

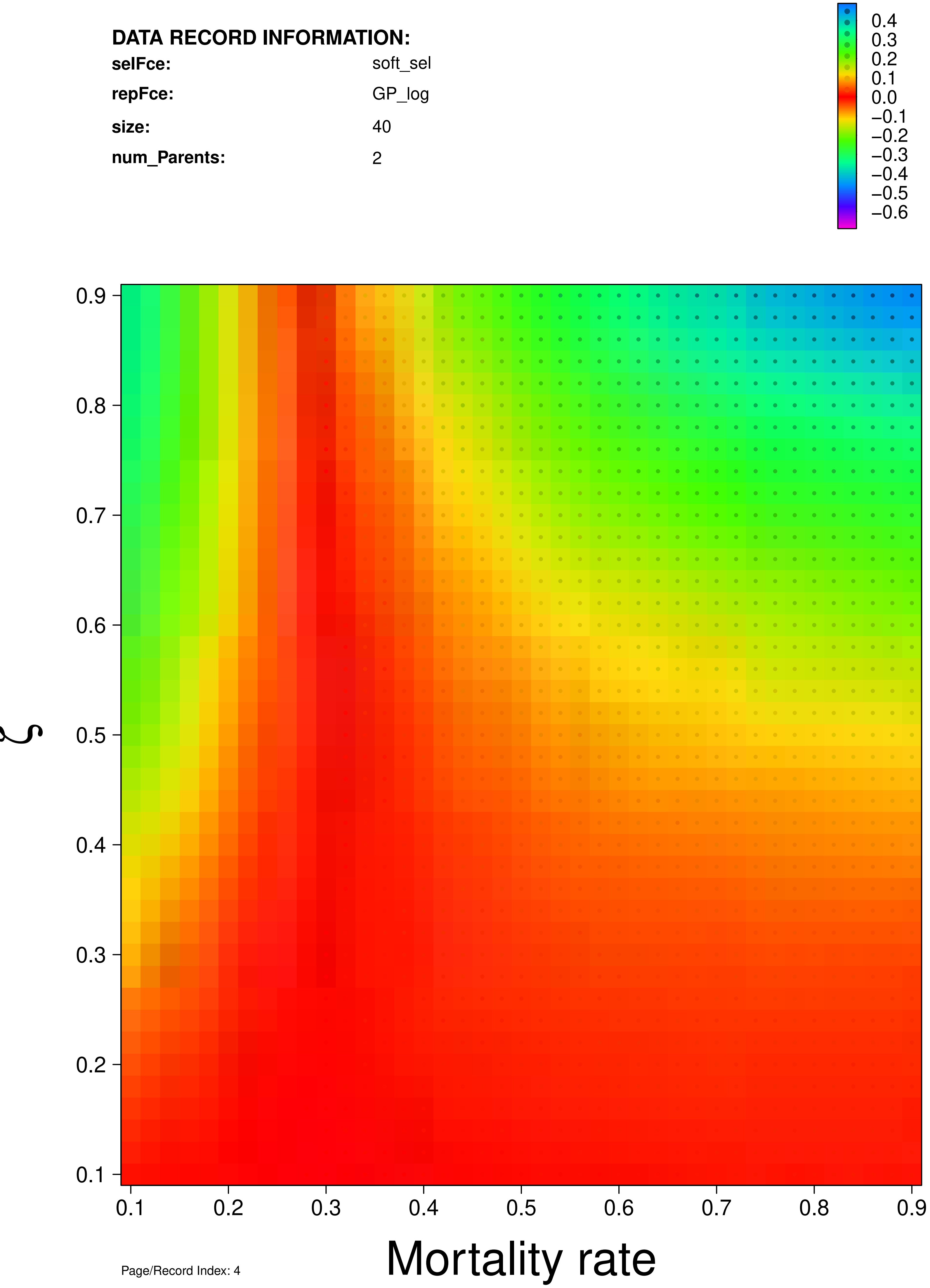

**DATA RECORD INFORMATION:**

| | |
|---|---|
| **selFce:** | soft_sel |
| **repFce:** | GP_log |
| **size:** | 200 |
| **num_Parents:** | 2 |

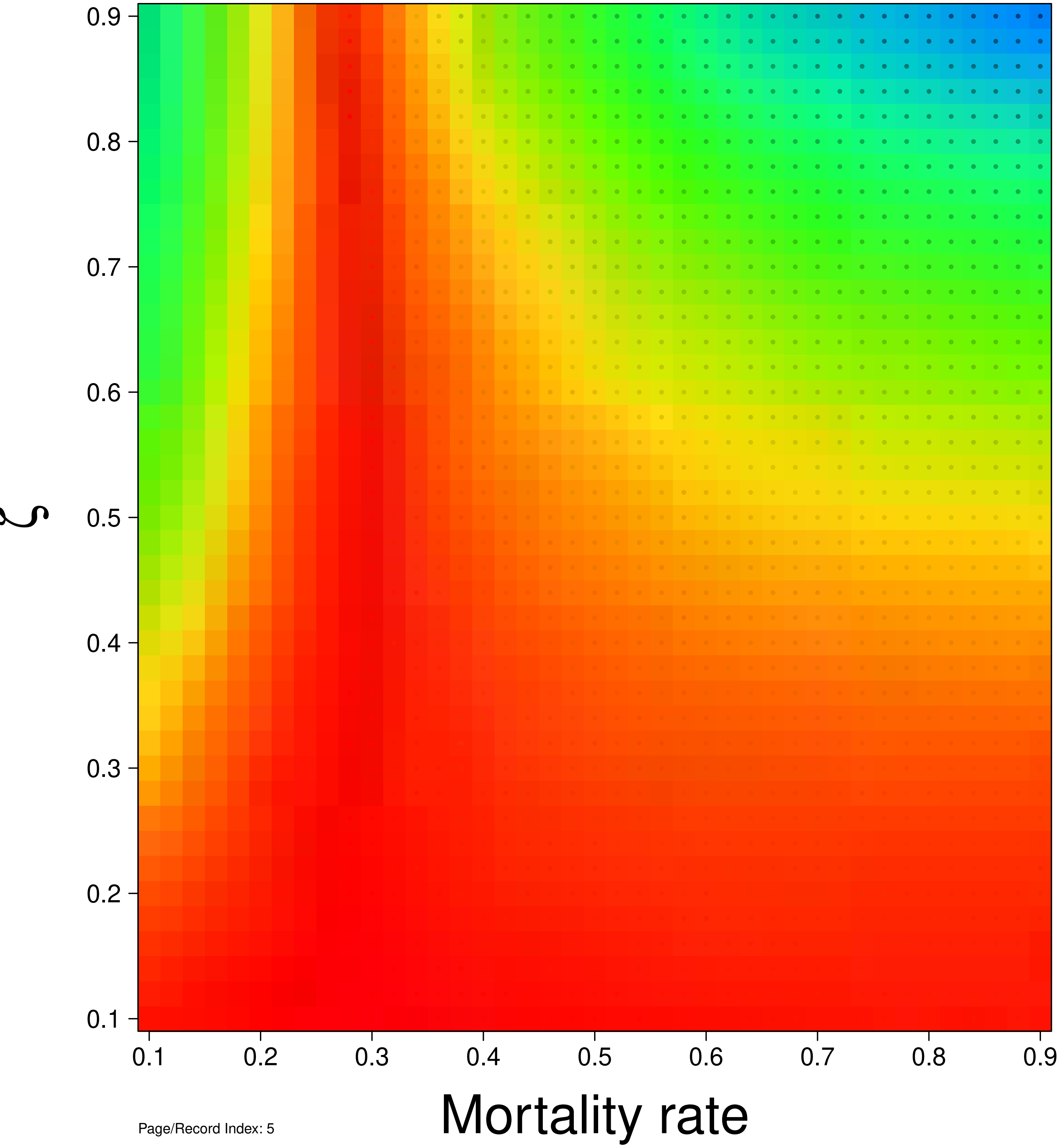

**DATA RECORD INFORMATION:**

| | |
|---|---|
| **selFce:** | soft_sel |
| **repFce:** | GP_log |
| **size:** | 1000 |
| **num_Parents:** | 2 |

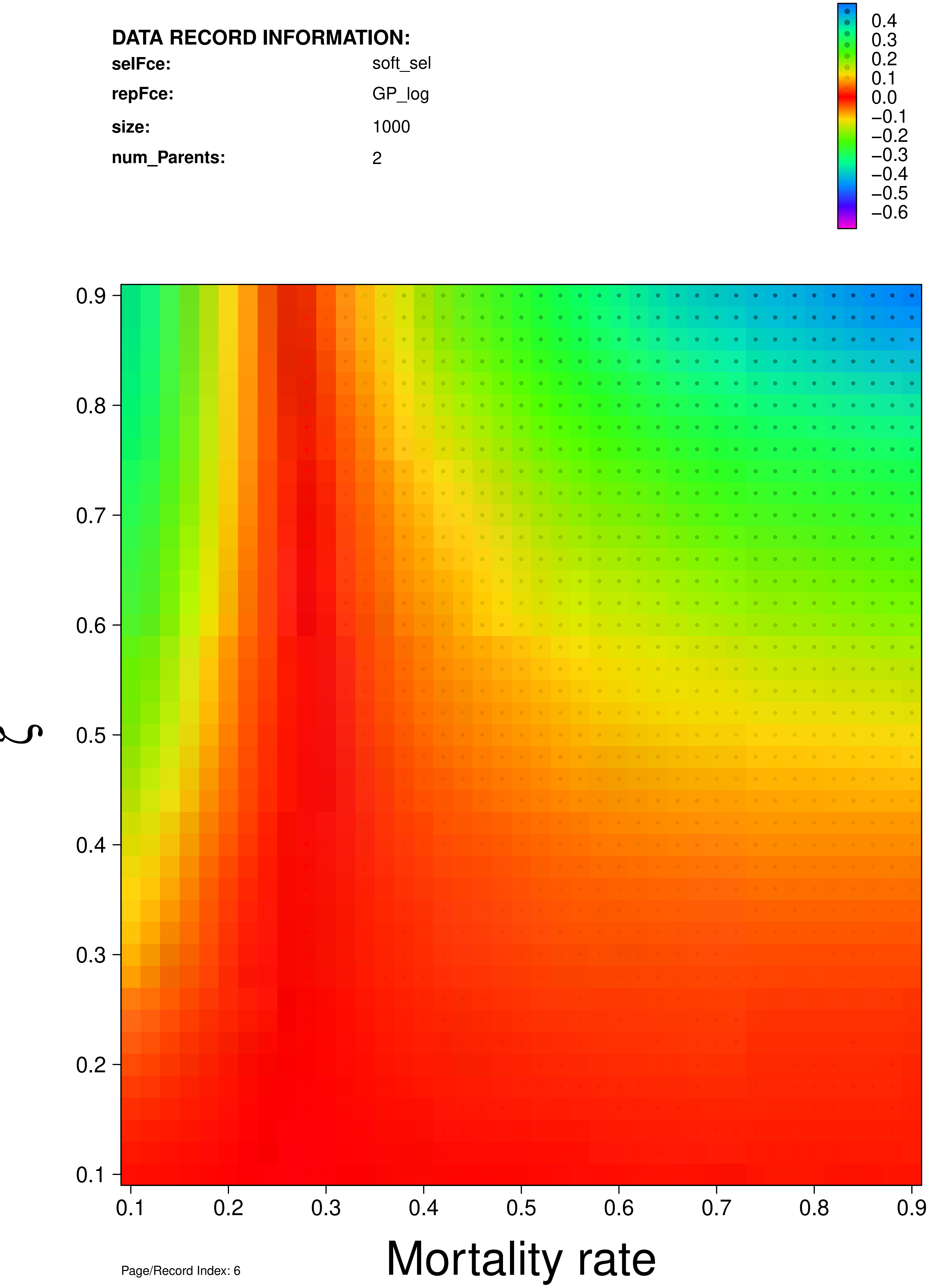

#### DATA RECORD INFORMATION:

| | |
|---|---|
| **selFce:** | soft_sel |
| **repFce:** | GP_log |
| **size:** | 40 |
| **num_Parents:** | 3 |

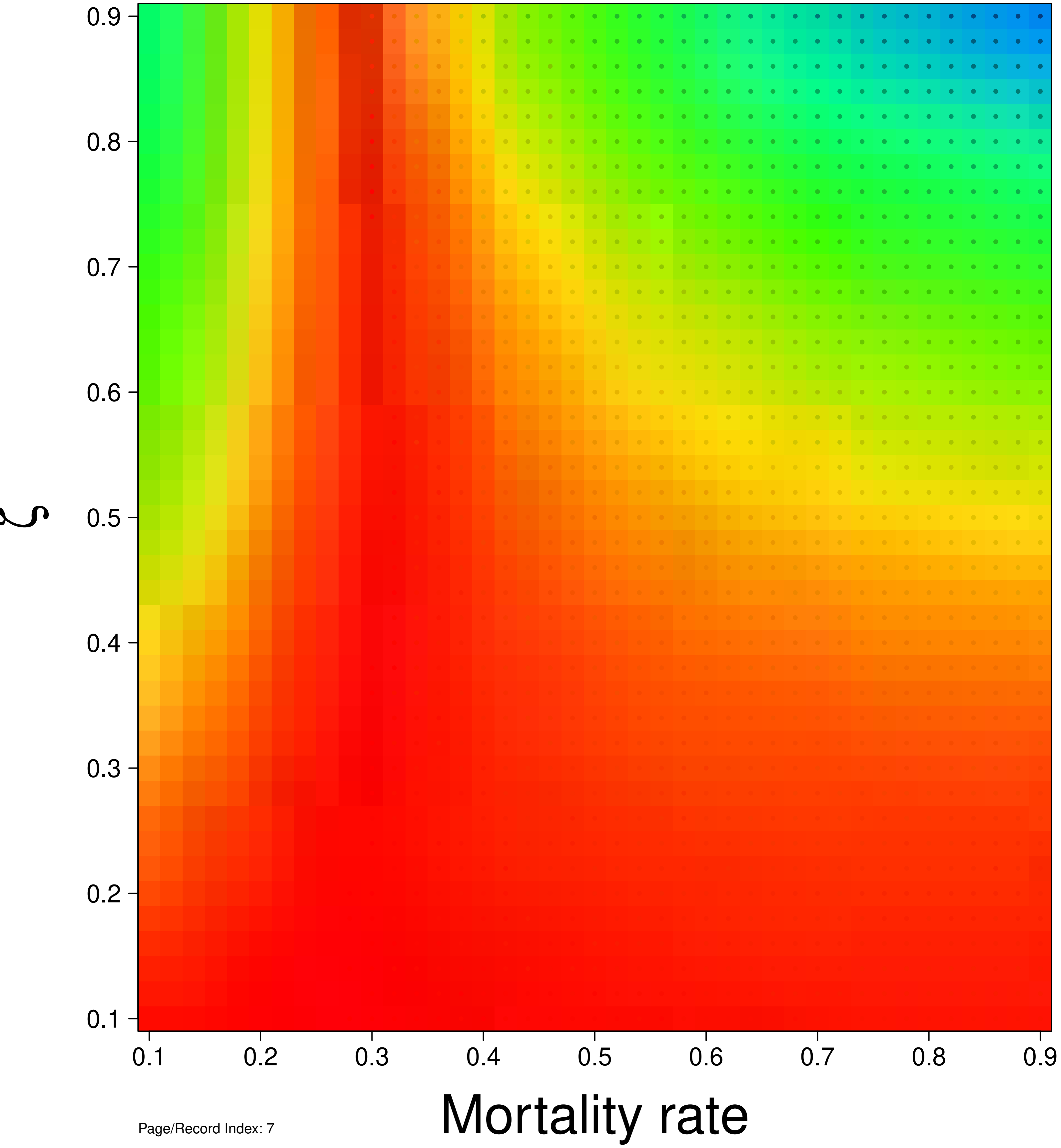

**DATA RECORD INFORMATION:**

| | |
|---|---|
| **selFce:** | soft_sel |
| **repFce:** | GP_log |
| **size:** | 200 |
| **num_Parents:** | 3 |

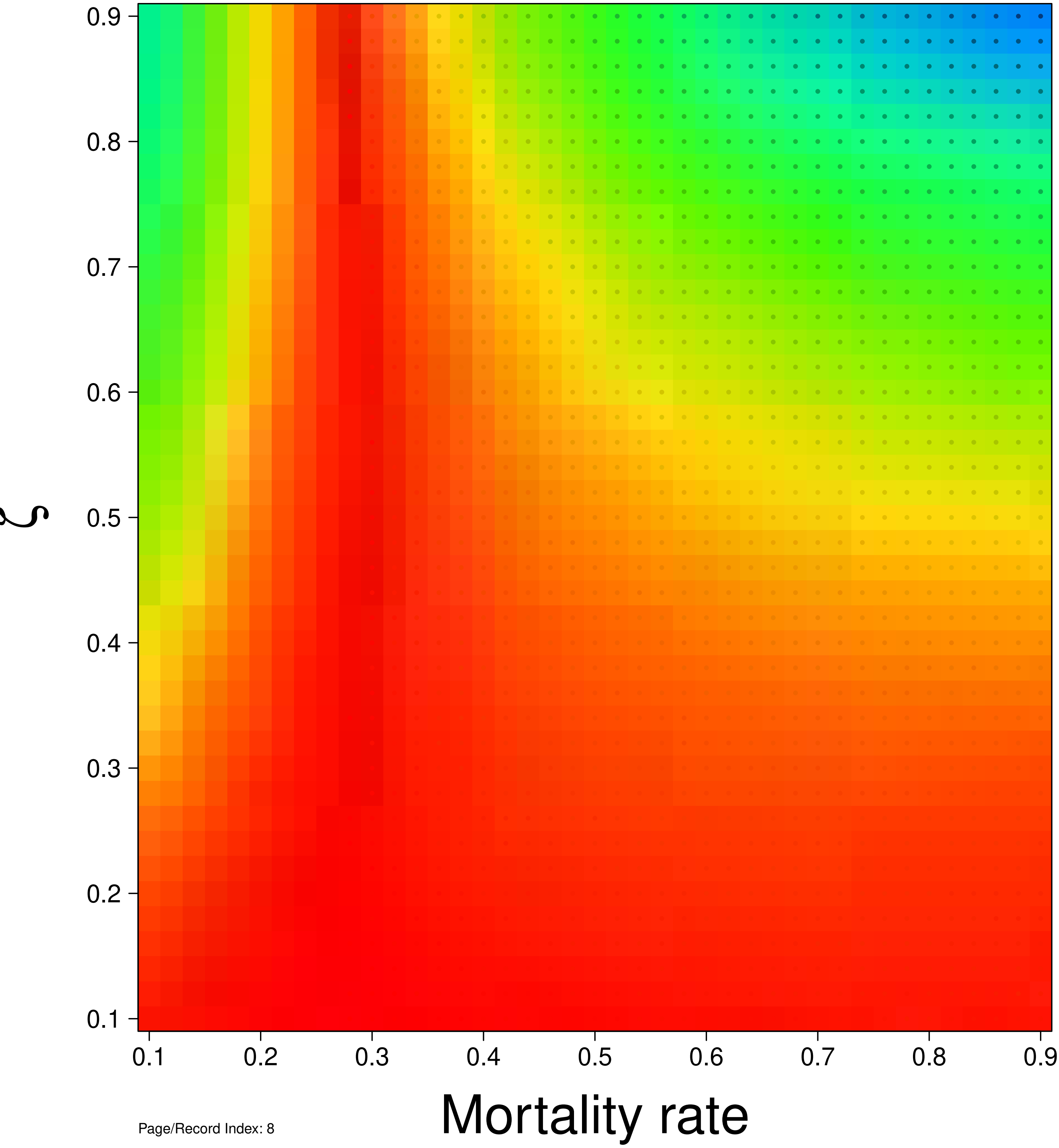

**DATA RECORD INFORMATION:**

| | |
|---|---|
| **selFce:** | soft_sel |
| **repFce:** | GP_log |
| **size:** | 1000 |
| **num_Parents:** | 3 |

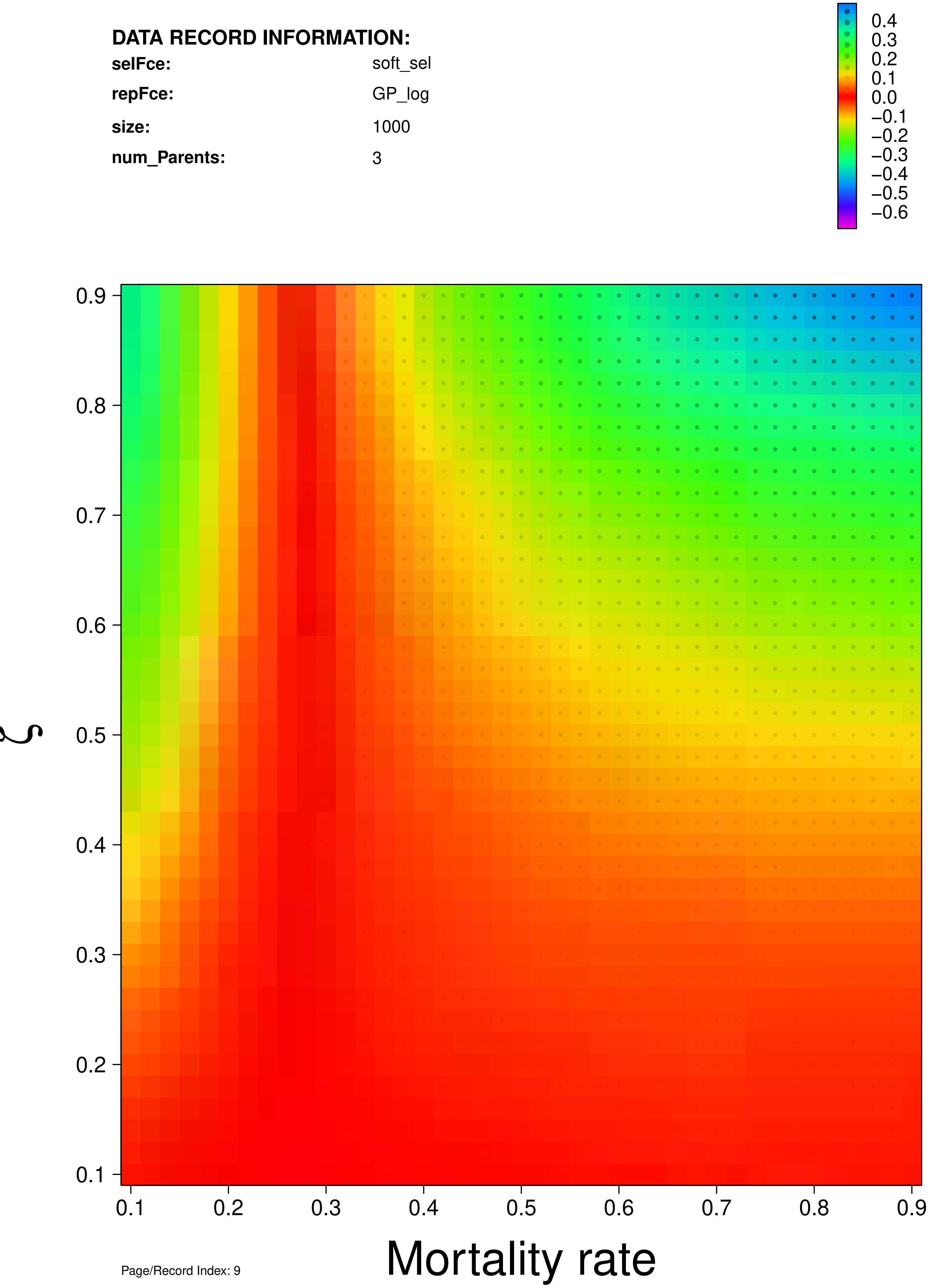

**DATA RECORD INFORMATION:**

| | |
|---|---|
| **selFce:** | soft_sel |
| **repFce:** | GP_log |
| **size:** | 40 |
| **num_Parents:** | 4 |

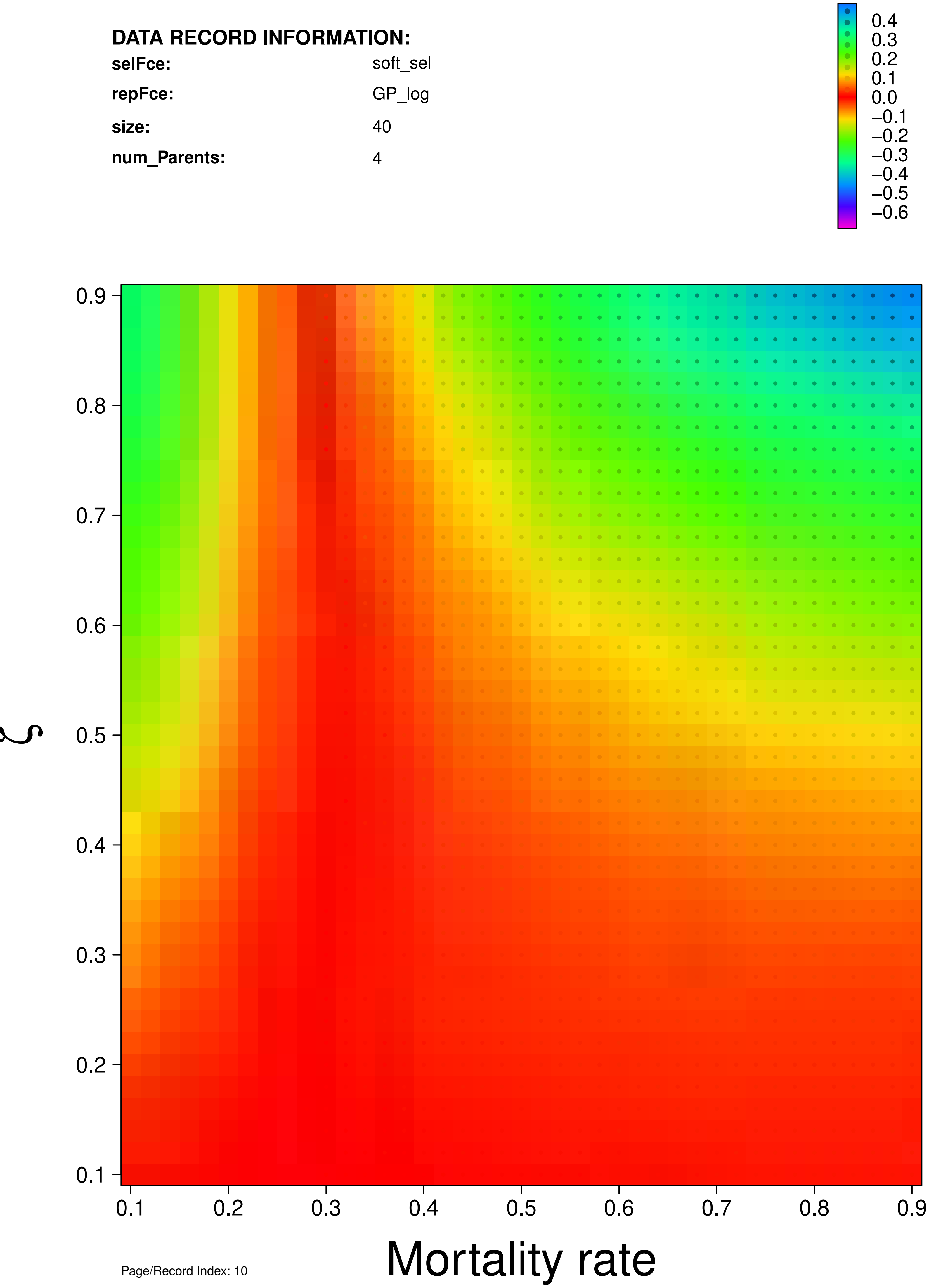

**DATA RECORD INFORMATION:**

| | |
|---|---|
| **selFce:** | soft_sel |
| **repFce:** | GP_log |
| **size:** | 200 |
| **num_Parents:** | 4 |

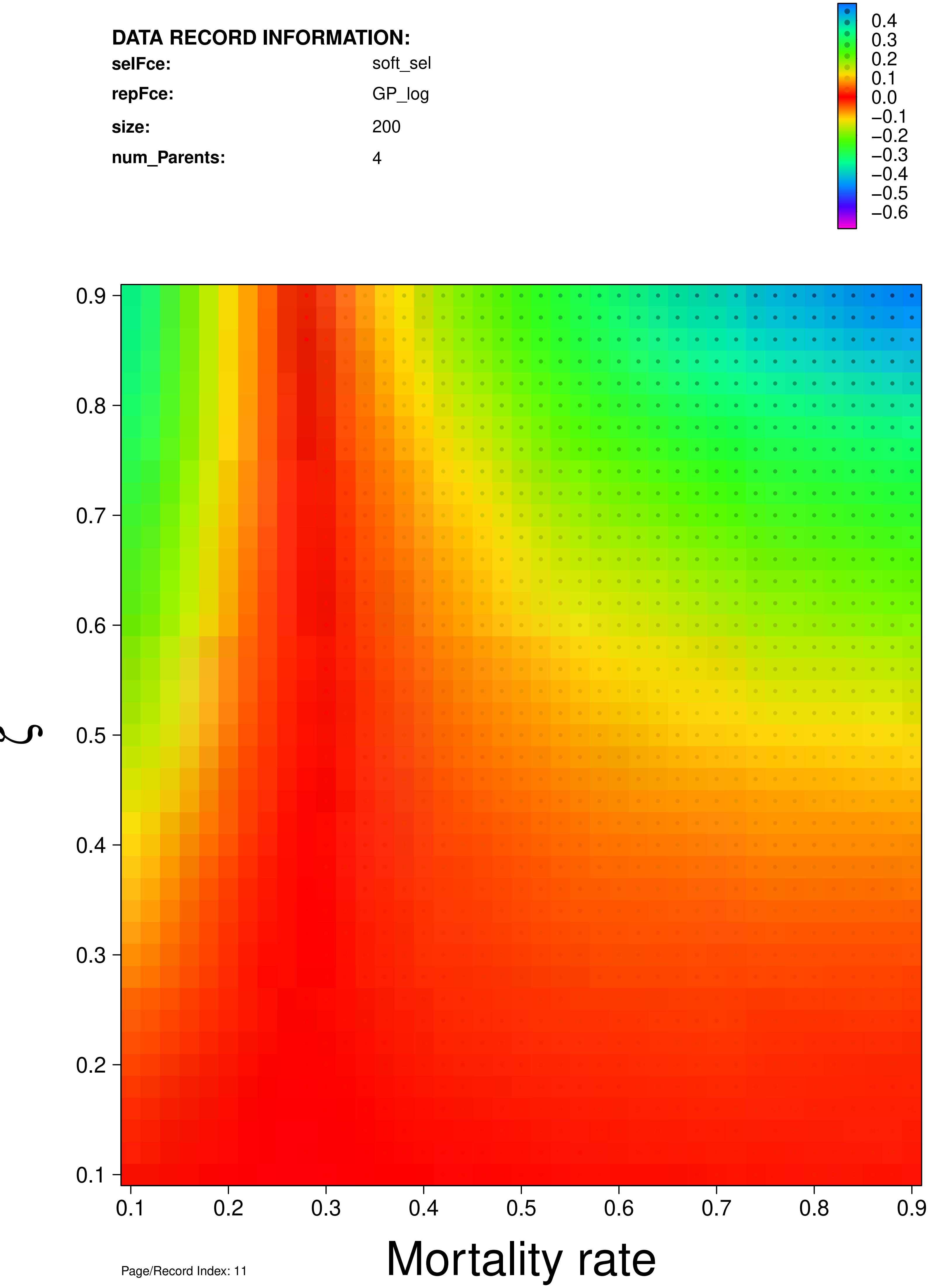

**DATA RECORD INFORMATION:**

| | |
|---|---|
| **selFce:** | soft_sel |
| **repFce:** | GP_log |
| **size:** | 1000 |
| **num_Parents:** | 4 |

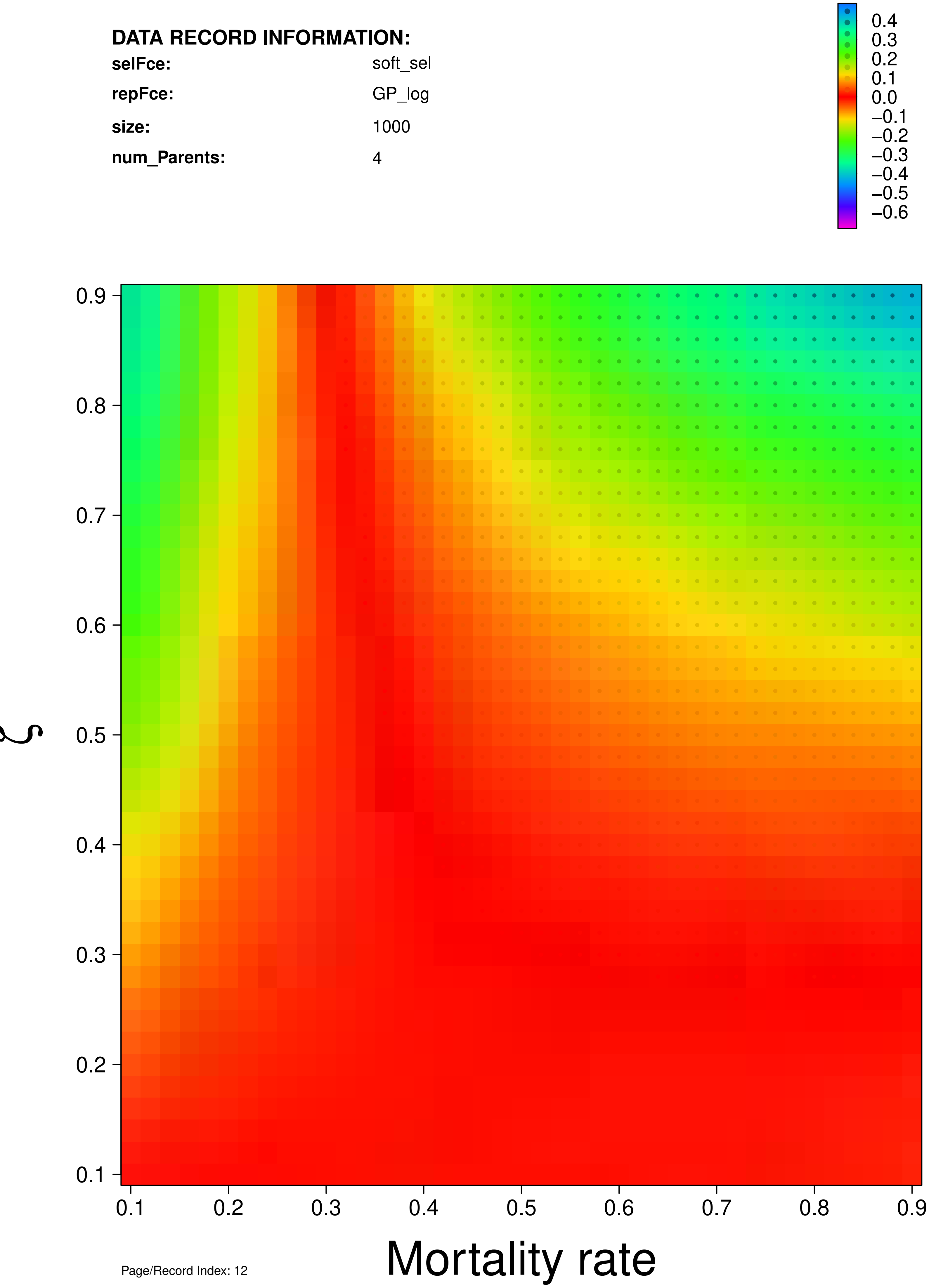

### DATA RECORD INFORMATION:

| | |
|---|---|
| **selFce:** | soft_sel |
| **repFce:** | mpv_log |
| **size:** | 40 |
| **num_Parents:** | 2 |

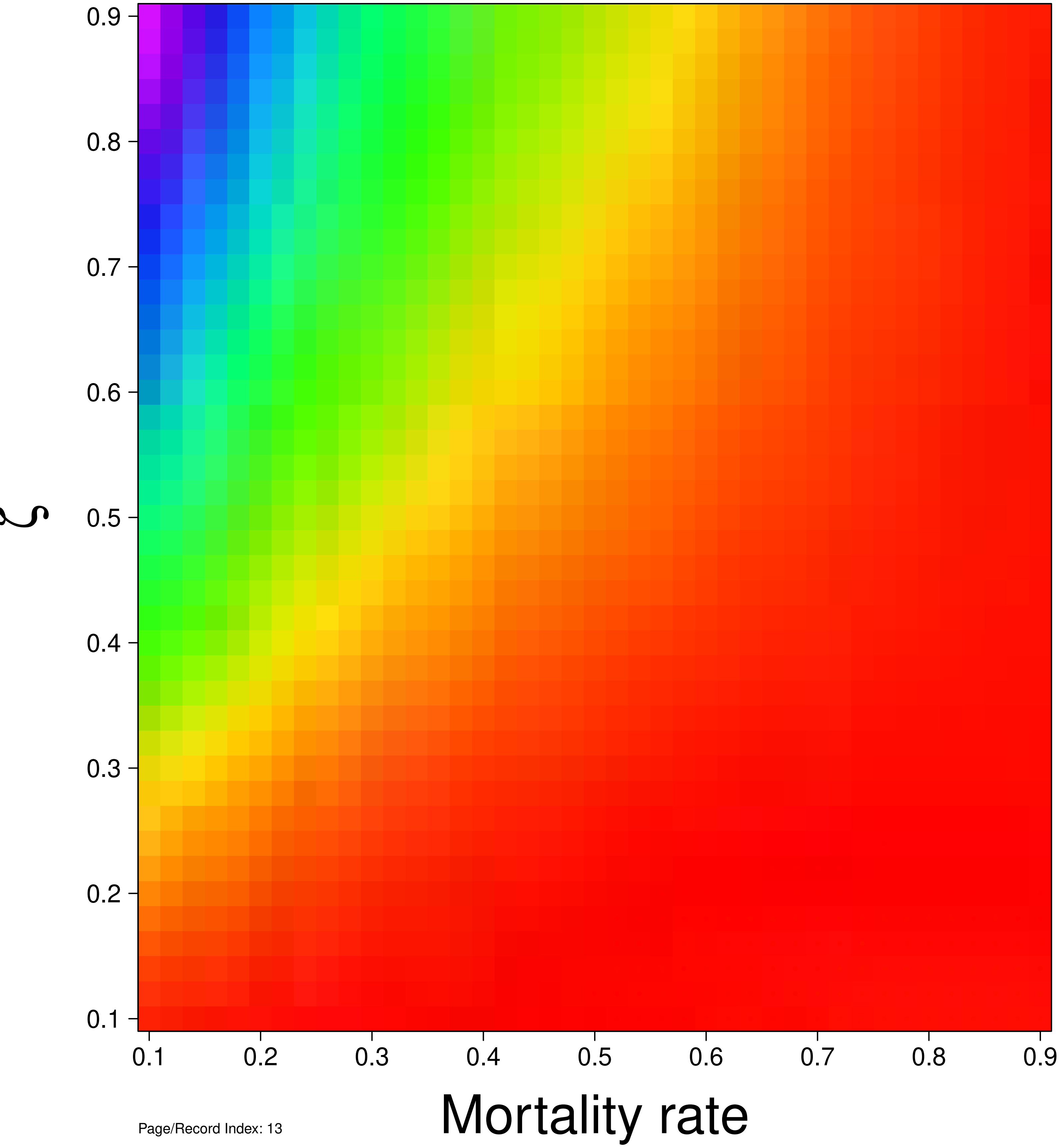

**DATA RECORD INFORMATION:**

| | |
|---|---|
| **selFce:** | soft_sel |
| **repFce:** | mpv_log |
| **size:** | 200 |
| **num_Parents:** | 2 |

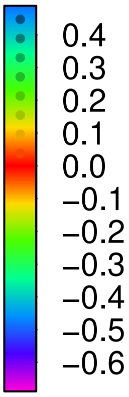


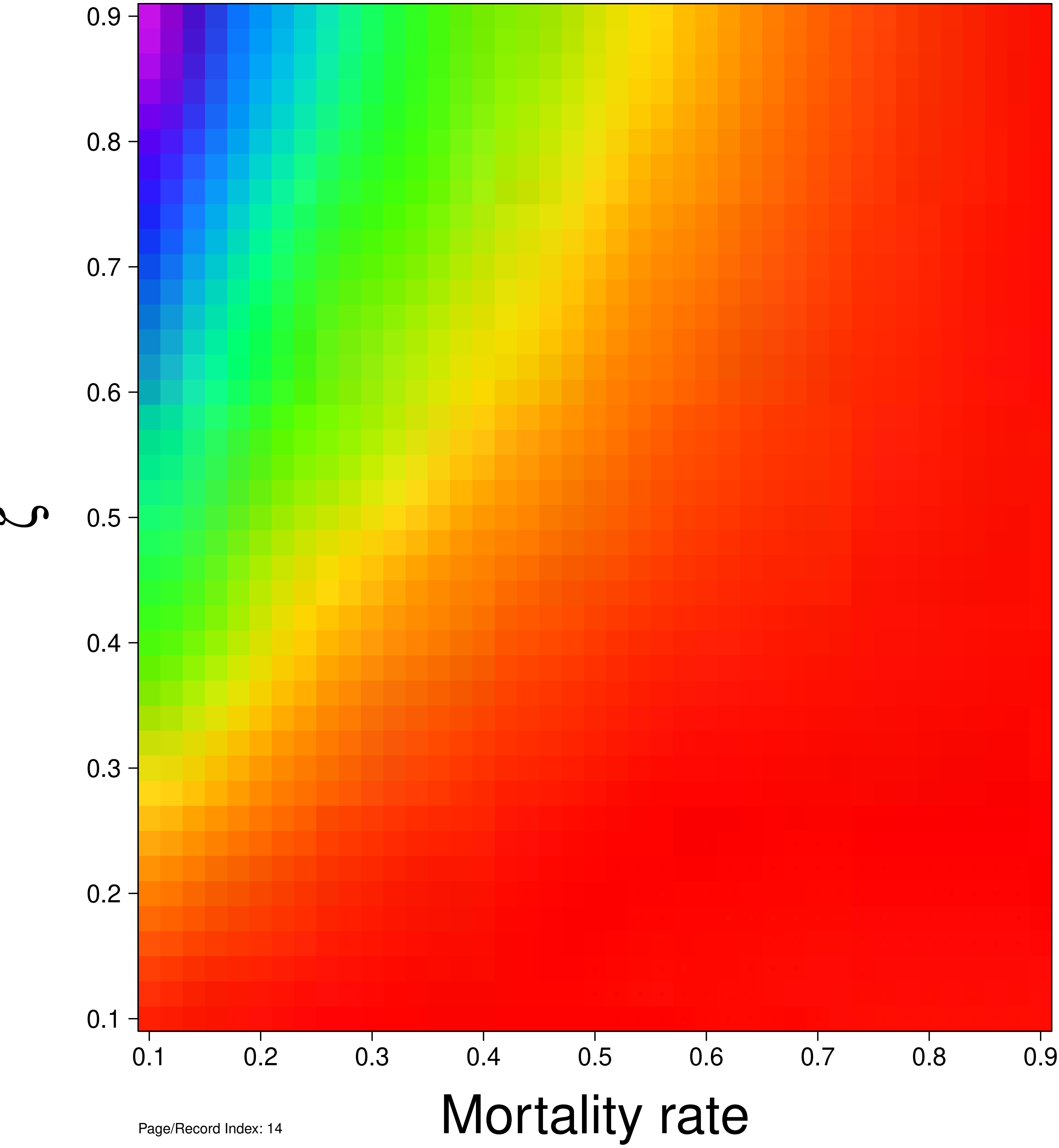

#### DATA RECORD INFORMATION:

| | |
|---|---|
| **selFce:** | soft_sel |
| **repFce:** | mpv_log |
| **size:** | 1000 |
| **num_Parents:** | 2 |

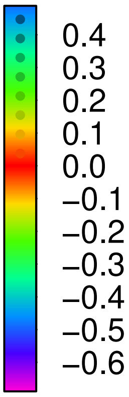


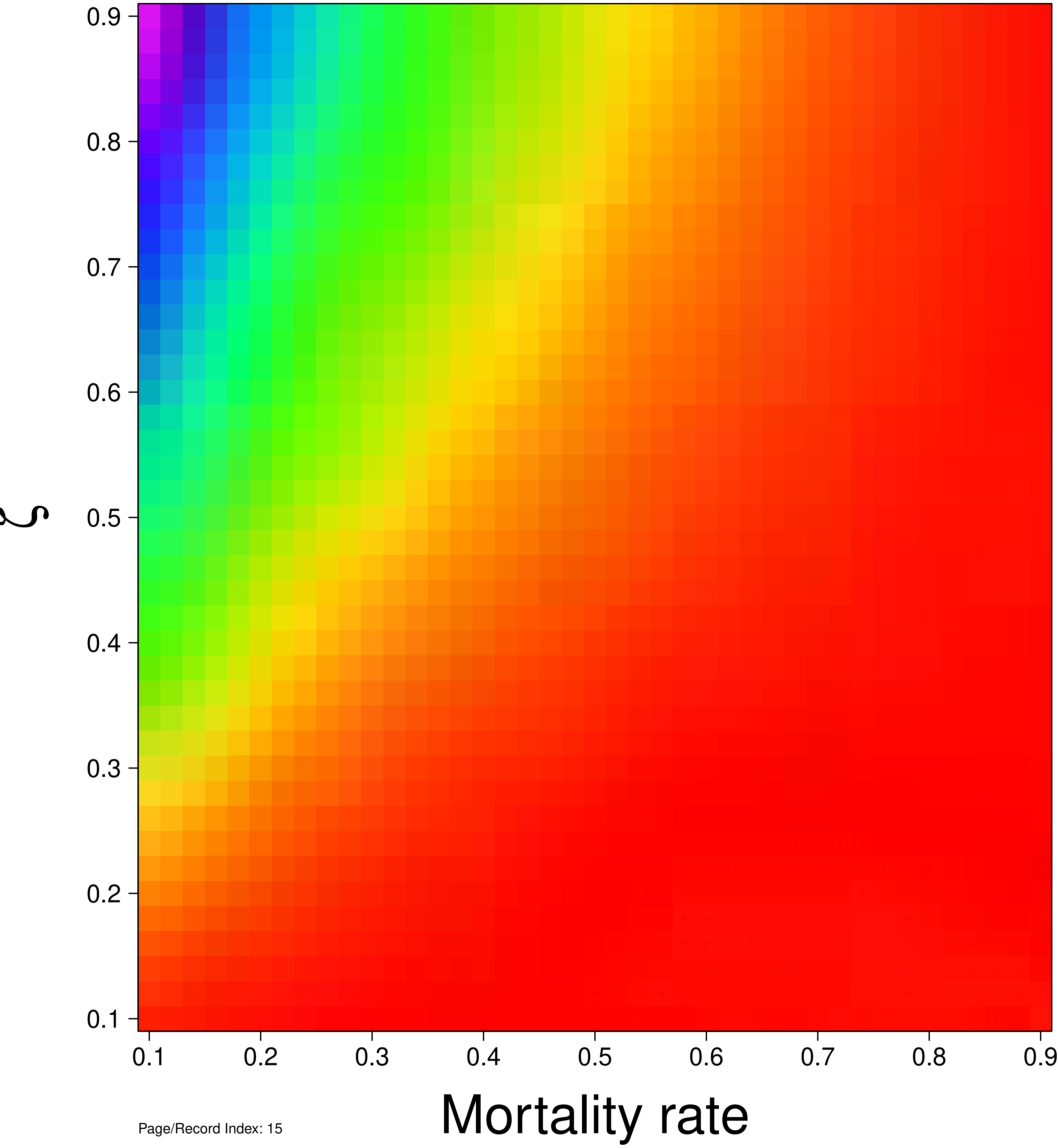

**DATA RECORD INFORMATION:**

| | |
|---|---|
| **selFce:** | soft_sel |
| **repFce:** | mpv_log |
| **size:** | 40 |
| **num_Parents:** | 3 |

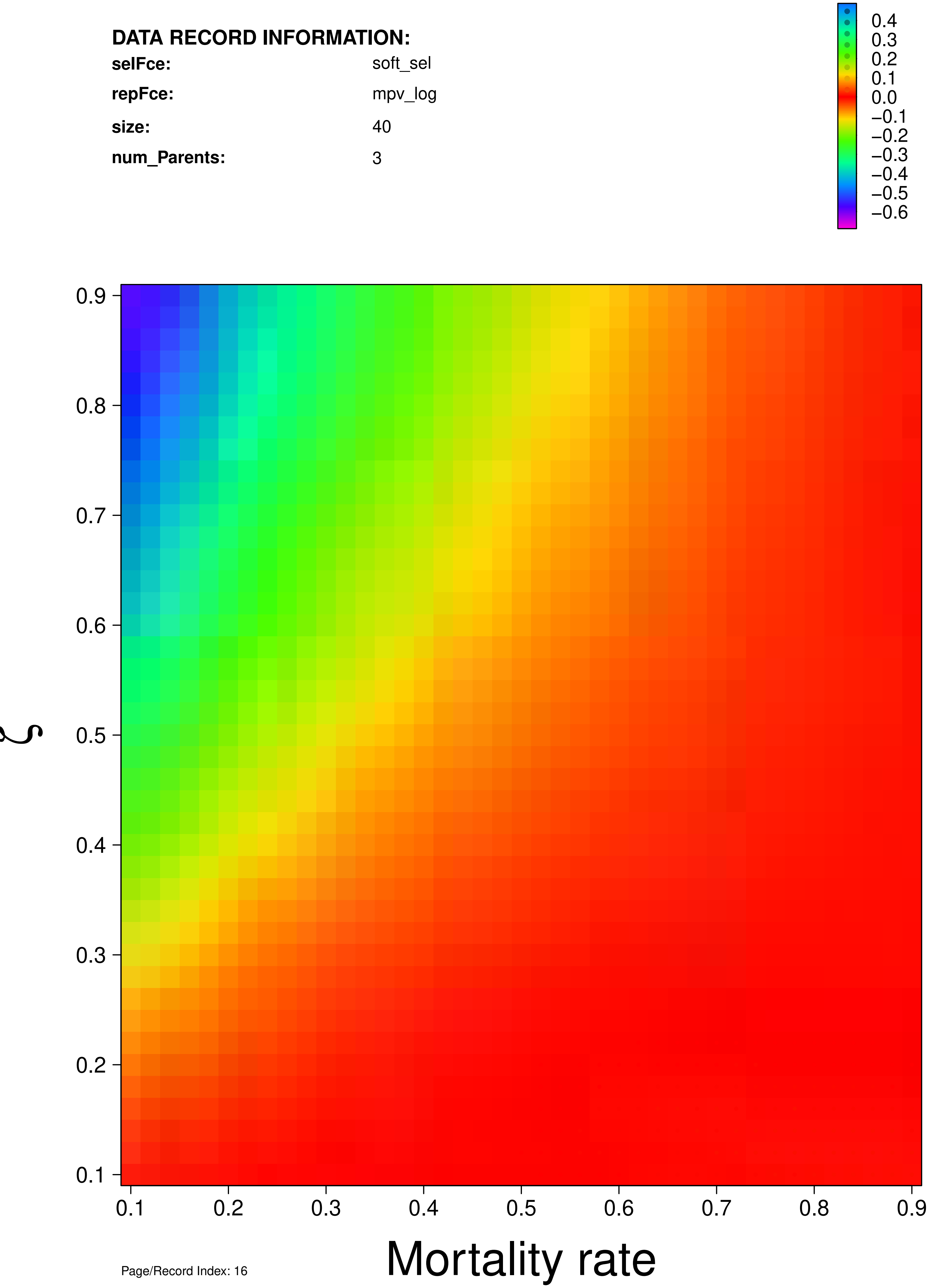

**DATA RECORD INFORMATION:**

| | |
|---|---|
| **selFce:** | soft_sel |
| **repFce:** | mpv_log |
| **size:** | 200 |
| **num_Parents:** | 3 |

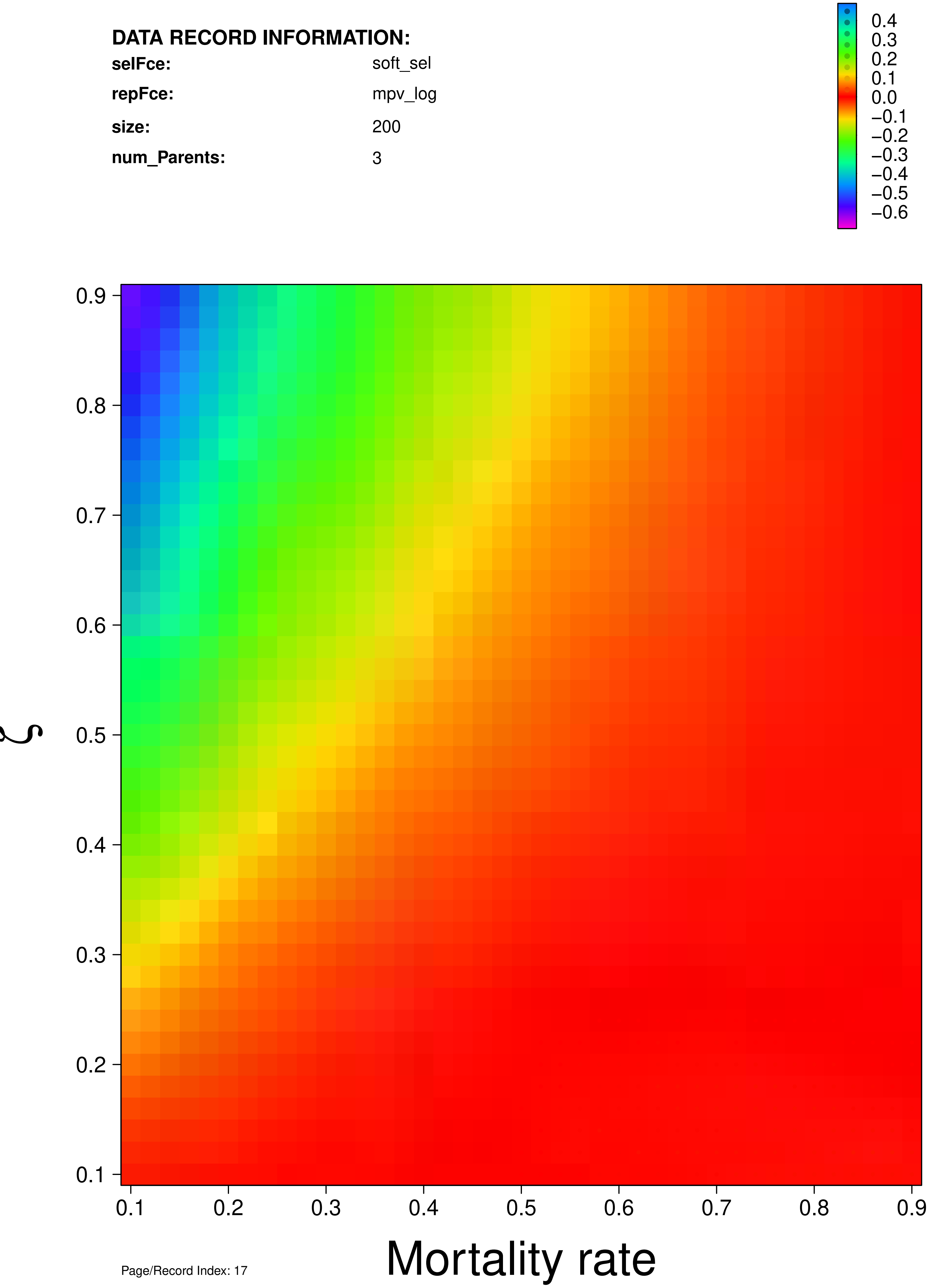

**DATA RECORD INFORMATION:**

| | |
|---|---|
| **selFce:** | soft_sel |
| **repFce:** | mpv_log |
| **size:** | 1000 |
| **num_Parents:** | 3 |

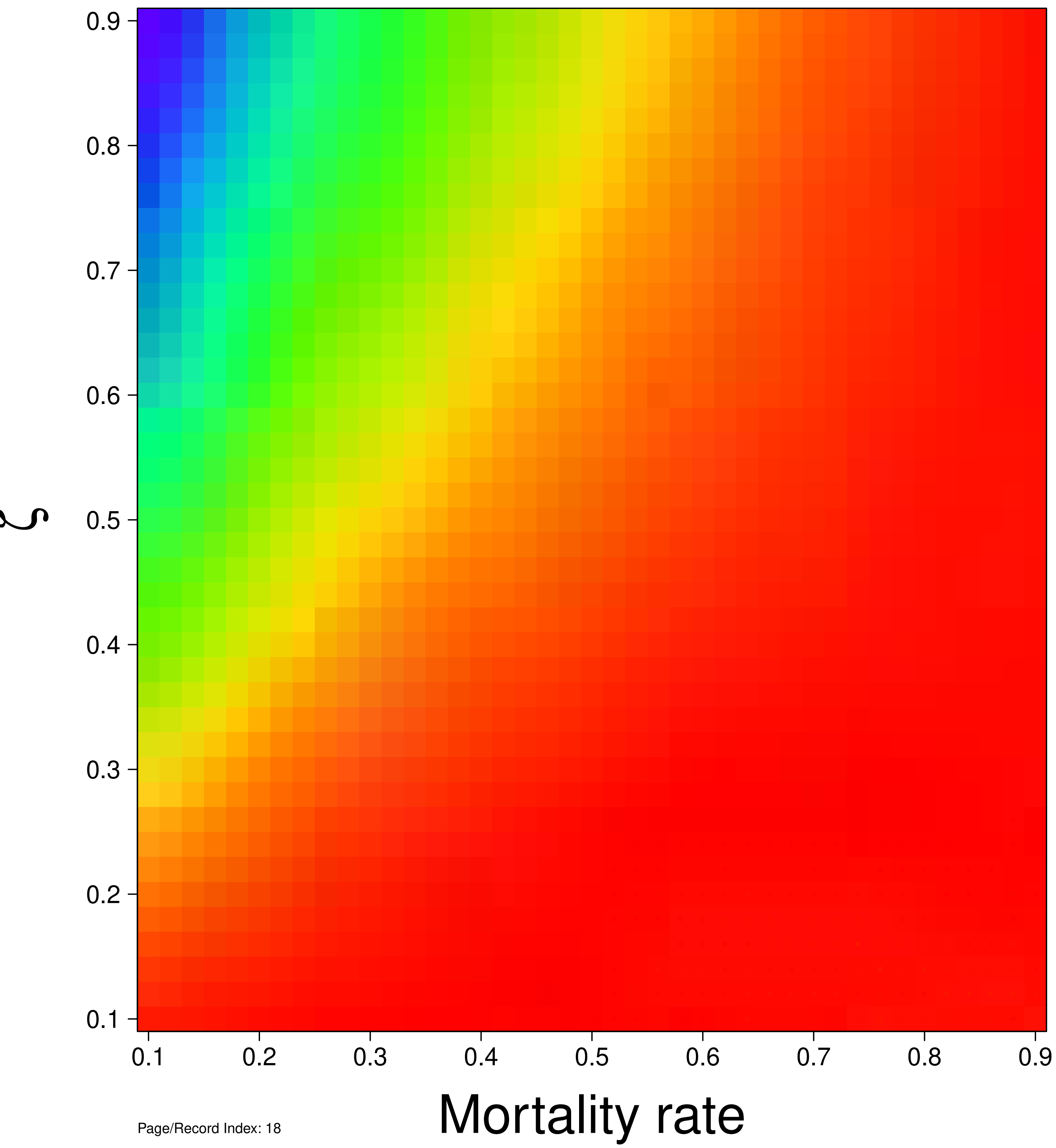

**DATA RECORD INFORMATION:**

| | |
| --- | --- |
| **selFce:** | soft_sel |
| **repFce:** | mpv_log |
| **size:** | 40 |
| **num_Parents:** | 4 |

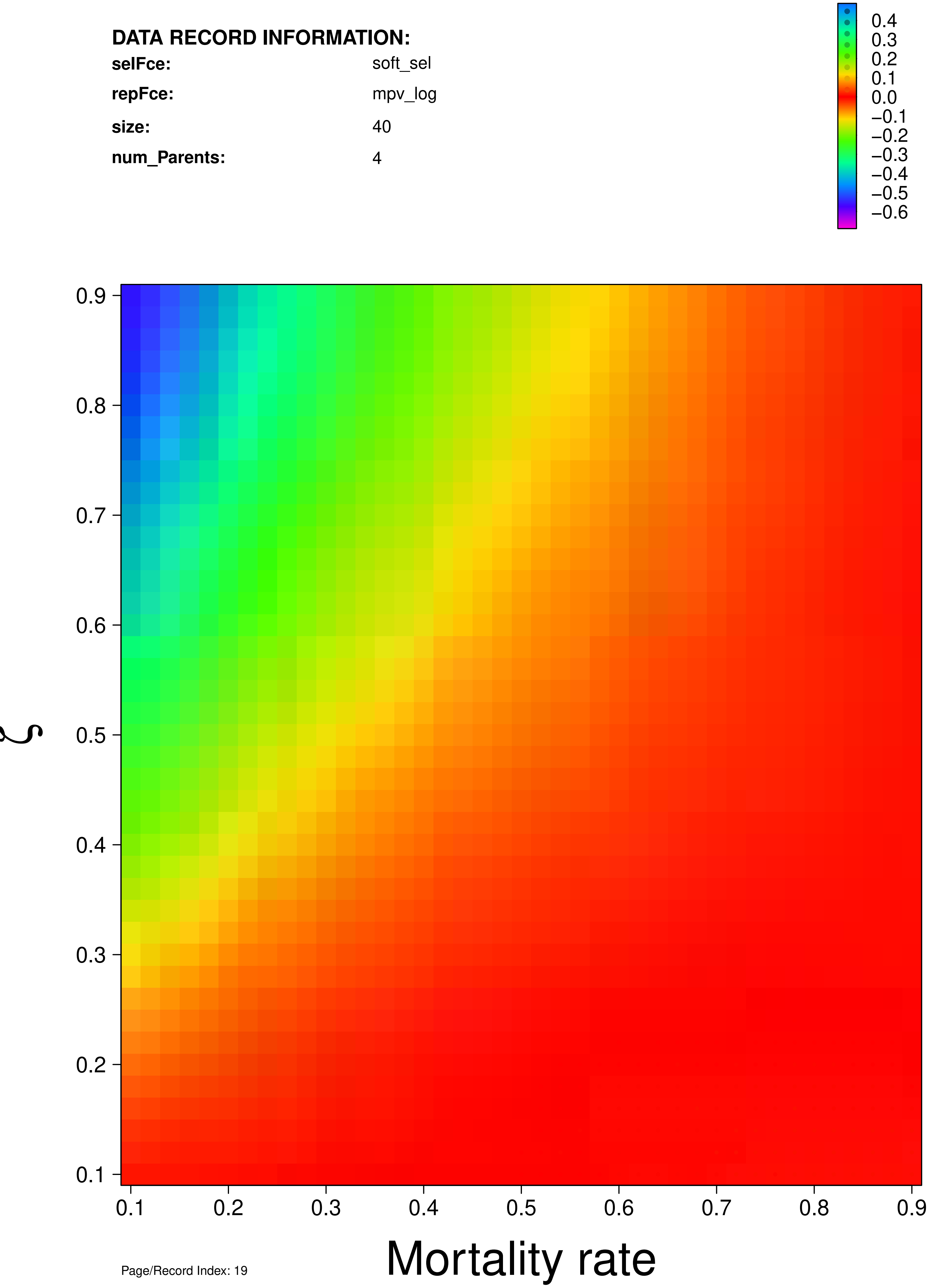

**DATA RECORD INFORMATION:**

| | |
|---|---|
| **selFce:** | soft_sel |
| **repFce:** | mpv_log |
| **size:** | 200 |
| **num_Parents:** | 4 |

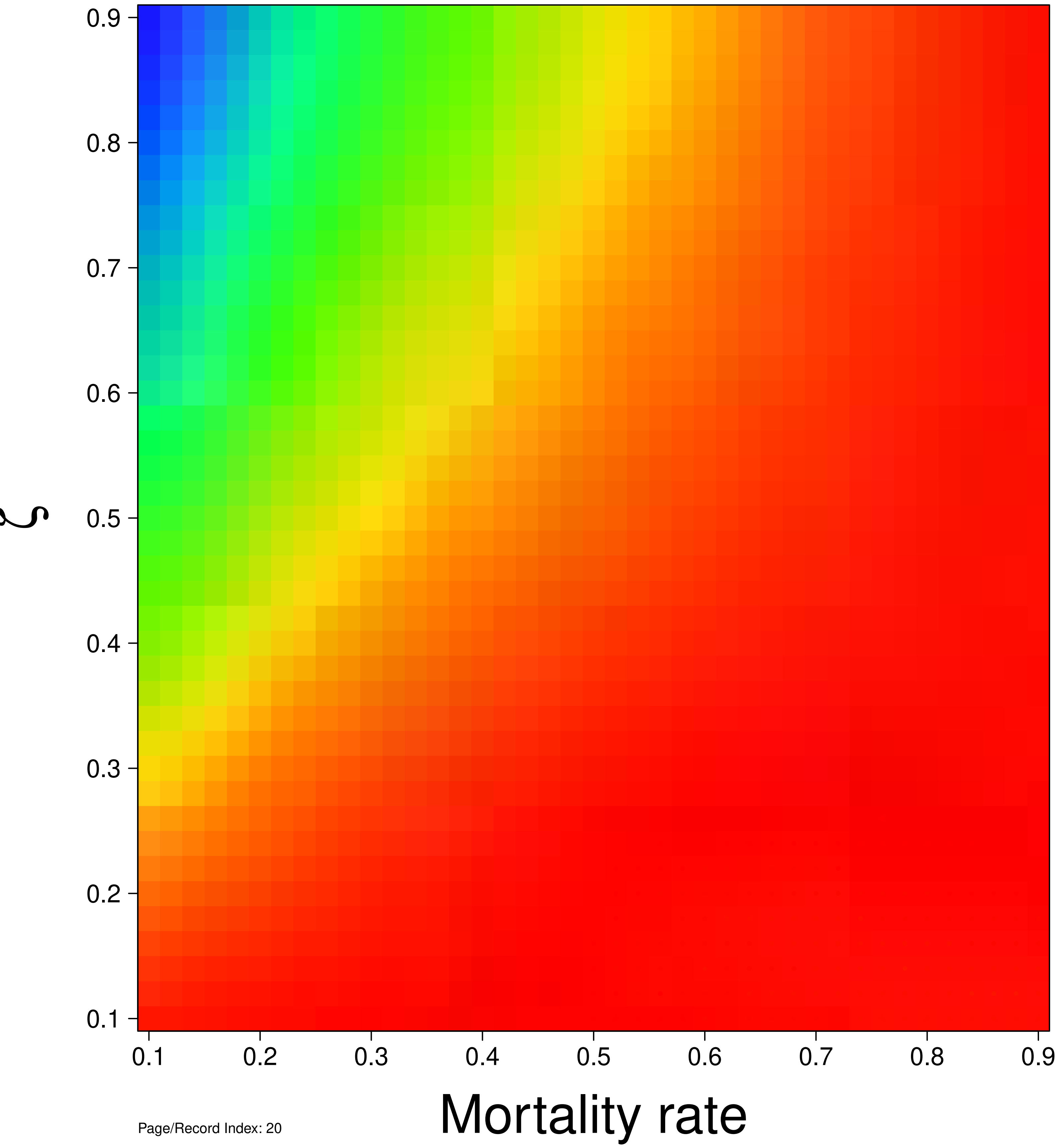

**DATA RECORD INFORMATION:**

| | |
| --- | --- |
| **selFce:** | soft_sel |
| **repFce:** | mpv_log |
| **size:** | 1000 |
| **num_Parents:** | 4 |

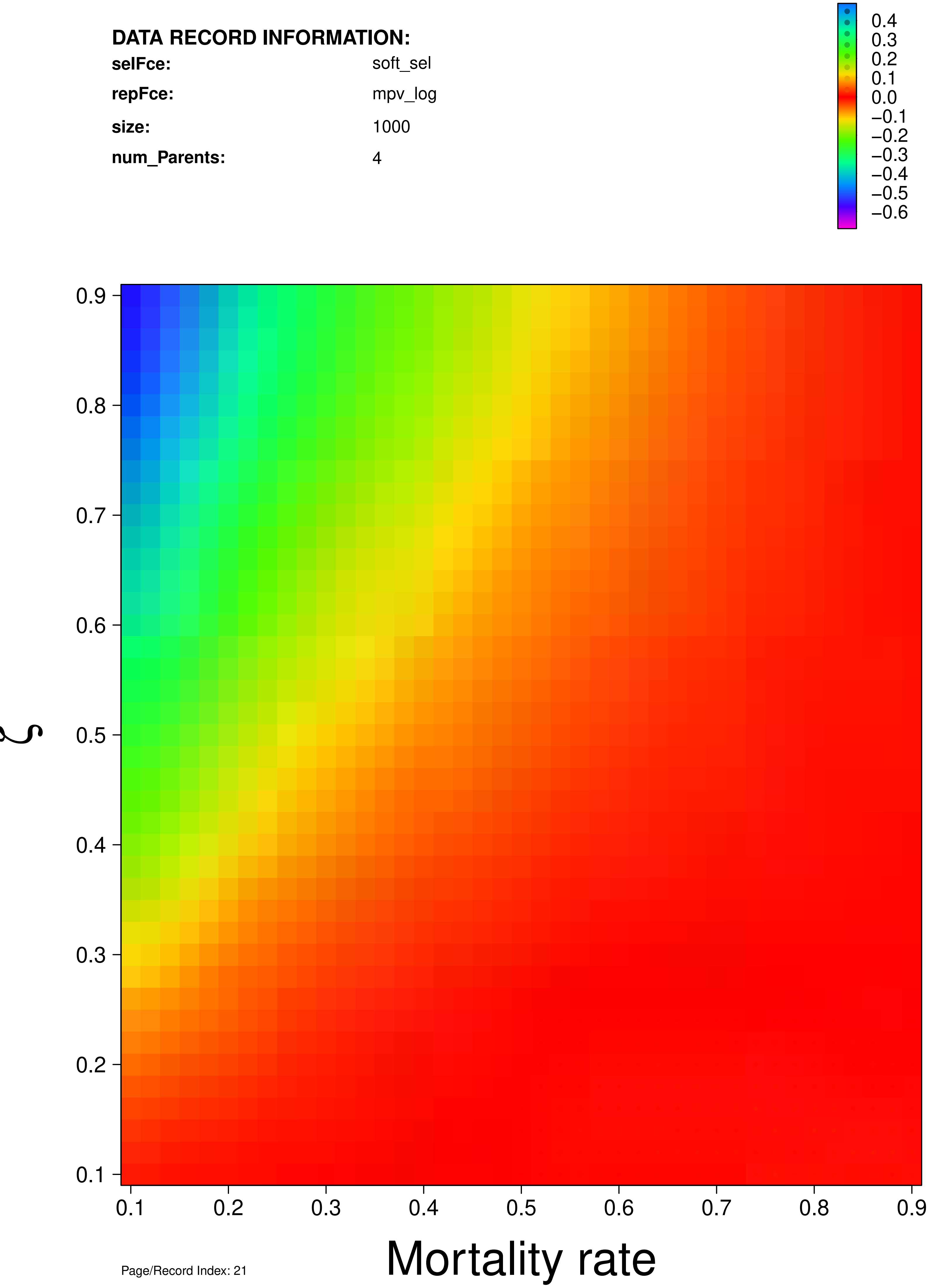

**DATA RECORD INFORMATION:**

| | |
|---|---|
| **selFce:** | soft_sel |
| **repFce:** | mpv_norm |
| **size:** | 40 |
| **num_Parents:** | 2 |

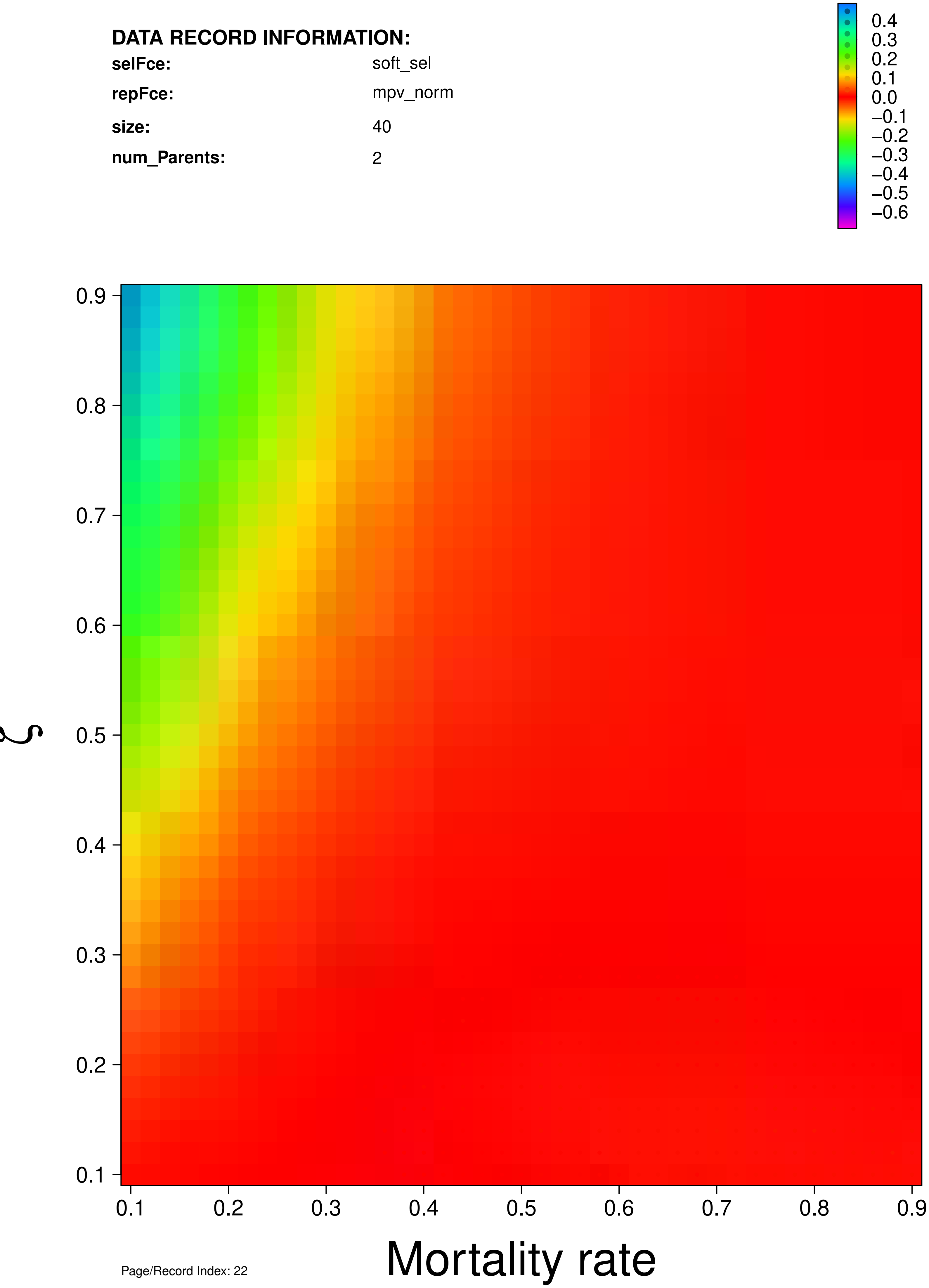

**DATA RECORD INFORMATION:**

| | |
|---|---|
| **selFce:** | soft_sel |
| **repFce:** | mpv_norm |
| **size:** | 200 |
| **num_Parents:** | 2 |

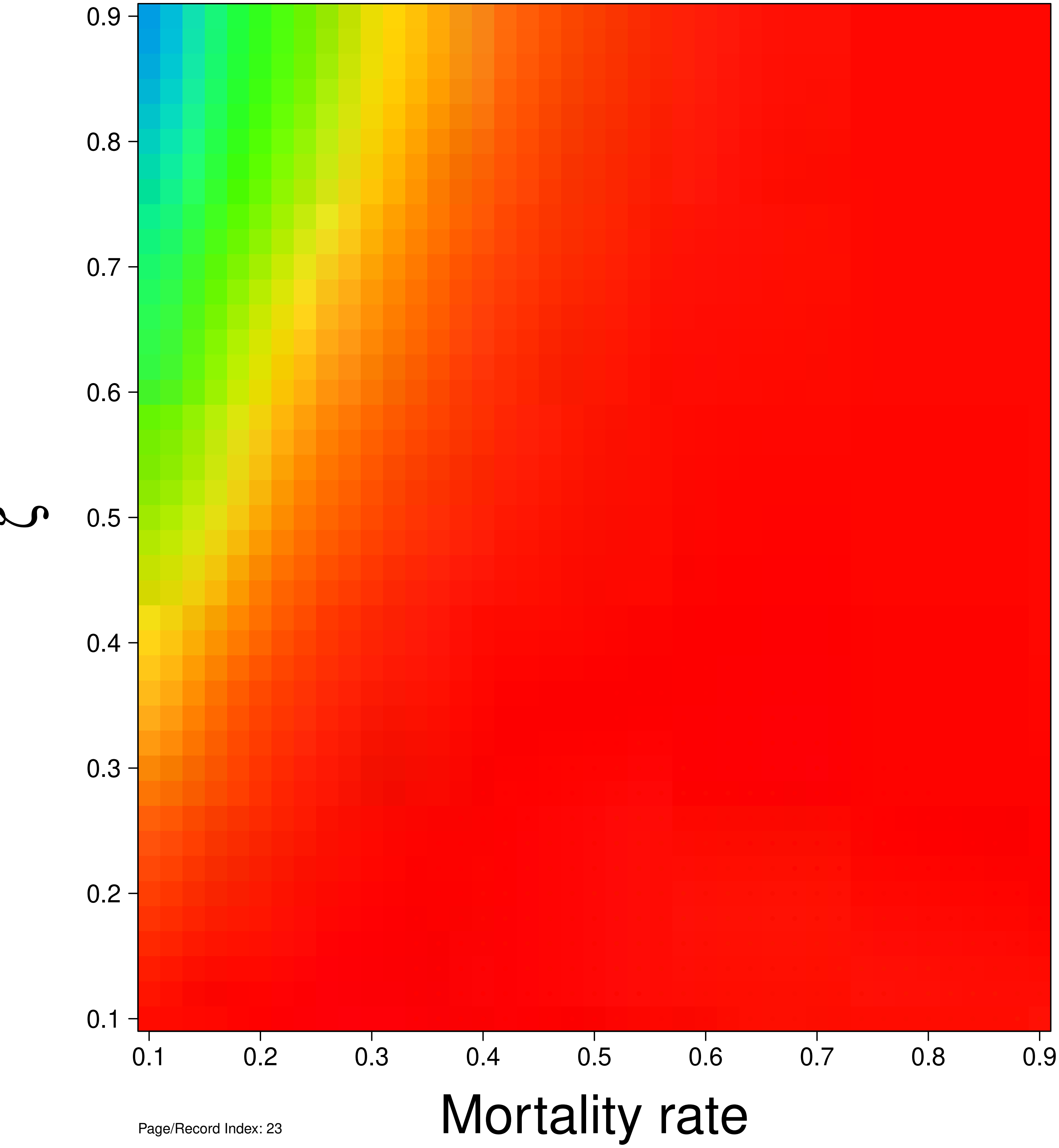

**DATA RECORD INFORMATION:**

| | |
|---|---|
| **selFce:** | soft_sel |
| **repFce:** | mpv_norm |
| **size:** | 1000 |
| **num_Parents:** | 2 |

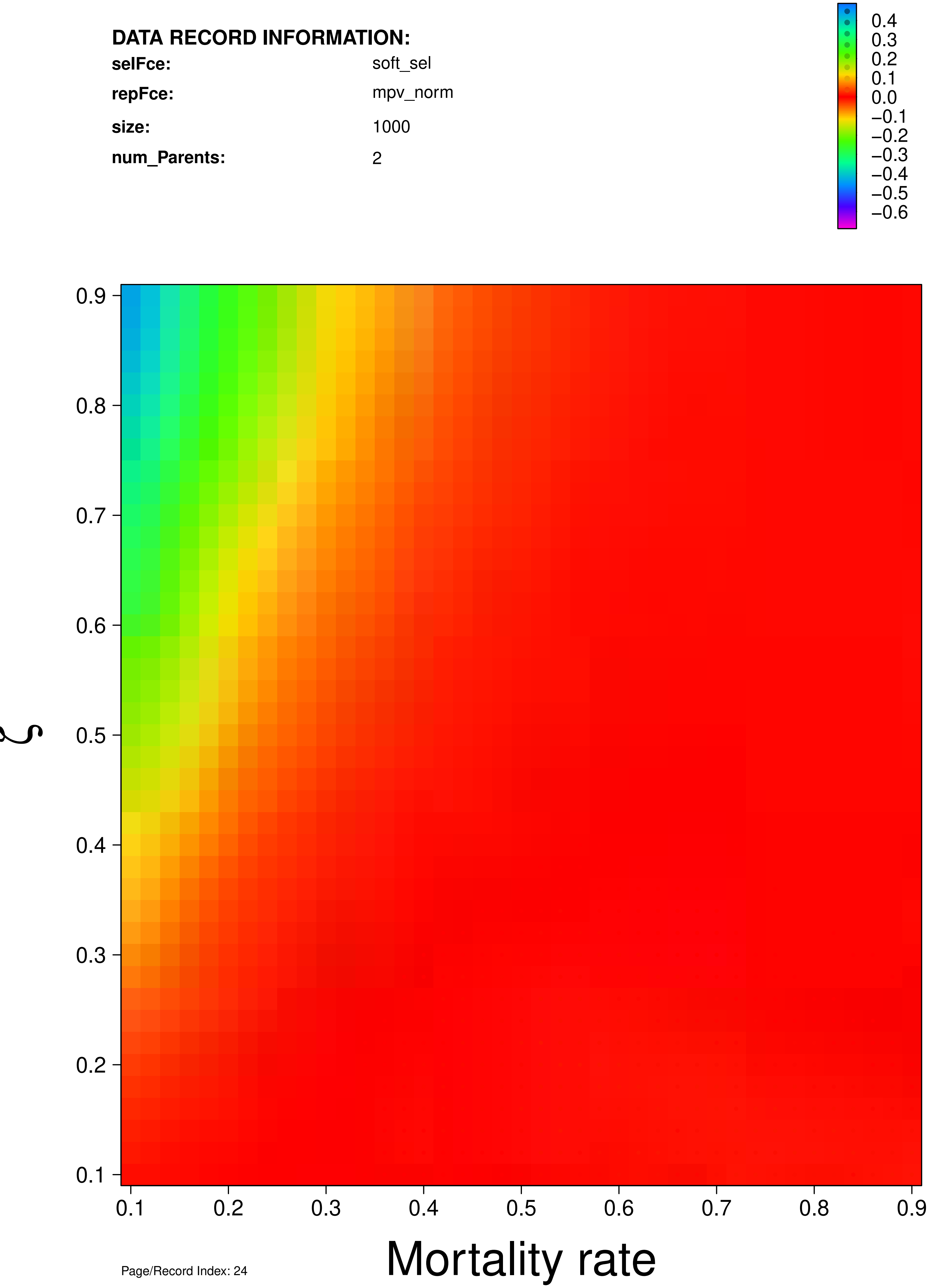

**DATA RECORD INFORMATION:**

| | |
|---|---|
| **selFce:** | soft_sel |
| **repFce:** | mpv_norm |
| **size:** | 40 |
| **num_Parents:** | 3 |

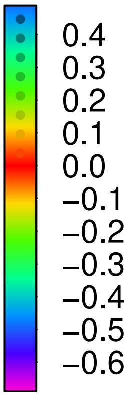



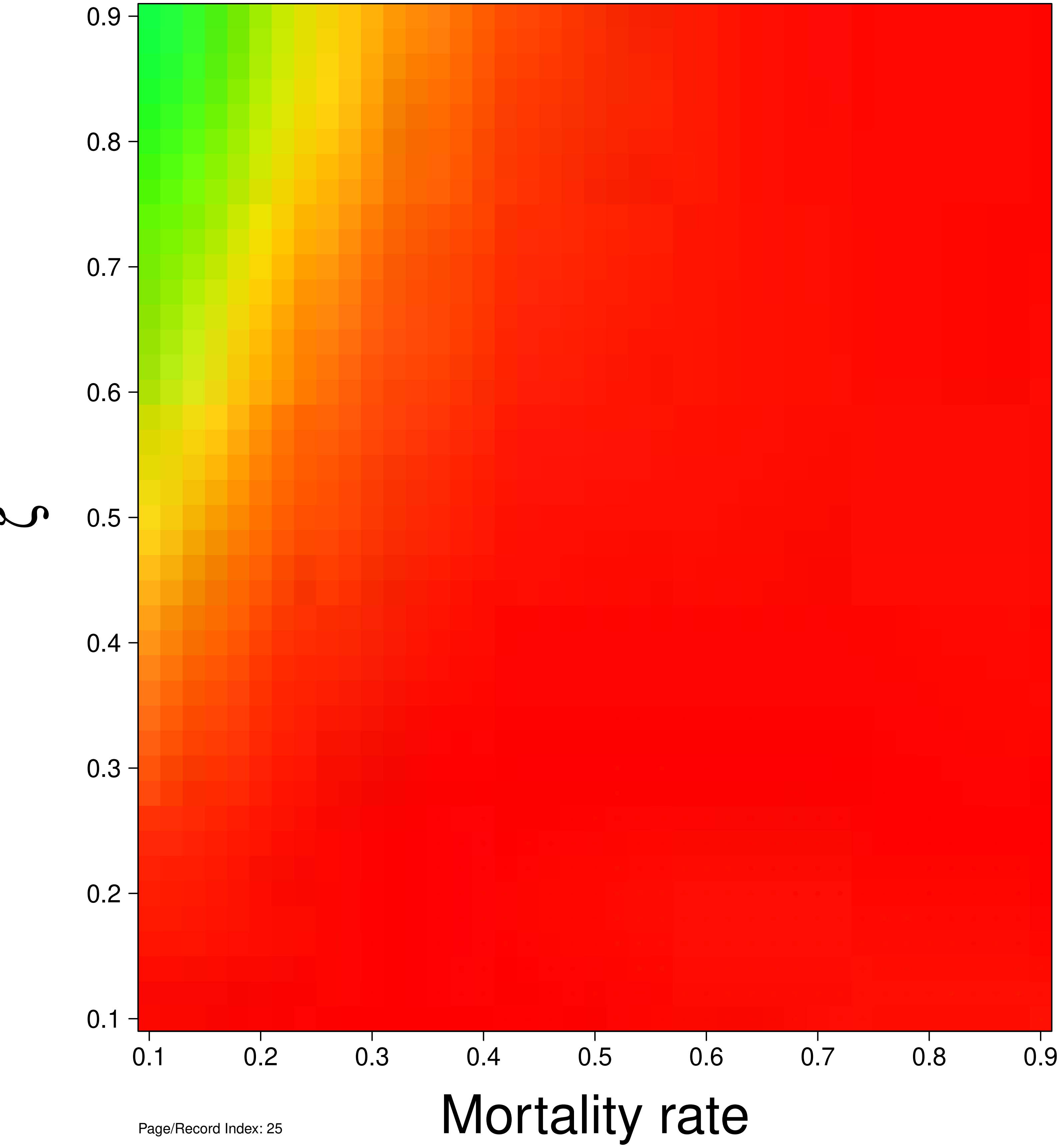

**DATA RECORD INFORMATION:**

| | |
| --- | --- |
| **selFce:** | soft_sel |
| **repFce:** | mpv_norm |
| **size:** | 200 |
| **num_Parents:** | 3 |

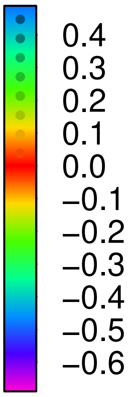



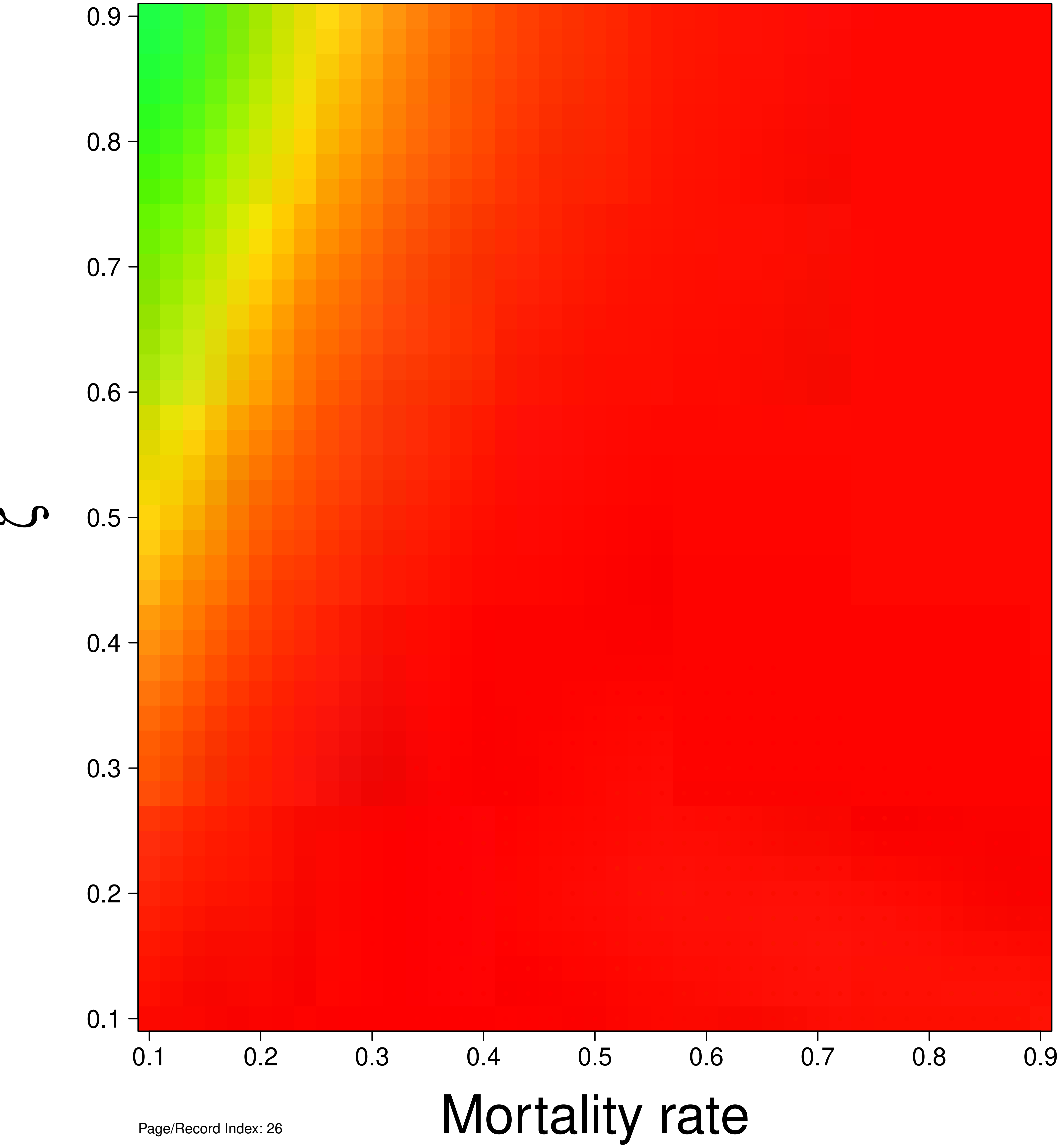

**DATA RECORD INFORMATION:**

| | |
|---|---|
| **selFce:** | soft_sel |
| **repFce:** | mpv_norm |
| **size:** | 1000 |
| **num_Parents:** | 3 |

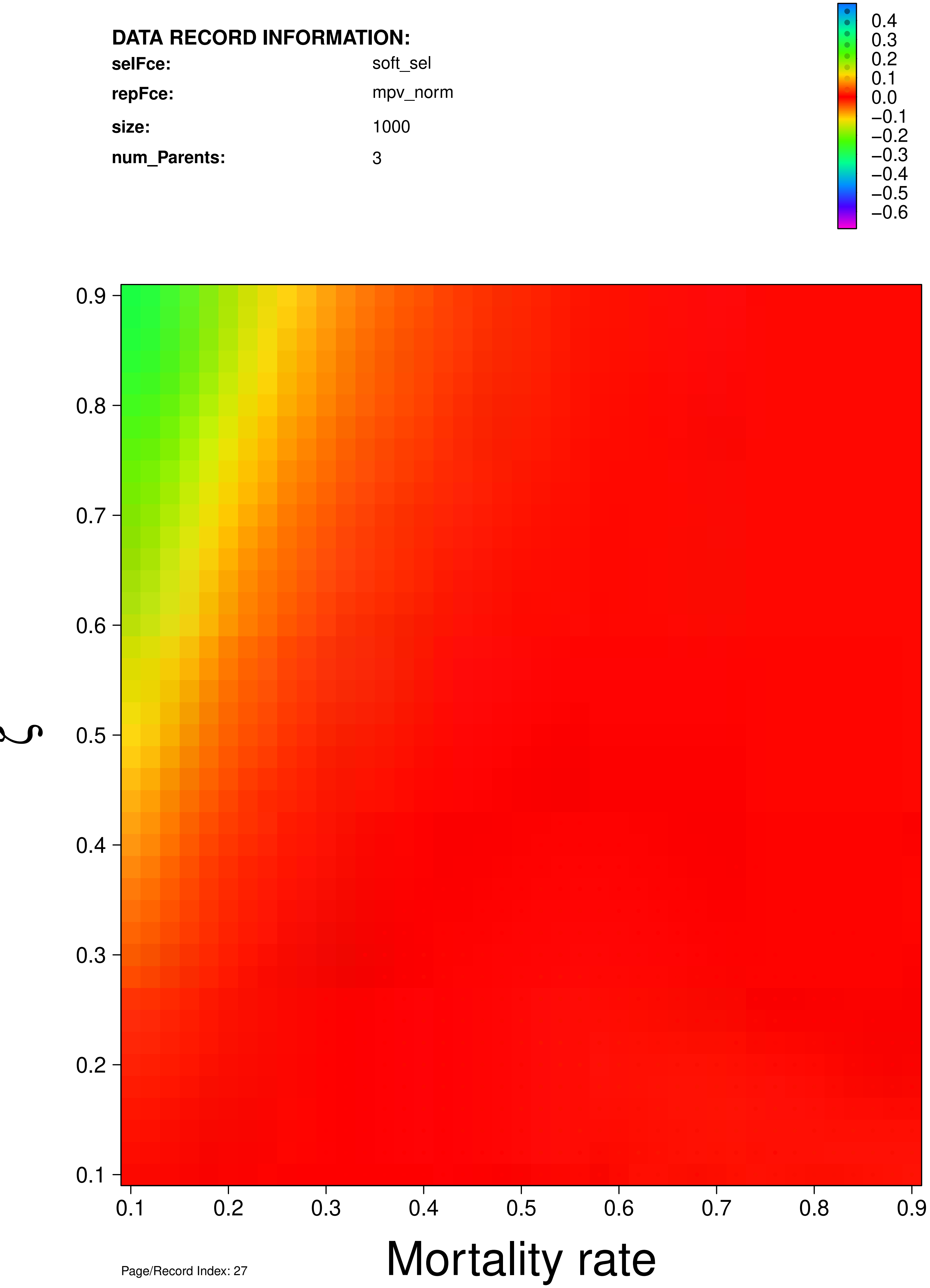

**DATA RECORD INFORMATION:**

| | |
|---|---|
| **selFce:** | soft_sel |
| **repFce:** | mpv_norm |
| **size:** | 40 |
| **num_Parents:** | 4 |

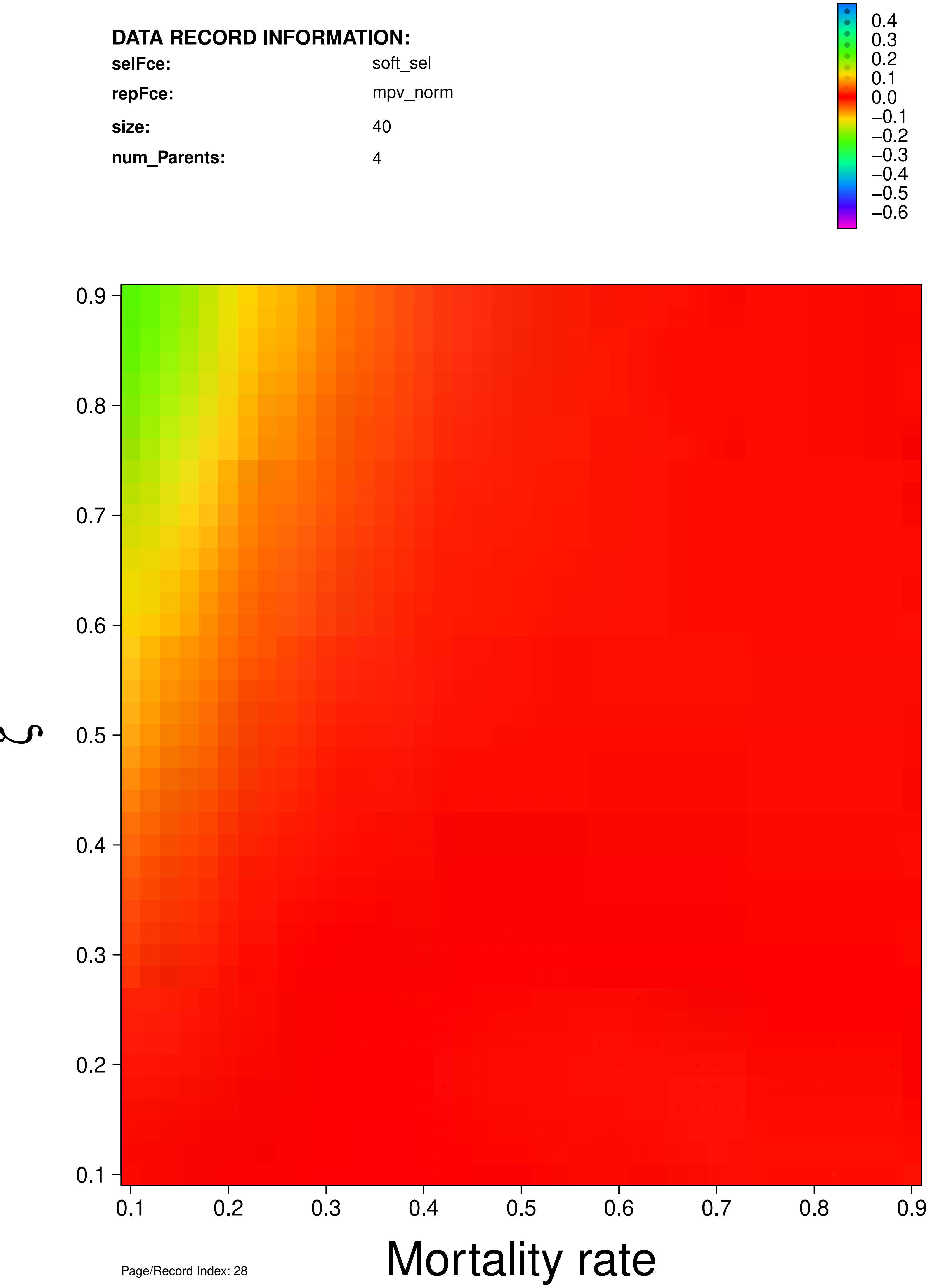

**DATA RECORD INFORMATION:**

| | |
|---|---|
| **selFce:** | soft_sel |
| **repFce:** | mpv_norm |
| **size:** | 200 |
| **num_Parents:** | 4 |

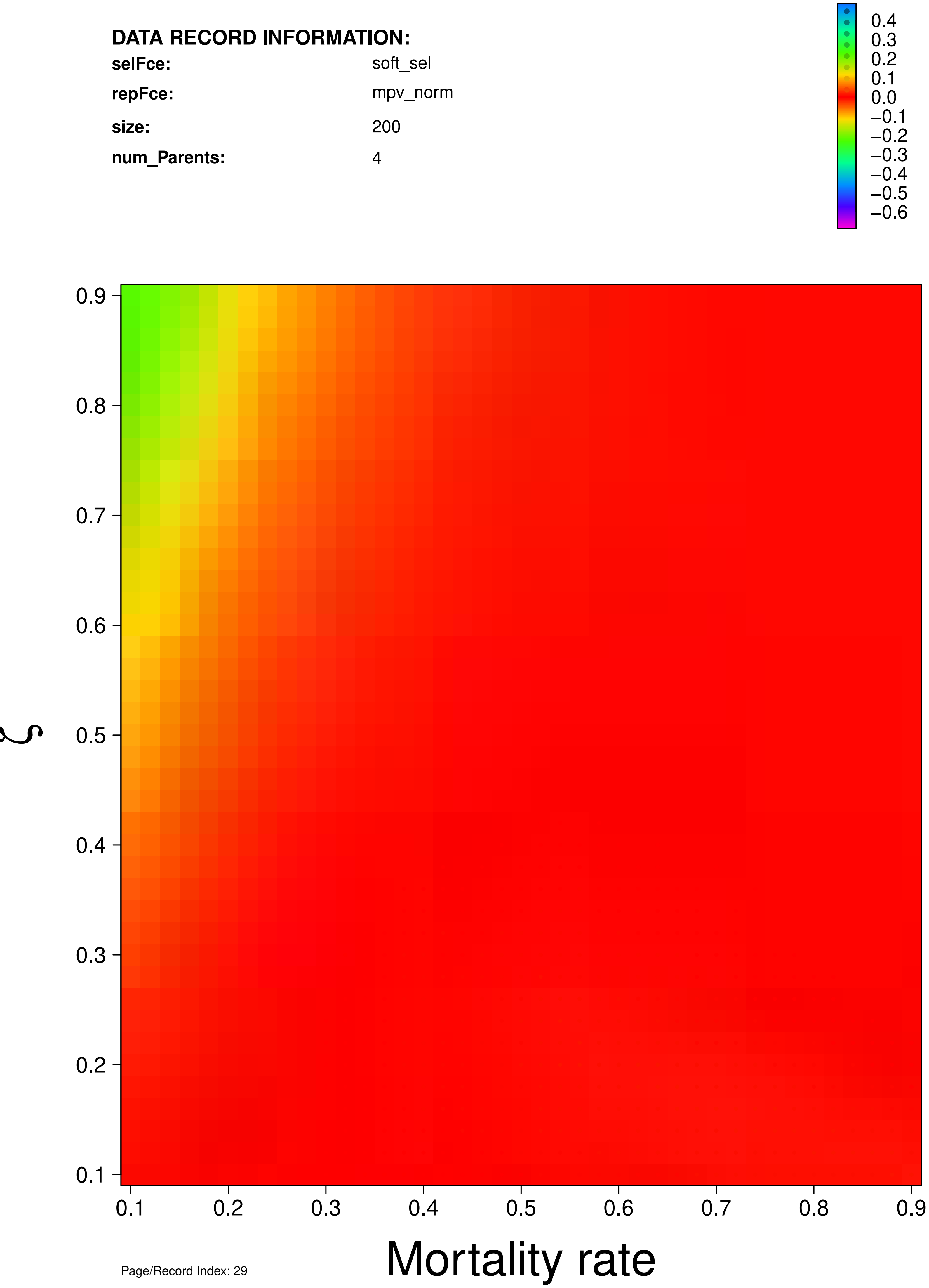

**DATA RECORD INFORMATION:**

| | |
|---|---|
| **selFce:** | soft_sel |
| **repFce:** | mpv_norm |
| **size:** | 1000 |
| **num_Parents:** | 4 |

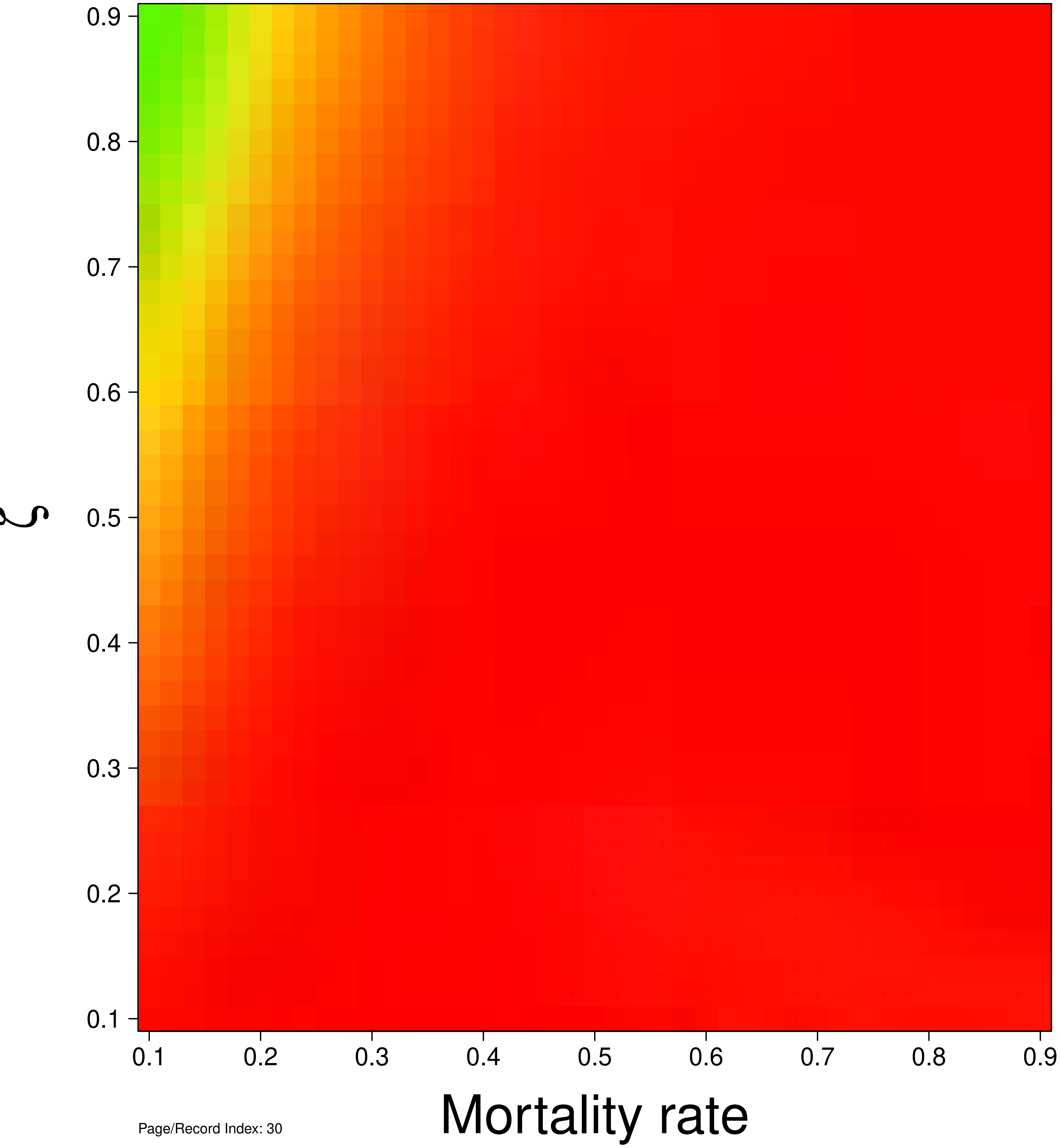

# GP–log   GFF selection   $\sigma_{\text{log}} = 0.1$   $\sigma_{\text{sel}} = 0.1$   $o = 1$

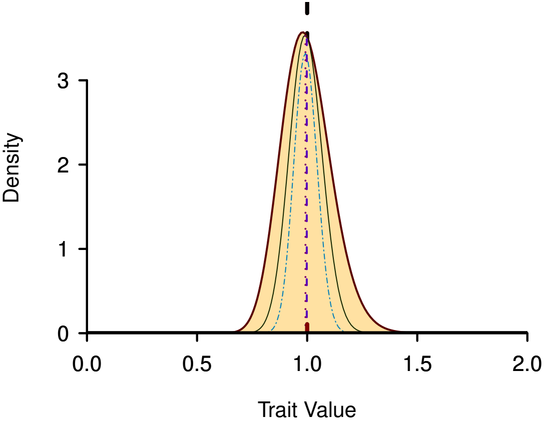


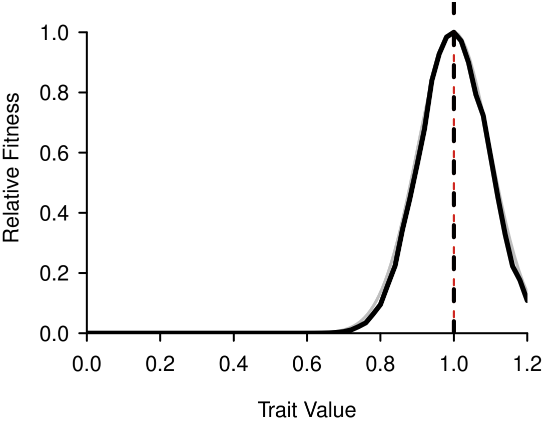


#### Results summary

**Mean:** 0.9982

**Median:** 0.9923

**Optimum of** $W_R^1(x) = 1$

**Optimum of** $W_R^2(x) = 1$

**Optimum of** $W_R^3(x) = 1$

**Optimum of** $W_R(x) = 1$

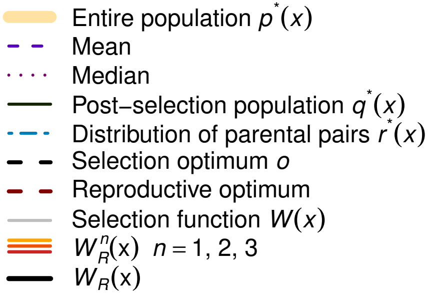

# GP–log   Soft selection   $\sigma_{\log} = 0.1$   $m = 0.1$   $o = 1$

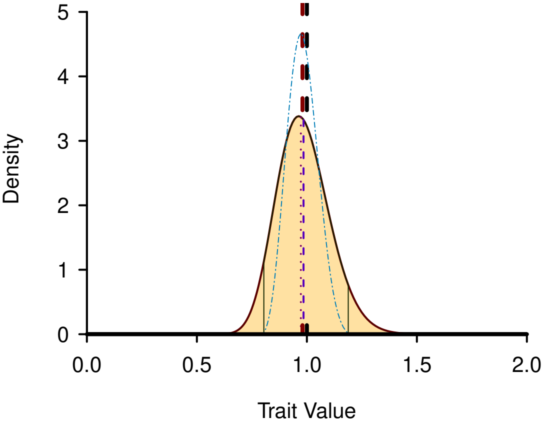


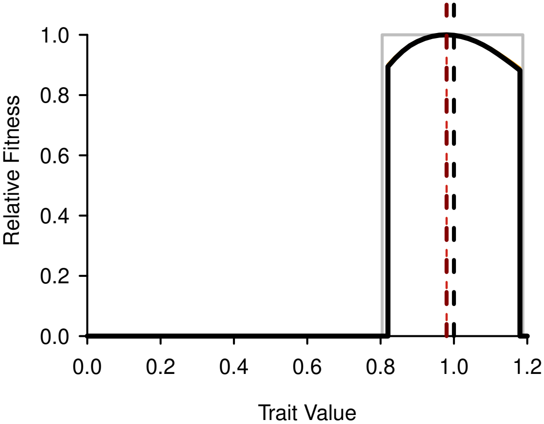


#### Results summary

**Mean:** 0.9847

**Median:** 0.9726

**Optimum of** $W_R^1(x) = 0.98$

**Optimum of** $W_R^2(x) = 0.98$

**Optimum of** $W_R^3(x) = 0.98$

**Optimum of** $W_R(x) = 0.98$

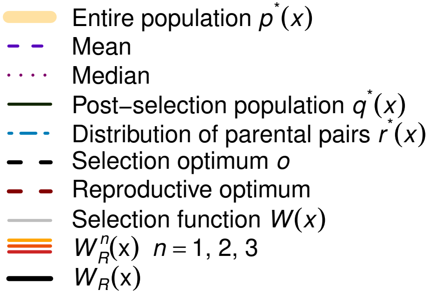

### MPV lognormal  GFF selection  $\zeta = 0.1$  $\sigma_{sel} = 0.1$  $o = 1$

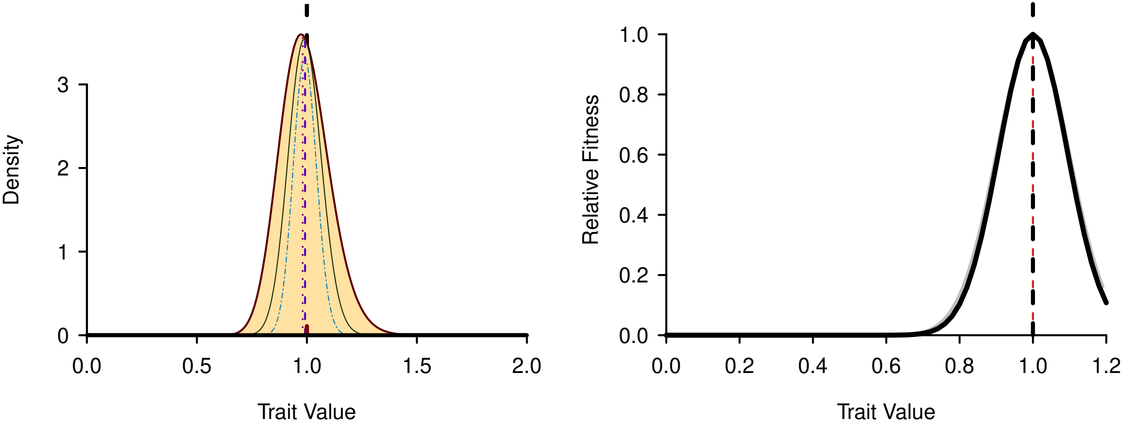


#### Results summary

**Mean:** 0.9918

**Median:** 0.981

**Optimum of** $W_R^1(x) = 1$

**Optimum of** $W_R^2(x) = 1$

**Optimum of** $W_R^3(x) = 1$

**Optimum of** $W_R(x) = 1$

# MPV lognormal    Soft selection    $\zeta = 0.1$    $m = 0.1$    $o = 1$

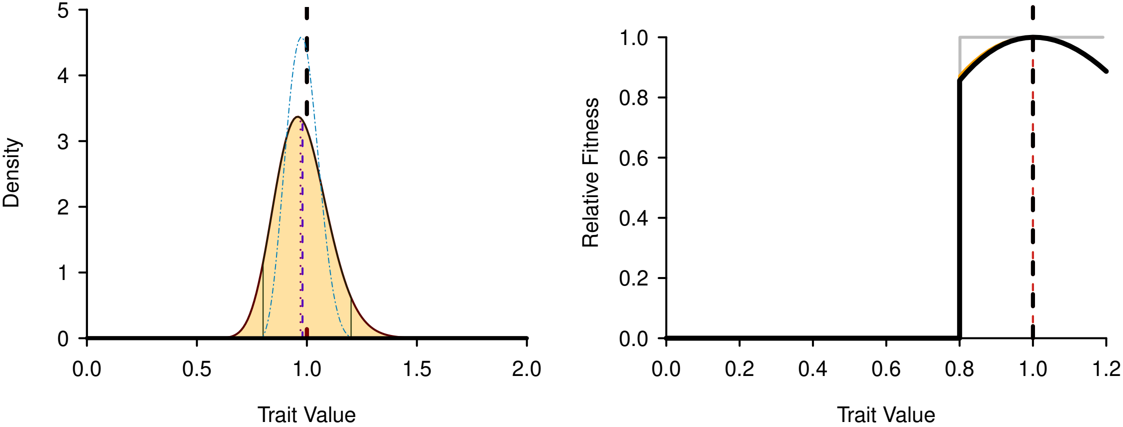


#### Results summary

**Mean:** 0.9801

**Median:** 0.971

**Optimum of** $W_R^1(x) = 1$

**Optimum of** $W_R^2(x) = 1$

**Optimum of** $W_R^3(x) = 1$

**Optimum of** $W_R(x) = 1$

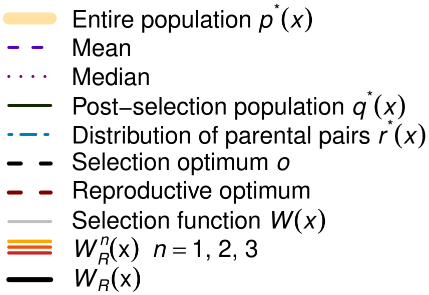

# MPV normal   GFF selection   $\zeta = 0.1$   $\sigma_{sel} = 0.1$   $o = 1$

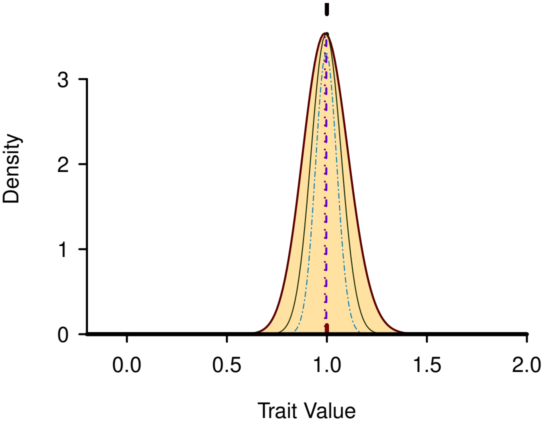



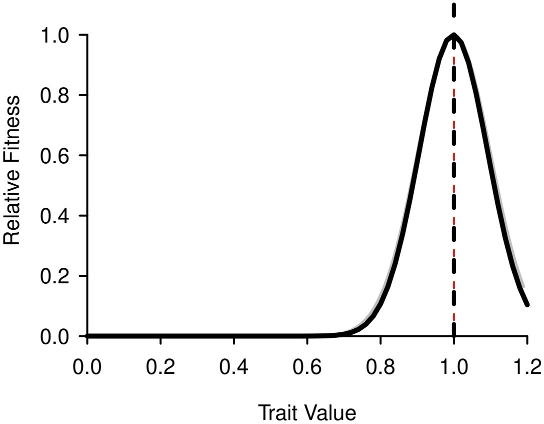



#### Results summary

**Mean:** 0.997

**Median:** 0.99

**Optimum of** $W_R^1(x) = 1$

**Optimum of** $W_R^2(x) = 1$

**Optimum of** $W_R^3(x) = 1$

**Optimum of** $W_R(x) = 1$

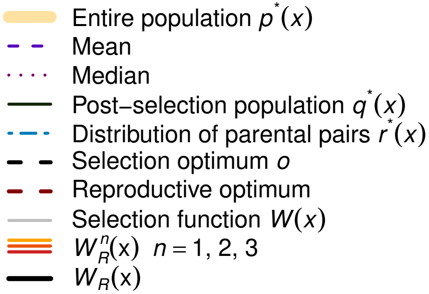

### MPV normal  Soft selection  $\zeta = 0.1$  $m = 0.1$  $o = 1$

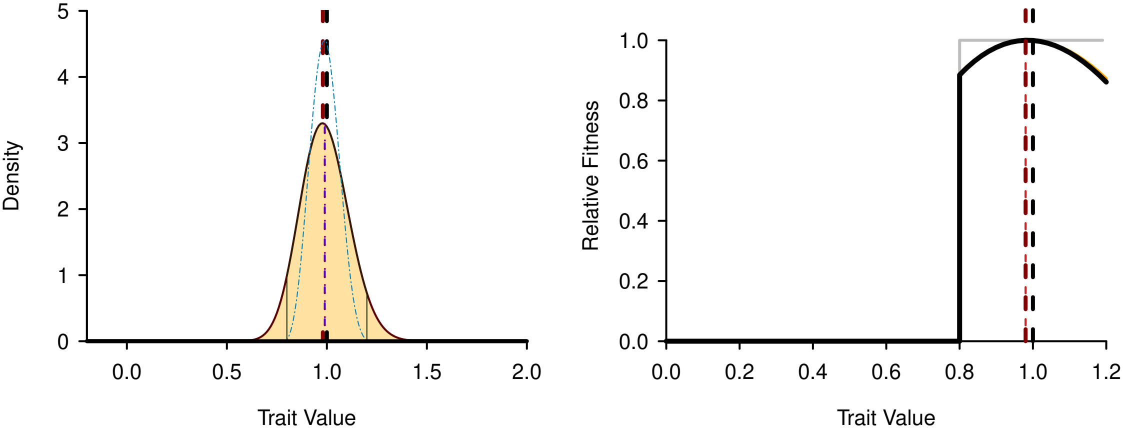


#### Results summary

**Mean:** 0.9895

**Median:** 0.99

**Optimum of** $W_R^1(x) = 0.98$

**Optimum of** $W_R^2(x) = 0.98$

**Optimum of** $W_R^3(x) = 0.98$

**Optimum of** $W_R(x) = 0.98$

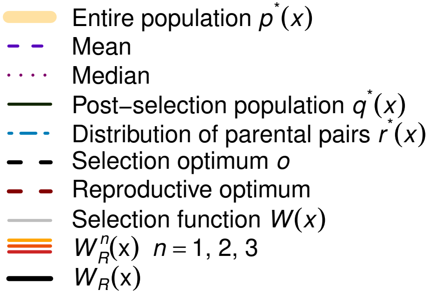

### GP–log GFF selection $\sigma_{\text{log}} = 0.1$ $\sigma_{\text{sel}} = 0.3$ $o = 1$

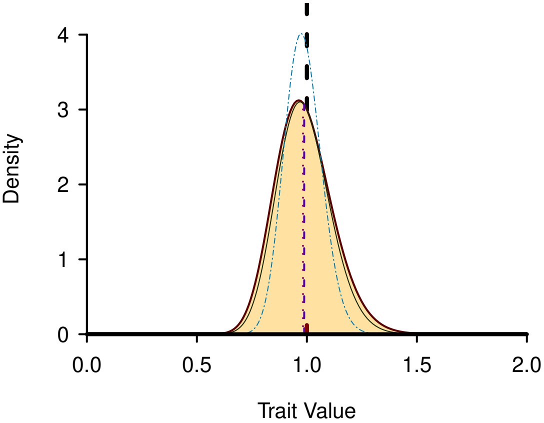


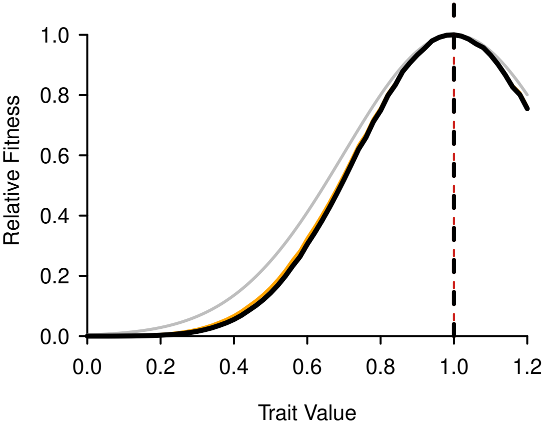


#### Results summary

**Mean:** 0.9877

**Median:** 0.9824

**Optimum of** $W_R^1(x) = 1$

**Optimum of** $W_R^2(x) = 1$

**Optimum of** $W_R^3(x) = 1$

**Optimum of** $W_R(x) = 1$

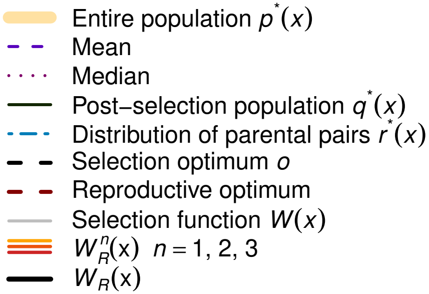

### GP–log  Soft selection  $\sigma_{\log} = 0.1$  $m = 0.3$  $o = 1$

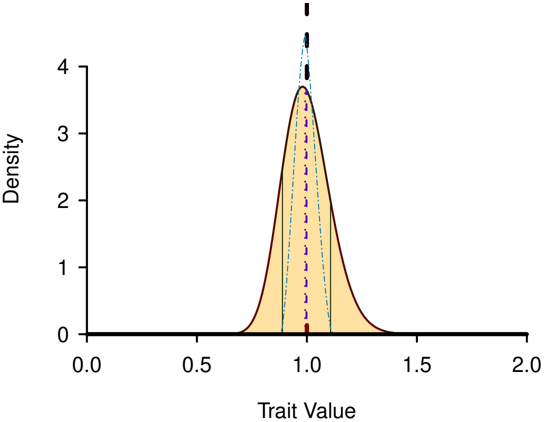


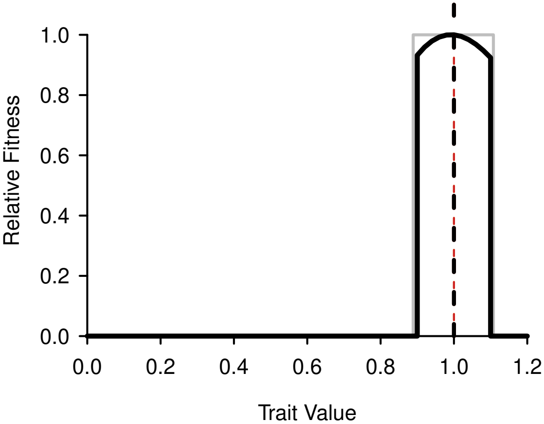


#### Results summary

**Mean:** 0.9982

**Median:** 0.9923

**Optimum of** $W_R^1(x) = 1$

**Optimum of** $W_R^2(x) = 1$

**Optimum of** $W_R^3(x) = 1$

**Optimum of** $W_R(x) = 1$

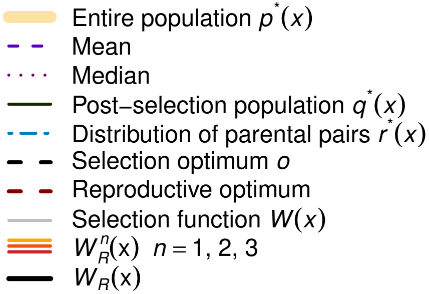

### MPV lognormal  GFF selection  $\zeta = 0.1$  $\sigma_{sel} = 0.3$  $o = 1$

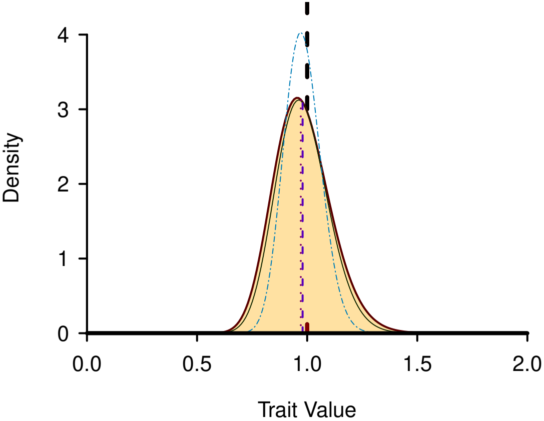



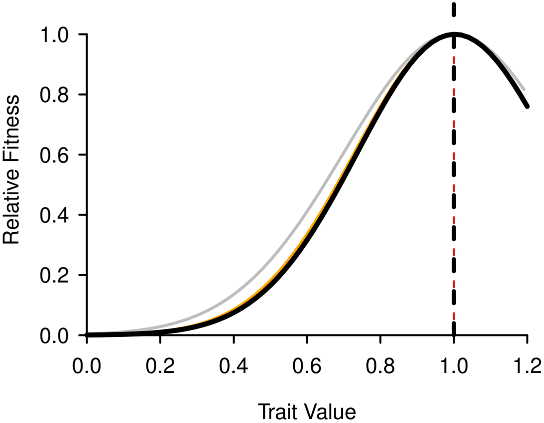



#### Results summary

**Mean:** 0.9793

**Median:** 0.971

**Optimum of** $W_R^1(x) = 1$

**Optimum of** $W_R^2(x) = 1$

**Optimum of** $W_R^3(x) = 1$

**Optimum of** $W_R(x) = 1$

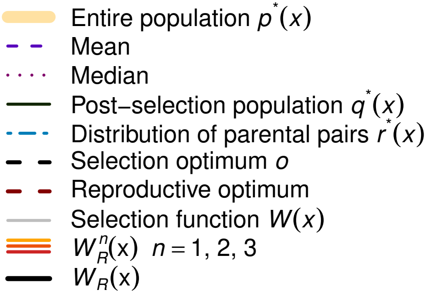

# MPV lognormal   Soft selection   $\zeta = 0.1$   $m = 0.3$   $o = 1$

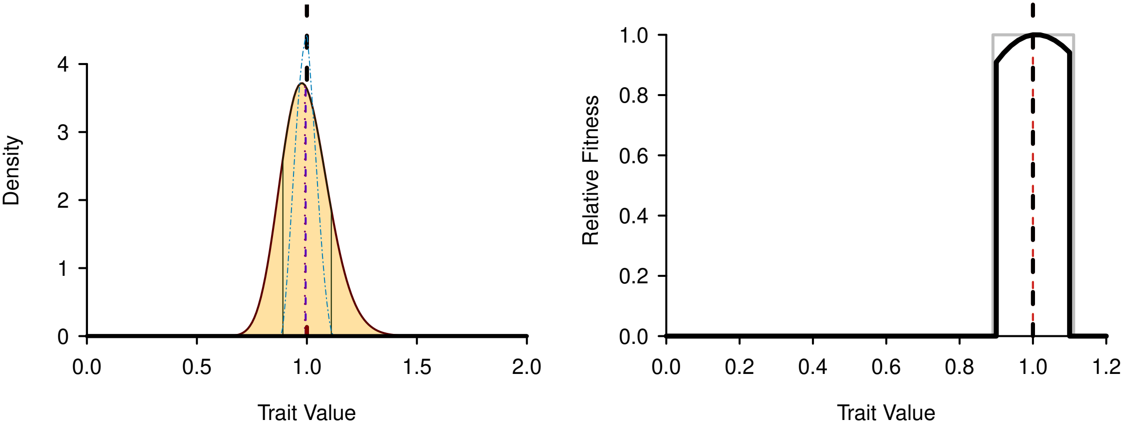



#### Results summary

**Mean:** 0.9944

**Median:** 0.991

**Optimum of** $W_R^1(x) = 1$

**Optimum of** $W_R^2(x) = 1$

**Optimum of** $W_R^3(x) = 1$

**Optimum of** $W_R(x) = 1$

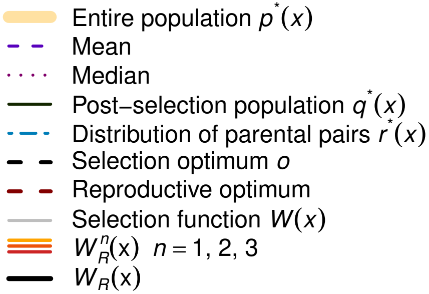

### MPV normal  GFF selection  $\zeta = 0.1$  $\sigma_{sel} = 0.3$  $o = 1$

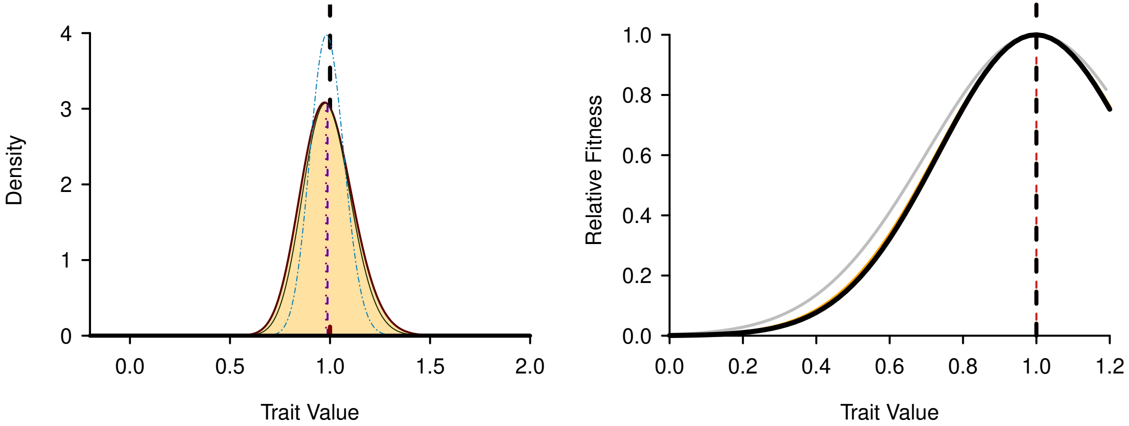


#### Results summary

**Mean:** 0.9877

**Median:** 0.98

**Optimum of** $W_R^1(x) = 1$

**Optimum of** $W_R^2(x) = 1$

**Optimum of** $W_R^3(x) = 1$

**Optimum of** $W_R(x) = 1$

# MPV normal    Soft selection    $\zeta = 0.1$    $m = 0.3$    $o = 1$

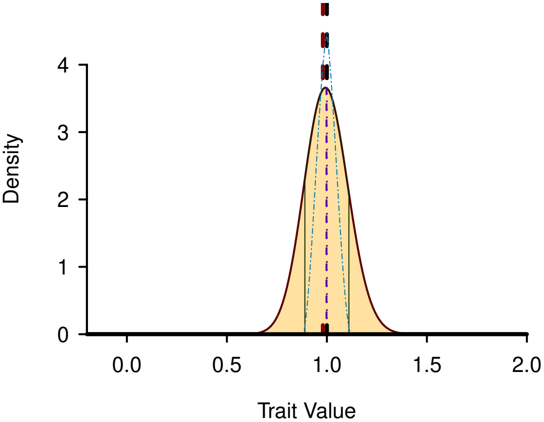


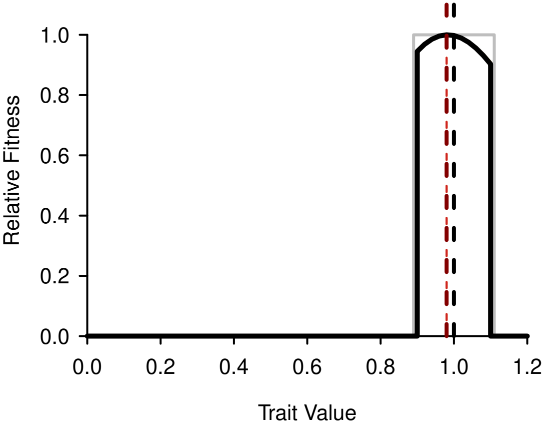


#### Results summary

**Mean:** 0.9981

**Median:** 1

**Optimum of** $W_R^1(x) = 0.98$

**Optimum of** $W_R^2(x) = 0.98$

**Optimum of** $W_R^3(x) = 0.98$

**Optimum of** $W_R(x) = 0.98$

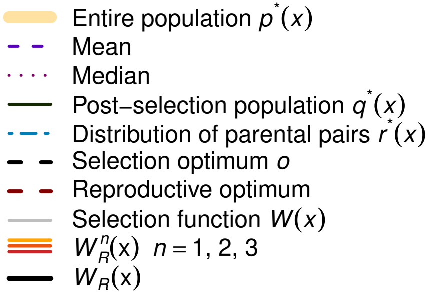

# GP–log    GFF selection    $\sigma_{\text{log}} = 0.1$    $\sigma_{\text{sel}} = 0.5$    $o = 1$

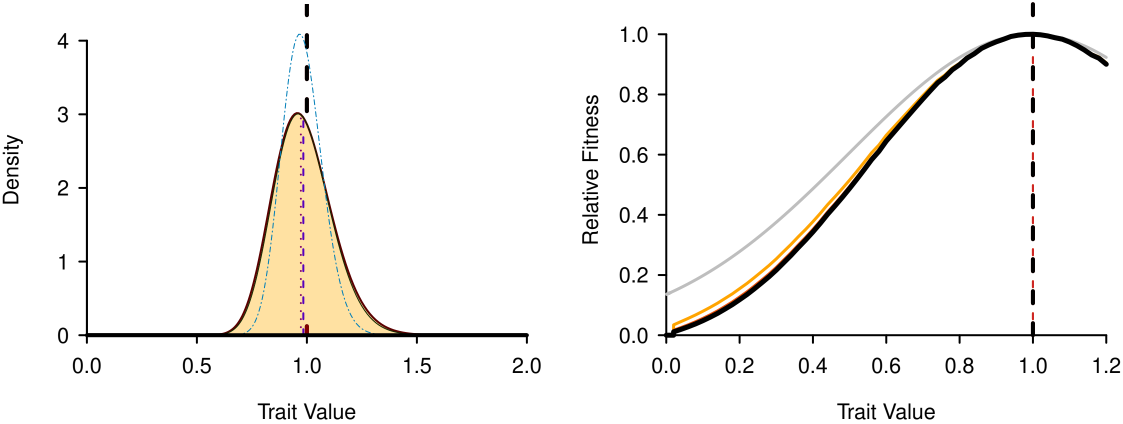


#### Results summary

**Mean:** 0.9839

**Median:** 0.9726

**Optimum of** $W_R^1(x) = 1$

**Optimum of** $W_R^2(x) = 1$

**Optimum of** $W_R^3(x) = 1$

**Optimum of** $W_R(x) = 1$

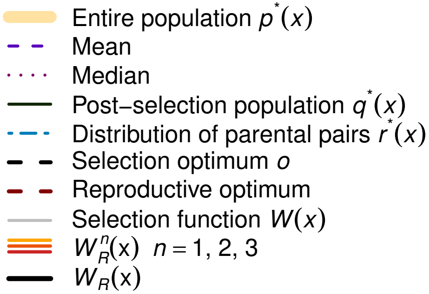

# GP−log   Soft selection   $\sigma_{\log} = 0.1$   $m = 0.5$   $o = 1$

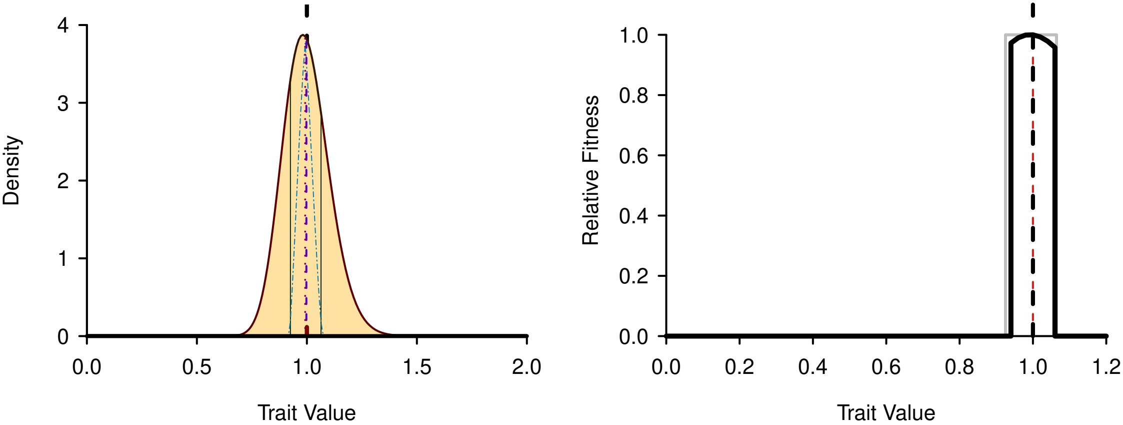



#### Results summary

**Mean:** 0.9977

**Median:** 0.9923

**Optimum of** $W_R^1(x) = 1$

**Optimum of** $W_R^2(x) = 1$

**Optimum of** $W_R^3(x) = 1$

**Optimum of** $W_R(x) = 1$

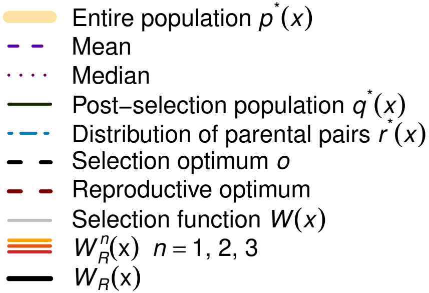

# MPV lognormal   GFF selection   $\zeta = 0.1$   $\sigma_{sel} = 0.5$   $o = 1$

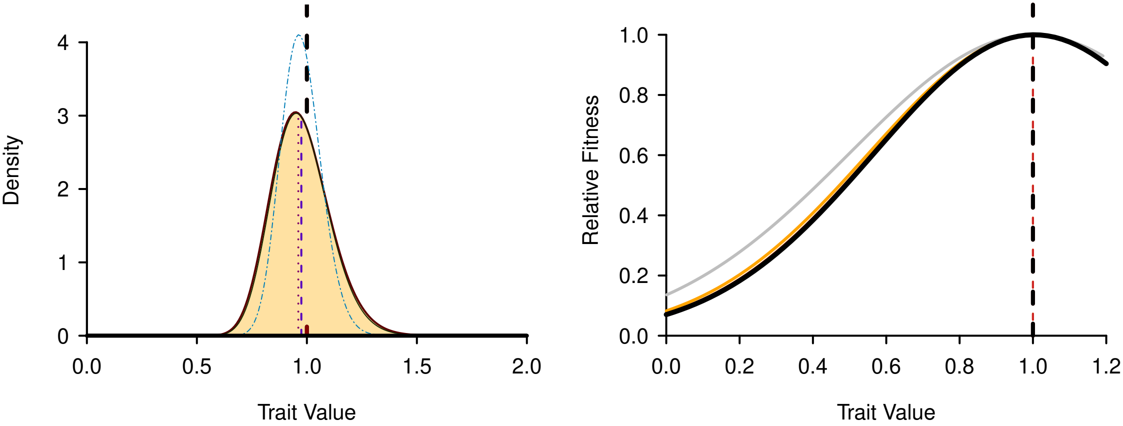


#### Results summary

**Mean:** 0.9747

**Median:** 0.961

**Optimum of** $W_R^1(x) = 1$

**Optimum of** $W_R^2(x) = 1$

**Optimum of** $W_R^3(x) = 1$

**Optimum of** $W_R(x) = 1$

# MPV lognormal   Soft selection   $\zeta = 0.1$   $m = 0.5$   $o = 1$

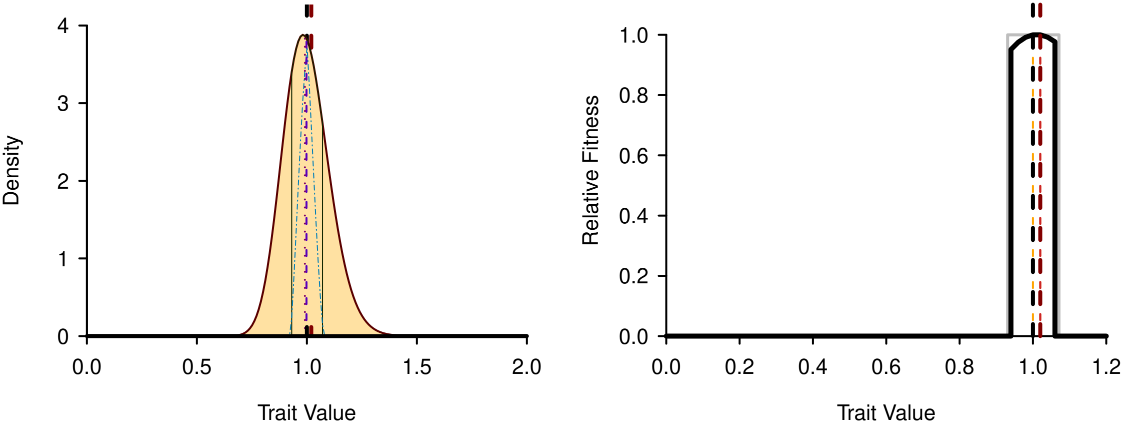



#### Results summary

**Mean:** 0.9982

**Median:** 0.991

**Optimum of** $W_R^1(x) = 1$

**Optimum of** $W_R^2(x) = 1.02$

**Optimum of** $W_R^3(x) = 1.02$

**Optimum of** $W_R(x) = 1.02$

- Entire population $p^*(x)$
- Mean
- Median
- Post–selection population $q^*(x)$
- Distribution of parental pairs $r^*(x)$
- Selection optimum $o$
- Reproductive optimum
- Selection function $W(x)$
- $W_R^n(x)$  $n = 1, 2, 3$
- $W_R(x)$

# MPV normal   GFF selection   $\zeta = 0.1$   $\sigma_{sel} = 0.5$   $o = 1$

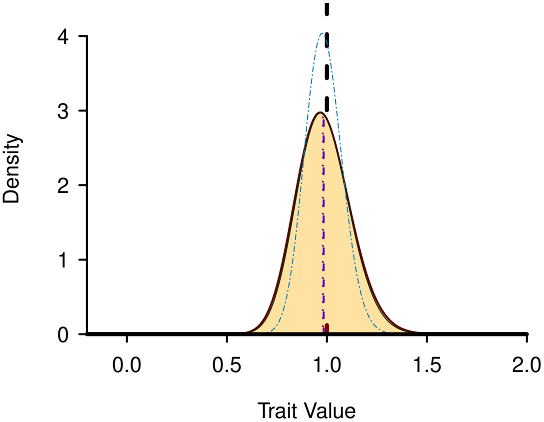


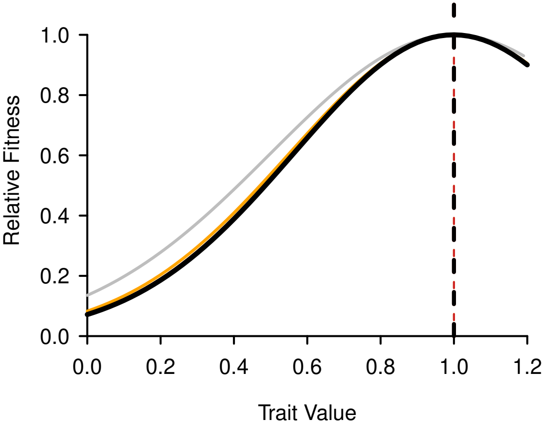


#### Results summary

**Mean:** 0.9839

**Median:** 0.98

**Optimum of** $W_R^1(x) = 1$

**Optimum of** $W_R^2(x) = 1$

**Optimum of** $W_R^3(x) = 1$

**Optimum of** $W_R(x) = 1$

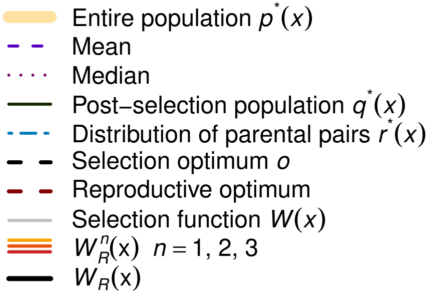

# MPV normal   Soft selection   $\zeta = 0.1$   $m = 0.5$   $o = 1$

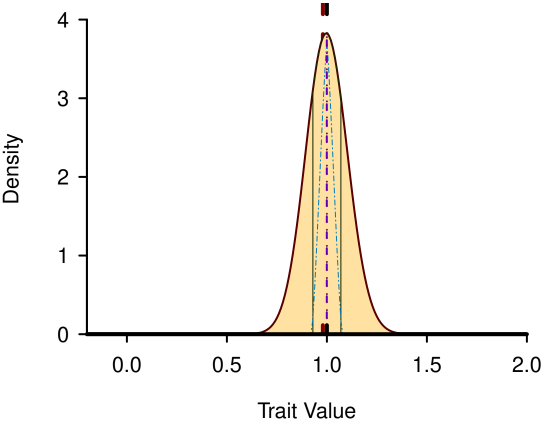


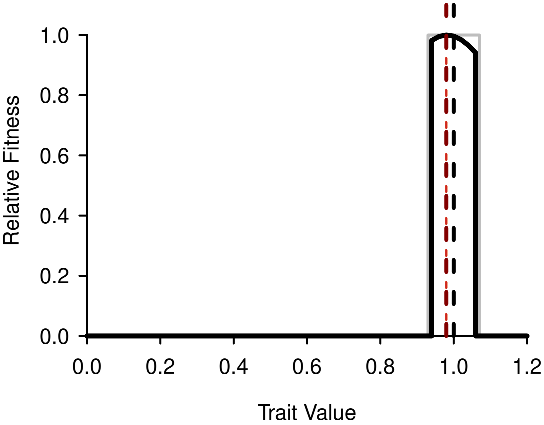


#### Results summary

**Mean:** 0.9996

**Median:** 1

**Optimum of** $W_R^1(x) = 0.98$

**Optimum of** $W_R^2(x) = 0.98$

**Optimum of** $W_R^3(x) = 0.98$

**Optimum of** $W_R(x) = 0.98$

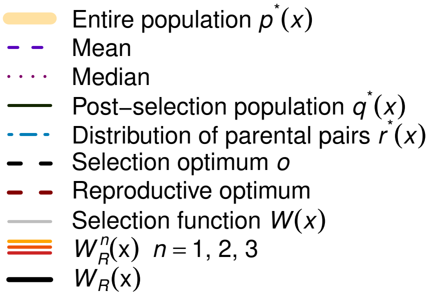

### GP–log GFF selection $\sigma_{\log} = 0.1$ $\sigma_{sel} = 0.7$ $o = 1$

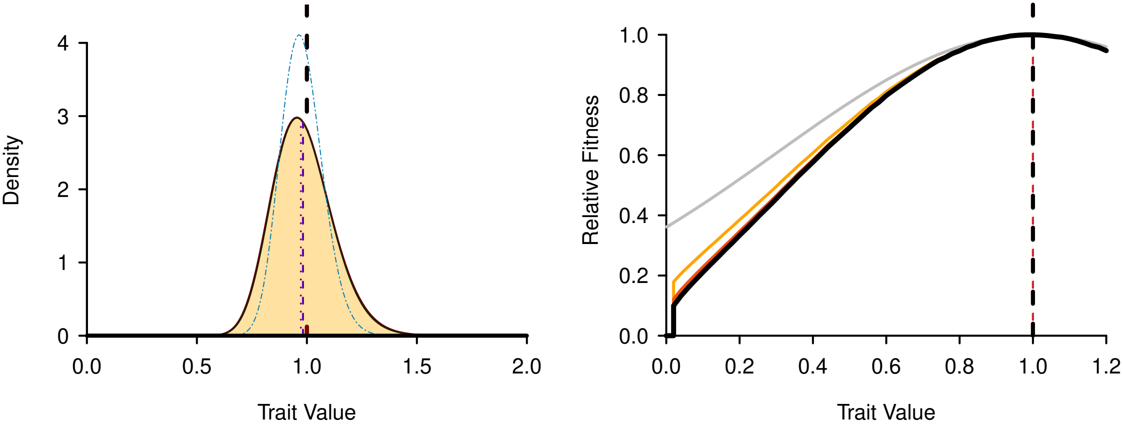


#### Results summary

**Mean:** 0.9823

**Median:** 0.9726

**Optimum of** $W_R^1(x) = 1$

**Optimum of** $W_R^2(x) = 1$

**Optimum of** $W_R^3(x) = 1$

**Optimum of** $W_R(x) = 1$

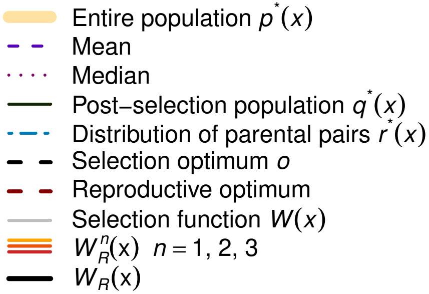

# GP–log   Soft selection   $\sigma_{\log} = 0.1$   $m = 0.7$   $o = 1$

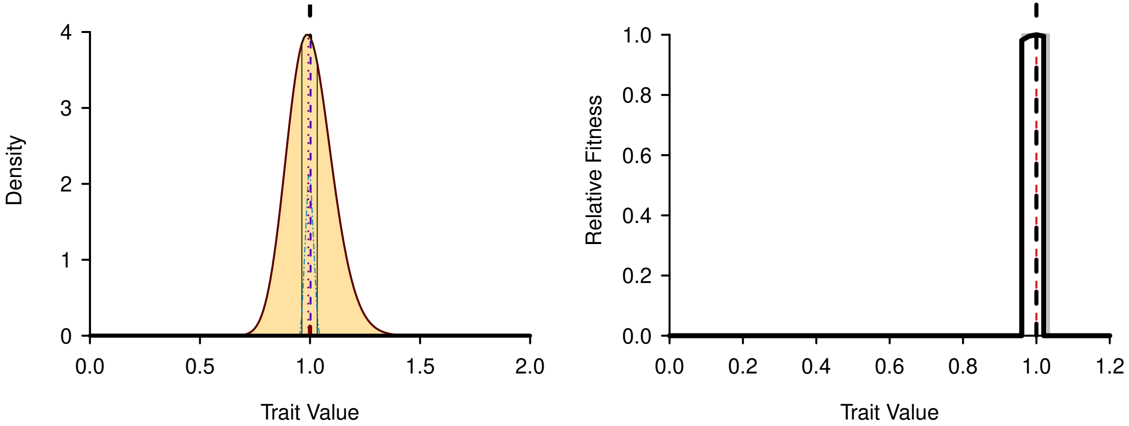


#### Results summary

**Mean:** 1.0024

**Median:** 0.9923

**Optimum of** $W_R^1(x) = 1$

**Optimum of** $W_R^2(x) = 1$

**Optimum of** $W_R^3(x) = 1$

**Optimum of** $W_R(x) = 1$

# MPV lognormal    GFF selection    $\zeta = 0.1$    $\sigma_{sel} = 0.7$    $o = 1$

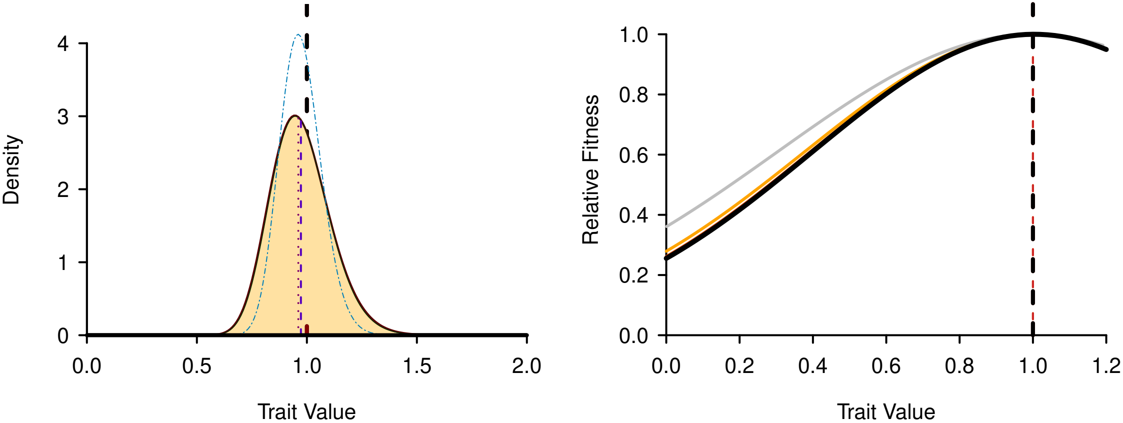



#### Results summary

**Mean:** 0.9729

**Median:** 0.961

**Optimum of** $W_R^1(x) = 1$

**Optimum of** $W_R^2(x) = 1$

**Optimum of** $W_R^3(x) = 1$

**Optimum of** $W_R(x) = 1$

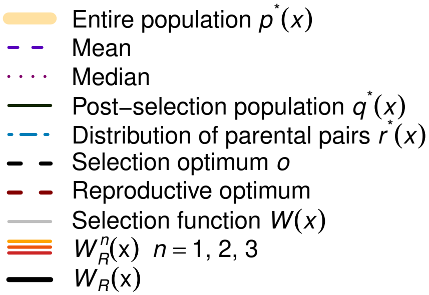

# MPV lognormal   Soft selection   $\zeta = 0.1$   $m = 0.7$   $o = 1$

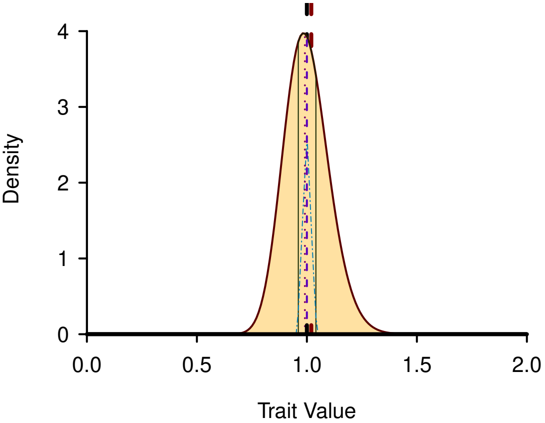


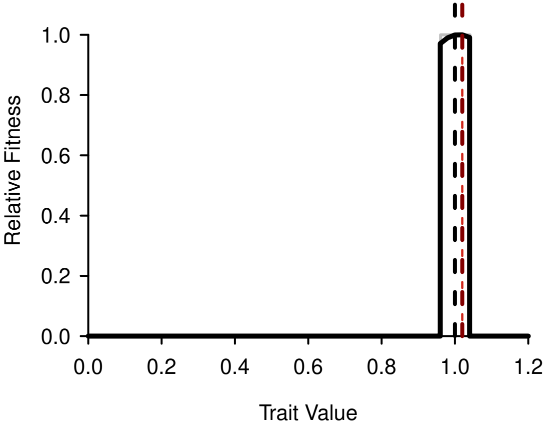


#### Results summary

**Mean:** 1

**Median:** 0.991

**Optimum of** $W_R^1(x) = 1.02$

**Optimum of** $W_R^2(x) = 1.02$

**Optimum of** $W_R^3(x) = 1.02$

**Optimum of** $W_R(x) = 1.02$

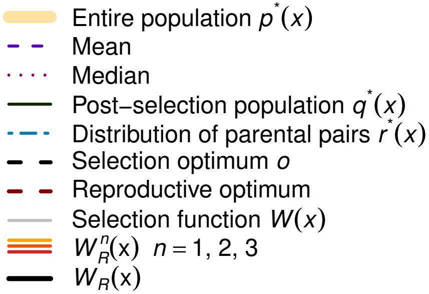

### MPV normal  GFF selection  $\zeta = 0.1$  $\sigma_{sel} = 0.7$  $o = 1$

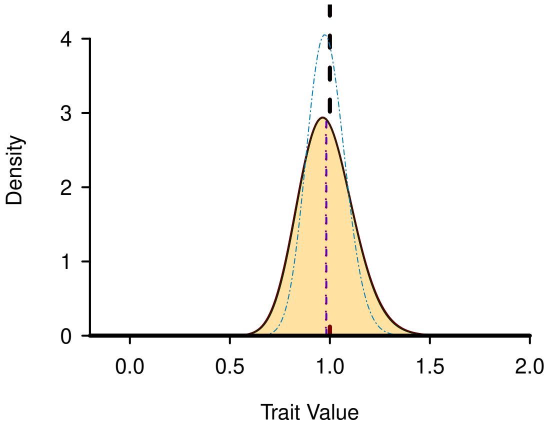



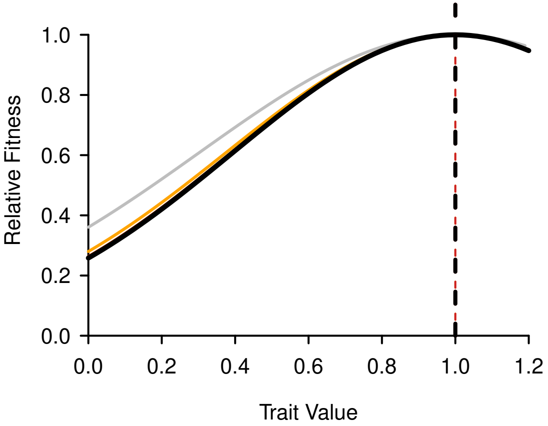



#### Results summary

**Mean:** 0.9823

**Median:** 0.98

**Optimum of** $W_R^1(x) = 1$

**Optimum of** $W_R^2(x) = 1$

**Optimum of** $W_R^3(x) = 1$

**Optimum of** $W_R(x) = 1$

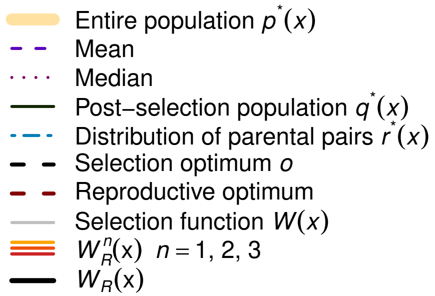

# MPV normal    Soft selection    $\zeta = 0.1$    $m = 0.7$    $o = 1$

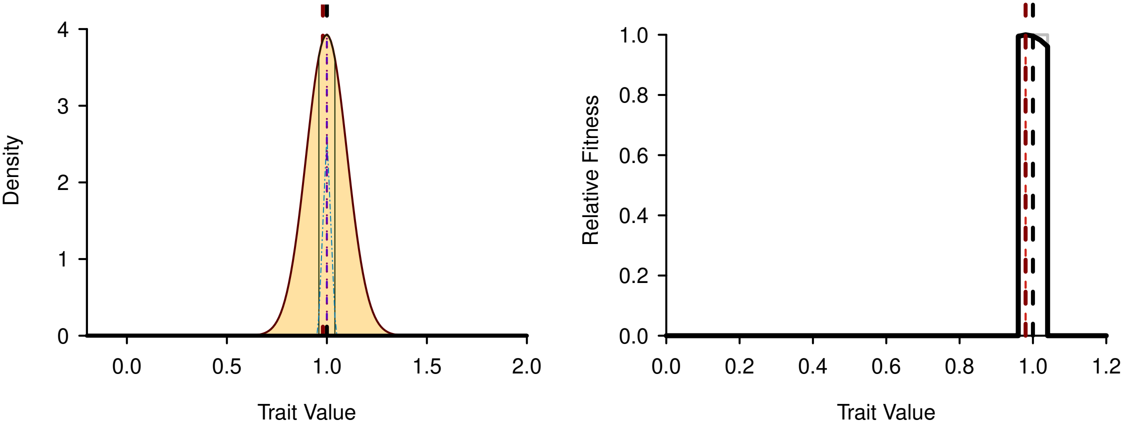


#### Results summary

**Mean:** 0.9999

**Median:** 1

**Optimum of** $W_R^1(x) = 0.98$

**Optimum of** $W_R^2(x) = 0.98$

**Optimum of** $W_R^3(x) = 0.98$

**Optimum of** $W_R(x) = 0.98$

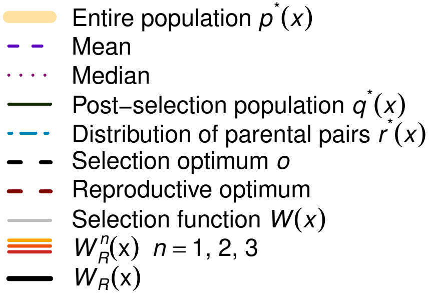

# GP–log   GFF selection   $\sigma_{log} = 0.1$   $\sigma_{sel} = 0.9$   $o = 1$

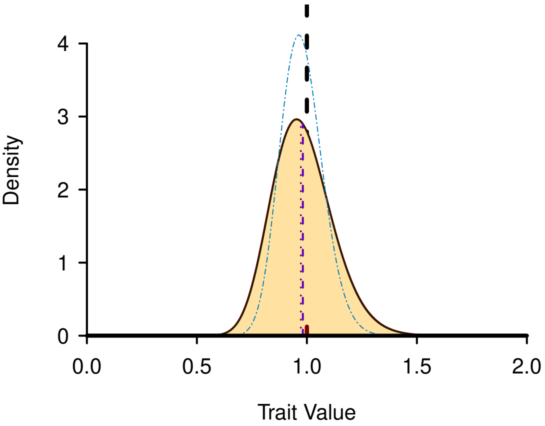



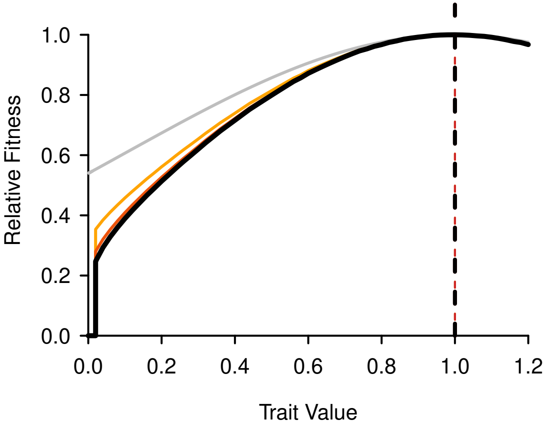



#### Results summary

**Mean:** 0.9815

**Median:** 0.9726

**Optimum of** $W_R^1(x) = 1$

**Optimum of** $W_R^2(x) = 1$

**Optimum of** $W_R^3(x) = 1$

**Optimum of** $W_R(x) = 1$

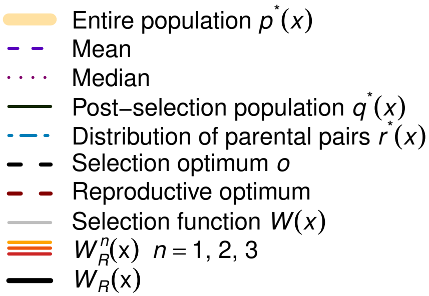

# GP–log   Soft selection   $\sigma_{\log} = 0.1$   $m = 0.9$   $o = 1$

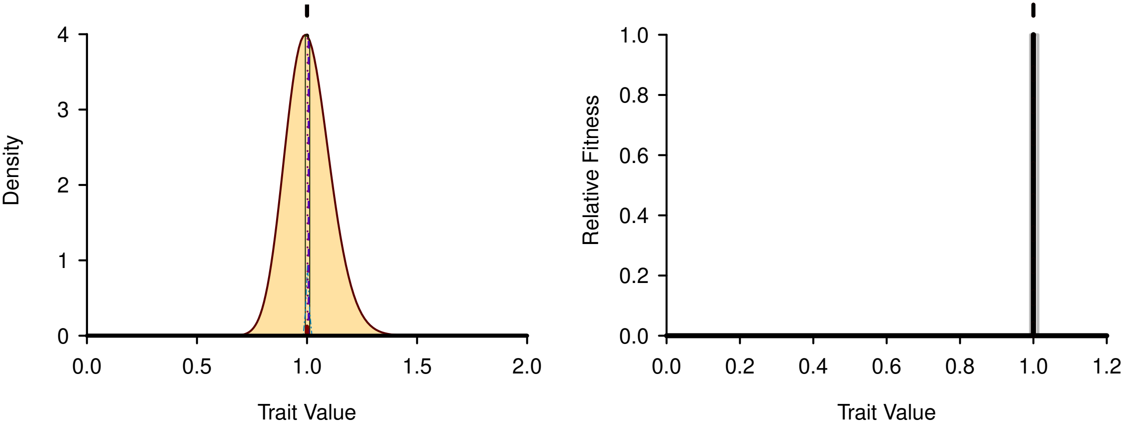


#### Results summary

**Mean:** 1.0073

**Median:** 1.0022

**Optimum of** $W_R^1(x) = 1$

**Optimum of** $W_R^2(x) = 1$

**Optimum of** $W_R^3(x) = 1$

**Optimum of** $W_R(x) = 1$

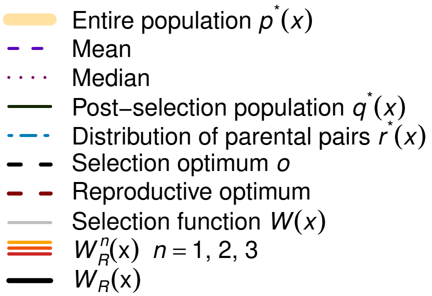

### MPV lognormal  GFF selection  $\zeta = 0.1$  $\sigma_{sel} = 0.9$  $o = 1$

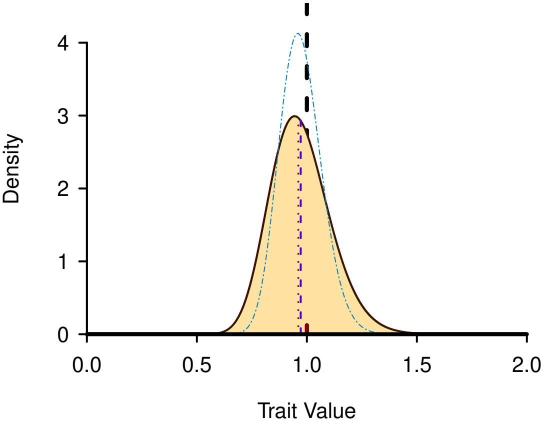


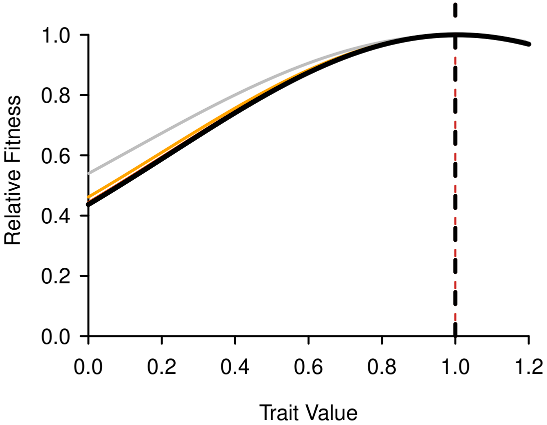


#### Results summary

**Mean:** 0.972

**Median:** 0.961

**Optimum of** $W_R^1(x) = 1$

**Optimum of** $W_R^2(x) = 1$

**Optimum of** $W_R^3(x) = 1$

**Optimum of** $W_R(x) = 1$

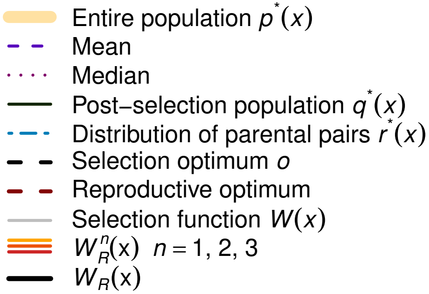

# MPV lognormal   Soft selection   $\zeta = 0.1$   $m = 0.9$   $o = 1$

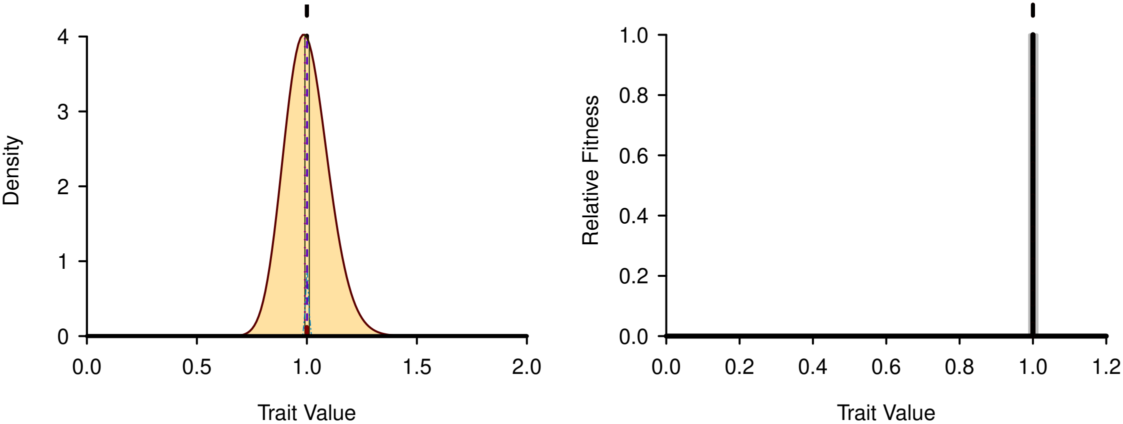


#### Results summary

**Mean:** 1.0009

**Median:** 0.991

**Optimum of** $W_R^1(x) = 1$

**Optimum of** $W_R^2(x) = 1$

**Optimum of** $W_R^3(x) = 1$

**Optimum of** $W_R(x) = 1$

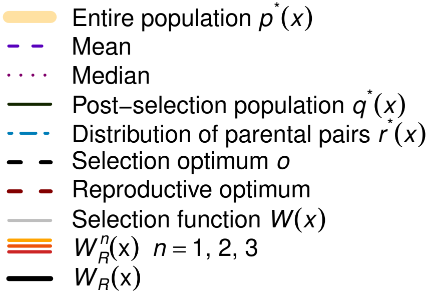

### MPV normal  GFF selection  $\zeta = 0.1$  $\sigma_{sel} = 0.9$  $o = 1$

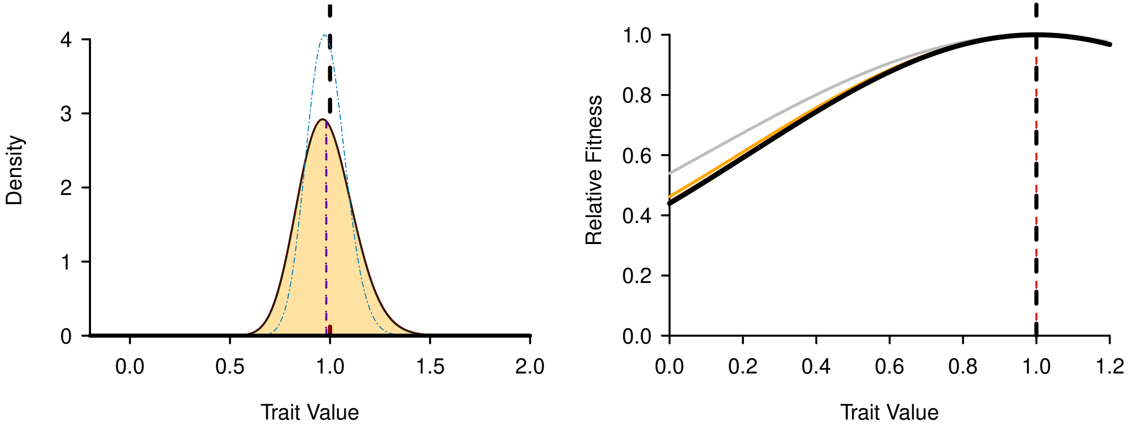



#### Results summary

**Mean:** 0.9815

**Median:** 0.98

**Optimum of** $W_R^1(x) = 1$

**Optimum of** $W_R^2(x) = 1$

**Optimum of** $W_R^3(x) = 1$

**Optimum of** $W_R(x) = 1$

# MPV normal   Soft selection   $\zeta = 0.1$   $m = 0.9$   $o = 1$

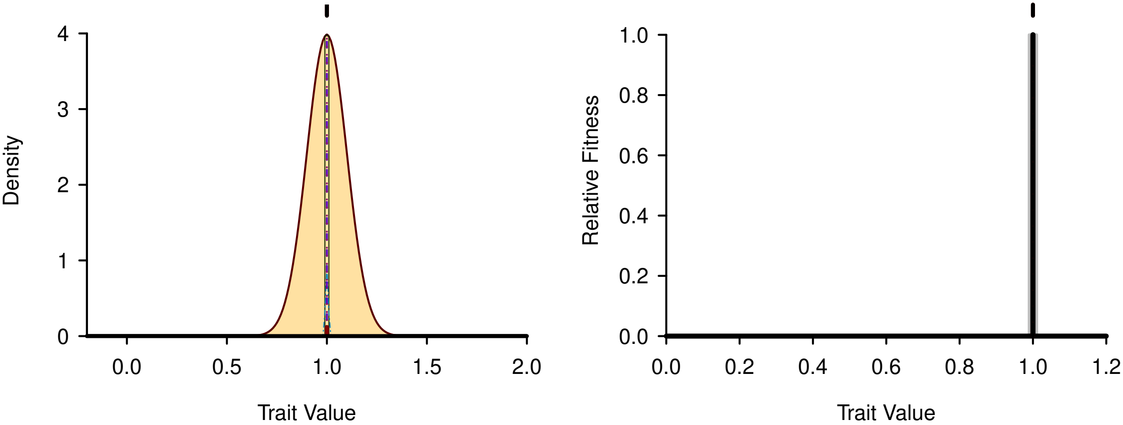


#### Results summary

**Mean:** 1

**Median:** 1

**Optimum of** $W_R^1(x) = 1$

**Optimum of** $W_R^2(x) = 1$

**Optimum of** $W_R^3(x) = 1$

**Optimum of** $W_R(x) = 1$

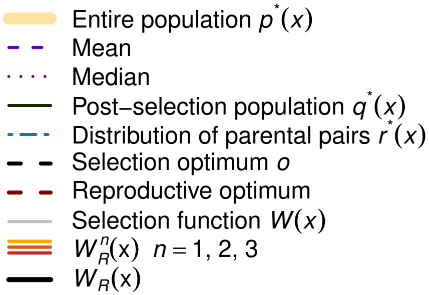

# GP   Soft selection   $\sigma = 0.2$   $m = 0.1$   $o = 1$

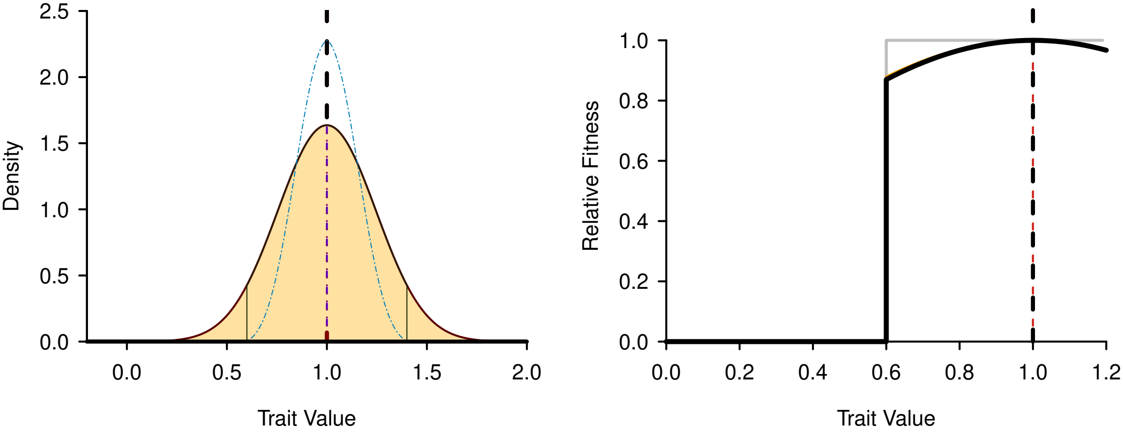



#### Results summary

**Mean:** 1

**Median:** 1

**Optimum of** $W_R^1(x) = 1$

**Optimum of** $W_R^2(x) = 1$

**Optimum of** $W_R^3(x) = 1$

**Optimum of** $W_R(x) = 1$

# GP–log   GFF selection   $\sigma_{\text{log}} = 0.3$   $\sigma_{\text{sel}} = 0.1$   $o = 1$

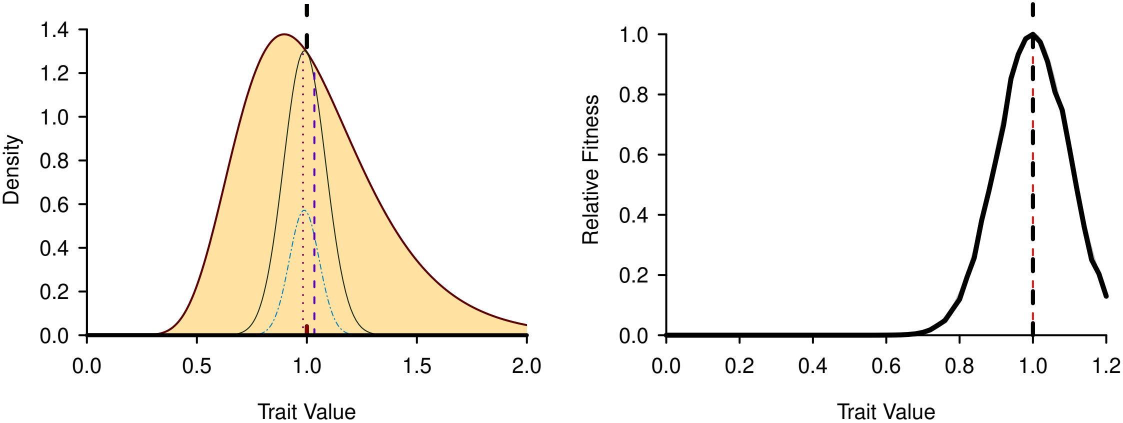


#### Results summary

**Mean:** 1.0341

**Median:** 0.9824

**Optimum of** $W_R^1(x) = 1$

**Optimum of** $W_R^2(x) = 1$

**Optimum of** $W_R^3(x) = 1$

**Optimum of** $W_R(x) = 1$

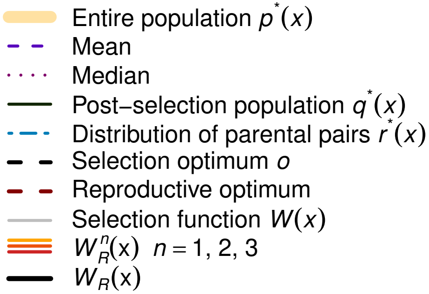

### GP–log  Soft selection  $\sigma_{\log} = 0.3$  $m = 0.1$  $o = 1$

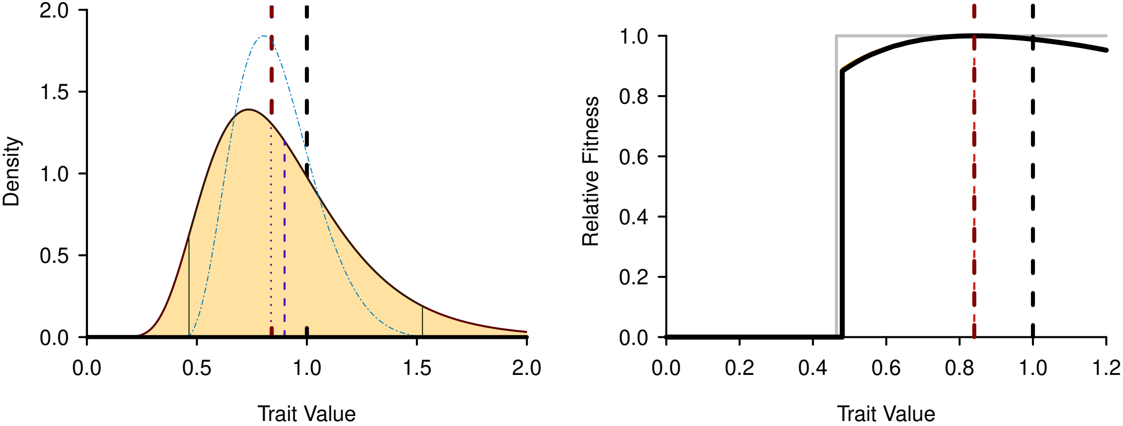


#### Results summary

**Mean:** 0.8985

**Median:** 0.8371

**Optimum of** $W_R^1(x) = 0.84$

**Optimum of** $W_R^2(x) = 0.84$

**Optimum of** $W_R^3(x) = 0.84$

**Optimum of** $W_R(x) = 0.84$

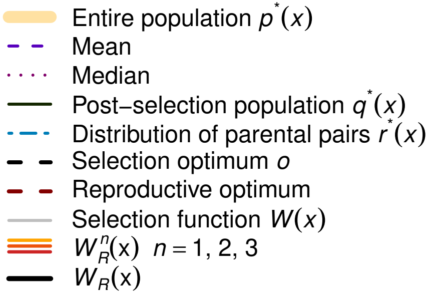

# MPV lognormal   GFF selection   $\zeta = 0.3$   $\sigma_{sel} = 0.1$   $o = 1$

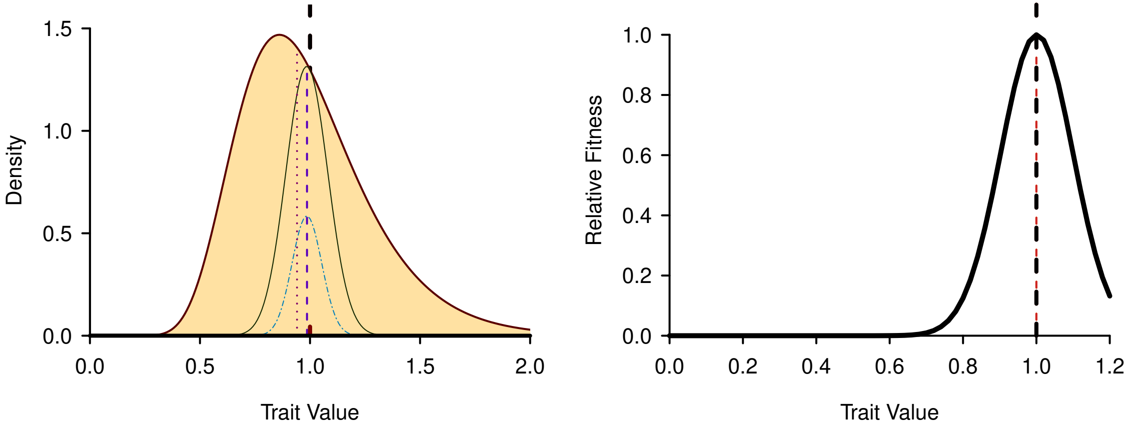


#### Results summary

**Mean:** 0.9863

**Median:** 0.941

**Optimum of** $W_R^1(x) = 1$

**Optimum of** $W_R^2(x) = 1$

**Optimum of** $W_R^3(x) = 1$

**Optimum of** $W_R(x) = 1$

### MPV lognormal Soft selection $\zeta = 0.3$ $m = 0.1$ $o = 1$

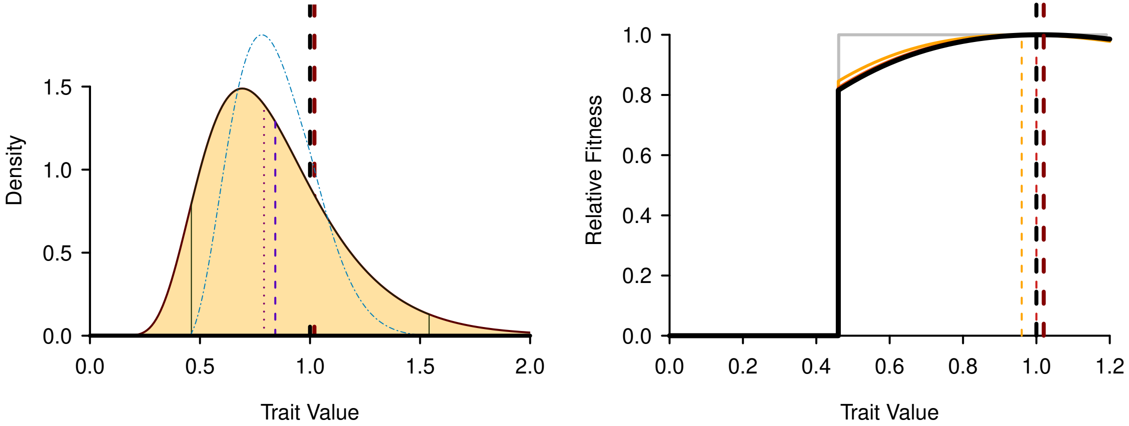



#### Results summary

**Mean:** 0.8421

**Median:** 0.791

**Optimum of** $W_R^1(x) = 0.96$

**Optimum of** $W_R^2(x) = 1$

**Optimum of** $W_R^3(x) = 1$

**Optimum of** $W_R(x) = 1.02$

### MPV normal  GFF selection  $\zeta = 0.3$  $\sigma_{sel} = 0.1$  $o = 1$

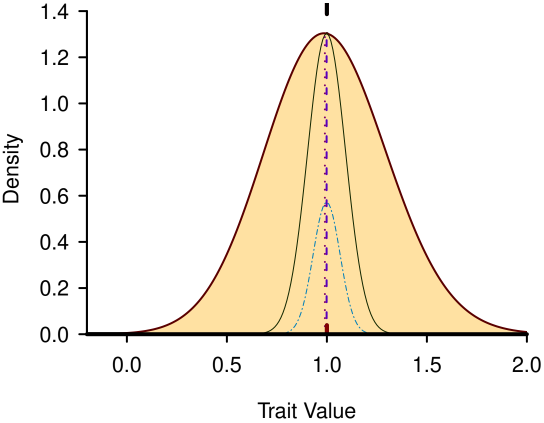


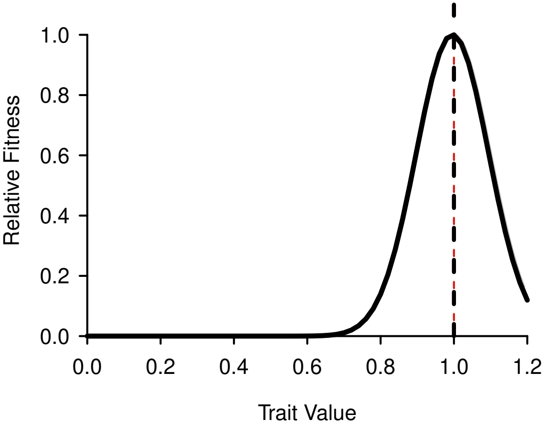


#### Results summary

**Mean:** 0.9987

**Median:** 0.99

**Optimum of** $W_R^1(x) = 1$

**Optimum of** $W_R^2(x) = 1$

**Optimum of** $W_R^3(x) = 1$

**Optimum of** $W_R(x) = 1$

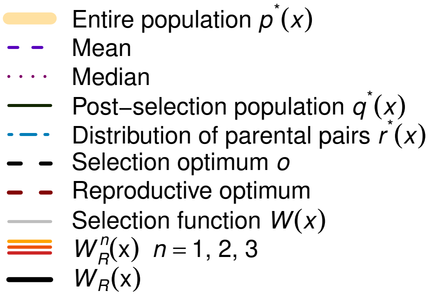

# MPV normal   Soft selection   $\zeta = 0.3$   $m = 0.1$   $o = 1$

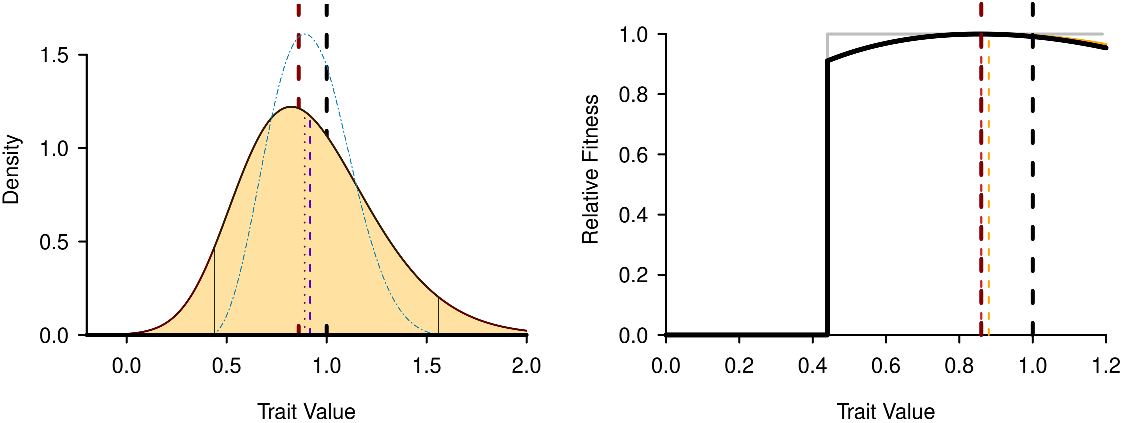


#### Results summary

**Mean:** 0.9178

**Median:** 0.89

**Optimum of** $W_R^1(x) = 0.88$

**Optimum of** $W_R^2(x) = 0.86$

**Optimum of** $W_R^3(x) = 0.86$

**Optimum of** $W_R(x) = 0.86$

- Entire population $p^*(x)$
- Mean
- Median
- Post–selection population $q^*(x)$
- Distribution of parental pairs $r^*(x)$
- Selection optimum $o$
- Reproductive optimum
- Selection function $W(x)$
- $W_R^n(\mathrm{x})$  $n = 1, 2, 3$
- $W_R(\mathrm{x})$

### GP–log  GFF selection  $\sigma_{\text{log}} = 0.3$  $\sigma_{\text{sel}} = 0.3$  $o = 1$

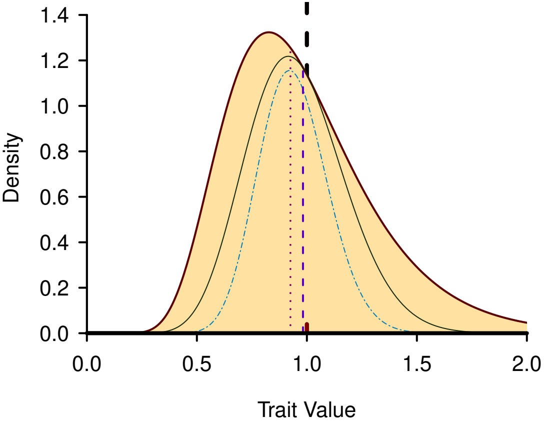


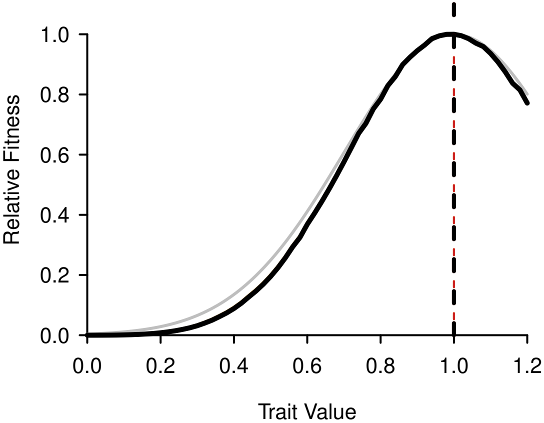


#### Results summary

**Mean:** 0.9823

**Median:** 0.9252

**Optimum of** $W_R^1(x) = 1$

**Optimum of** $W_R^2(x) = 1$

**Optimum of** $W_R^3(x) = 1$

**Optimum of** $W_R(x) = 1$

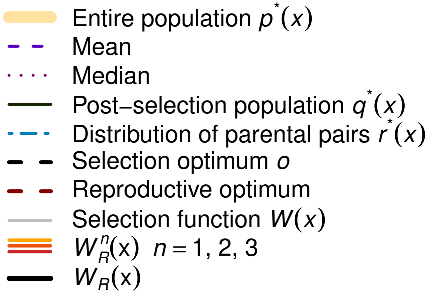

### GP–log  Soft selection  $\sigma_{\log} = 0.3$  $m = 0.3$  $o = 1$

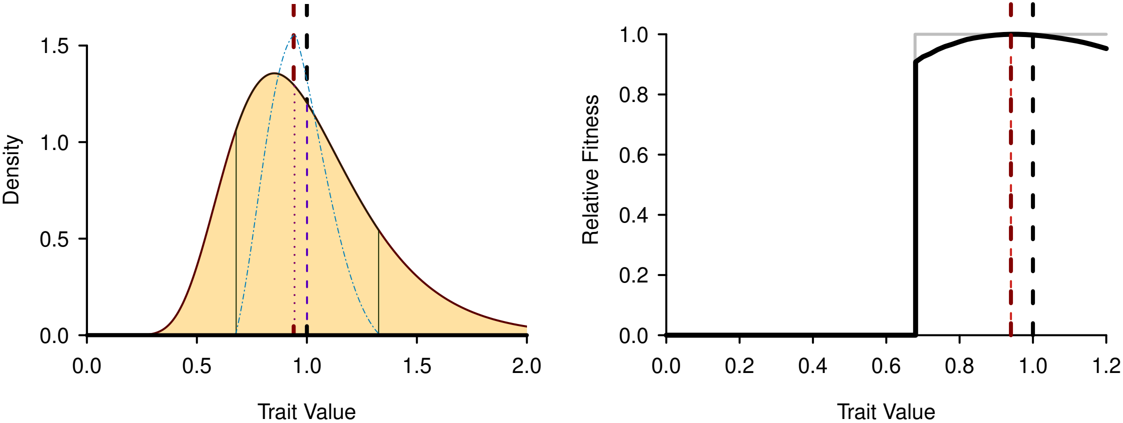


#### Results summary

**Mean:** 1.0006

**Median:** 0.9439

**Optimum of** $W_R^1(x) = 0.94$

**Optimum of** $W_R^2(x) = 0.94$

**Optimum of** $W_R^3(x) = 0.94$

**Optimum of** $W_R(x) = 0.94$

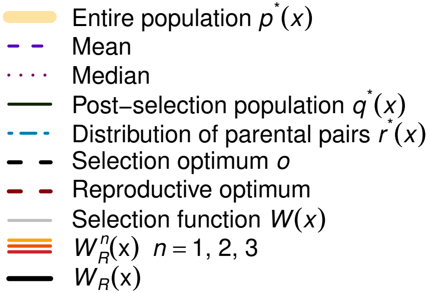

### MPV lognormal  GFF selection  $\zeta = 0.3$  $\sigma_{sel} = 0.3$  $o = 1$

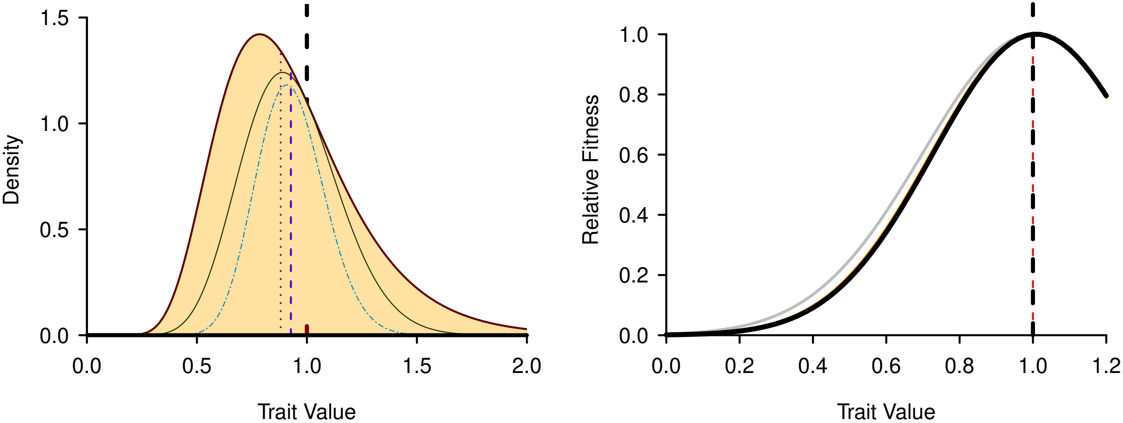


#### Results summary

**Mean:** 0.9273

**Median:** 0.881

**Optimum of** $W_R^1(x) = 1$

**Optimum of** $W_R^2(x) = 1$

**Optimum of** $W_R^3(x) = 1$

**Optimum of** $W_R(x) = 1$

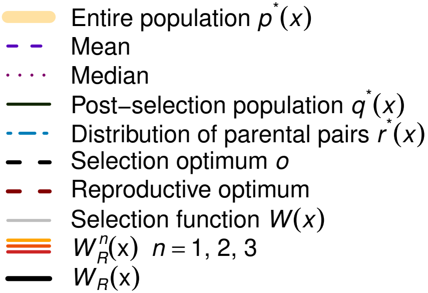

### MPV lognormal  Soft selection  $\zeta = 0.3$  $m = 0.3$  $o = 1$

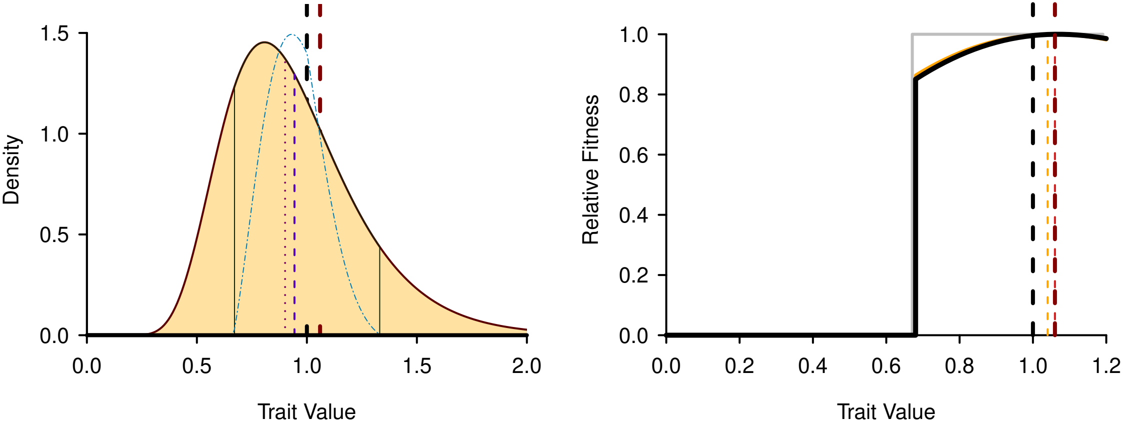


#### Results summary

**Mean:** 0.9436

**Median:** 0.901

**Optimum of** $W_R^1(x) = 1.04$

**Optimum of** $W_R^2(x) = 1.06$

**Optimum of** $W_R^3(x) = 1.06$

**Optimum of** $W_R(x) = 1.06$

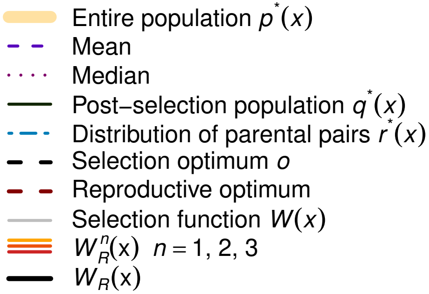

### MPV normal  GFF selection  $\zeta = 0.3$  $\sigma_{sel} = 0.3$  $o = 1$

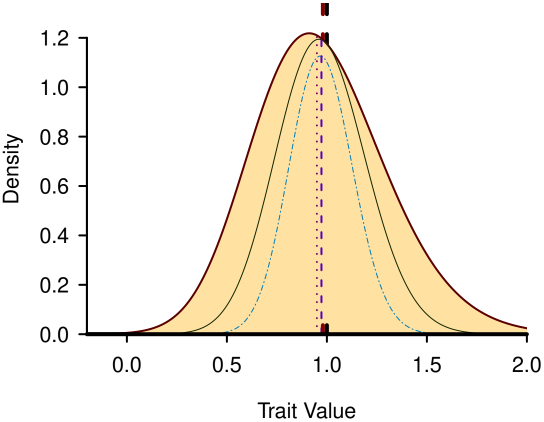


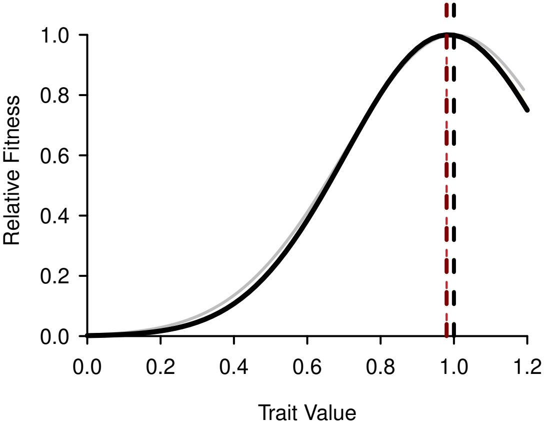


#### Results summary

**Mean:** 0.9729

**Median:** 0.95

**Optimum of** $W_R^1(x) = 0.98$

**Optimum of** $W_R^2(x) = 0.98$

**Optimum of** $W_R^3(x) = 0.98$

**Optimum of** $W_R(x) = 0.98$

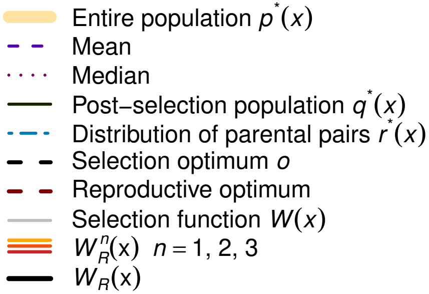

# MPV normal   Soft selection   $\zeta = 0.3$   $m = 0.3$   $o = 1$

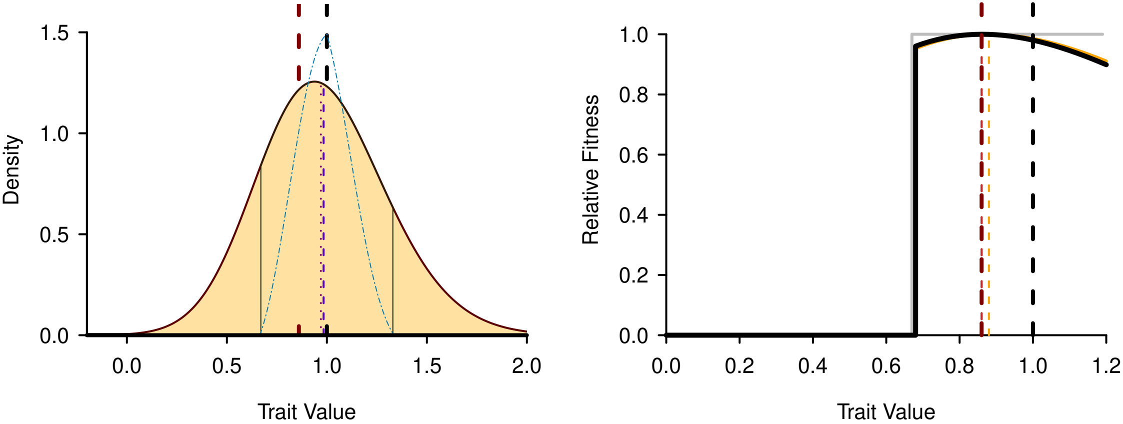


#### Results summary

**Mean:** 0.9836

**Median:** 0.97

**Optimum of** $W_R^1(x) = 0.88$

**Optimum of** $W_R^2(x) = 0.86$

**Optimum of** $W_R^3(x) = 0.86$

**Optimum of** $W_R(x) = 0.86$

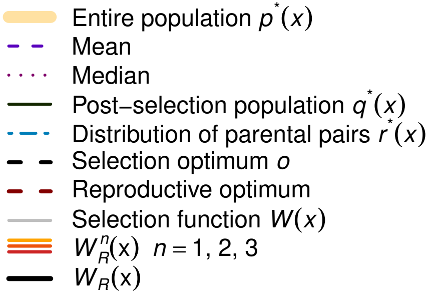

# GP–log   GFF selection   $\sigma_{\log} = 0.3$   $\sigma_{sel} = 0.5$   $o = 1$

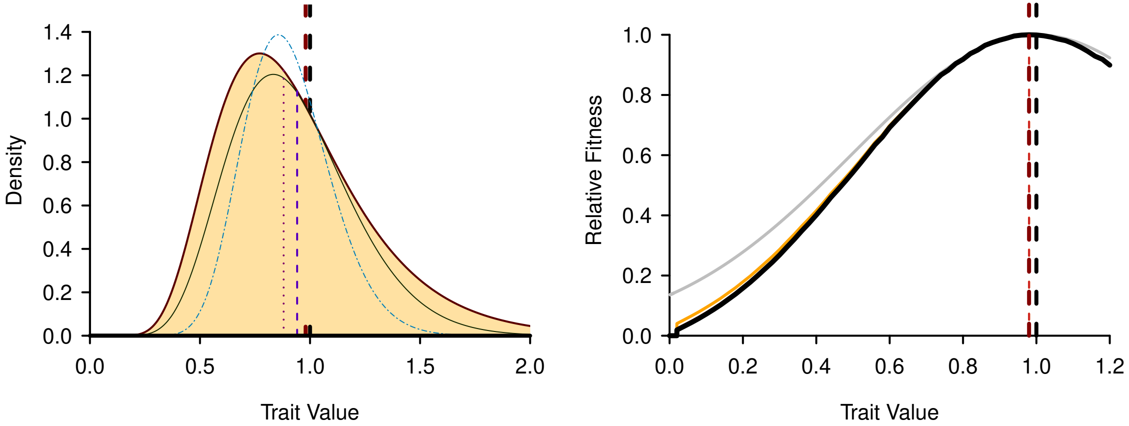


#### Results summary

**Mean:** 0.9414

**Median:** 0.8801

**Optimum of** $W_R^1(x) = 0.98$

**Optimum of** $W_R^2(x) = 0.98$

**Optimum of** $W_R^3(x) = 0.98$

**Optimum of** $W_R(x) = 0.98$

### GP–log  Soft selection  $\sigma_{\log} = 0.3$  $m = 0.5$  $o = 1$

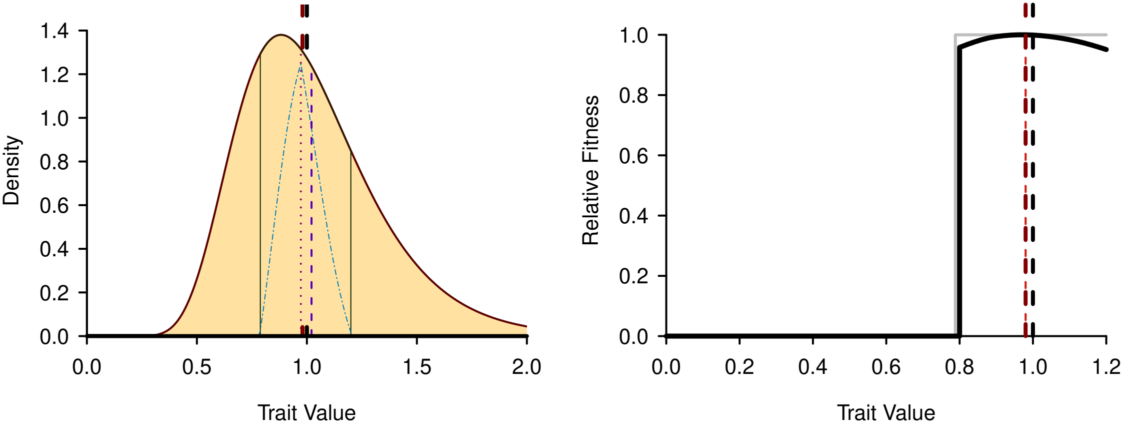


#### Results summary

**Mean:** 1.0211

**Median:** 0.9726

**Optimum of** $W_R^1(x) = 0.98$

**Optimum of** $W_R^2(x) = 0.98$

**Optimum of** $W_R^3(x) = 0.98$

**Optimum of** $W_R(x) = 0.98$

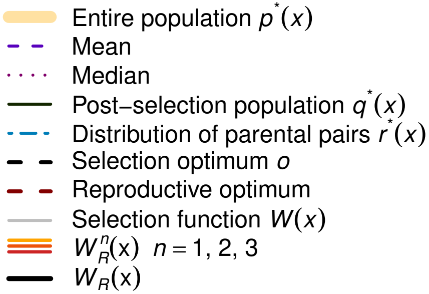

### MPV lognormal GFF selection $\zeta = 0.3$ $\sigma_{sel} = 0.5$ $o = 1$

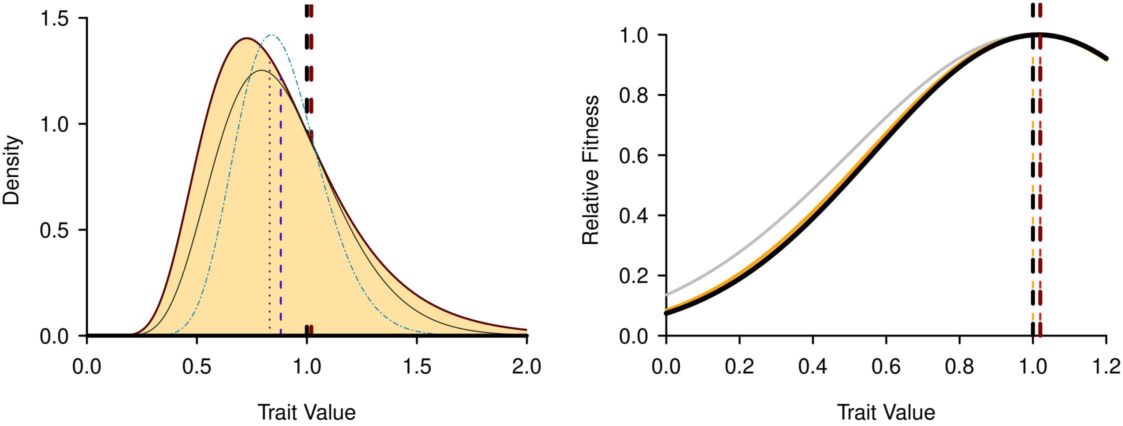


#### Results summary

**Mean:** 0.8814

**Median:** 0.831

**Optimum of** $W_R^1(x) = 1$

**Optimum of** $W_R^2(x) = 1.02$

**Optimum of** $W_R^3(x) = 1.02$

**Optimum of** $W_R(x) = 1.02$

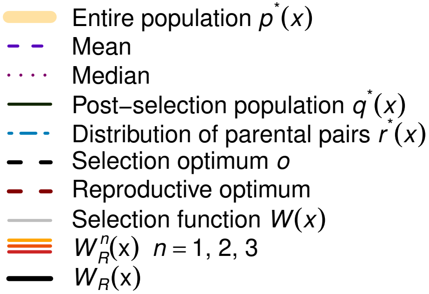

# MPV lognormal   Soft selection   $\zeta = 0.3$   $m = 0.5$   $o = 1$

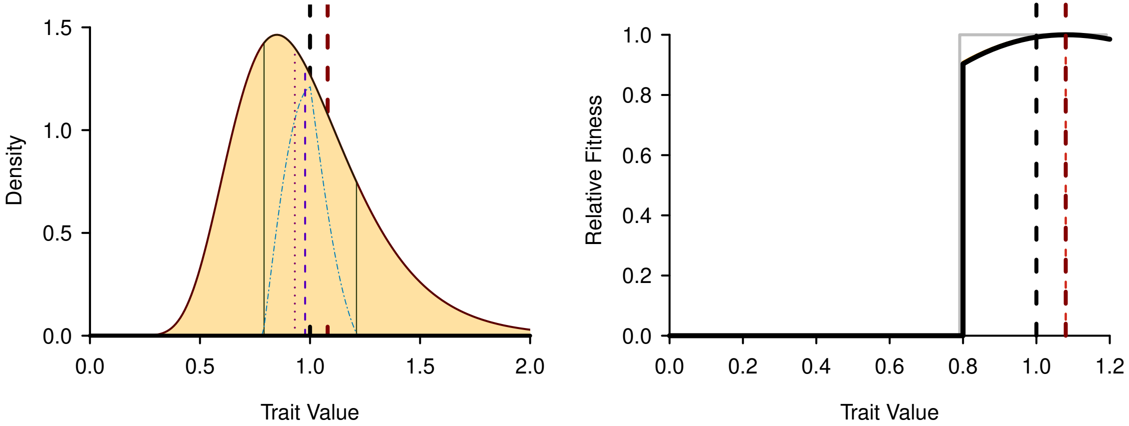


#### Results summary

**Mean:** 0.9777

**Median:** 0.931

**Optimum of** $W_R^1(x) = 1.08$

**Optimum of** $W_R^2(x) = 1.08$

**Optimum of** $W_R^3(x) = 1.08$

**Optimum of** $W_R(x) = 1.08$

# MPV normal   GFF selection   $\zeta = 0.3$   $\sigma_{sel} = 0.5$   $o = 1$

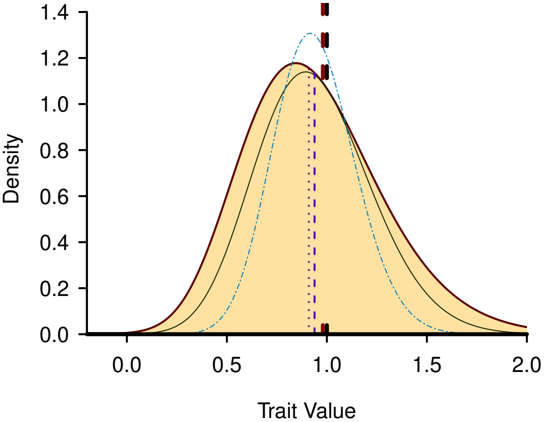


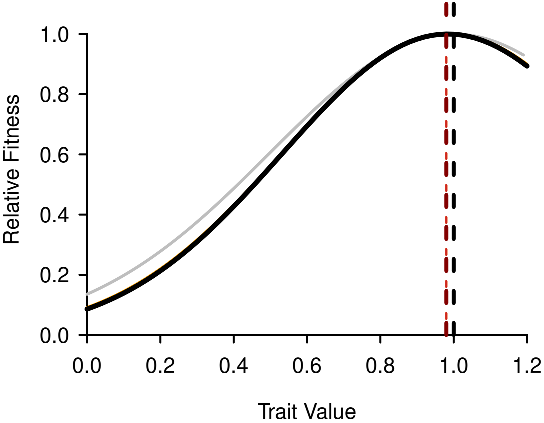


#### Results summary

**Mean:** 0.9384

**Median:** 0.91

**Optimum of** $W_R^1(x) = 0.98$

**Optimum of** $W_R^2(x) = 0.98$

**Optimum of** $W_R^3(x) = 0.98$

**Optimum of** $W_R(x) = 0.98$

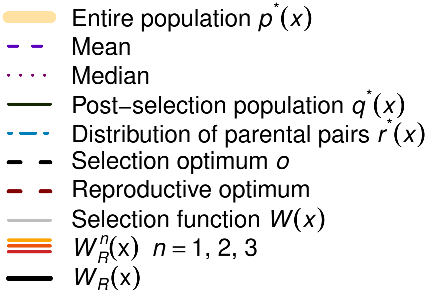

### MPV normal  Soft selection  $\zeta = 0.3$  $m = 0.5$  $o = 1$

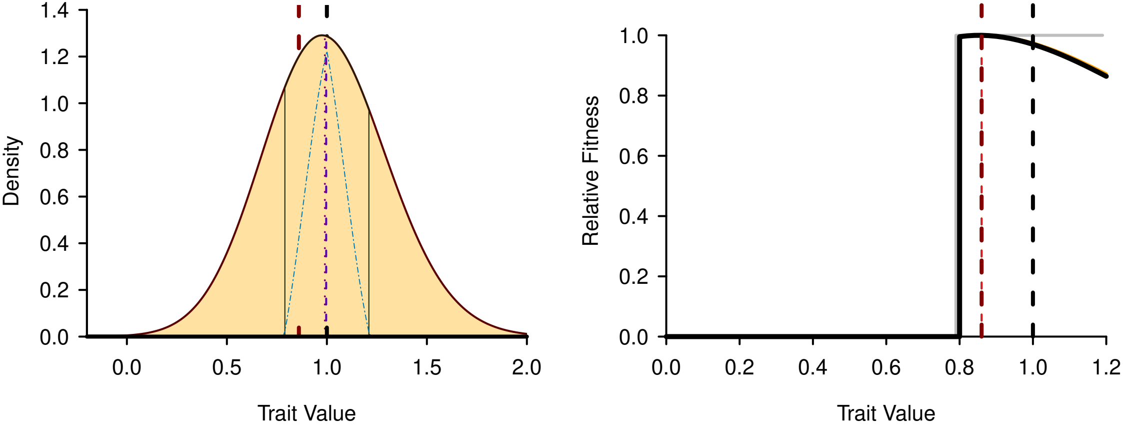



#### Results summary

**Mean:** 0.9966

**Median:** 0.99

**Optimum of** $W_R^1(x) = 0.86$

**Optimum of** $W_R^2(x) = 0.86$

**Optimum of** $W_R^3(x) = 0.86$

**Optimum of** $W_R(x) = 0.86$

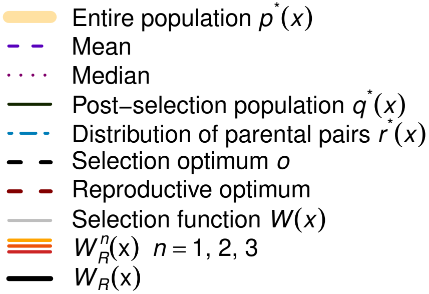

# GP–log   GFF selection   $\sigma_{\text{log}} = 0.3$   $\sigma_{\text{sel}} = 0.7$   $o = 1$

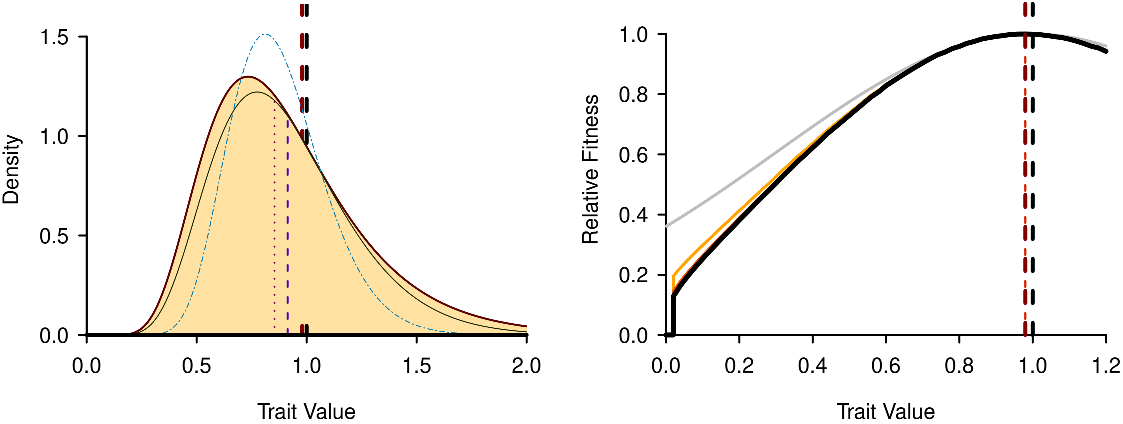



#### Results summary

**Mean:** 0.9136

**Median:** 0.8541

**Optimum of** $W_R^1(x) = 0.98$

**Optimum of** $W_R^2(x) = 0.98$

**Optimum of** $W_R^3(x) = 0.98$

**Optimum of** $W_R(x) = 0.98$

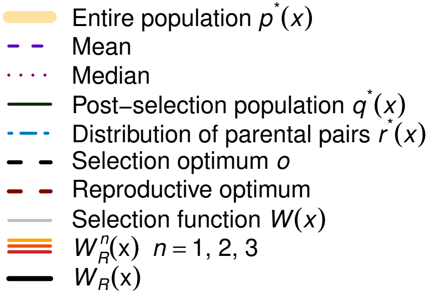

# GP–log   Soft selection   $\sigma_{\log} = 0.3$   $m = 0.7$   $o = 1$

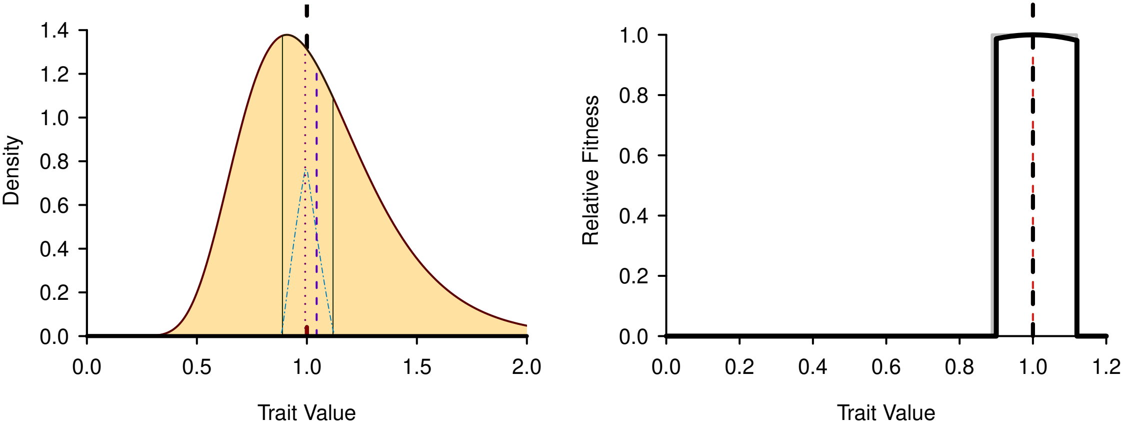



#### Results summary

**Mean:** 1.0444

**Median:** 0.9923

**Optimum of** $W_R^1(x) = 1$

**Optimum of** $W_R^2(x) = 1$

**Optimum of** $W_R^3(x) = 1$

**Optimum of** $W_R(x) = 1$

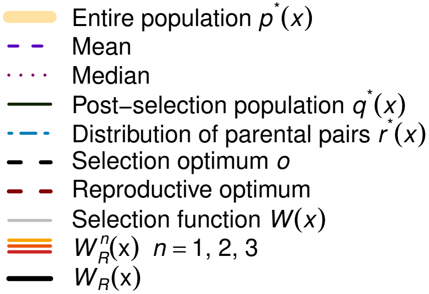

### MPV lognormal  GFF selection  $\zeta = 0.3$  $\sigma_{sel} = 0.7$  $o = 1$

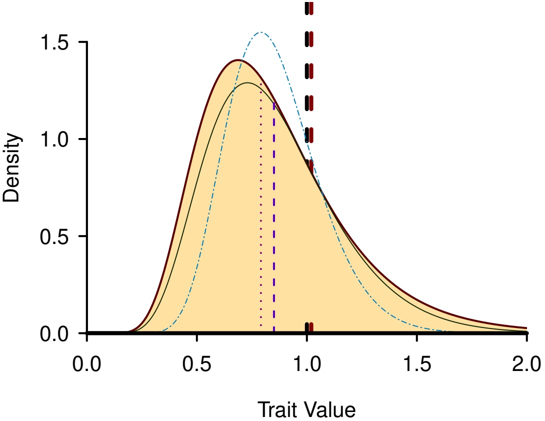


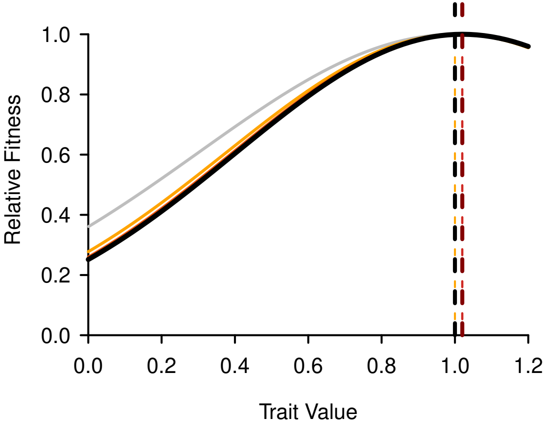


#### Results summary

**Mean:** 0.8505

**Median:** 0.791

**Optimum of** $W_R^1(x) = 1$

**Optimum of** $W_R^2(x) = 1.02$

**Optimum of** $W_R^3(x) = 1.02$

**Optimum of** $W_R(x) = 1.02$

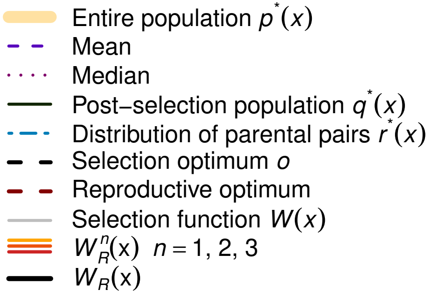

### MPV lognormal Soft selection $\zeta = 0.3$ $m = 0.7$ $o = 1$

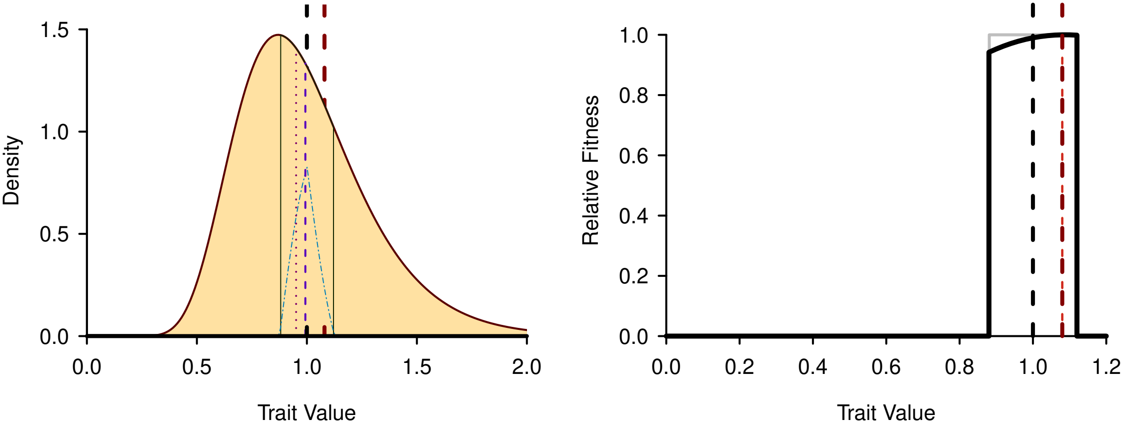


#### Results summary

**Mean:** 0.9932

**Median:** 0.951

**Optimum of** $W_R^1(x) = 1.08$

**Optimum of** $W_R^2(x) = 1.08$

**Optimum of** $W_R^3(x) = 1.08$

**Optimum of** $W_R(x) = 1.08$

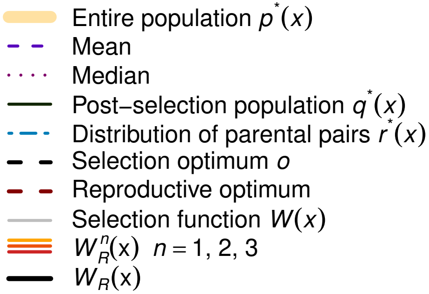

### MPV normal  GFF selection  $\zeta = 0.3$  $\sigma_{sel} = 0.7$  $o = 1$

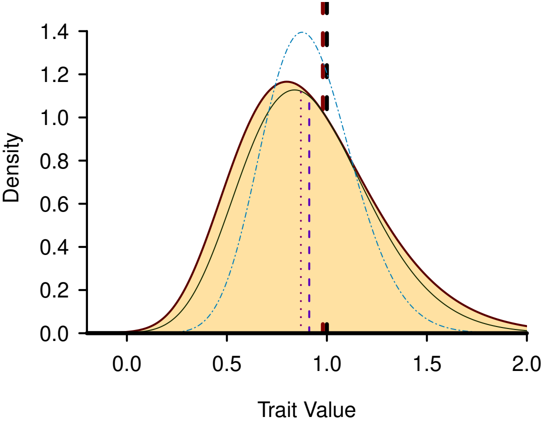


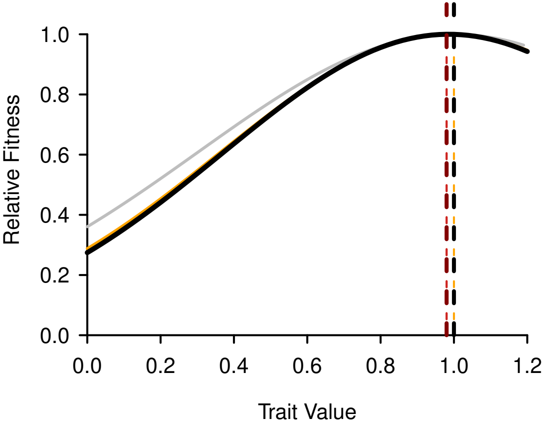


#### Results summary

**Mean:** 0.9118

**Median:** 0.87

**Optimum of** $W_R^1(x) = 1$

**Optimum of** $W_R^2(x) = 0.98$

**Optimum of** $W_R^3(x) = 0.98$

**Optimum of** $W_R(x) = 0.98$

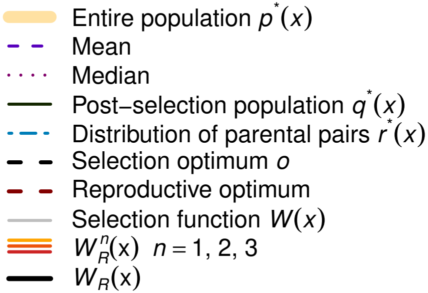

# MPV normal    Soft selection    $\zeta = 0.3$    $m = 0.7$    $o = 1$

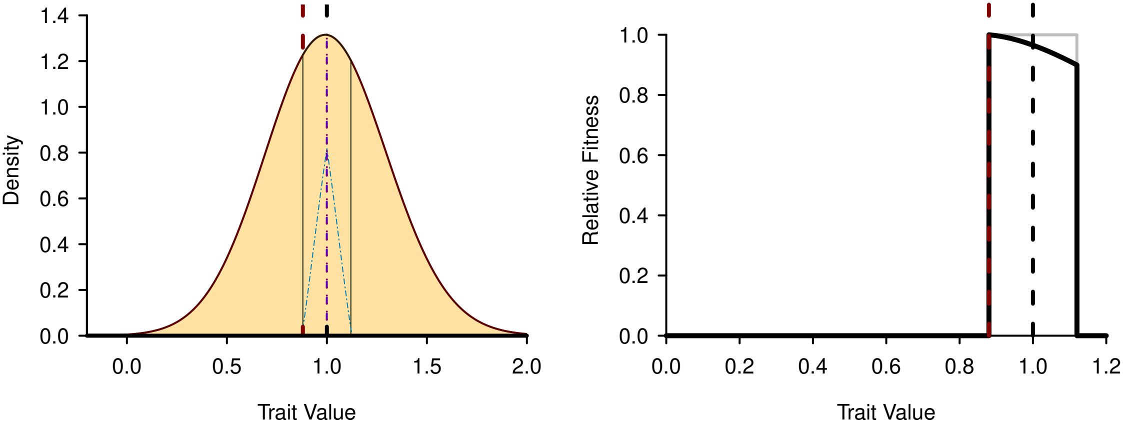



#### Results summary

**Mean:** 0.9996

**Median:** 1

**Optimum of** $W_R^1(x) = 0.88$

**Optimum of** $W_R^2(x) = 0.88$

**Optimum of** $W_R^3(x) = 0.88$

**Optimum of** $W_R(x) = 0.88$

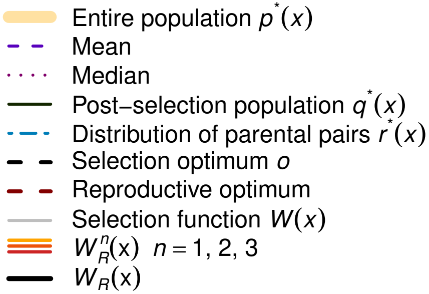

# GP–log   GFF selection   $\sigma_{\text{log}} = 0.3$   $\sigma_{\text{sel}} = 0.9$   $o = 1$

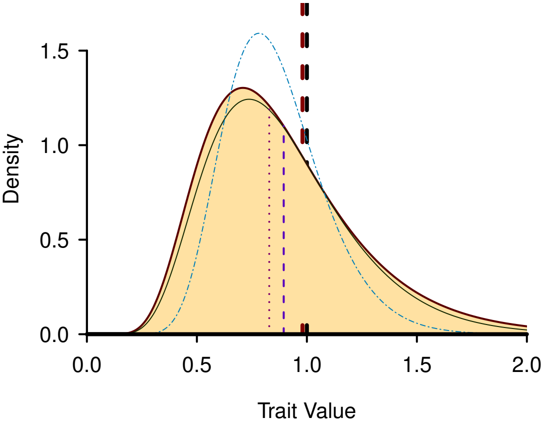


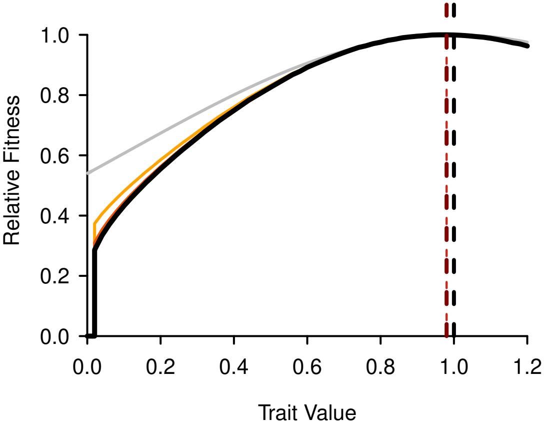


#### Results summary

**Mean:** 0.8946

**Median:** 0.8288

**Optimum of** $W_R^1(x) = 0.98$

**Optimum of** $W_R^2(x) = 0.98$

**Optimum of** $W_R^3(x) = 0.98$

**Optimum of** $W_R(x) = 0.98$

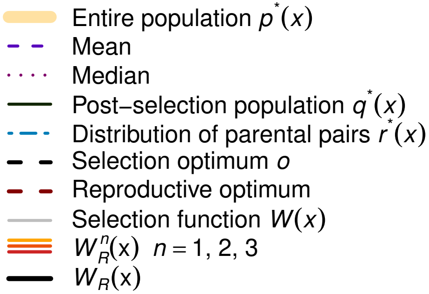

# GP–log    Soft selection    $\sigma_{\log} = 0.3$    $m = 0.9$    $o = 1$

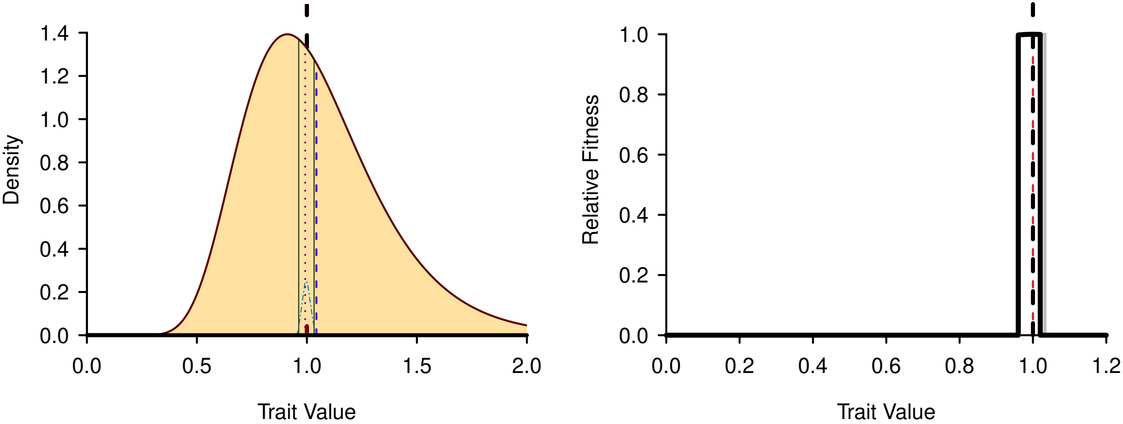



#### Results summary

**Mean:** 1.0433

**Median:** 0.9923

**Optimum of** $W_R^1(x) = 1$

**Optimum of** $W_R^2(x) = 1$

**Optimum of** $W_R^3(x) = 1$

**Optimum of** $W_R(x) = 1$

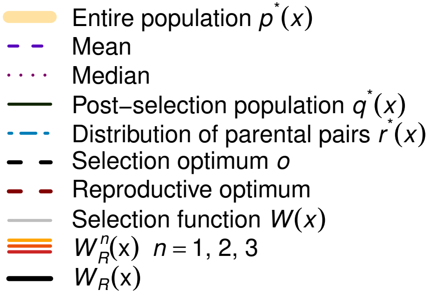

# MPV lognormal   GFF selection   $\zeta = 0.3$   $\sigma_{sel} = 0.9$   $o = 1$

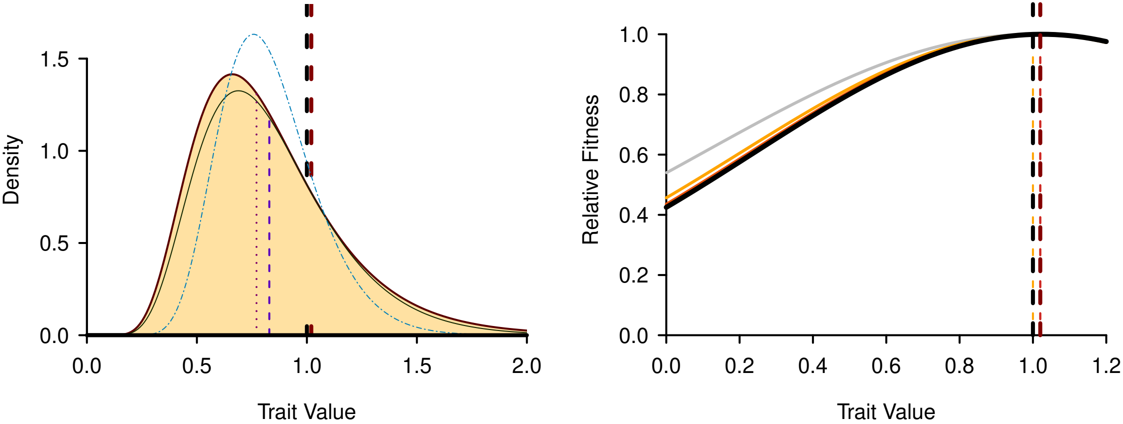


#### Results summary

**Mean:** 0.8292

**Median:** 0.771

**Optimum of** $W_R^1(x) = 1$

**Optimum of** $W_R^2(x) = 1.02$

**Optimum of** $W_R^3(x) = 1.02$

**Optimum of** $W_R(x) = 1.02$

- Entire population $p^*(x)$
- Mean
- Median
- Post–selection population $q^*(x)$
- Distribution of parental pairs $r^*(x)$
- Selection optimum $o$
- Reproductive optimum
- Selection function $W(x)$
- $W_R^n(x)$  $n = 1, 2, 3$
- $W_R(x)$

# MPV lognormal   Soft selection   $\zeta = 0.3$   $m = 0.9$   $o = 1$

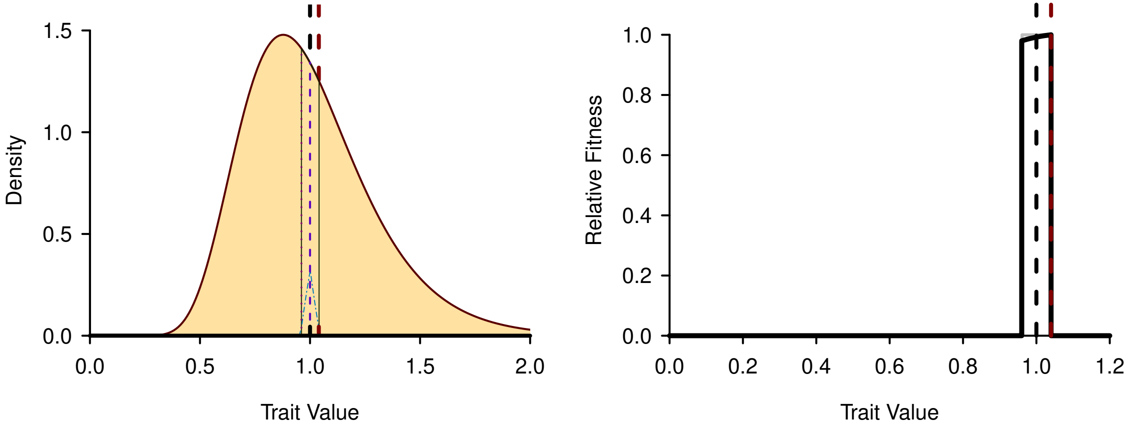


#### Results summary

**Mean:** 1

**Median:** 0.961

**Optimum of** $W_R^1(x) = 1.04$

**Optimum of** $W_R^2(x) = 1.04$

**Optimum of** $W_R^3(x) = 1.04$

**Optimum of** $W_R(x) = 1.04$

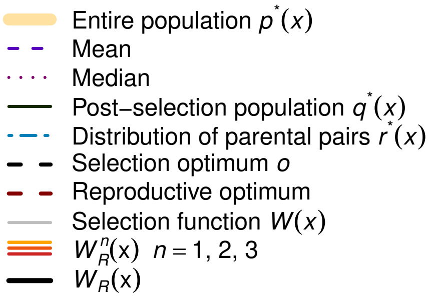

# MPV normal   GFF selection   $\zeta = 0.3$   $\sigma_{sel} = 0.9$   $o = 1$

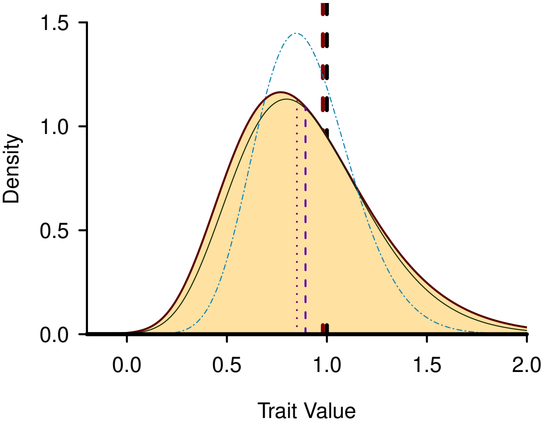


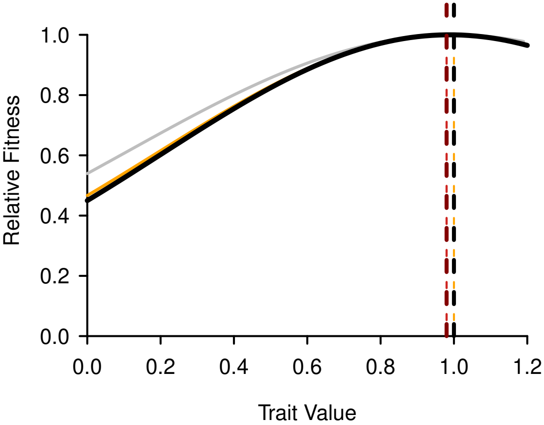


#### Results summary

**Mean:** 0.893

**Median:** 0.85

**Optimum of** $W_R^1(x) = 1$

**Optimum of** $W_R^2(x) = 0.98$

**Optimum of** $W_R^3(x) = 0.98$

**Optimum of** $W_R(x) = 0.98$

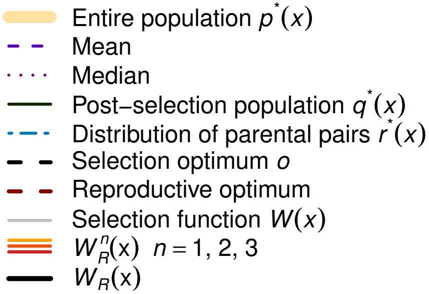

### MPV normal  Soft selection  $\zeta = 0.3$  $m = 0.9$  $o = 1$

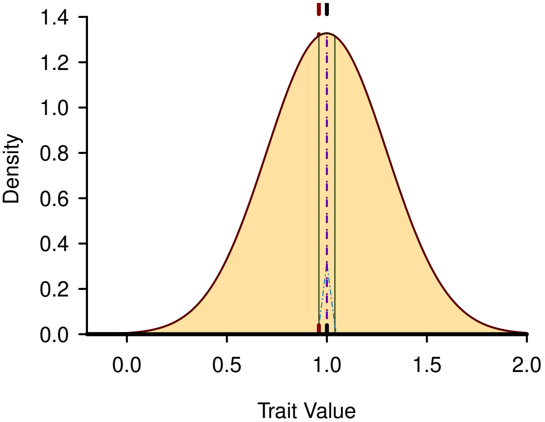


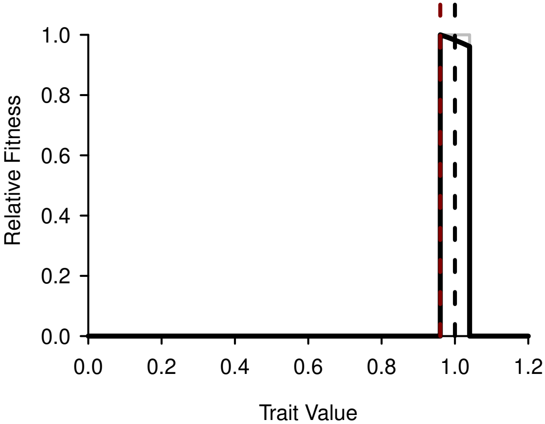


#### Results summary

**Mean:** 1

**Median:** 1

**Optimum of** $W_R^1(x) = 0.96$

**Optimum of** $W_R^2(x) = 0.96$

**Optimum of** $W_R^3(x) = 0.96$

**Optimum of** $W_R(x) = 0.96$

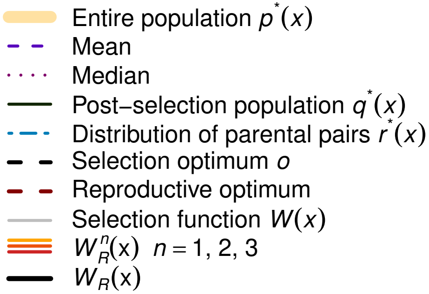

# GP–log   GFF selection   $\sigma_{\text{log}} = 0.5$   $\sigma_{\text{sel}} = 0.1$   $o = 1$

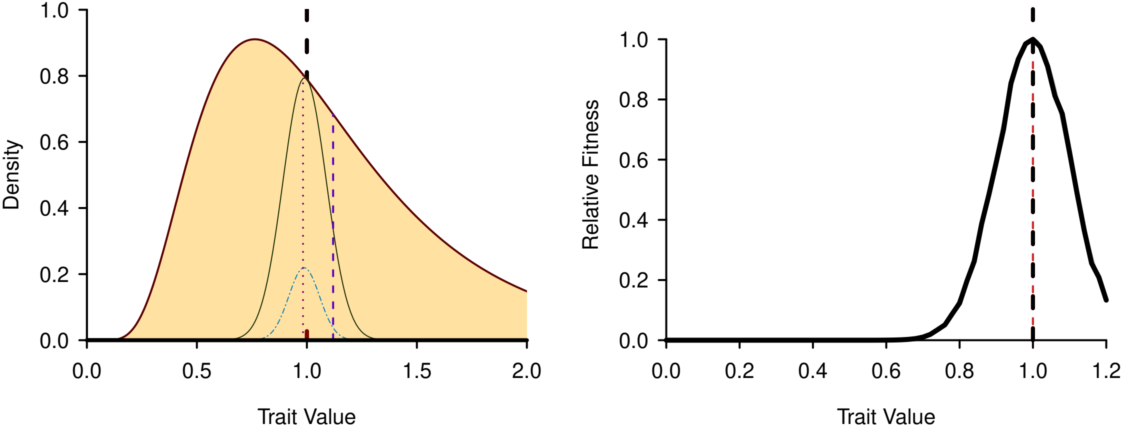



#### Results summary

**Mean:** 1.1193

**Median:** 0.9824

**Optimum of** $W_R^1(x) = 1$

**Optimum of** $W_R^2(x) = 1$

**Optimum of** $W_R^3(x) = 1$

**Optimum of** $W_R(x) = 1$

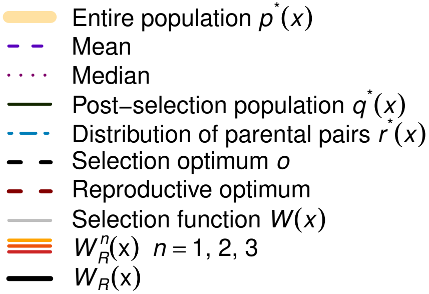

### GP−log  Soft selection  $\sigma_{\log} = 0.5$  $m = 0.1$  $o = 1$

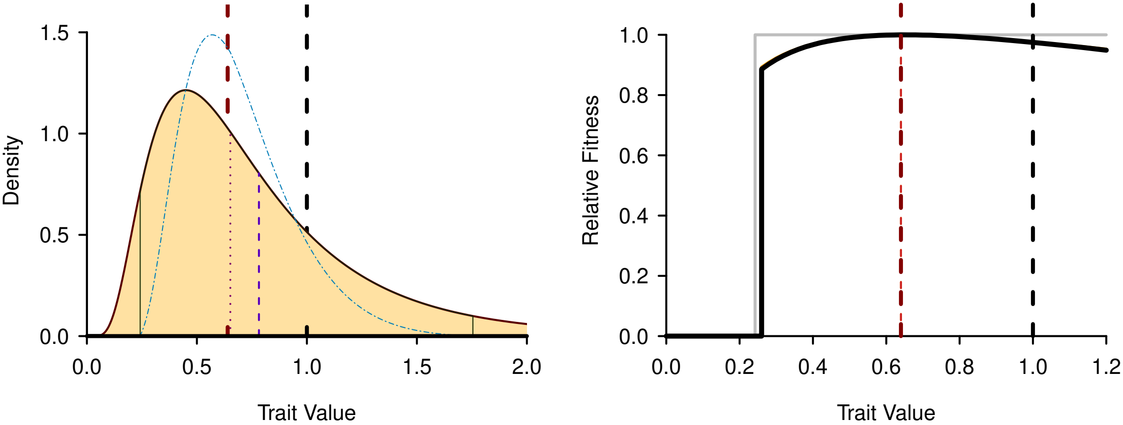



#### Results summary

**Mean:** 0.7821

**Median:** 0.652

**Optimum of** $W_R^1(x) = 0.64$

**Optimum of** $W_R^2(x) = 0.64$

**Optimum of** $W_R^3(x) = 0.64$

**Optimum of** $W_R(x) = 0.64$

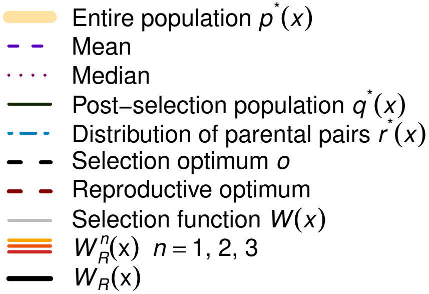

### MPV lognormal  GFF selection  $\zeta = 0.5$  $\sigma_{sel} = 0.1$  $o = 1$

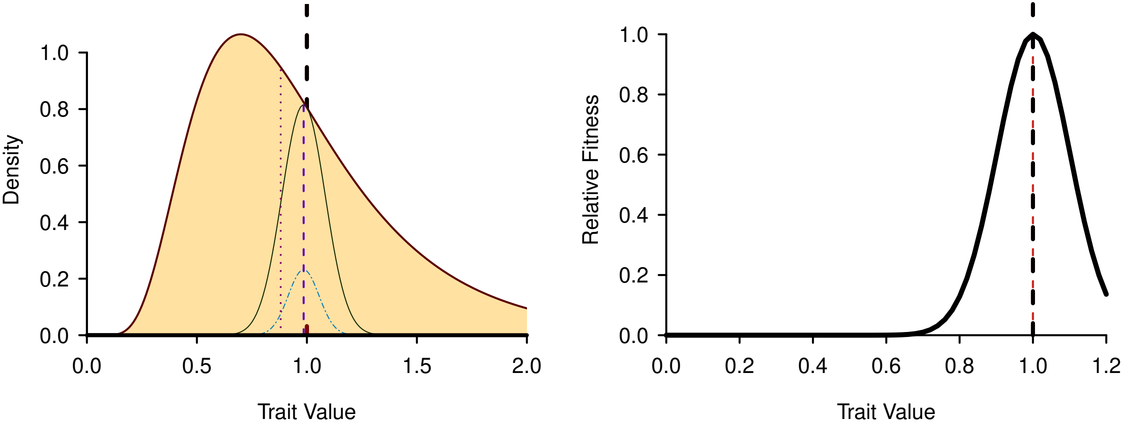


#### Results summary

**Mean:** 0.9853

**Median:** 0.881

**Optimum of** $W_R^1(x) = 1$

**Optimum of** $W_R^2(x) = 1$

**Optimum of** $W_R^3(x) = 1$

**Optimum of** $W_R(x) = 1$

- Entire population $p^*(x)$
- Mean
- Median
- Post−selection population $q^*(x)$
- Distribution of parental pairs $r^*(x)$
- Selection optimum $o$
- Reproductive optimum
- Selection function $W(x)$
- $W_R^n(x)$  $n = 1, 2, 3$
- $W_R(x)$

# MPV lognormal    Soft selection    $\zeta = 0.5$    $m = 0.1$    $o = 1$

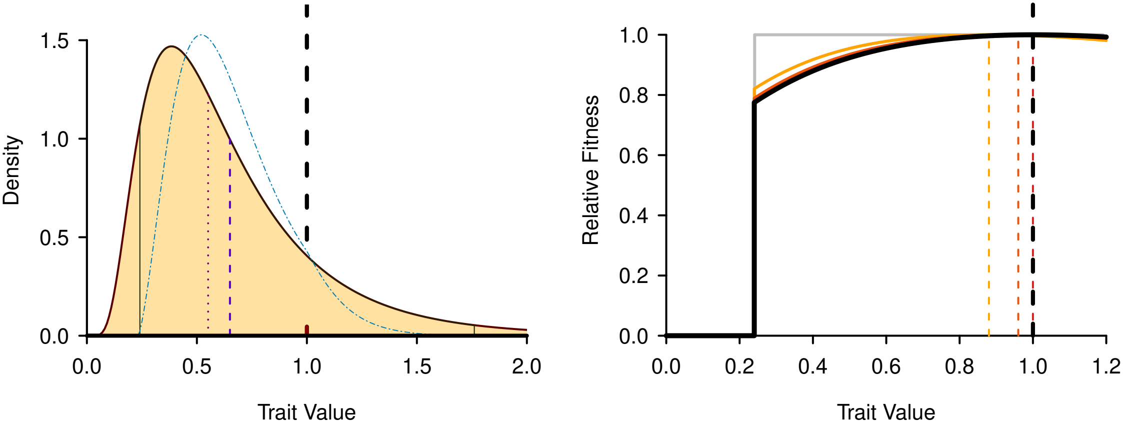



#### Results summary

**Mean:** 0.6503

**Median:** 0.551

**Optimum of** $W_R^1(x) = 0.88$

**Optimum of** $W_R^2(x) = 0.96$

**Optimum of** $W_R^3(x) = 0.98$

**Optimum of** $W_R(x) = 1$

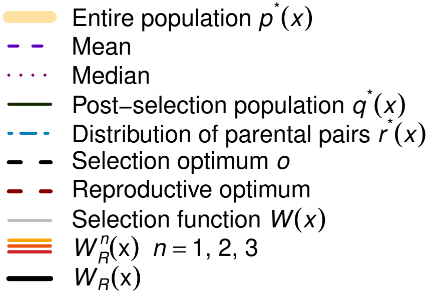

### MPV normal  GFF selection  $\zeta = 0.5$  $\sigma_{sel} = 0.1$  $o = 1$

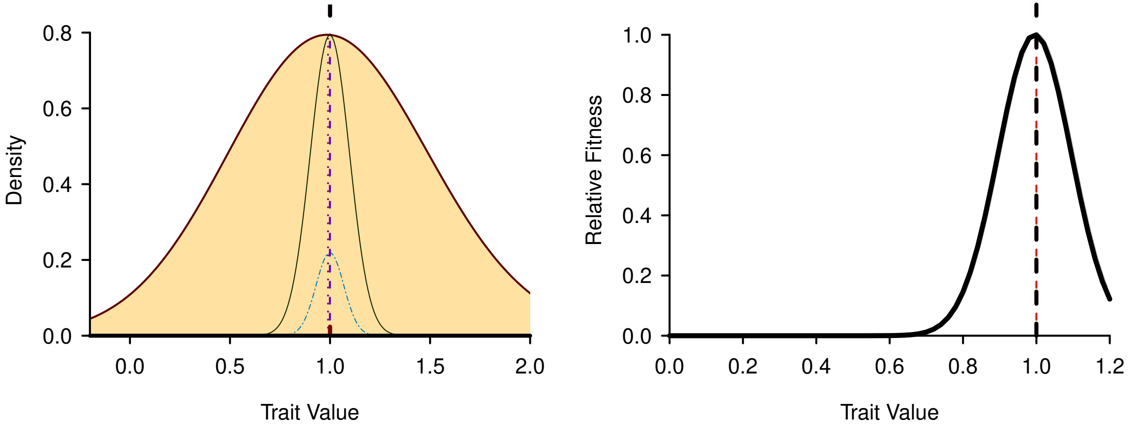


#### Results summary

**Mean:** 0.9994

**Median:** 0.99

**Optimum of** $W_R^1(x) = 1$

**Optimum of** $W_R^2(x) = 1$

**Optimum of** $W_R^3(x) = 1$

**Optimum of** $W_R(x) = 1$

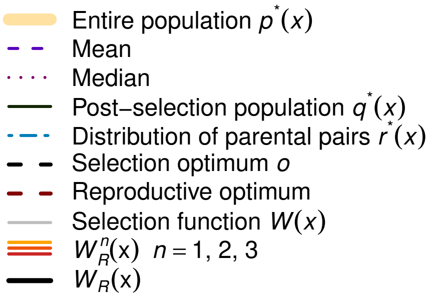

# MPV normal   Soft selection   $\zeta = 0.5$   $m = 0.1$   $o = 1$

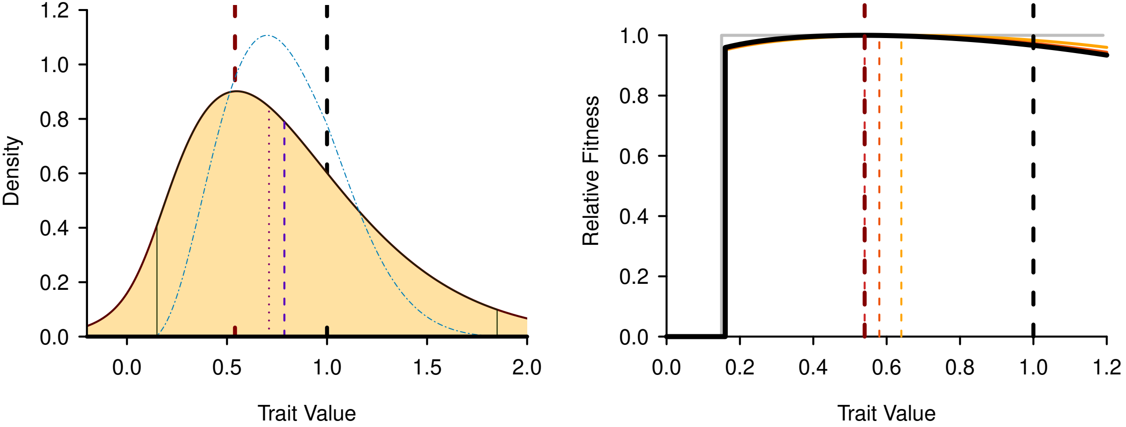


#### Results summary

**Mean:** 0.7868

**Median:** 0.71

**Optimum of** $W_R^1(x) = 0.64$

**Optimum of** $W_R^2(x) = 0.58$

**Optimum of** $W_R^3(x) = 0.56$

**Optimum of** $W_R(x) = 0.54$

# GP–log    GFF selection    $\sigma_{\text{log}} = 0.5$    $\sigma_{\text{sel}} = 0.3$    $o = 1$

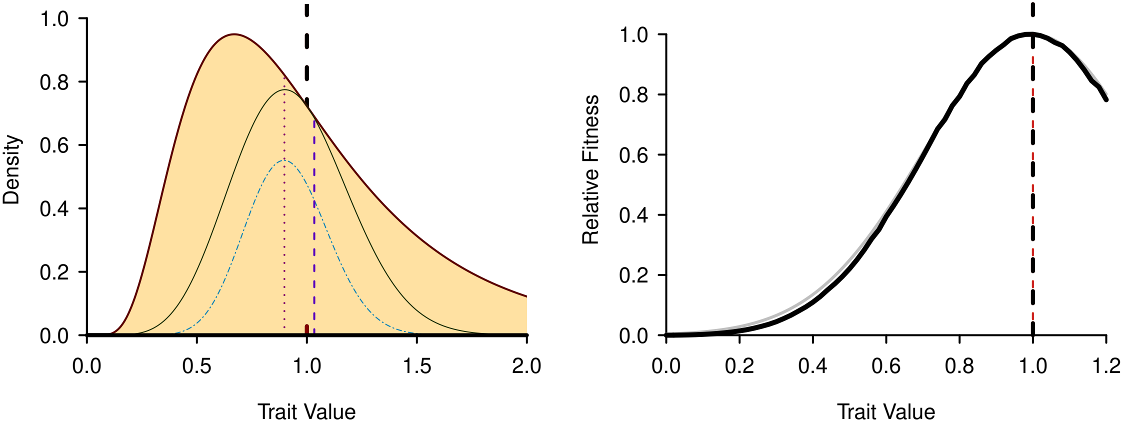


#### Results summary

**Mean:** 1.0337

**Median:** 0.8978

**Optimum of** $W_R^1(x) = 1$

**Optimum of** $W_R^2(x) = 1$

**Optimum of** $W_R^3(x) = 1$

**Optimum of** $W_R(x) = 1$

### GP−log  Soft selection  $\sigma_{\log} = 0.5$  $m = 0.3$  $o = 1$

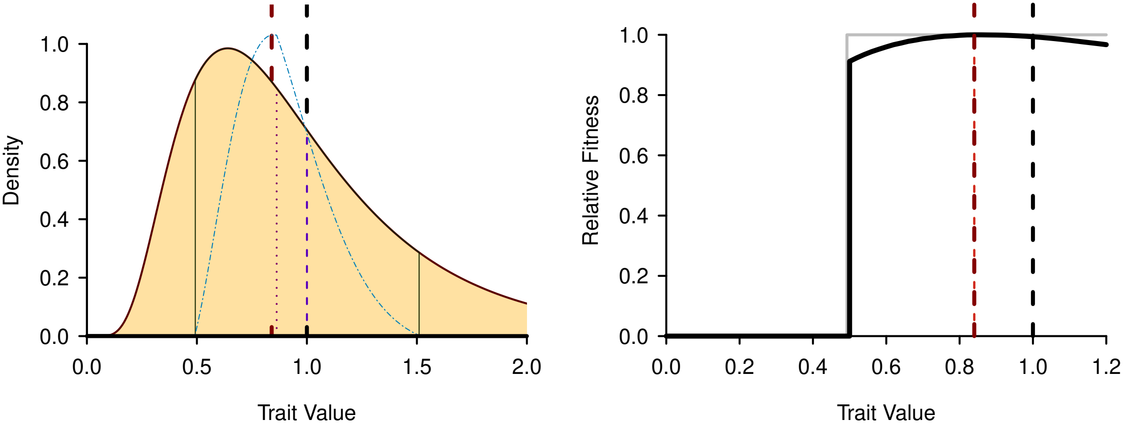



#### Results summary

**Mean:** 1.0002

**Median:** 0.8626

**Optimum of** $W_R^1(x) = 0.84$

**Optimum of** $W_R^2(x) = 0.84$

**Optimum of** $W_R^3(x) = 0.84$

**Optimum of** $W_R(x) = 0.84$

### MPV lognormal  GFF selection  $\zeta = 0.5$  $\sigma_{sel} = 0.3$  $o = 1$

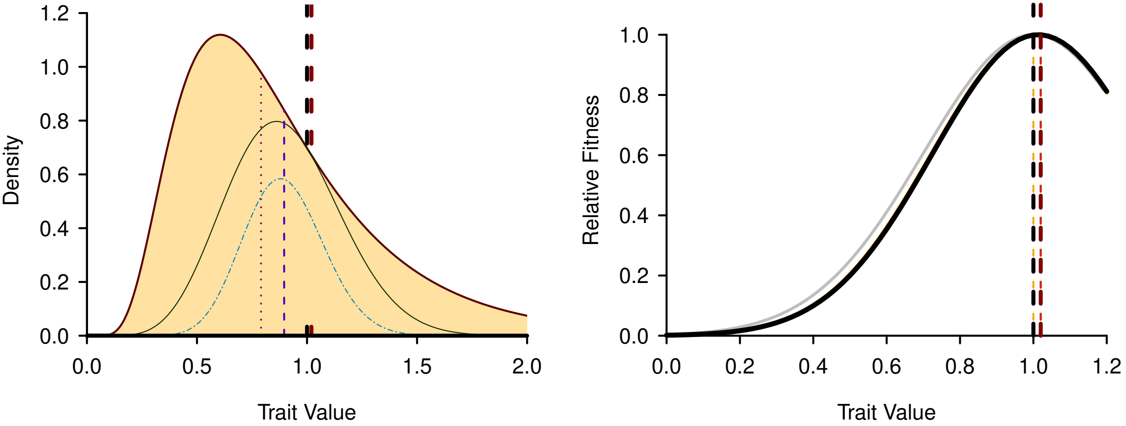


#### Results summary

**Mean:** 0.8962

**Median:** 0.791

**Optimum of** $W_R^1(x) = 1$

**Optimum of** $W_R^2(x) = 1.02$

**Optimum of** $W_R^3(x) = 1.02$

**Optimum of** $W_R(x) = 1.02$

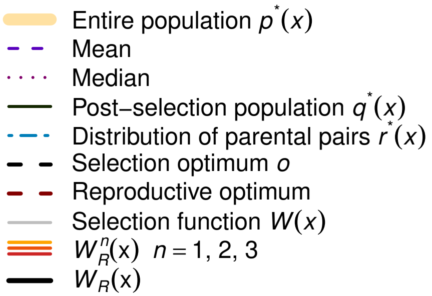

# MPV lognormal   Soft selection   $\zeta = 0.5$   $m = 0.3$   $o = 1$

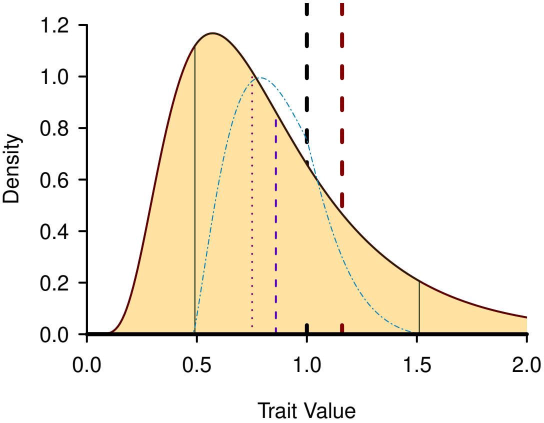



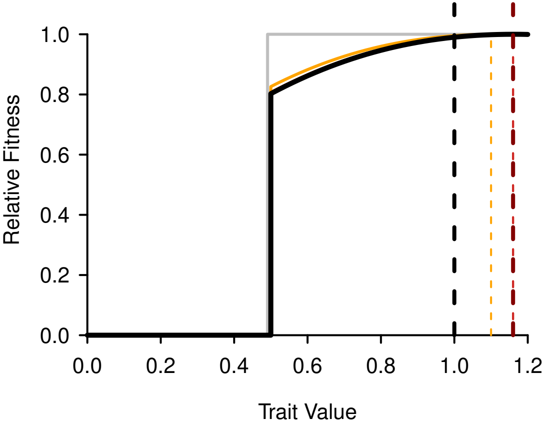



#### Results summary

**Mean:** 0.8591

**Median:** 0.751

**Optimum of** $W_R^1(x) = 1.1$

**Optimum of** $W_R^2(x) = 1.16$

**Optimum of** $W_R^3(x) = 1.16$

**Optimum of** $W_R(x) = 1.16$

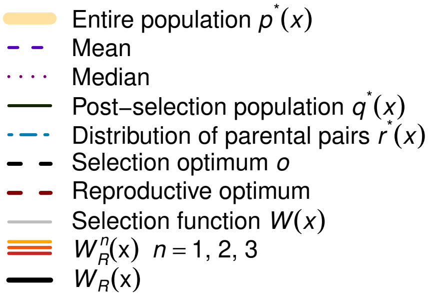

### MPV normal  GFF selection  $\zeta = 0.5$  $\sigma_{sel} = 0.3$  $o = 1$

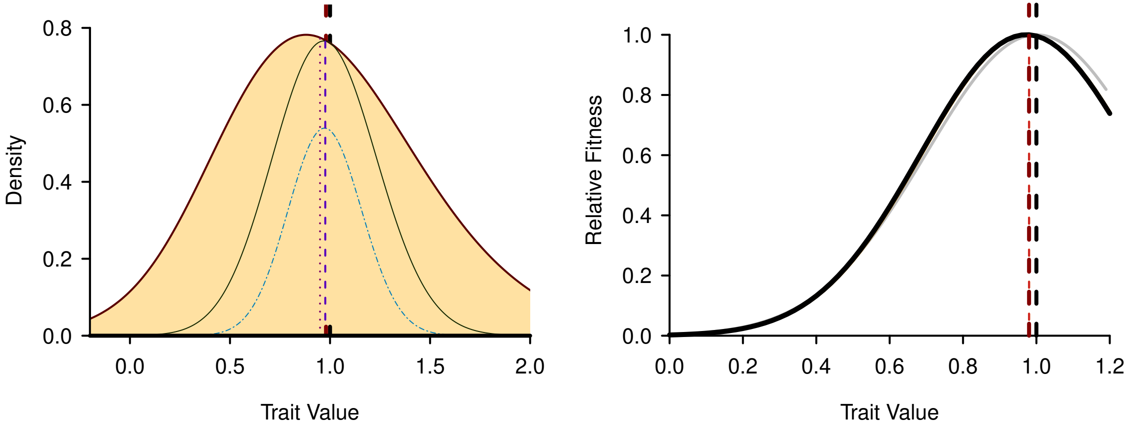



#### Results summary

**Mean:** 0.9762

**Median:** 0.95

**Optimum of** $W_R^1(x) = 0.98$

**Optimum of** $W_R^2(x) = 0.98$

**Optimum of** $W_R^3(x) = 0.98$

**Optimum of** $W_R(x) = 0.98$

# MPV normal   Soft selection   $\zeta = 0.5$   $m = 0.3$   $o = 1$

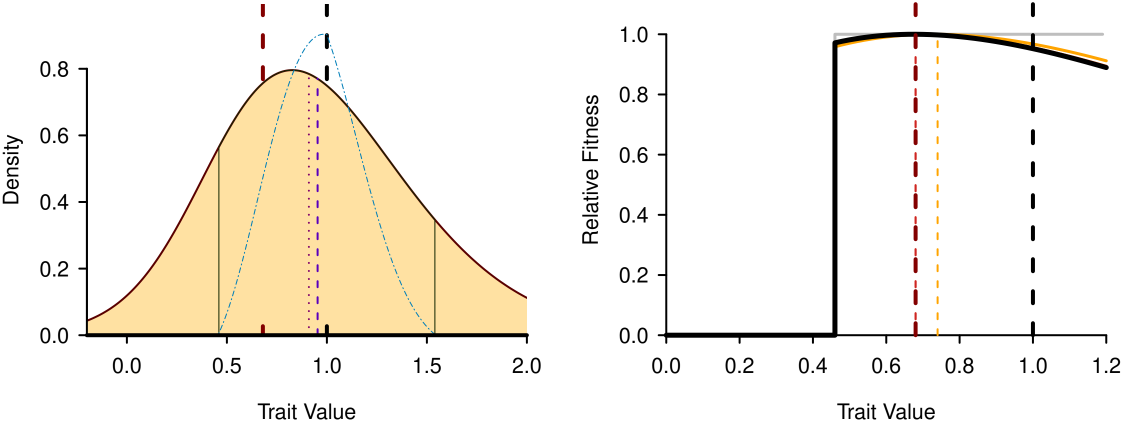



#### Results summary

**Mean:** 0.9536

**Median:** 0.91

**Optimum of** $W_R^1(x) = 0.74$

**Optimum of** $W_R^2(x) = 0.68$

**Optimum of** $W_R^3(x) = 0.68$

**Optimum of** $W_R(x) = 0.68$

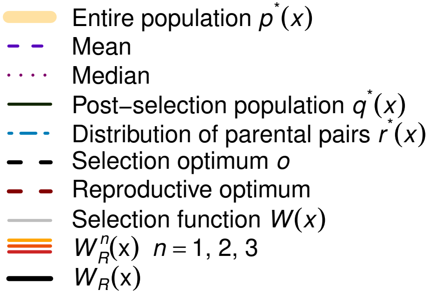

# GP–log   GFF selection   $\sigma_{\log} = 0.5$   $\sigma_{sel} = 0.5$   $o = 1$

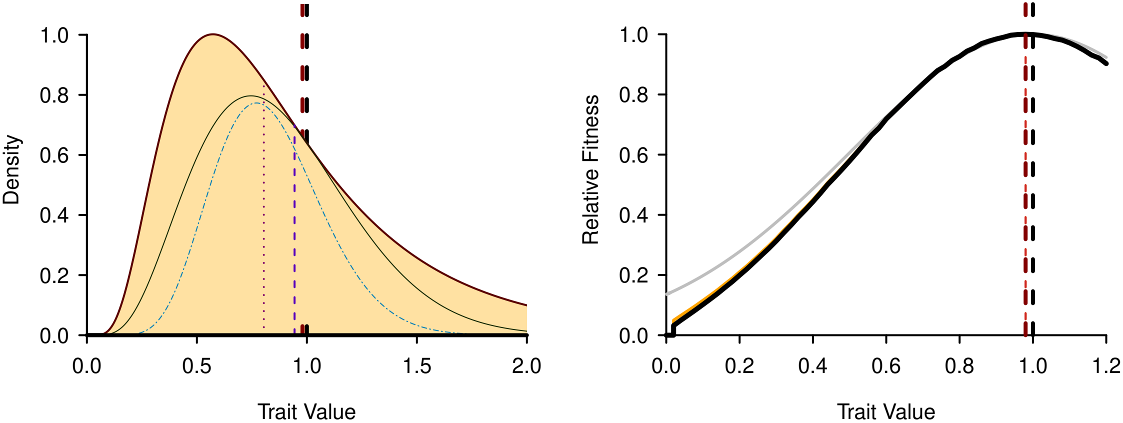


#### Results summary

**Mean:** 0.944

**Median:** 0.8043

**Optimum of** $W_R^1(x) = 0.98$

**Optimum of** $W_R^2(x) = 0.98$

**Optimum of** $W_R^3(x) = 0.98$

**Optimum of** $W_R(x) = 0.98$

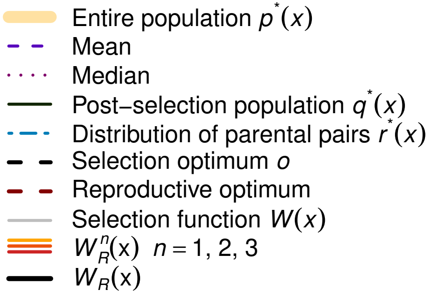

# GP−log   Soft selection   $\sigma_{\log} = 0.5$   $m = 0.5$   $o = 1$

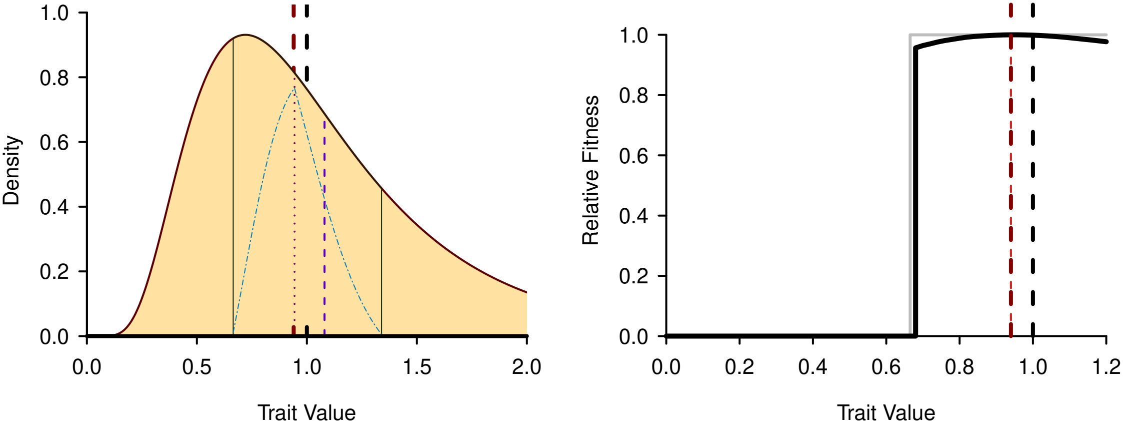


#### Results summary

**Mean:** 1.0802

**Median:** 0.9439

**Optimum of** $W_R^1(x) = 0.94$

**Optimum of** $W_R^2(x) = 0.94$

**Optimum of** $W_R^3(x) = 0.94$

**Optimum of** $W_R(x) = 0.94$

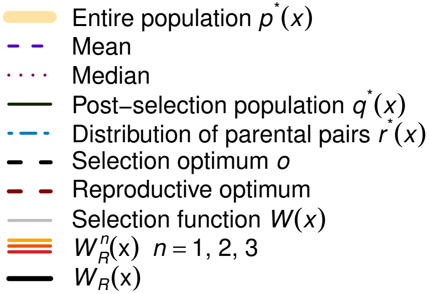

### MPV lognormal  GFF selection  $\zeta = 0.5$  $\sigma_{sel} = 0.5$  $o = 1$

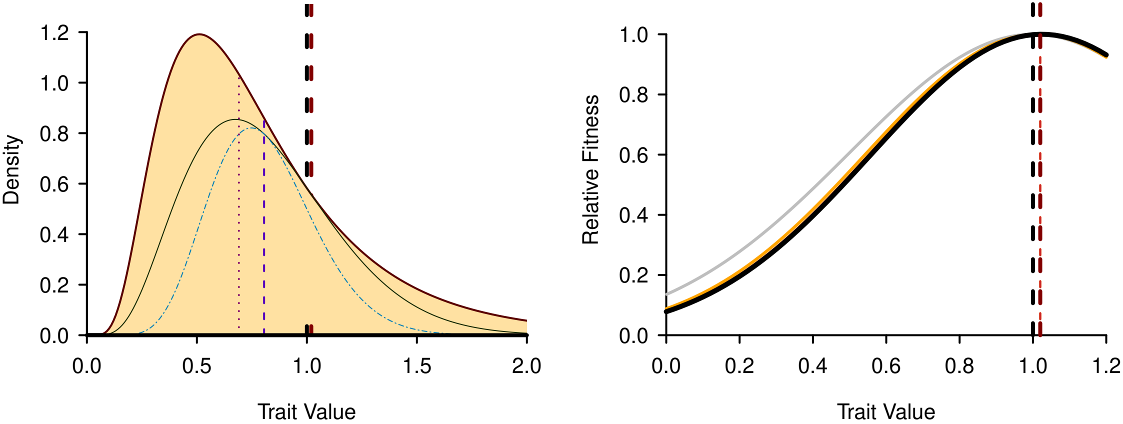


#### Results summary

**Mean:** 0.8055

**Median:** 0.691

**Optimum of** $W_R^1(x) = 1.02$

**Optimum of** $W_R^2(x) = 1.02$

**Optimum of** $W_R^3(x) = 1.02$

**Optimum of** $W_R(x) = 1.02$

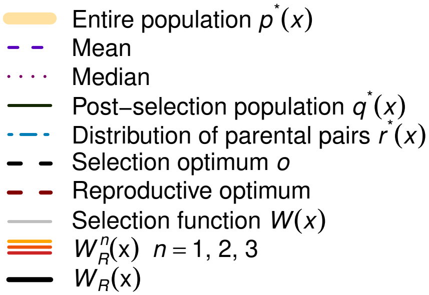

# MPV lognormal    Soft selection    $\zeta = 0.5$    $m = 0.5$    $o = 1$

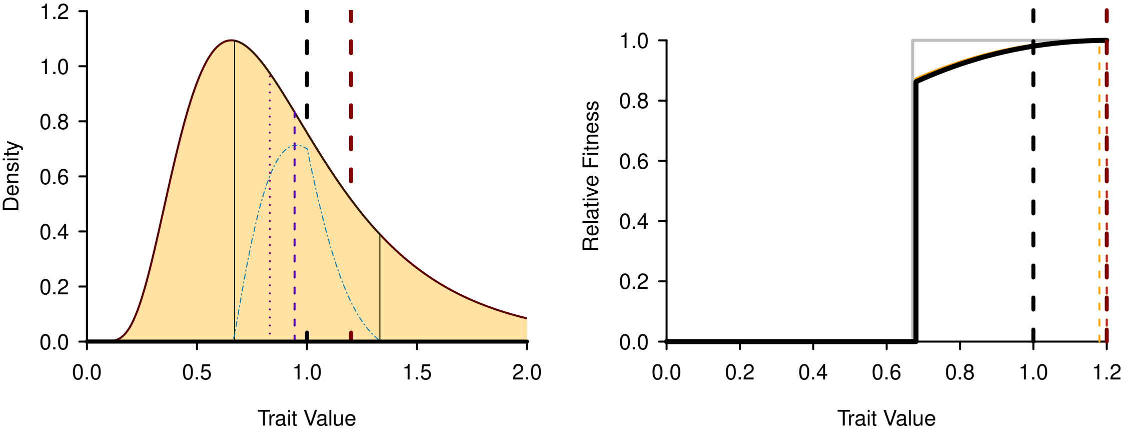


#### Results summary

**Mean:** 0.9433

**Median:** 0.831

**Optimum of** $W_R^1(x) = 1.18$

**Optimum of** $W_R^2(x) = 1.2$

**Optimum of** $W_R^3(x) = 1.2$

**Optimum of** $W_R(x) = 1.2$

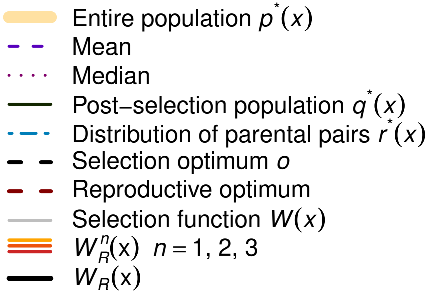

# MPV normal   GFF selection   $\zeta = 0.5$   $\sigma_{sel} = 0.5$   $o = 1$

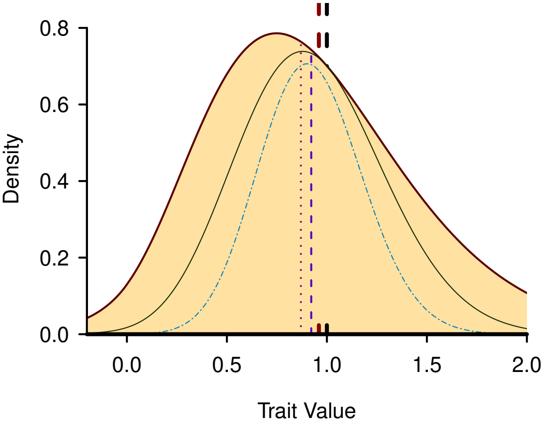


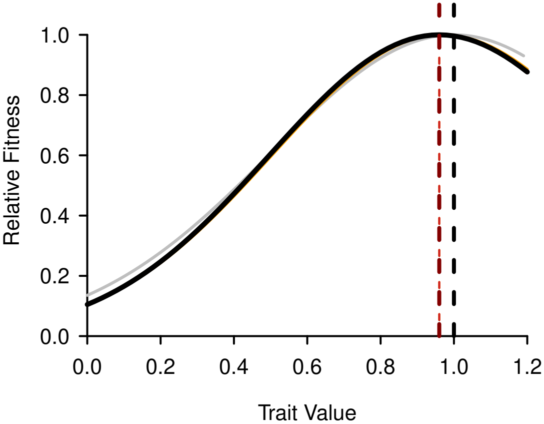


#### Results summary

**Mean:** 0.9218

**Median:** 0.87

**Optimum of** $W_R^1(x) = 0.96$

**Optimum of** $W_R^2(x) = 0.96$

**Optimum of** $W_R^3(x) = 0.96$

**Optimum of** $W_R(x) = 0.96$

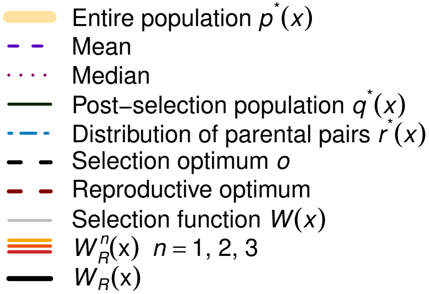

# MPV normal   Soft selection   $\zeta = 0.5$   $m = 0.5$   $o = 1$

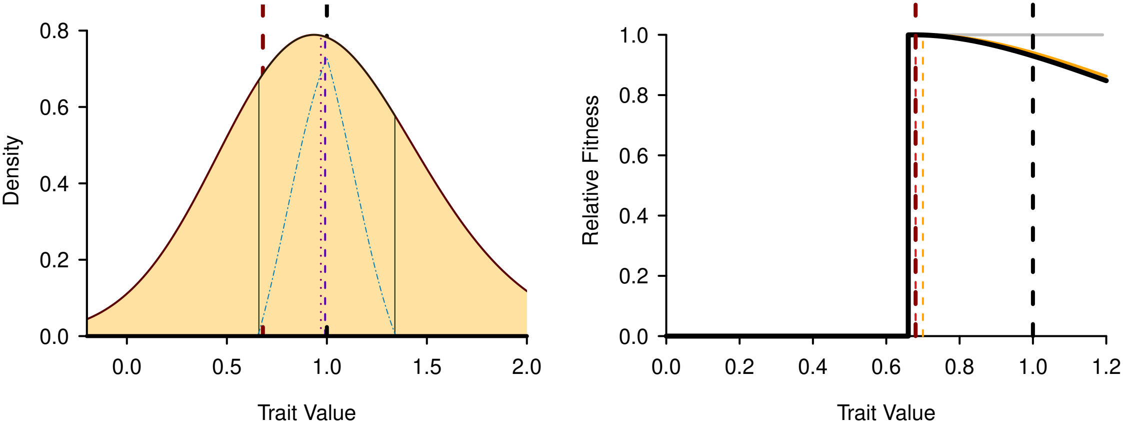


#### Results summary

**Mean:** 0.9912

**Median:** 0.97

**Optimum of** $W_R^1(x) = 0.7$

**Optimum of** $W_R^2(x) = 0.68$

**Optimum of** $W_R^3(x) = 0.68$

**Optimum of** $W_R(x) = 0.68$

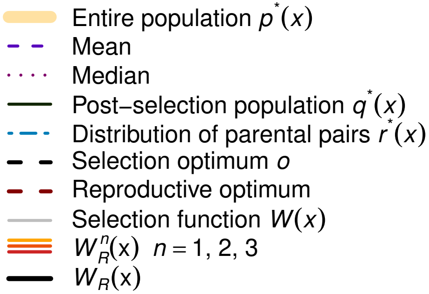

# GP–log   GFF selection   $\sigma_{\text{log}} = 0.5$   $\sigma_{\text{sel}} = 0.7$   $o = 1$

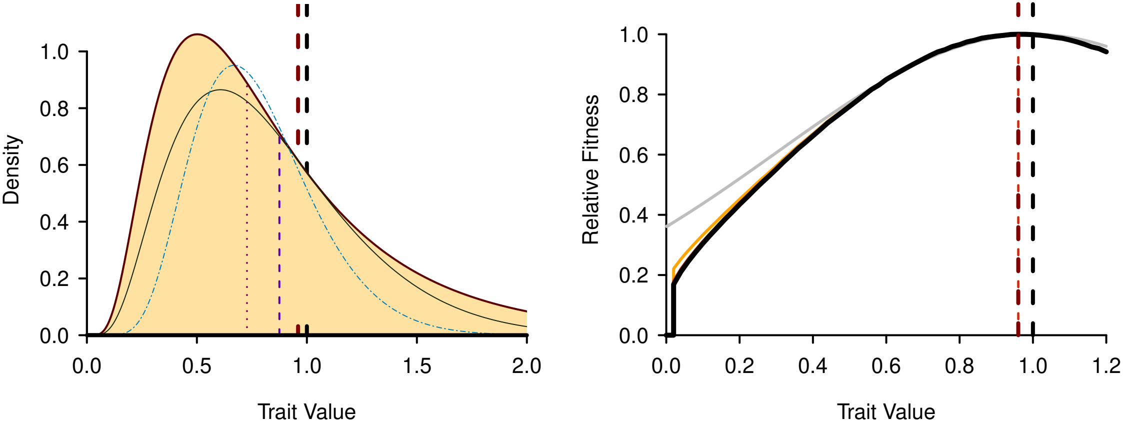


#### Results summary

**Mean:** 0.8751

**Median:** 0.7278

**Optimum of** $W_R^1(x) = 0.96$

**Optimum of** $W_R^2(x) = 0.96$

**Optimum of** $W_R^3(x) = 0.96$

**Optimum of** $W_R(x) = 0.96$

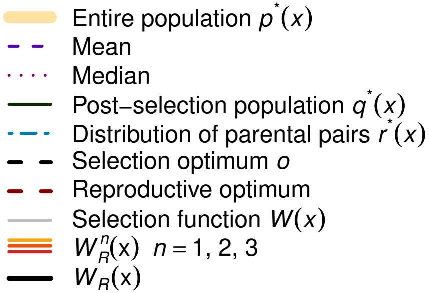

# GP−log   Soft selection   $\sigma_{\log} = 0.5$   $m = 0.7$   $o = 1$

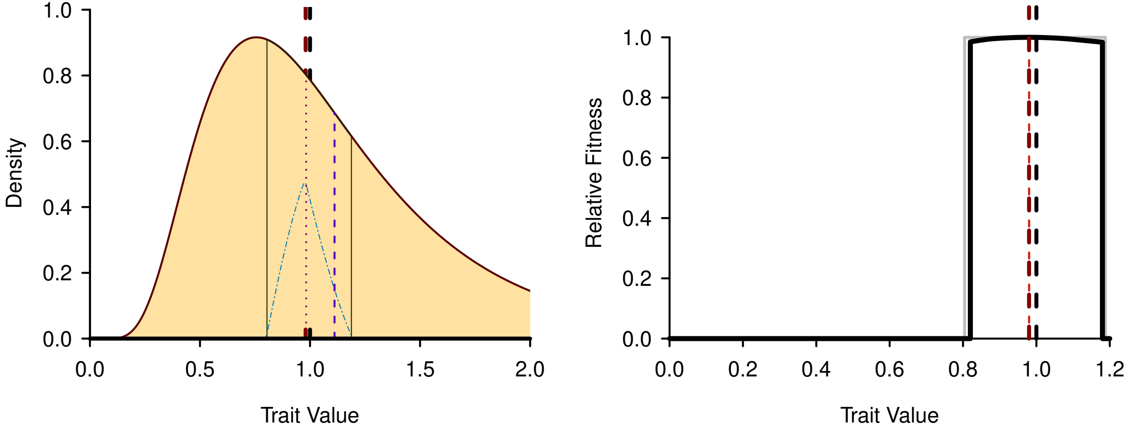


#### Results summary

**Mean:** 1.1113

**Median:** 0.9824

**Optimum of** $W_R^1(x) = 0.98$

**Optimum of** $W_R^2(x) = 0.98$

**Optimum of** $W_R^3(x) = 0.98$

**Optimum of** $W_R(x) = 0.98$

# MPV lognormal    GFF selection    $\zeta = 0.5$    $\sigma_{sel} = 0.7$    $o = 1$

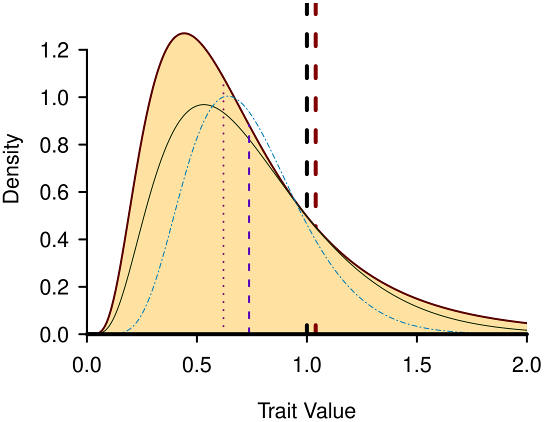


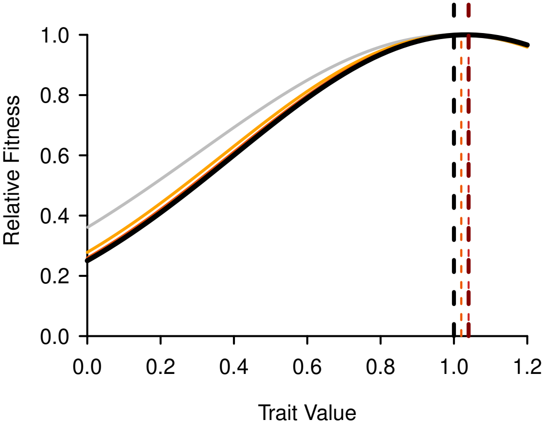


#### Results summary

**Mean:** 0.7373

**Median:** 0.621

**Optimum of** $W_R^1(x) = 1.02$

**Optimum of** $W_R^2(x) = 1.02$

**Optimum of** $W_R^3(x) = 1.02$

**Optimum of** $W_R(x) = 1.04$

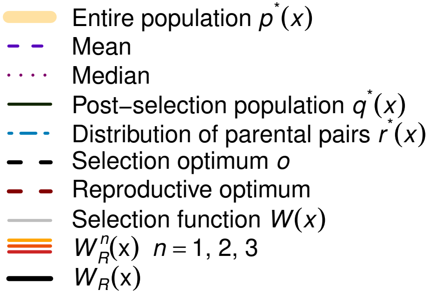

### MPV lognormal  Soft selection  $\zeta = 0.5$  $m = 0.7$  $o = 1$

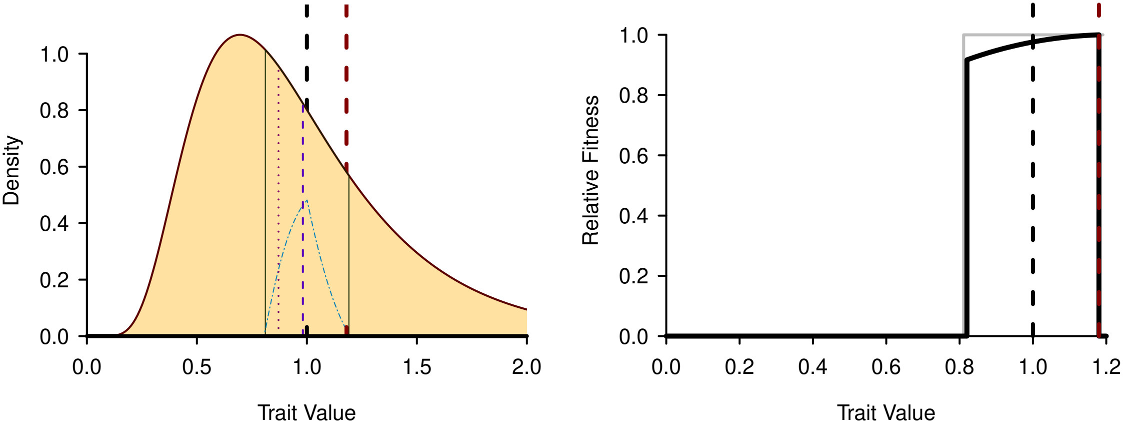


#### Results summary

**Mean:** 0.9818

**Median:** 0.871

**Optimum of** $W_R^1(x) = 1.18$

**Optimum of** $W_R^2(x) = 1.18$

**Optimum of** $W_R^3(x) = 1.18$

**Optimum of** $W_R(x) = 1.18$

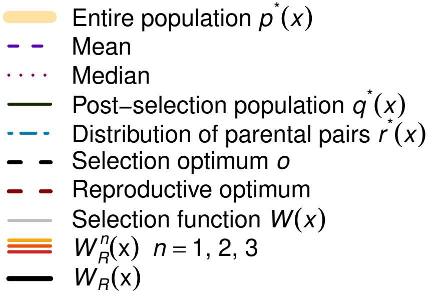

# MPV normal   GFF selection   $\zeta = 0.5$   $\sigma_{sel} = 0.7$   $o = 1$

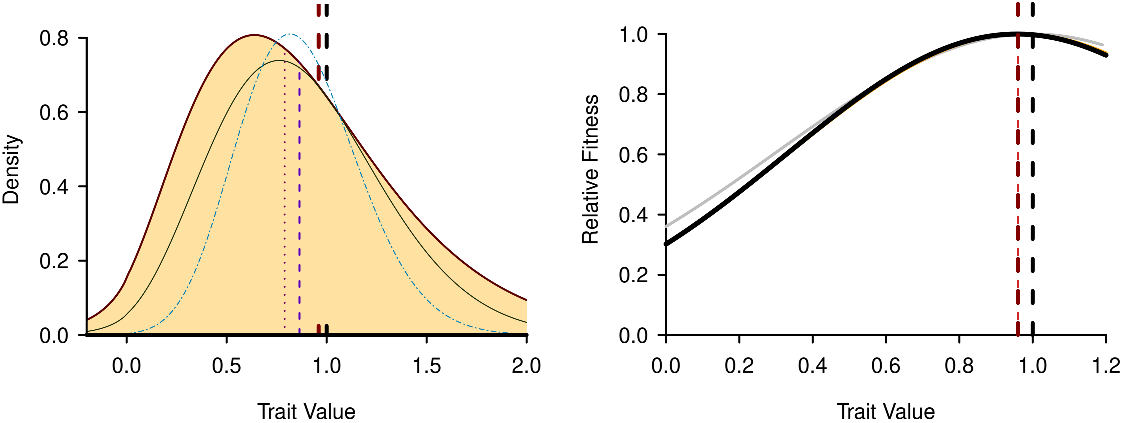



#### Results summary

**Mean:** 0.8643

**Median:** 0.79

**Optimum of** $W_R^1(x) = 0.96$

**Optimum of** $W_R^2(x) = 0.96$

**Optimum of** $W_R^3(x) = 0.96$

**Optimum of** $W_R(x) = 0.96$

### MPV normal  Soft selection  $\zeta = 0.5$  $m = 0.7$  $o = 1$

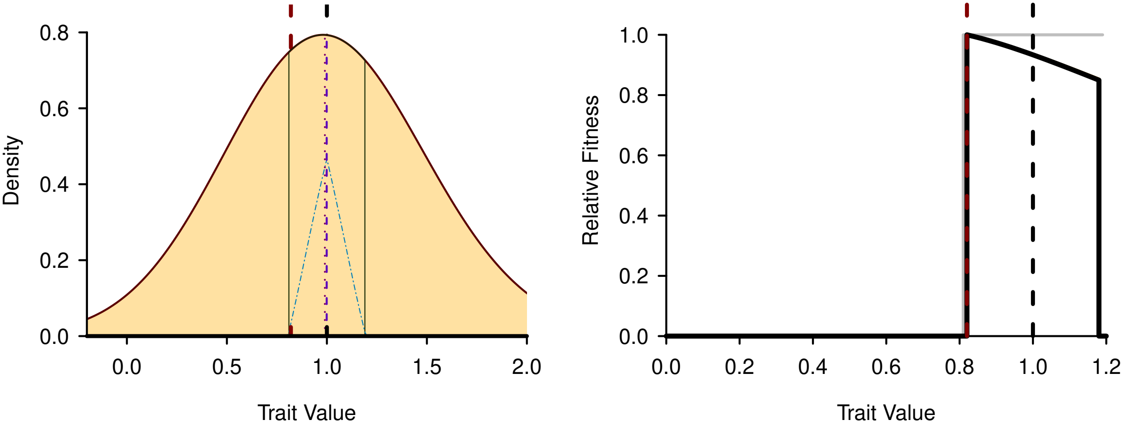



#### Results summary

**Mean:** 0.9991

**Median:** 0.99

**Optimum of** $W_R^1(x) = 0.82$

**Optimum of** $W_R^2(x) = 0.82$

**Optimum of** $W_R^3(x) = 0.82$

**Optimum of** $W_R(x) = 0.82$

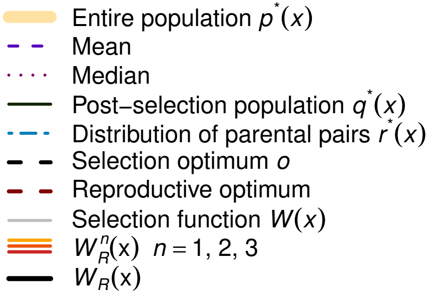

# GP–log   GFF selection   $\sigma_{\log} = 0.5$   $\sigma_{\text{sel}} = 0.9$   $o = 1$

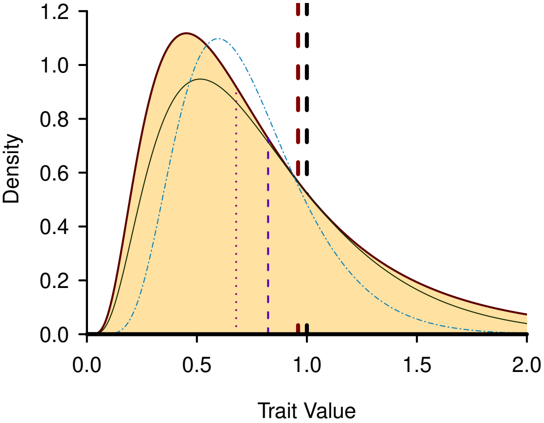


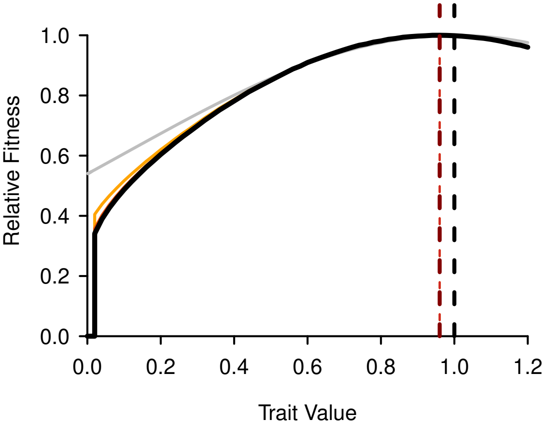


#### Results summary

**Mean:** 0.8237

**Median:** 0.6786

**Optimum of** $W_R^1(x) = 0.96$

**Optimum of** $W_R^2(x) = 0.96$

**Optimum of** $W_R^3(x) = 0.96$

**Optimum of** $W_R(x) = 0.96$

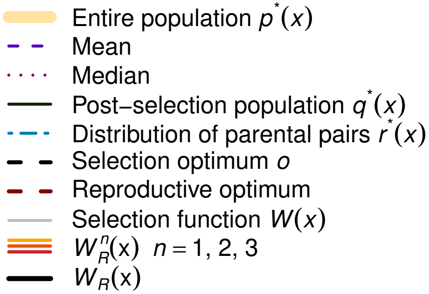

### GP–log Soft selection $\sigma_{\log} = 0.5$ $m = 0.9$ $o = 1$

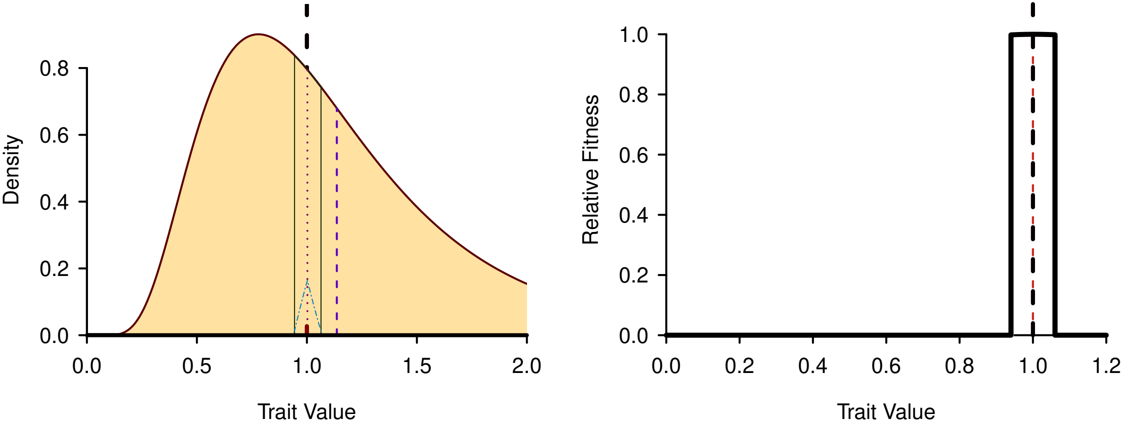


#### Results summary

**Mean:** 1.1361

**Median:** 1.0022

**Optimum of** $W_R^1(x) = 1$

**Optimum of** $W_R^2(x) = 1$

**Optimum of** $W_R^3(x) = 1$

**Optimum of** $W_R(x) = 1$

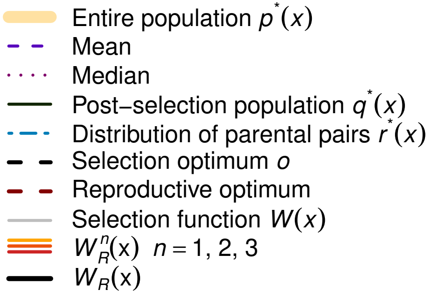

### MPV lognormal  GFF selection  $\zeta = 0.5$  $\sigma_{sel} = 0.9$  $o = 1$

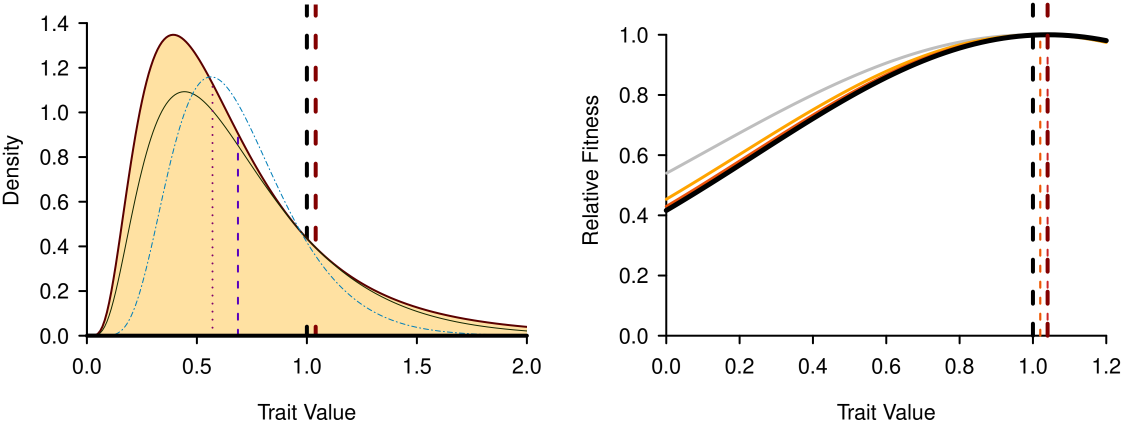



#### Results summary

**Mean:** 0.6867

**Median:** 0.571

**Optimum of** $W_R^1(x) = 1.02$

**Optimum of** $W_R^2(x) = 1.02$

**Optimum of** $W_R^3(x) = 1.04$

**Optimum of** $W_R(x) = 1.04$

### MPV lognormal  Soft selection  $\zeta = 0.5$  $m = 0.9$  $o = 1$

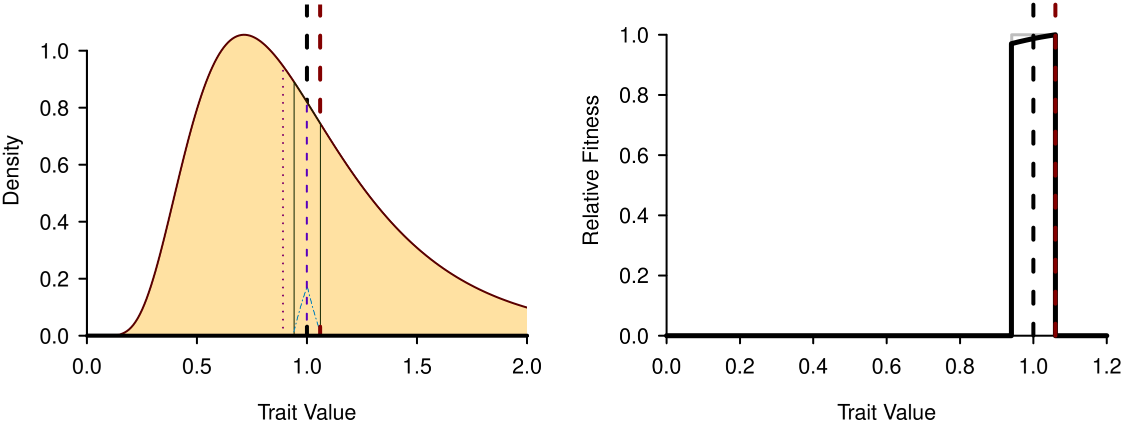


#### Results summary

**Mean:** 0.9989

**Median:** 0.891

**Optimum of** $W_R^1(x) = 1.06$

**Optimum of** $W_R^2(x) = 1.06$

**Optimum of** $W_R^3(x) = 1.06$

**Optimum of** $W_R(x) = 1.06$

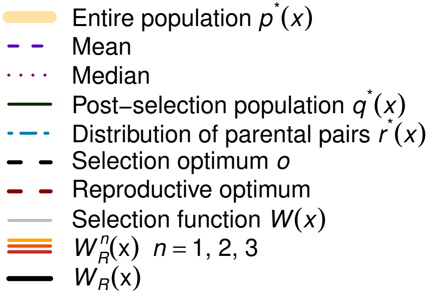

### MPV normal  GFF selection  $\zeta = 0.5$  $\sigma_{sel} = 0.9$  $o = 1$

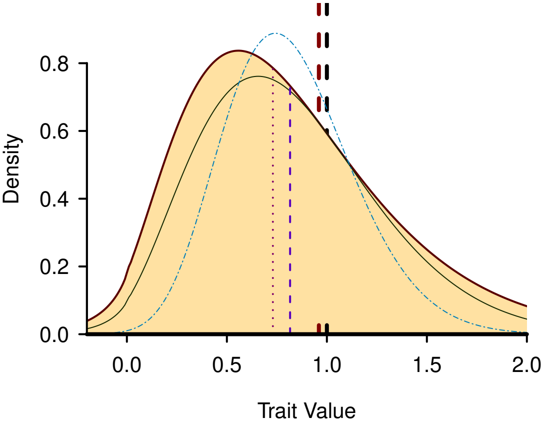


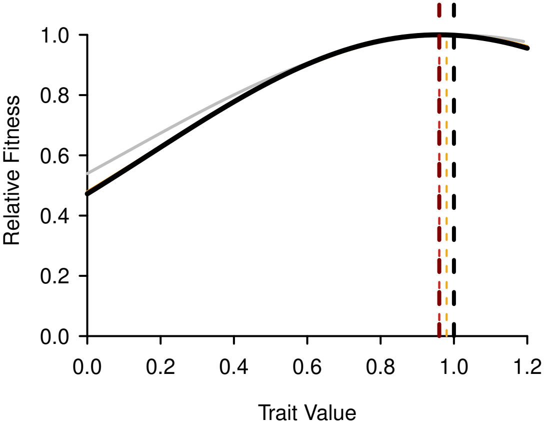


#### Results summary

**Mean:** 0.816

**Median:** 0.73

**Optimum of** $W_R^1(x) = 0.98$

**Optimum of** $W_R^2(x) = 0.96$

**Optimum of** $W_R^3(x) = 0.96$

**Optimum of** $W_R(x) = 0.96$

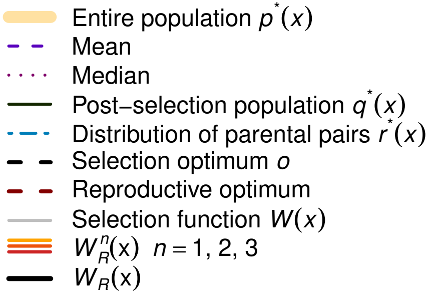

# MPV normal   Soft selection   $\zeta = 0.5$   $m = 0.9$   $o = 1$

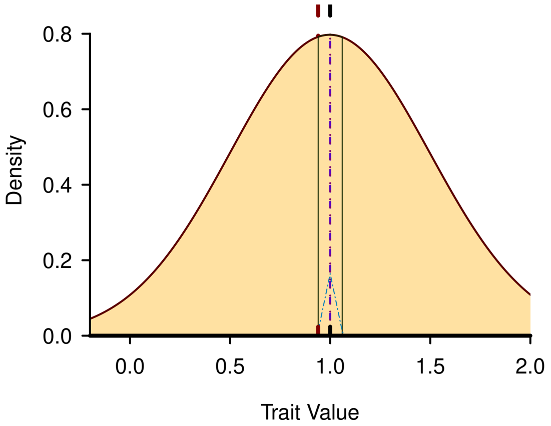


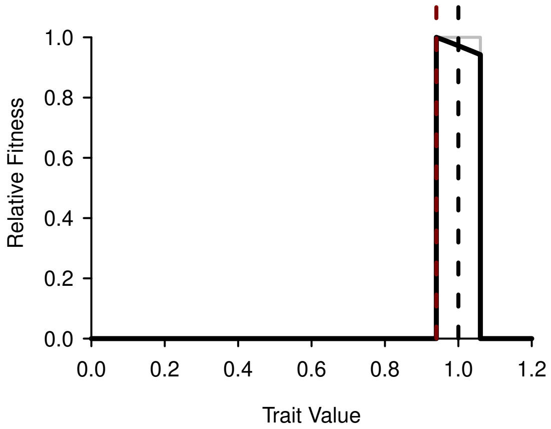


#### Results summary

**Mean:** 1

**Median:** 1

**Optimum of** $W_R^1(x) = 0.94$

**Optimum of** $W_R^2(x) = 0.94$

**Optimum of** $W_R^3(x) = 0.94$

**Optimum of** $W_R(x) = 0.94$

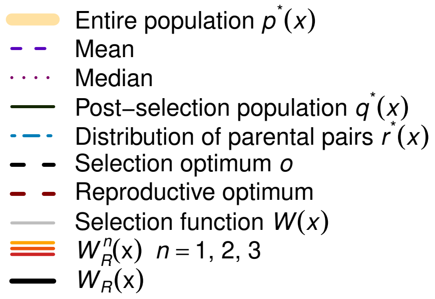

### GP–log  GFF selection  $\sigma_{\log} = 0.7$  $\sigma_{sel} = 0.1$  $o = 1$

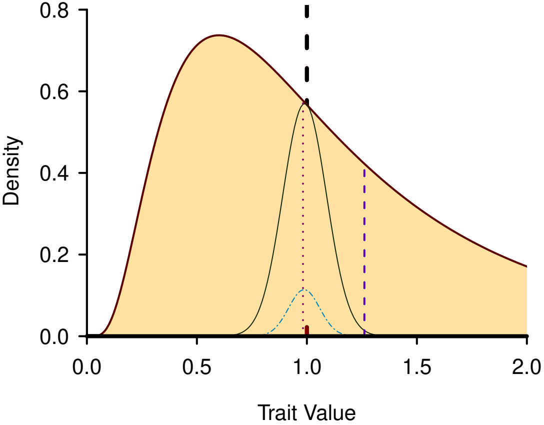


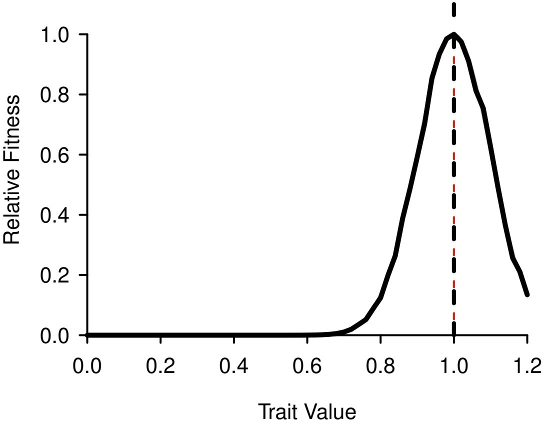


#### Results summary

**Mean:** 1.2614

**Median:** 0.9824

**Optimum of** $W_R^1(x) = 1$

**Optimum of** $W_R^2(x) = 1$

**Optimum of** $W_R^3(x) = 1$

**Optimum of** $W_R(x) = 1$

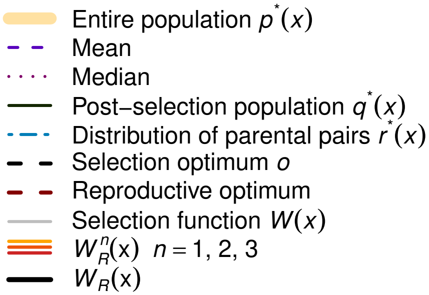

### GP–log  Soft selection  $\sigma_{\log} = 0.7$  $m = 0.1$  $o = 1$

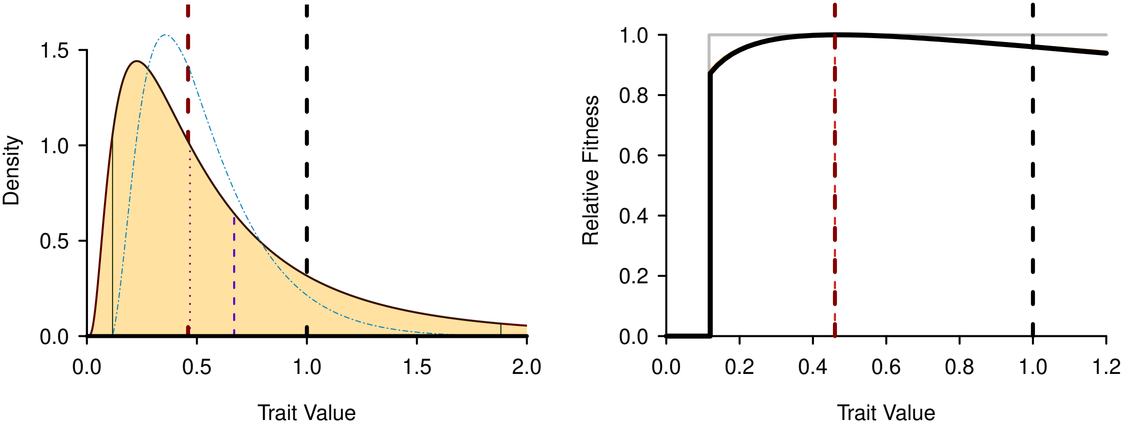


#### Results summary

**Mean:** 0.6694

**Median:** 0.4687

**Optimum of** $W_R^1(x) = 0.46$

**Optimum of** $W_R^2(x) = 0.46$

**Optimum of** $W_R^3(x) = 0.46$

**Optimum of** $W_R(x) = 0.46$

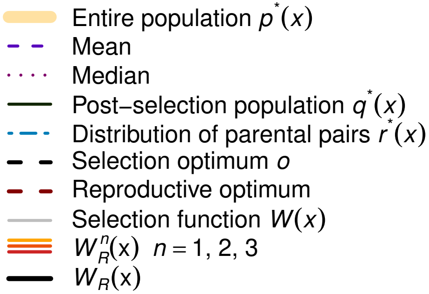

### MPV lognormal  GFF selection  $\zeta = 0.7$  $\sigma_{sel} = 0.1$  $o = 1$

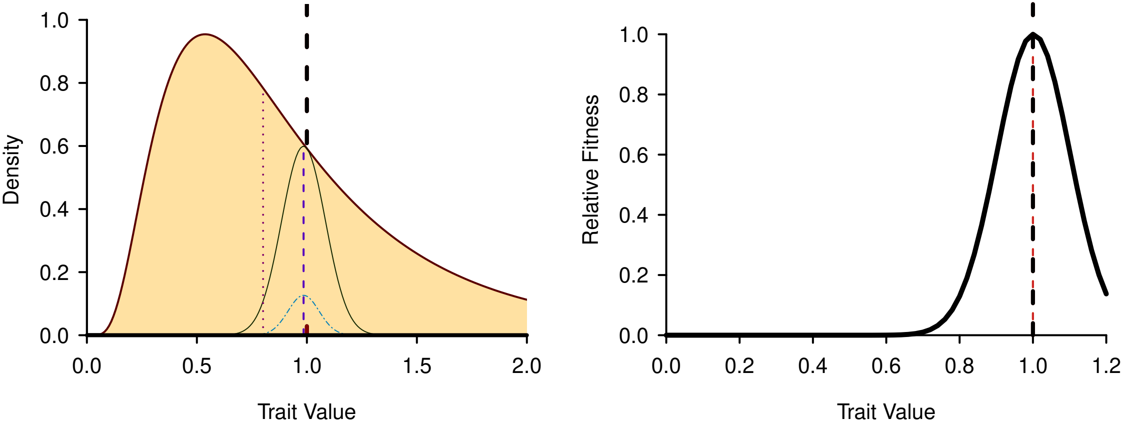



#### Results summary

**Mean:** 0.985

**Median:** 0.801

**Optimum of** $W_R^1(x) = 1$

**Optimum of** $W_R^2(x) = 1$

**Optimum of** $W_R^3(x) = 1$

**Optimum of** $W_R(x) = 1$

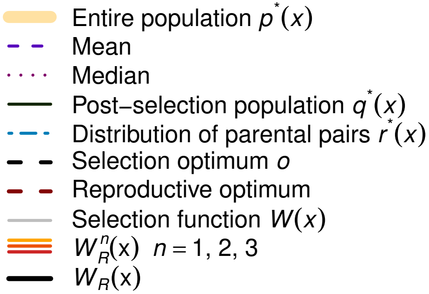

# MPV lognormal    Soft selection    $\zeta = 0.7$    $m = 0.1$    $o = 1$

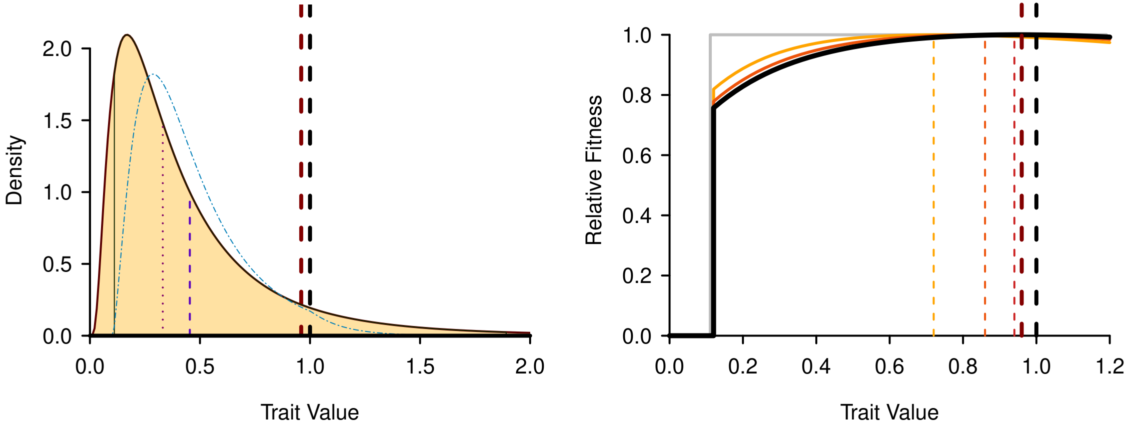


#### Results summary

**Mean:** 0.4539

**Median:** 0.331

**Optimum of** $W_R^1(x) = 0.72$

**Optimum of** $W_R^2(x) = 0.86$

**Optimum of** $W_R^3(x) = 0.92$

**Optimum of** $W_R(x) = 0.96$

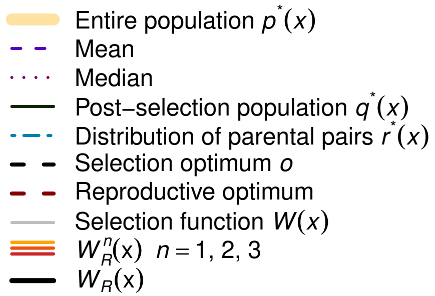

# MPV normal   GFF selection   $\zeta = 0.7$   $\sigma_{sel} = 0.1$   $o = 1$

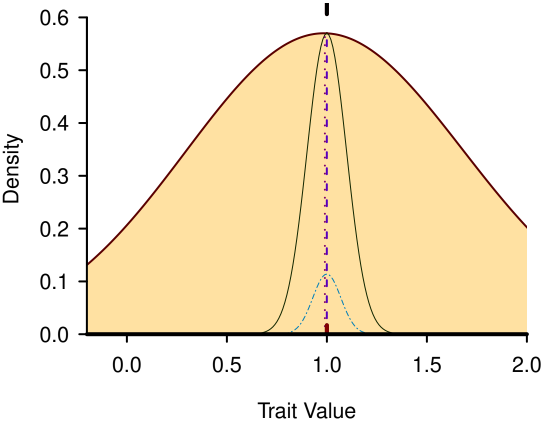


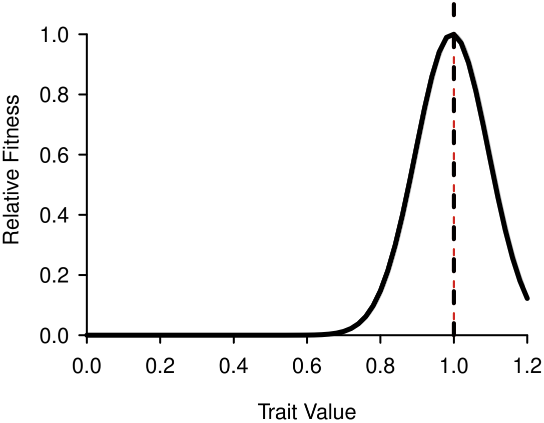


#### Results summary

**Mean:** 0.9997

**Median:** 0.99

**Optimum of** $W_R^1(x) = 1$

**Optimum of** $W_R^2(x) = 1$

**Optimum of** $W_R^3(x) = 1$

**Optimum of** $W_R(x) = 1$

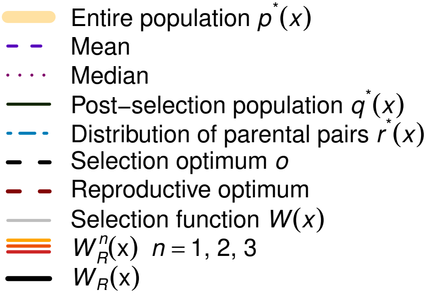

### MPV normal  Soft selection  $\zeta = 0.7$  $m = 0.1$  $o = 1$

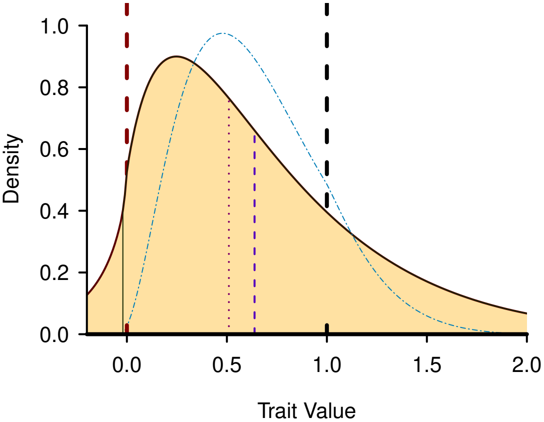



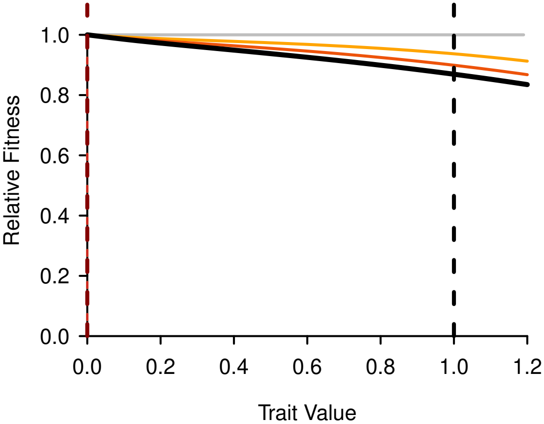



#### Results summary

**Mean:** 0.6384

**Median:** 0.51

**Optimum of** $W_R^1(x) = 0$

**Optimum of** $W_R^2(x) = 0$

**Optimum of** $W_R^3(x) = 0$

**Optimum of** $W_R(x) = 0$

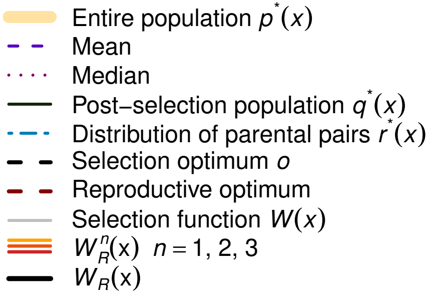

### GP–log GFF selection $\sigma_{\log} = 0.7$ $\sigma_{sel} = 0.3$ $o = 1$

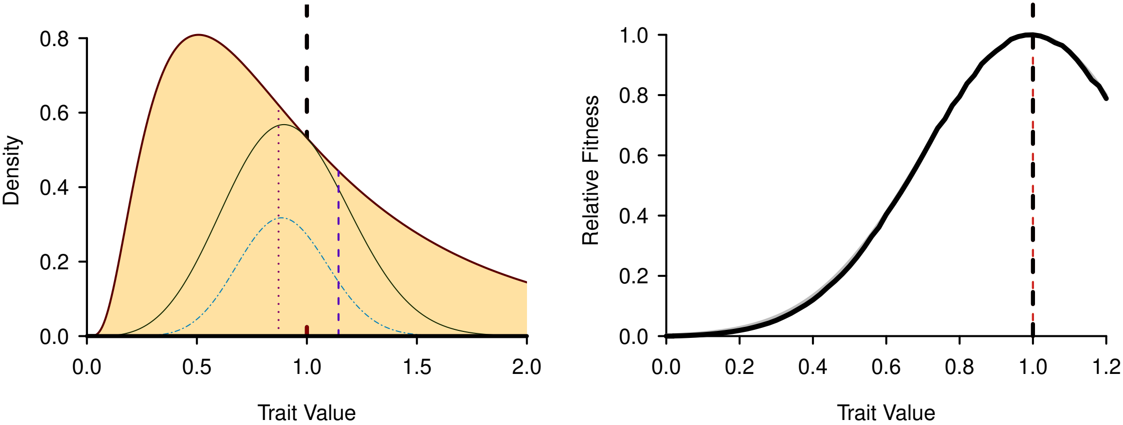


#### Results summary

**Mean:** 1.1438

**Median:** 0.8713

**Optimum of** $W_R^1(x) = 1$

**Optimum of** $W_R^2(x) = 1$

**Optimum of** $W_R^3(x) = 1$

**Optimum of** $W_R(x) = 1$

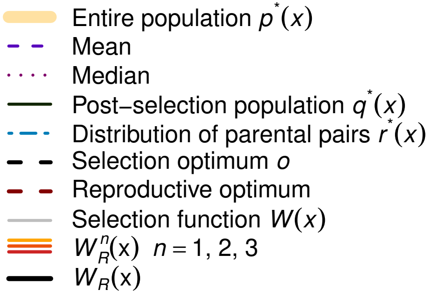

### GP–log  Soft selection  $\sigma_{\log} = 0.7$  $m = 0.3$  $o = 1$

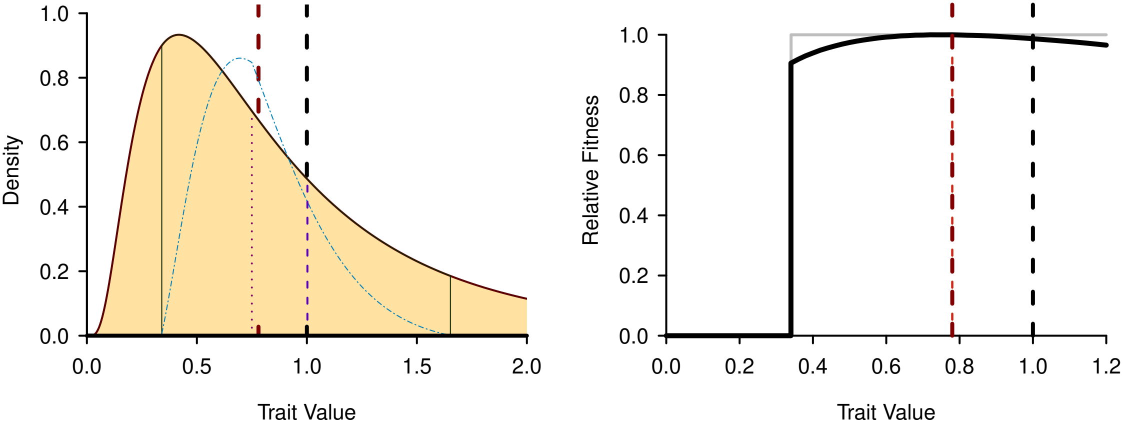



#### Results summary

**Mean:** 1.0024

**Median:** 0.7499

**Optimum of** $W_R^1(x) = 0.78$

**Optimum of** $W_R^2(x) = 0.78$

**Optimum of** $W_R^3(x) = 0.78$

**Optimum of** $W_R(x) = 0.78$

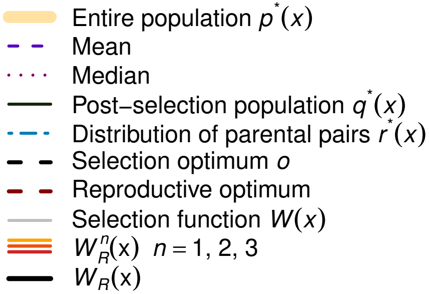

# MPV lognormal    GFF selection    $\zeta = 0.7$    $\sigma_{sel} = 0.3$    $o = 1$

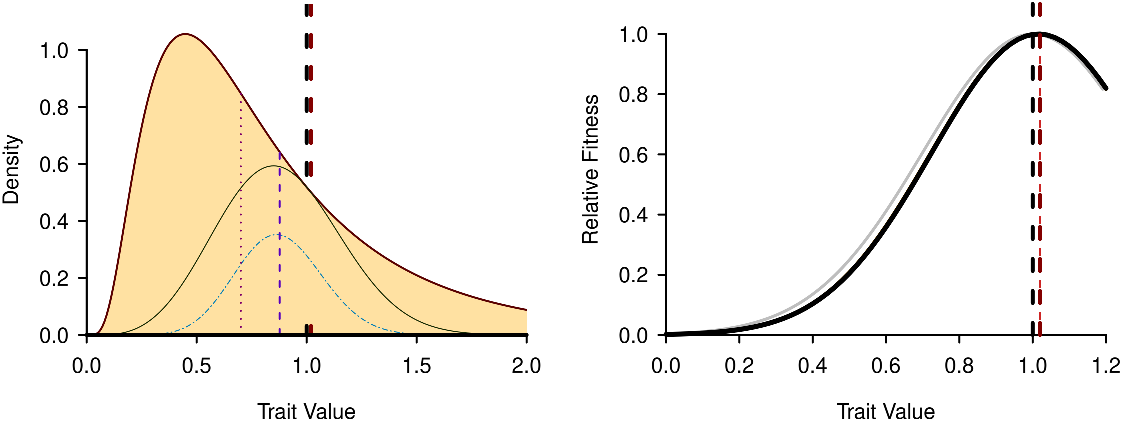


#### Results summary

**Mean:** 0.8772

**Median:** 0.701

**Optimum of** $W_R^1(x) = 1.02$

**Optimum of** $W_R^2(x) = 1.02$

**Optimum of** $W_R^3(x) = 1.02$

**Optimum of** $W_R(x) = 1.02$

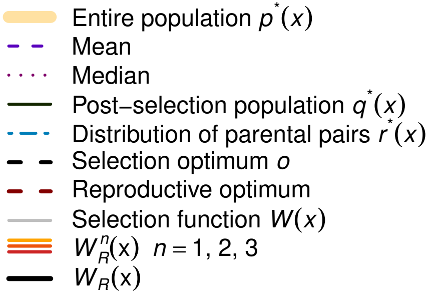

### MPV lognormal  Soft selection  $\zeta = 0.7$  $m = 0.3$  $o = 1$

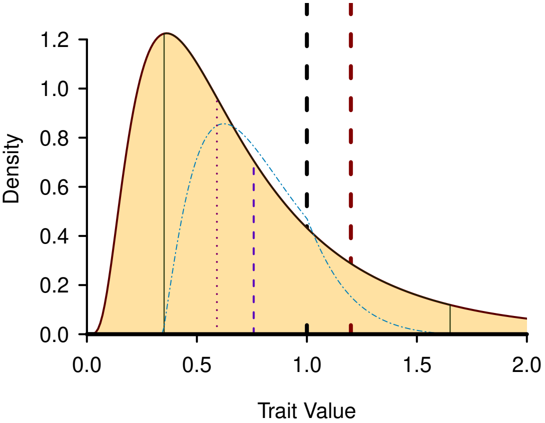



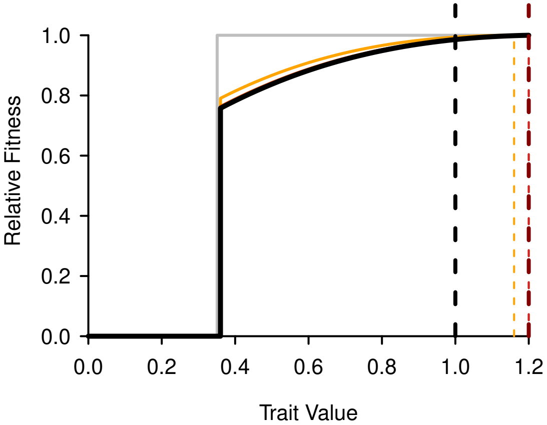



#### Results summary

**Mean:** 0.7583

**Median:** 0.591

**Optimum of** $W_R^1(x) = 1.16$

**Optimum of** $W_R^2(x) = 1.2$

**Optimum of** $W_R^3(x) = 1.2$

**Optimum of** $W_R(x) = 1.2$

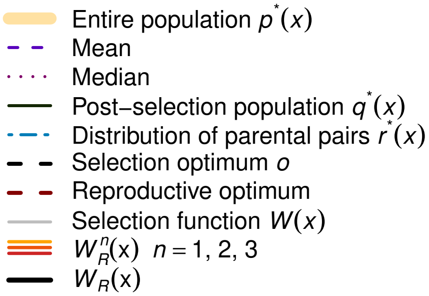

# MPV normal    GFF selection    $\zeta = 0.7$    $\sigma_{sel} = 0.3$    $o = 1$

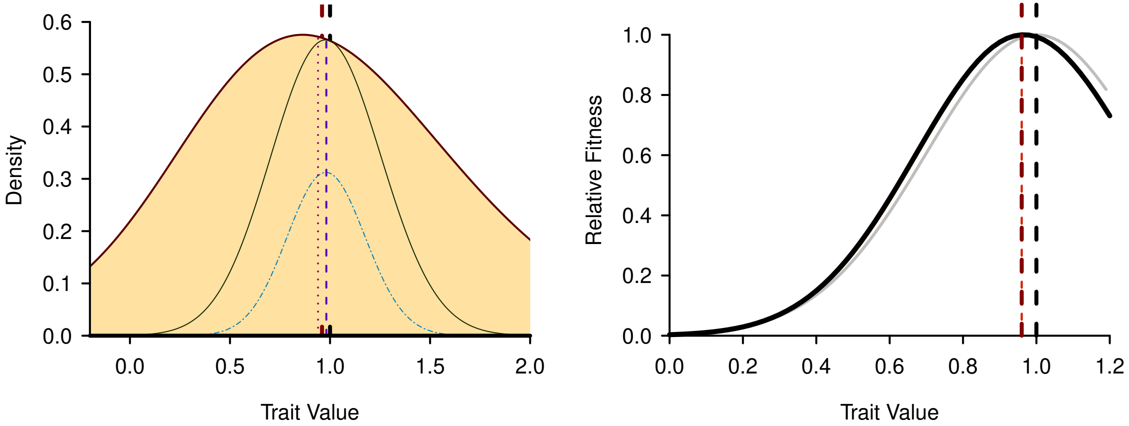


#### Results summary

**Mean:** 0.9817

**Median:** 0.94

**Optimum of** $W_R^1(x) = 0.96$

**Optimum of** $W_R^2(x) = 0.96$

**Optimum of** $W_R^3(x) = 0.96$

**Optimum of** $W_R(x) = 0.96$

- Entire population $p^*(x)$
- Mean
- Median
- Post−selection population $q^*(x)$
- Distribution of parental pairs $r^*(x)$
- Selection optimum $o$
- Reproductive optimum
- Selection function $W(x)$
- $W_R^n(x)$  $n = 1, 2, 3$
- $W_R(x)$

# MPV normal    Soft selection    $\zeta = 0.7$    $m = 0.3$    $o = 1$

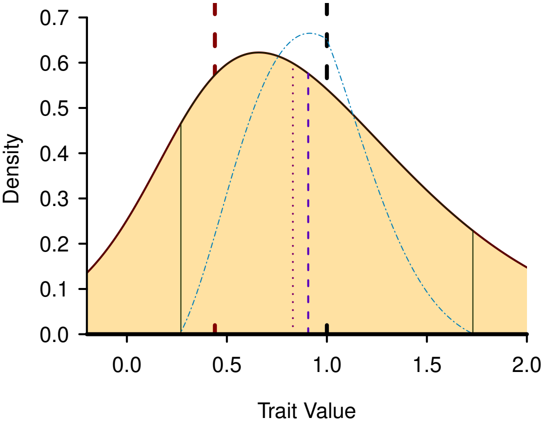


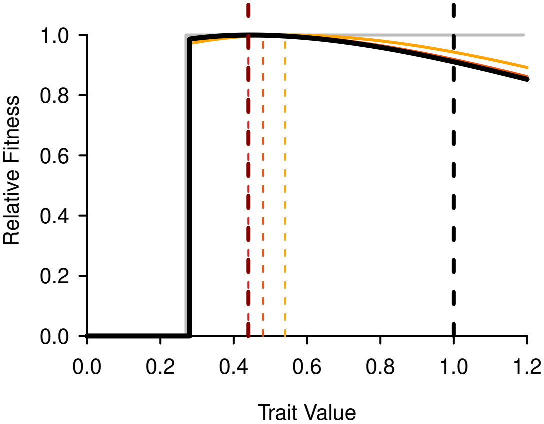


#### Results summary

**Mean:** 0.9066

**Median:** 0.83

**Optimum of** $W_R^1(x) = 0.54$

**Optimum of** $W_R^2(x) = 0.48$

**Optimum of** $W_R^3(x) = 0.46$

**Optimum of** $W_R(x) = 0.44$

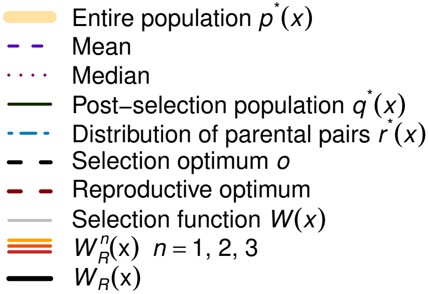

# GP–log   GFF selection   $\sigma_{\text{log}} = 0.7$   $\sigma_{\text{sel}} = 0.5$   $o = 1$

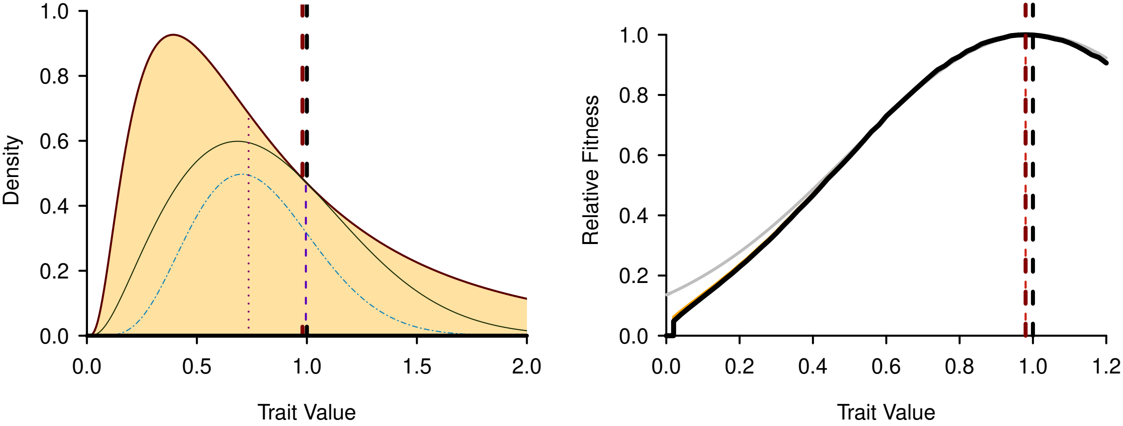


#### Results summary

**Mean:** 0.9954

**Median:** 0.7351

**Optimum of** $W_R^1(x) = 0.98$

**Optimum of** $W_R^2(x) = 0.98$

**Optimum of** $W_R^3(x) = 0.98$

**Optimum of** $W_R(x) = 0.98$

### GP−log Soft selection $\sigma_{\log} = 0.7$ $m = 0.5$ $o = 1$

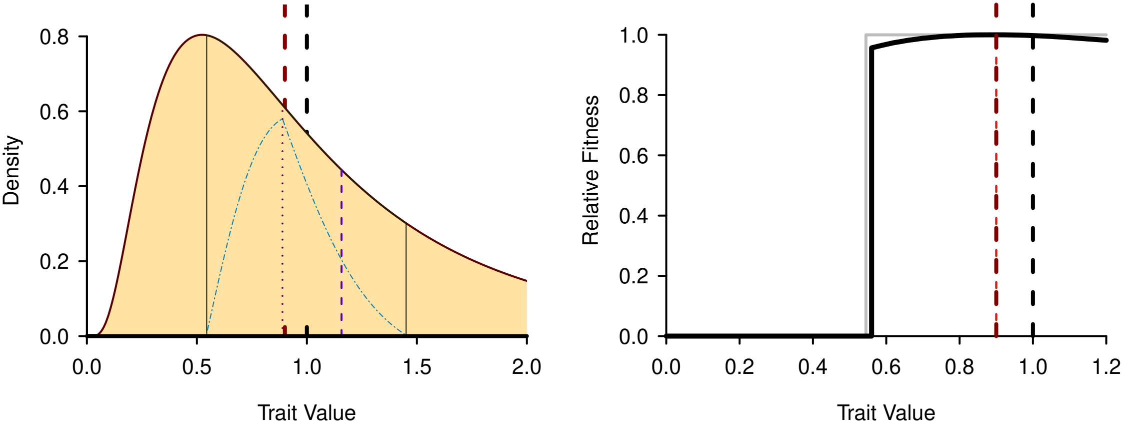


#### Results summary

**Mean:** 1.1575

**Median:** 0.8889

**Optimum of** $W_R^1(x) = 0.9$

**Optimum of** $W_R^2(x) = 0.9$

**Optimum of** $W_R^3(x) = 0.9$

**Optimum of** $W_R(x) = 0.9$

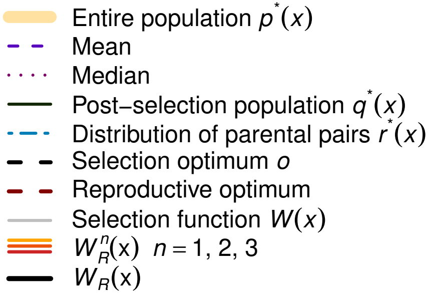

### MPV lognormal  GFF selection  $\zeta = 0.7$  $\sigma_{sel} = 0.5$  $o = 1$

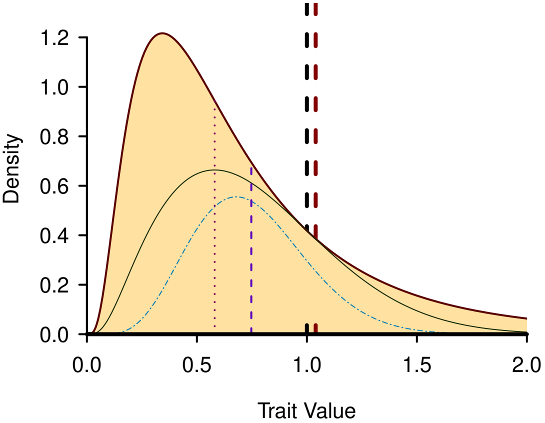


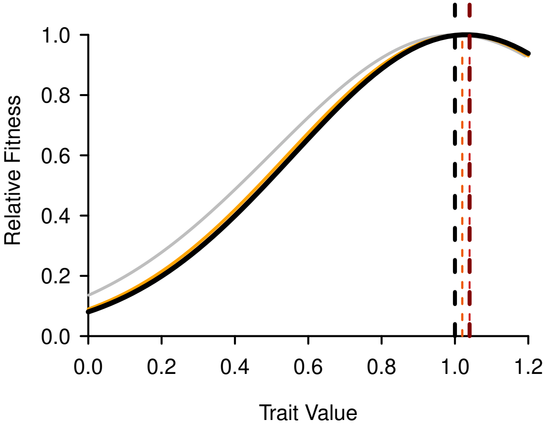


#### Results summary

**Mean:** 0.7473

**Median:** 0.581

**Optimum of** $W_R^1(x) = 1.02$

**Optimum of** $W_R^2(x) = 1.02$

**Optimum of** $W_R^3(x) = 1.02$

**Optimum of** $W_R(x) = 1.04$

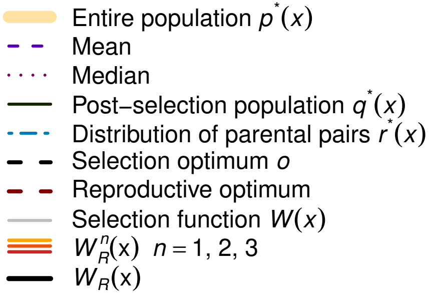

# MPV lognormal   Soft selection   $\zeta = 0.7$   $m = 0.5$   $o = 1$

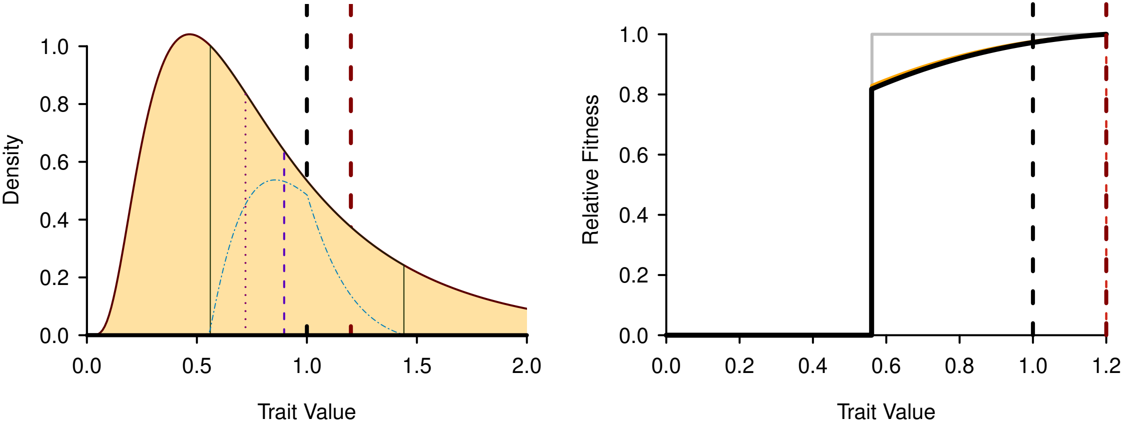


#### Results summary

**Mean:** 0.8968

**Median:** 0.721

**Optimum of** $W_R^1(x) = 1.2$

**Optimum of** $W_R^2(x) = 1.2$

**Optimum of** $W_R^3(x) = 1.2$

**Optimum of** $W_R(x) = 1.2$

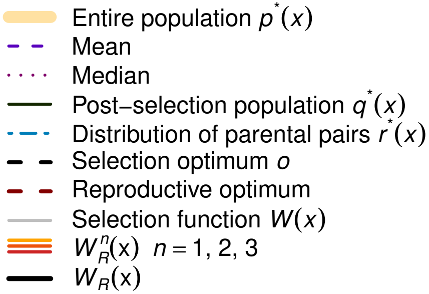

### MPV normal  GFF selection  $\zeta = 0.7$  $\sigma_{\text{sel}} = 0.5$  $o = 1$

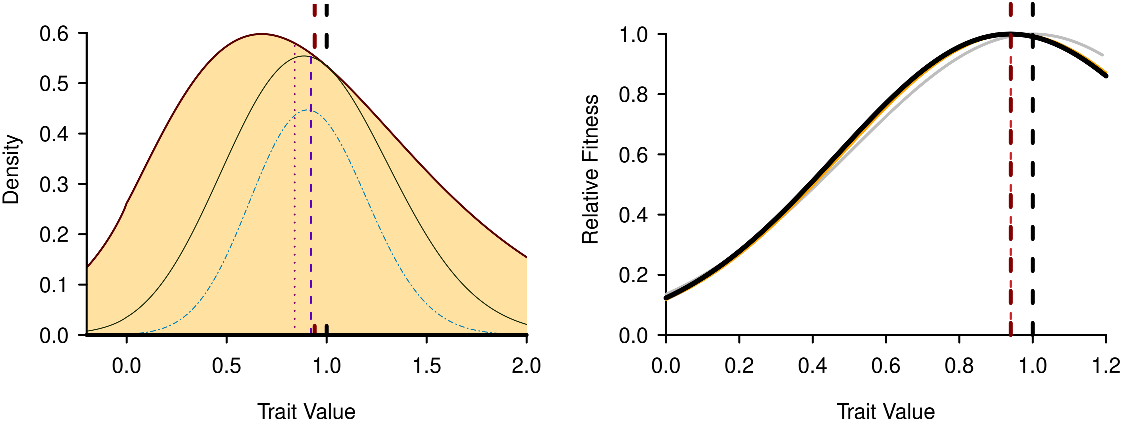


#### Results summary

**Mean:** 0.9213

**Median:** 0.84

**Optimum of** $W_R^1(x) = 0.94$

**Optimum of** $W_R^2(x) = 0.94$

**Optimum of** $W_R^3(x) = 0.94$

**Optimum of** $W_R(x) = 0.94$

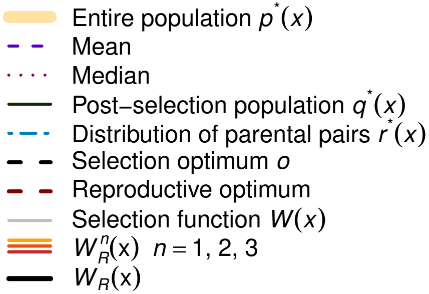

### MPV normal  Soft selection  $\zeta = 0.7$  $m = 0.5$  $o = 1$

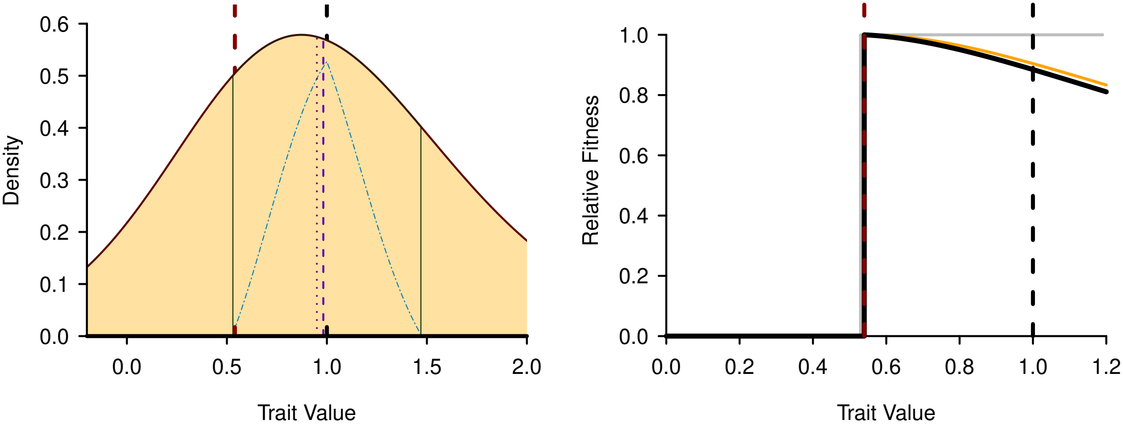


#### Results summary

**Mean:** 0.9822

**Median:** 0.95

**Optimum of** $W_R^1(x) = 0.54$

**Optimum of** $W_R^2(x) = 0.54$

**Optimum of** $W_R^3(x) = 0.54$

**Optimum of** $W_R(x) = 0.54$

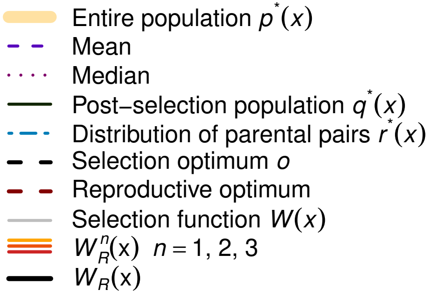

### GP−log GFF selection $\sigma_{\log} = 0.7$ $\sigma_{\text{sel}} = 0.7$ $o = 1$

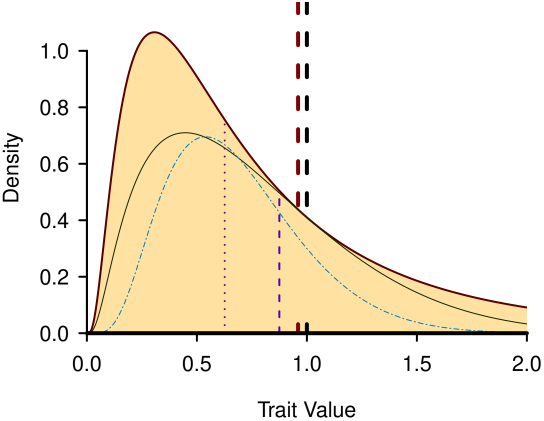


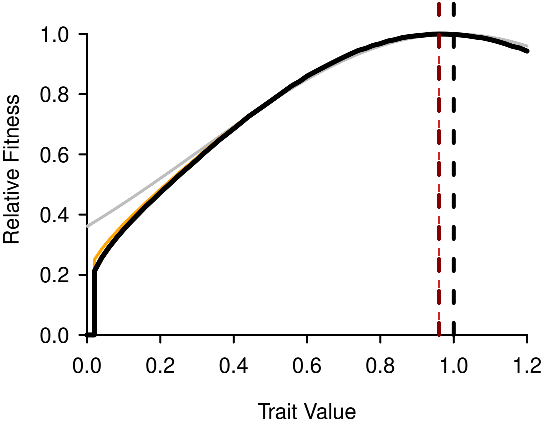


#### Results summary

**Mean:** 0.8748

**Median:** 0.6264

**Optimum of** $W_R^1(x) = 0.96$

**Optimum of** $W_R^2(x) = 0.96$

**Optimum of** $W_R^3(x) = 0.96$

**Optimum of** $W_R(x) = 0.96$

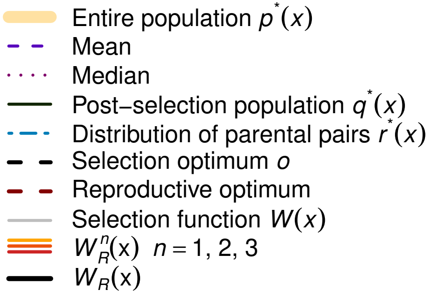

# GP−log    Soft selection    $\sigma_{\log} = 0.7$    $m = 0.7$    $o = 1$

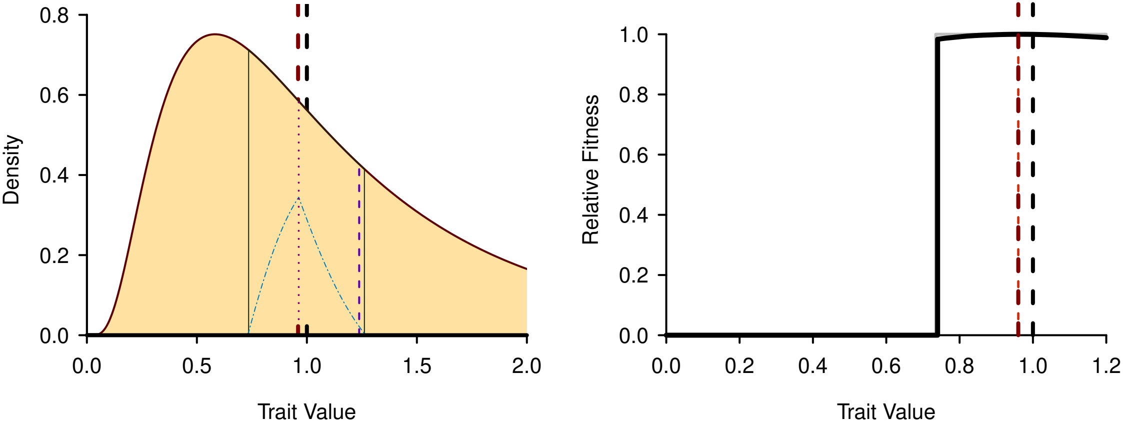



#### Results summary

**Mean:** 1.2377

**Median:** 0.9629

**Optimum of** $W_R^1(x) = 0.96$

**Optimum of** $W_R^2(x) = 0.96$

**Optimum of** $W_R^3(x) = 0.96$

**Optimum of** $W_R(x) = 0.96$

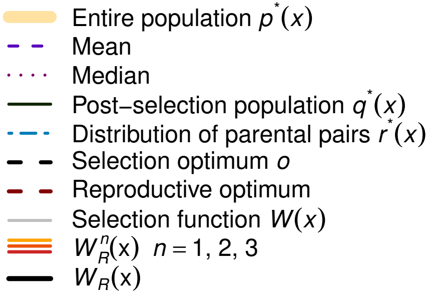

### MPV lognormal  GFF selection  $\zeta = 0.7$  $\sigma_{\text{sel}} = 0.7$  $o = 1$

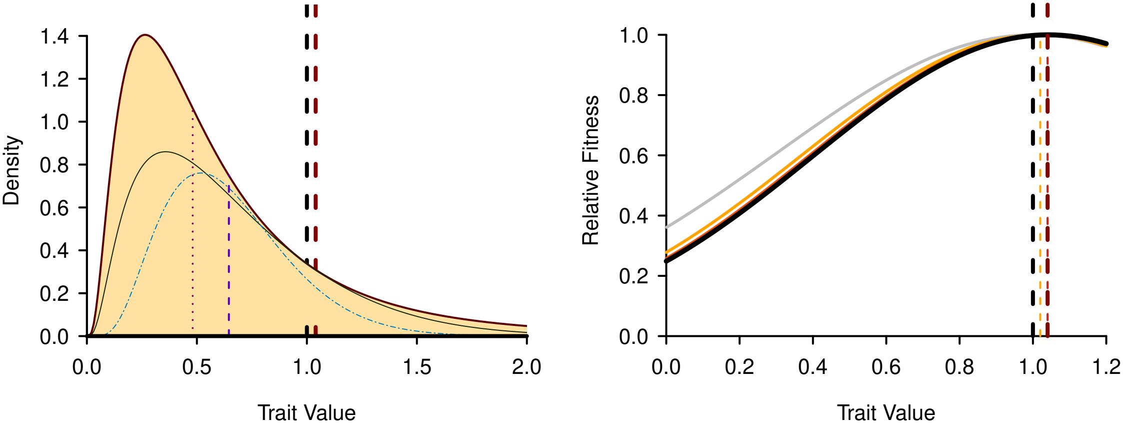


Entire population $p^*(x)$
Mean
Median
Post–selection population $q^*(x)$
Distribution of parental pairs $r^*(x)$
Selection optimum $o$
Reproductive optimum
Selection function $W(x)$
$W_R^n(\text{x})$  $n = 1, 2, 3$
$W_R(\text{x})$

#### Results summary

**Mean:** 0.6454

**Median:** 0.481

**Optimum of** $W_R^1(x) = 1.02$

**Optimum of** $W_R^2(x) = 1.04$

**Optimum of** $W_R^3(x) = 1.04$

**Optimum of** $W_R(x) = 1.04$

# MPV lognormal    Soft selection    $\zeta = 0.7$    $m = 0.7$    $o = 1$

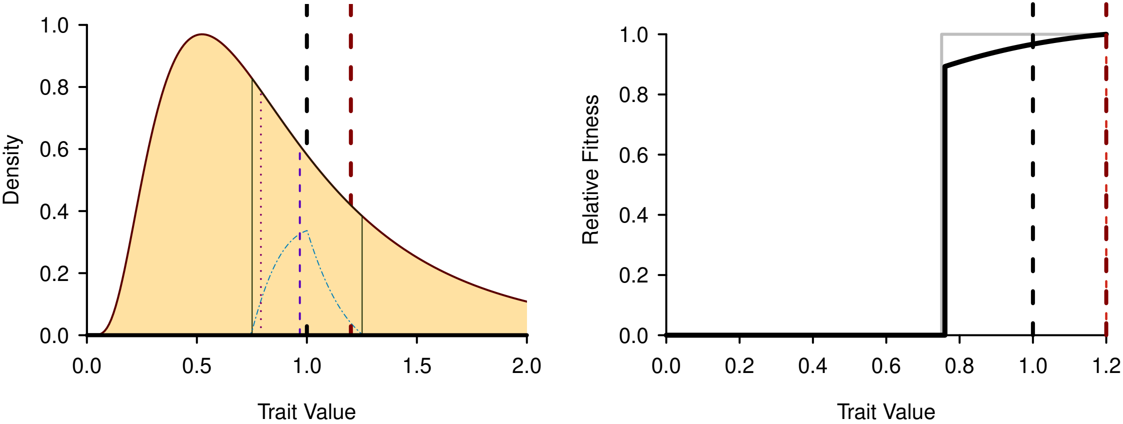


#### Results summary

**Mean:** 0.968

**Median:** 0.791

**Optimum of** $W_R^1(x) = 1.2$

**Optimum of** $W_R^2(x) = 1.2$

**Optimum of** $W_R^3(x) = 1.2$

**Optimum of** $W_R(x) = 1.2$

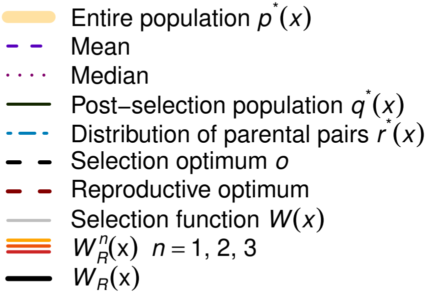

### MPV normal  GFF selection  $\zeta = 0.7$  $\sigma_{sel} = 0.7$  $o = 1$

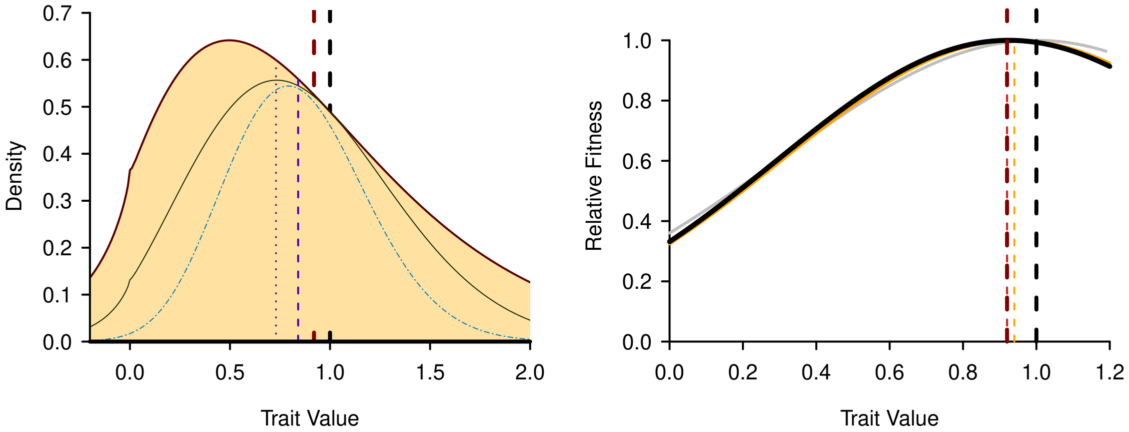


#### Results summary

**Mean:** 0.8406

**Median:** 0.73

**Optimum of** $W_R^1(x) = 0.94$

**Optimum of** $W_R^2(x) = 0.92$

**Optimum of** $W_R^3(x) = 0.92$

**Optimum of** $W_R(x) = 0.92$

# MPV normal    Soft selection    $\zeta = 0.7$    $m = 0.7$    $o = 1$

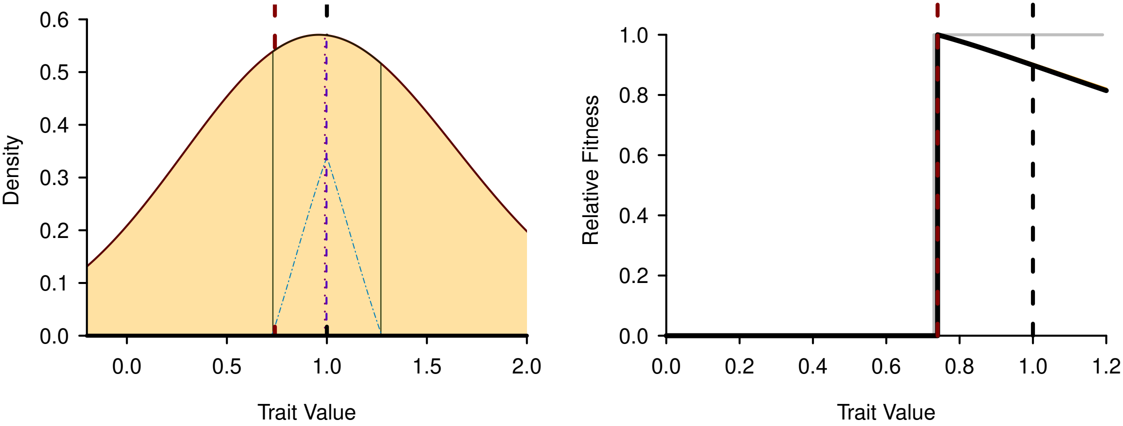


#### Results summary

**Mean:** 0.998

**Median:** 0.99

**Optimum of** $W_R^1(x) = 0.74$

**Optimum of** $W_R^2(x) = 0.74$

**Optimum of** $W_R^3(x) = 0.74$

**Optimum of** $W_R(x) = 0.74$

# GP–log   GFF selection   $\sigma_{\text{log}} = 0.7$   $\sigma_{\text{sel}} = 0.9$   $o = 1$

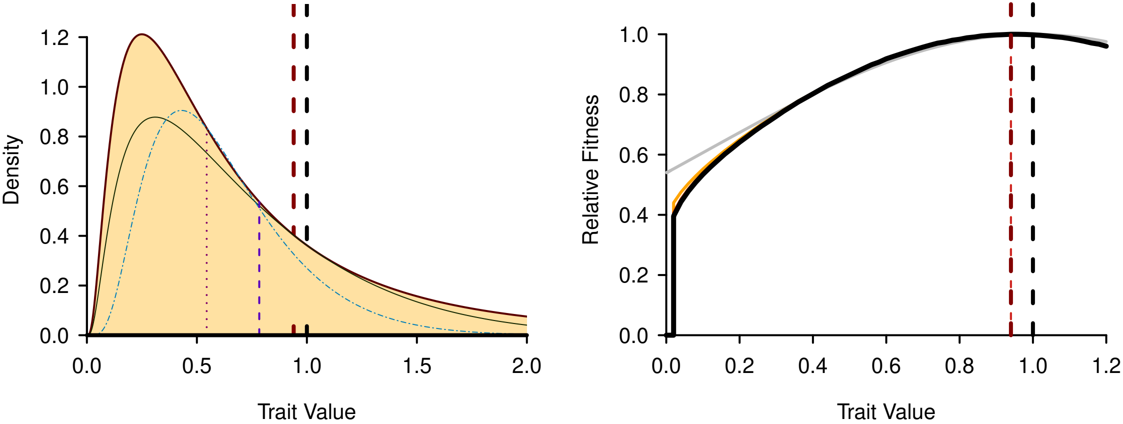


#### Results summary

**Mean:** 0.7835

**Median:** 0.5446

**Optimum of** $W_R^1(x) = 0.94$

**Optimum of** $W_R^2(x) = 0.94$

**Optimum of** $W_R^3(x) = 0.94$

**Optimum of** $W_R(x) = 0.94$

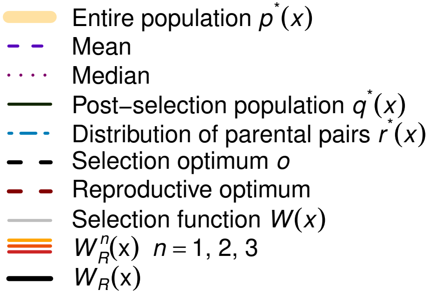

# GP−log    Soft selection    $\sigma_{\log} = 0.7$    $m = 0.9$    $o = 1$

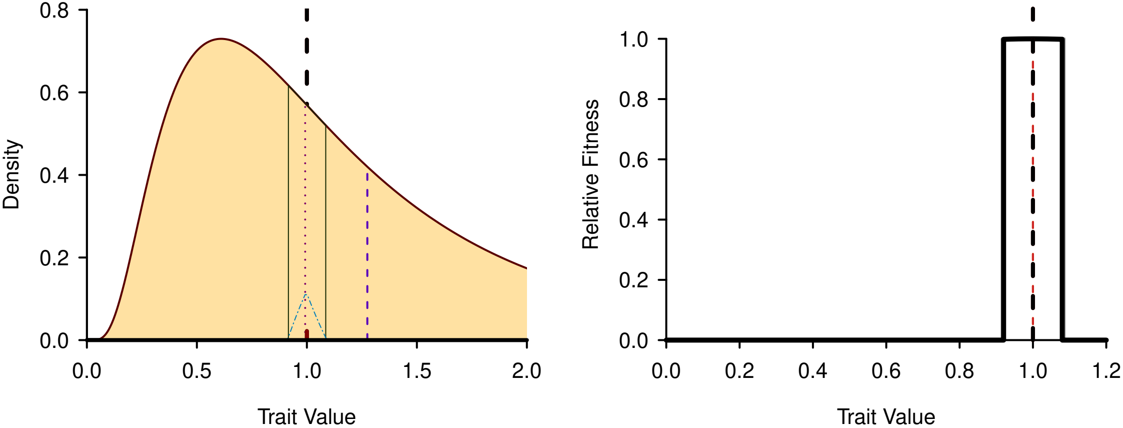


#### Results summary

**Mean:** 1.2748

**Median:** 0.9923

**Optimum of** $W_R^1(x) = 1$

**Optimum of** $W_R^2(x) = 1$

**Optimum of** $W_R^3(x) = 1$

**Optimum of** $W_R(x) = 1$

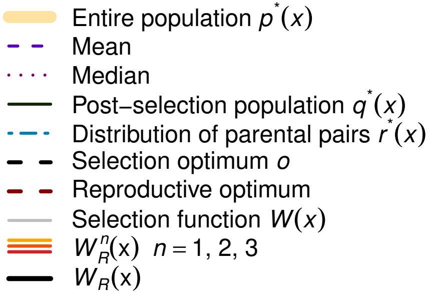

### MPV lognormal  GFF selection  $\zeta = 0.7$  $\sigma_{sel} = 0.9$  $o = 1$

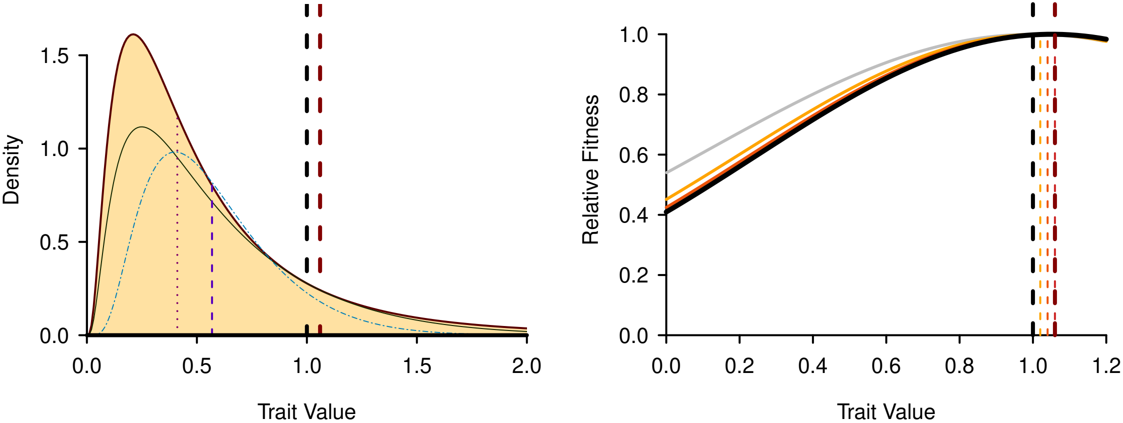



#### Results summary

**Mean:** 0.5689

**Median:** 0.411

**Optimum of** $W_R^1(x) = 1.02$

**Optimum of** $W_R^2(x) = 1.04$

**Optimum of** $W_R^3(x) = 1.04$

**Optimum of** $W_R(x) = 1.06$

### MPV lognormal Soft selection $\zeta = 0.7$ $m = 0.9$ $o = 1$

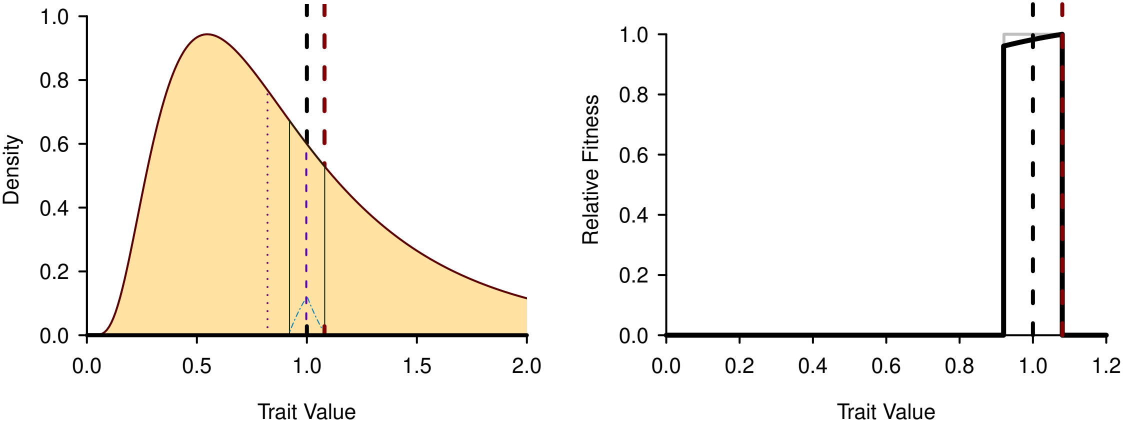


#### Results summary

**Mean:** 0.9974

**Median:** 0.821

**Optimum of** $W_R^1(x) = 1.08$

**Optimum of** $W_R^2(x) = 1.08$

**Optimum of** $W_R^3(x) = 1.08$

**Optimum of** $W_R(x) = 1.08$

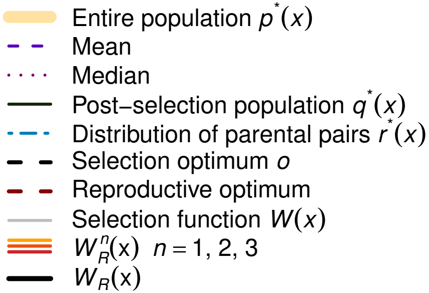

### MPV normal  GFF selection  $\zeta = 0.7$  $\sigma_{sel} = 0.9$  $o = 1$

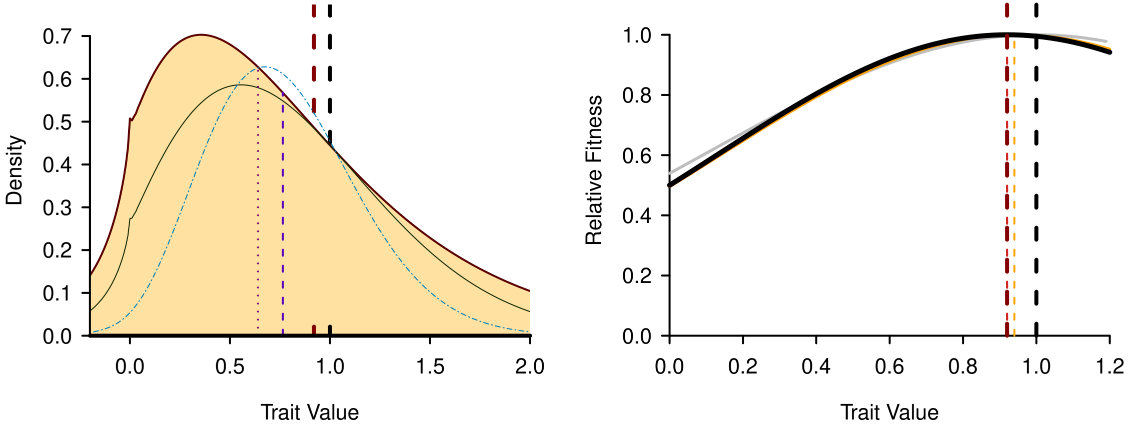


#### Results summary

**Mean:** 0.7642

**Median:** 0.64

**Optimum of** $W_R^1(x) = 0.94$

**Optimum of** $W_R^2(x) = 0.92$

**Optimum of** $W_R^3(x) = 0.92$

**Optimum of** $W_R(x) = 0.92$

# MPV normal    Soft selection    $\zeta = 0.7$    $m = 0.9$    $o = 1$

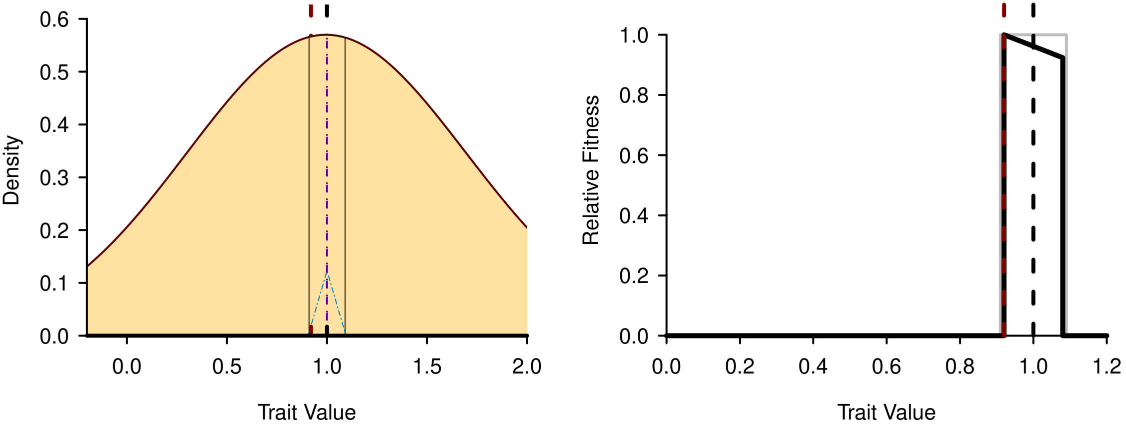


#### Results summary

**Mean:** 1

**Median:** 1

**Optimum of** $W_R^1(x) = 0.92$

**Optimum of** $W_R^2(x) = 0.92$

**Optimum of** $W_R^3(x) = 0.92$

**Optimum of** $W_R(x) = 0.92$

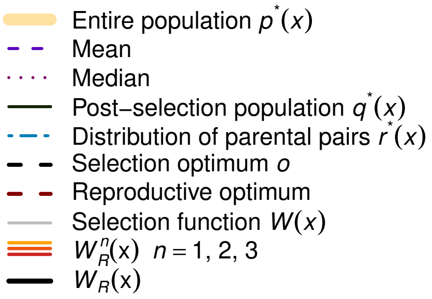

### GP–log  GFF selection  $\sigma_{\log} = 0.9$  $\sigma_{sel} = 0.1$  $o = 1$

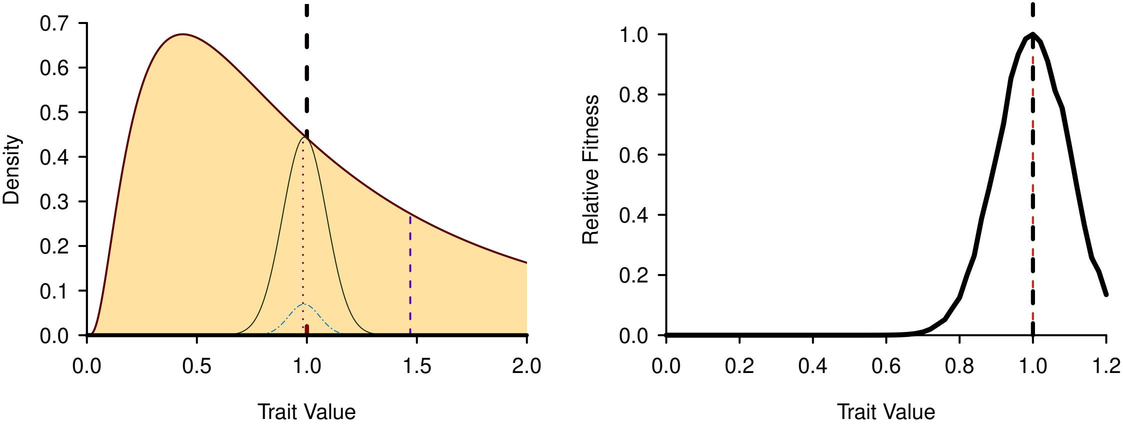


#### Results summary

**Mean:** 1.47

**Median:** 0.9824

**Optimum of** $W_R^1(x) = 1$

**Optimum of** $W_R^2(x) = 1$

**Optimum of** $W_R^3(x) = 1$

**Optimum of** $W_R(x) = 1$

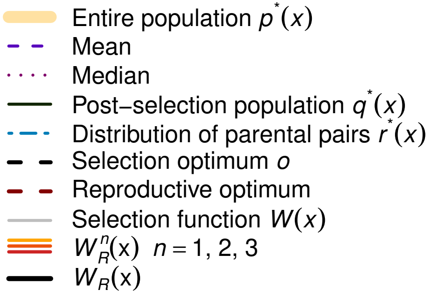

# GP–log   Soft selection   $\sigma_{\log} = 0.9$   $m = 0.1$   $o = 1$

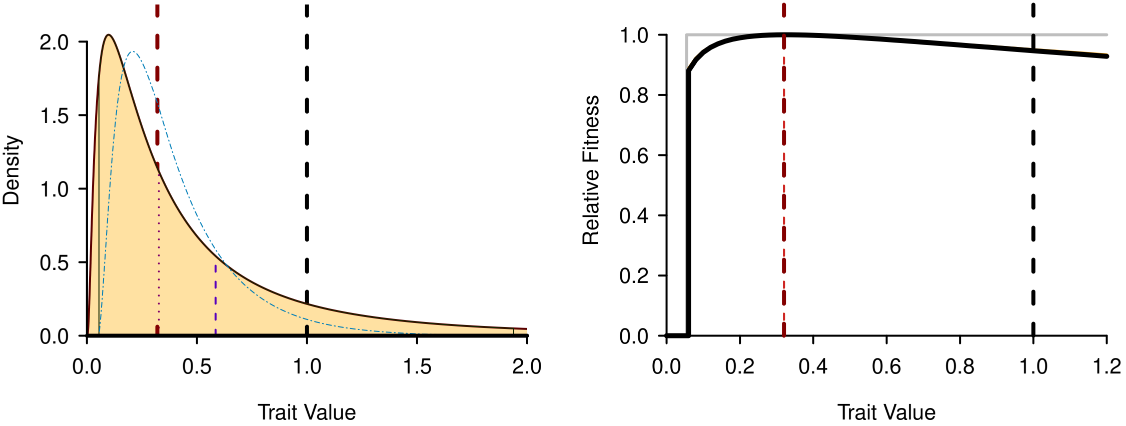


#### Results summary

**Mean:** 0.5844

**Median:** 0.327

**Optimum of** $W_R^1(x) = 0.32$

**Optimum of** $W_R^2(x) = 0.32$

**Optimum of** $W_R^3(x) = 0.32$

**Optimum of** $W_R(x) = 0.32$

# MPV lognormal   GFF selection   $\zeta = 0.9$   $\sigma_{sel} = 0.1$   $o = 1$

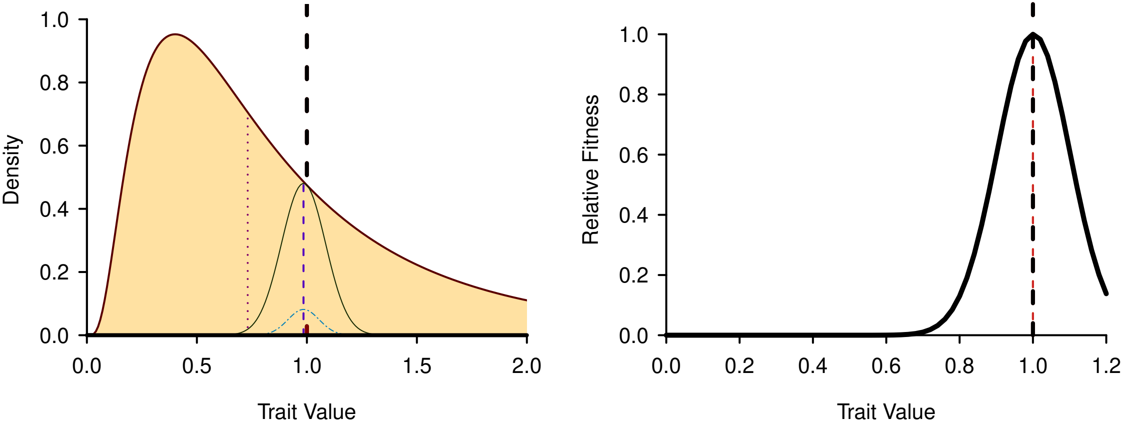


#### Results summary

**Mean:** 0.9847

**Median:** 0.731

**Optimum of** $W_R^1(x) = 1$

**Optimum of** $W_R^2(x) = 1$

**Optimum of** $W_R^3(x) = 1$

**Optimum of** $W_R(x) = 1$

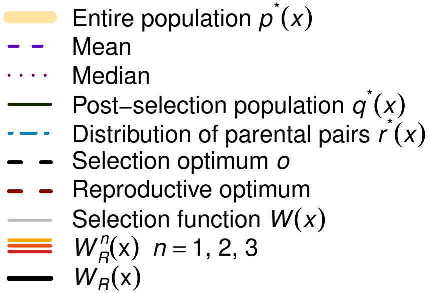

# MPV lognormal   Soft selection   $\zeta = 0.9$   $m = 0.1$   $o = 1$

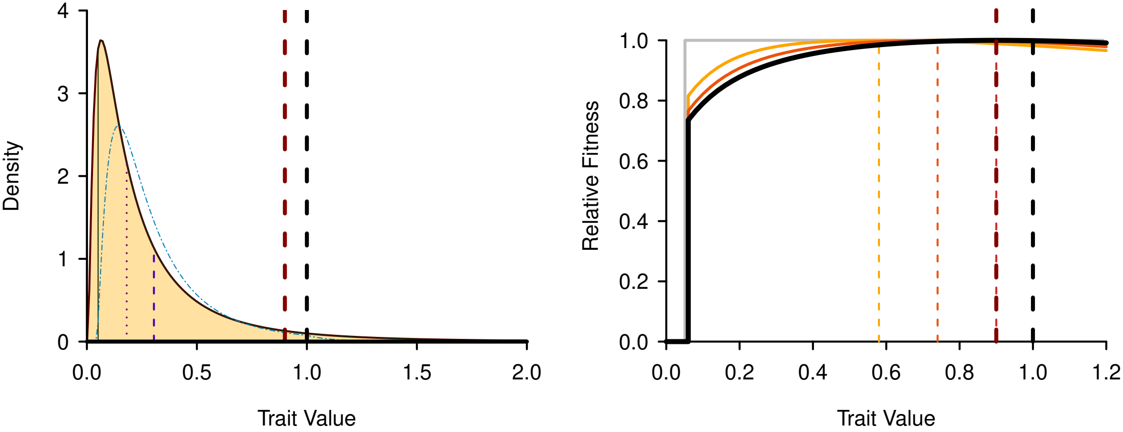


#### Results summary

**Mean:** 0.3047

**Median:** 0.181

**Optimum of** $W_R^1(x) = 0.58$

**Optimum of** $W_R^2(x) = 0.74$

**Optimum of** $W_R^3(x) = 0.84$

**Optimum of** $W_R(x) = 0.9$

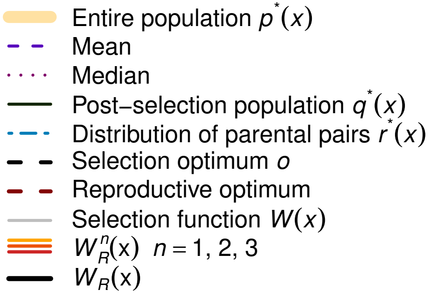

### MPV normal  GFF selection  $\zeta = 0.9$  $\sigma_{sel} = 0.1$  $o = 1$

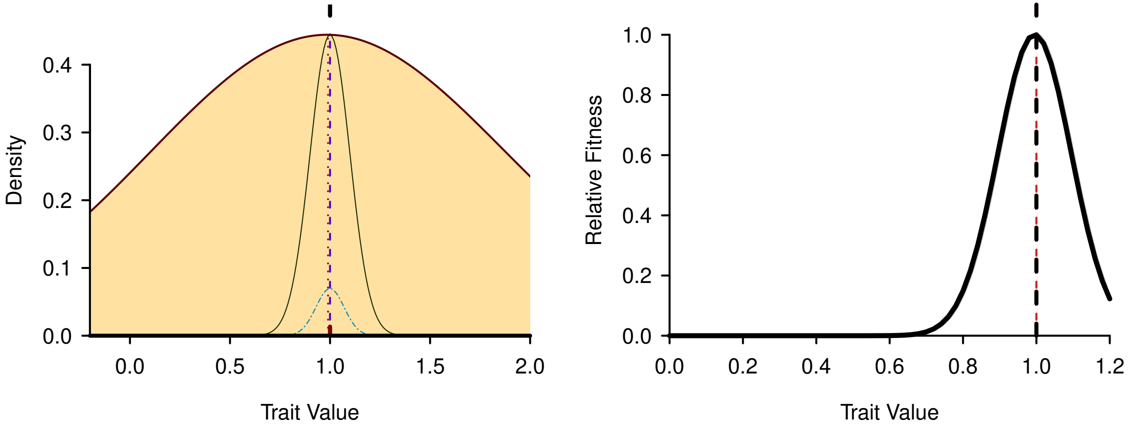



#### Results summary

**Mean:** 0.9998

**Median:** 0.99

**Optimum of** $W_R^1(x) = 1$

**Optimum of** $W_R^2(x) = 1$

**Optimum of** $W_R^3(x) = 1$

**Optimum of** $W_R(x) = 1$

### MPV normal Soft selection $\zeta = 0.9$ $m = 0.1$ $o = 1$

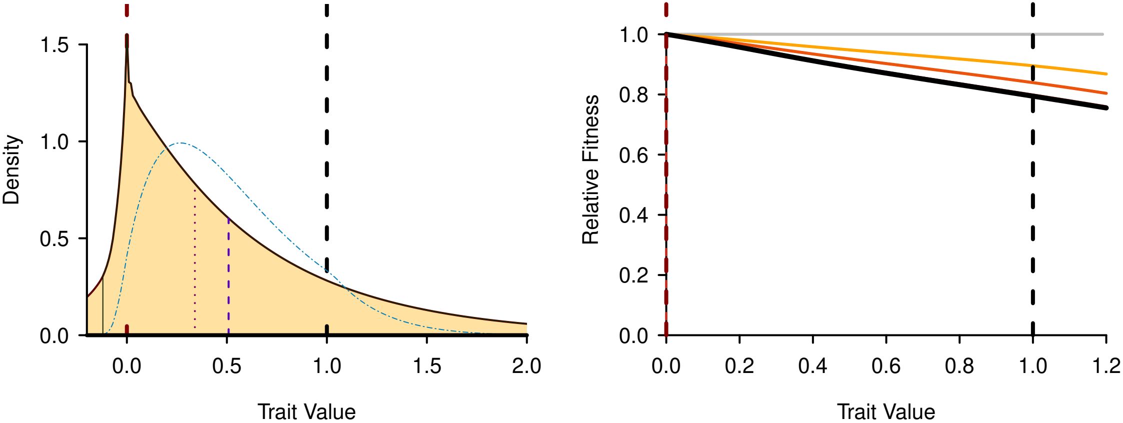


#### Results summary

**Mean:** 0.5086

**Median:** 0.34

**Optimum of** $W_R^1(x) = 0$

**Optimum of** $W_R^2(x) = 0$

**Optimum of** $W_R^3(x) = 0$

**Optimum of** $W_R(x) = 0$

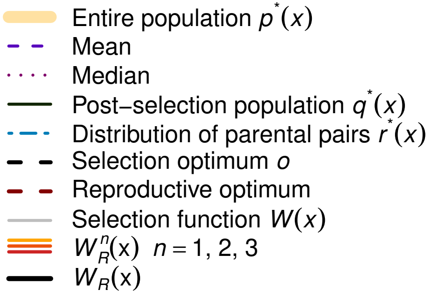

### GP–log GFF selection $\sigma_{\log} = 0.9$ $\sigma_{\text{sel}} = 0.3$ $o = 1$

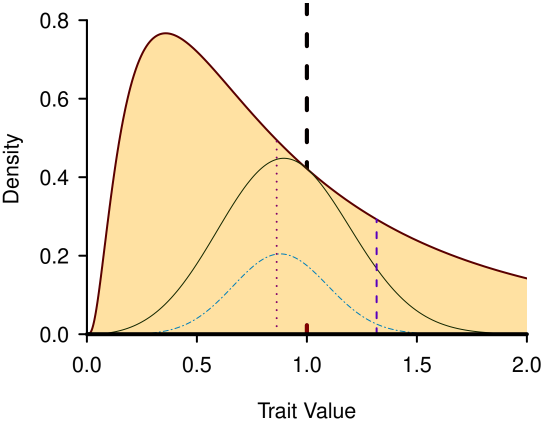


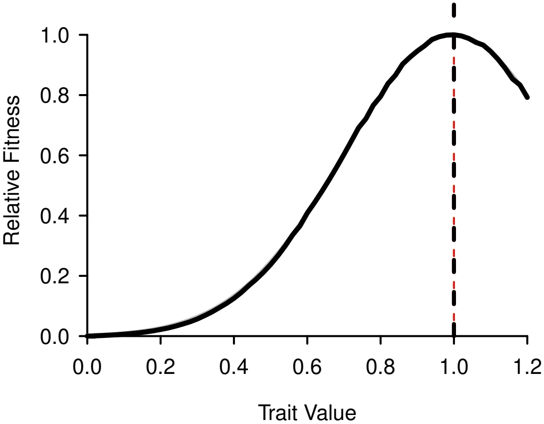


#### Results summary

**Mean:** 1.3169

**Median:** 0.8626

**Optimum of** $W_R^1(x) = 1$

**Optimum of** $W_R^2(x) = 1$

**Optimum of** $W_R^3(x) = 1$

**Optimum of** $W_R(x) = 1$

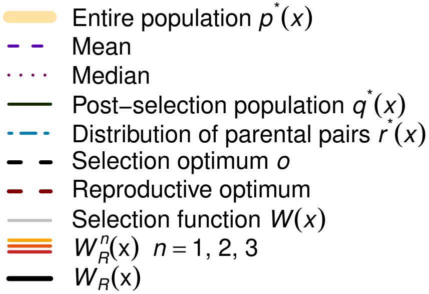

# GP–log   Soft selection   $\sigma_{\log} = 0.9$   $m = 0.3$   $o = 1$

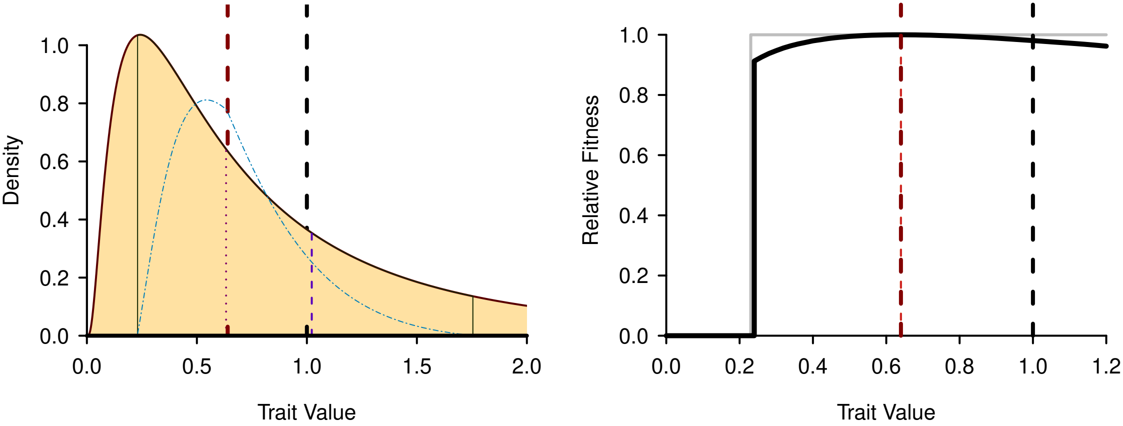


#### Results summary

**Mean:** 1.0221

**Median:** 0.6327

**Optimum of** $W_R^1(x) = 0.64$

**Optimum of** $W_R^2(x) = 0.64$

**Optimum of** $W_R^3(x) = 0.64$

**Optimum of** $W_R(x) = 0.64$

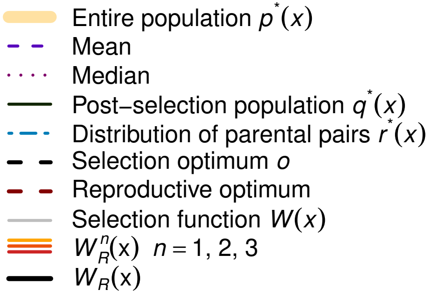

# MPV lognormal   GFF selection   $\zeta = 0.9$   $\sigma_{sel} = 0.3$   $o = 1$

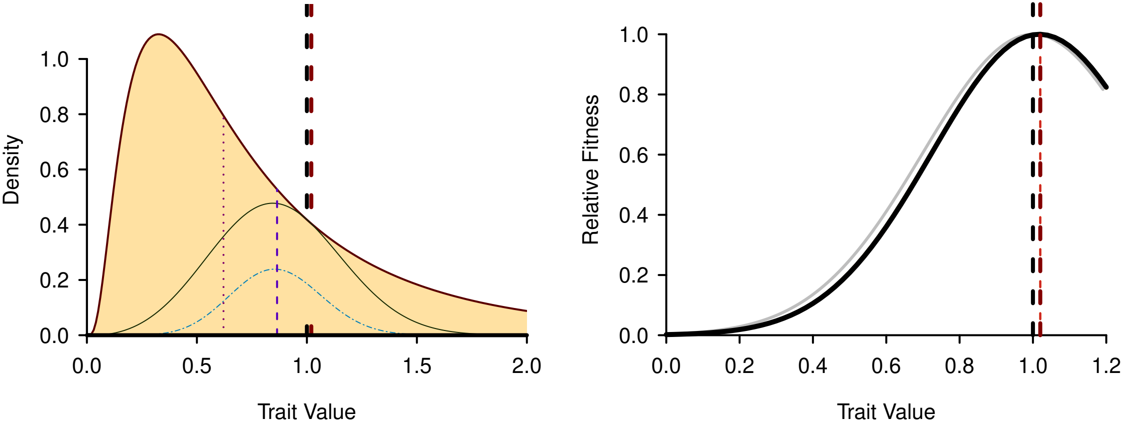



#### Results summary

**Mean:** 0.8645

**Median:** 0.621

**Optimum of** $W_R^1(x) = 1.02$

**Optimum of** $W_R^2(x) = 1.02$

**Optimum of** $W_R^3(x) = 1.02$

**Optimum of** $W_R(x) = 1.02$

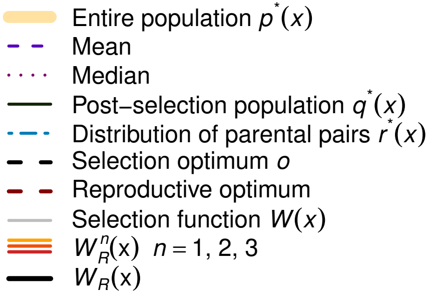

# MPV lognormal    Soft selection    $\zeta = 0.9$    $m = 0.3$    $o = 1$

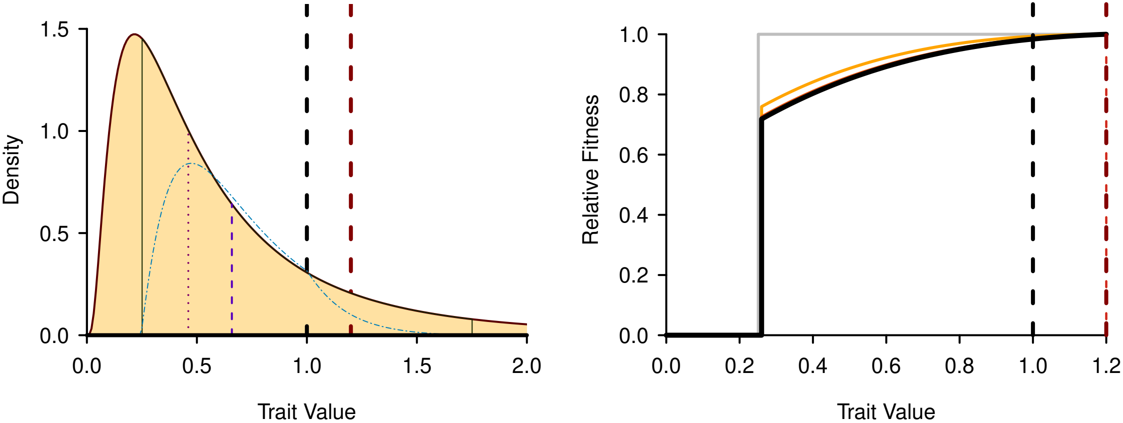



#### Results summary

**Mean:** 0.659

**Median:** 0.461

**Optimum of** $W_R^1(x) = 1.2$

**Optimum of** $W_R^2(x) = 1.2$

**Optimum of** $W_R^3(x) = 1.2$

**Optimum of** $W_R(x) = 1.2$

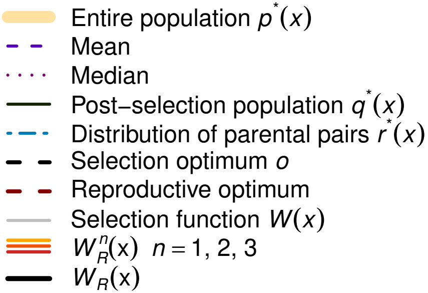

# MPV normal   GFF selection   $\zeta = 0.9$   $\sigma_{sel} = 0.3$   $o = 1$

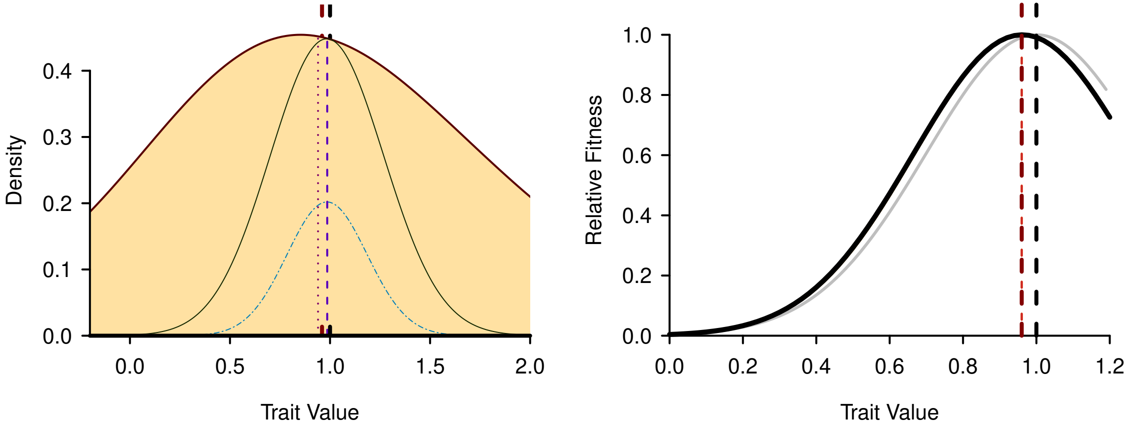



#### Results summary

**Mean:** 0.986

**Median:** 0.94

**Optimum of** $W_R^1(x) = 0.96$

**Optimum of** $W_R^2(x) = 0.96$

**Optimum of** $W_R^3(x) = 0.96$

**Optimum of** $W_R(x) = 0.96$

# MPV normal    Soft selection    $\zeta = 0.9$    $m = 0.3$    $o = 1$

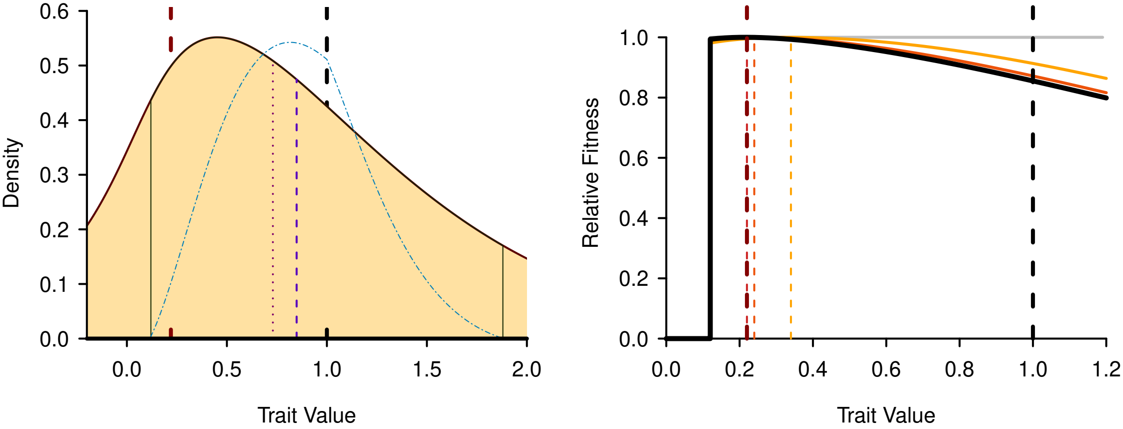



#### Results summary

**Mean:** 0.8488

**Median:** 0.73

**Optimum of** $W_R^1(x) = 0.34$

**Optimum of** $W_R^2(x) = 0.24$

**Optimum of** $W_R^3(x) = 0.22$

**Optimum of** $W_R(x) = 0.22$

# GP–log    GFF selection    $\sigma_{log} = 0.9$    $\sigma_{sel} = 0.5$    $o = 1$

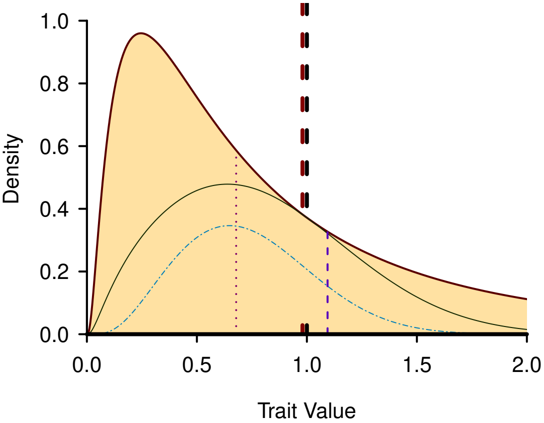


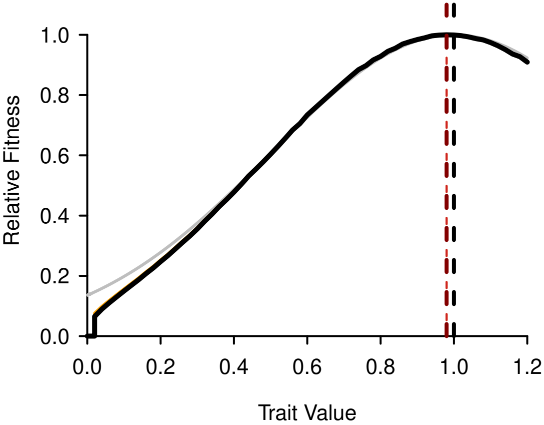


#### Results summary

**Mean:** 1.0941

**Median:** 0.6786

**Optimum of** $W_R^1(x) = 0.98$

**Optimum of** $W_R^2(x) = 0.98$

**Optimum of** $W_R^3(x) = 0.98$

**Optimum of** $W_R(x) = 0.98$

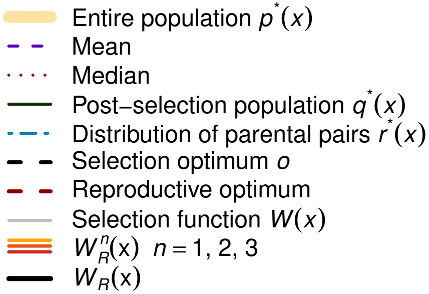

# GP−log   Soft selection   $\sigma_{\log} = 0.9$   $m = 0.5$   $o = 1$

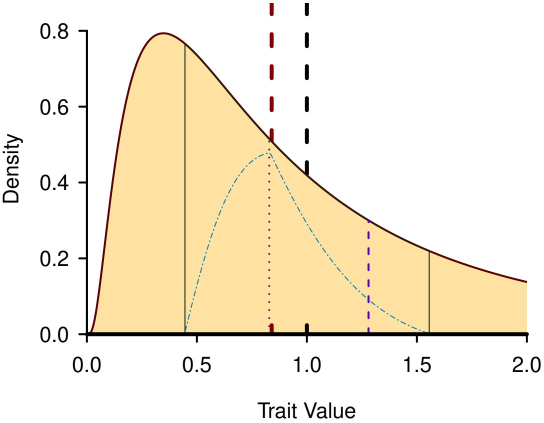


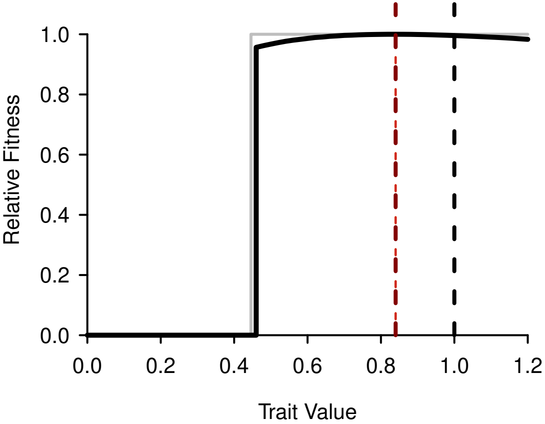


#### Results summary

**Mean:** 1.2802

**Median:** 0.8288

**Optimum of** $W_R^1(x) = 0.84$

**Optimum of** $W_R^2(x) = 0.84$

**Optimum of** $W_R^3(x) = 0.84$

**Optimum of** $W_R(x) = 0.84$

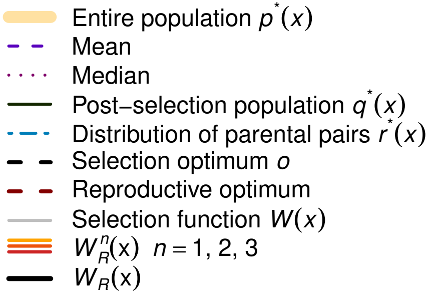

### MPV lognormal GFF selection $\zeta = 0.9$ $\sigma_{sel} = 0.5$ $o = 1$

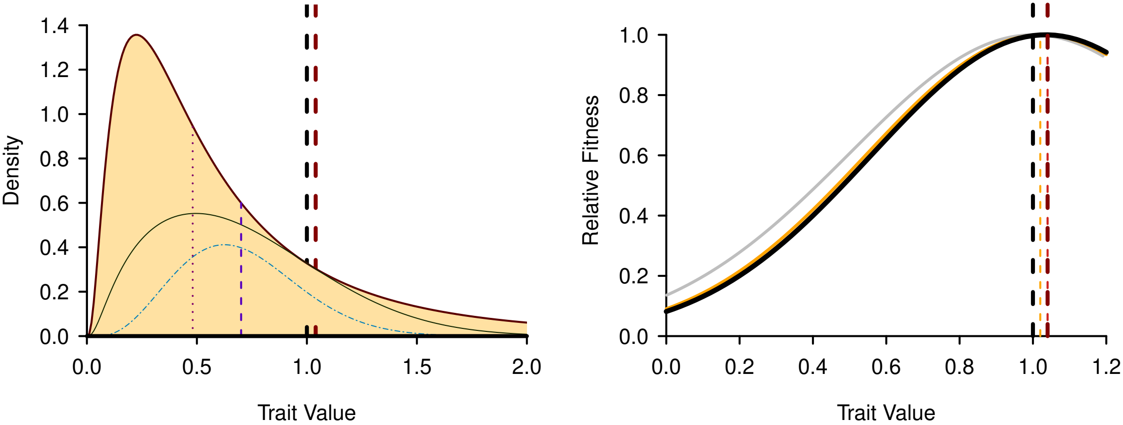



#### Results summary

**Mean:** 0.7011

**Median:** 0.481

**Optimum of** $W_R^1(x) = 1.02$

**Optimum of** $W_R^2(x) = 1.04$

**Optimum of** $W_R^3(x) = 1.04$

**Optimum of** $W_R(x) = 1.04$

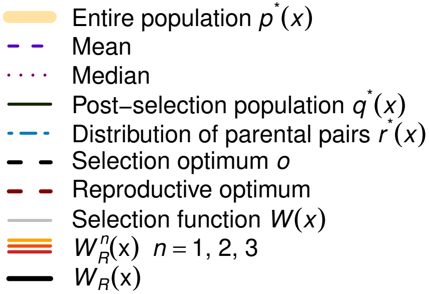

# MPV lognormal   Soft selection   $\zeta = 0.9$   $m = 0.5$   $o = 1$

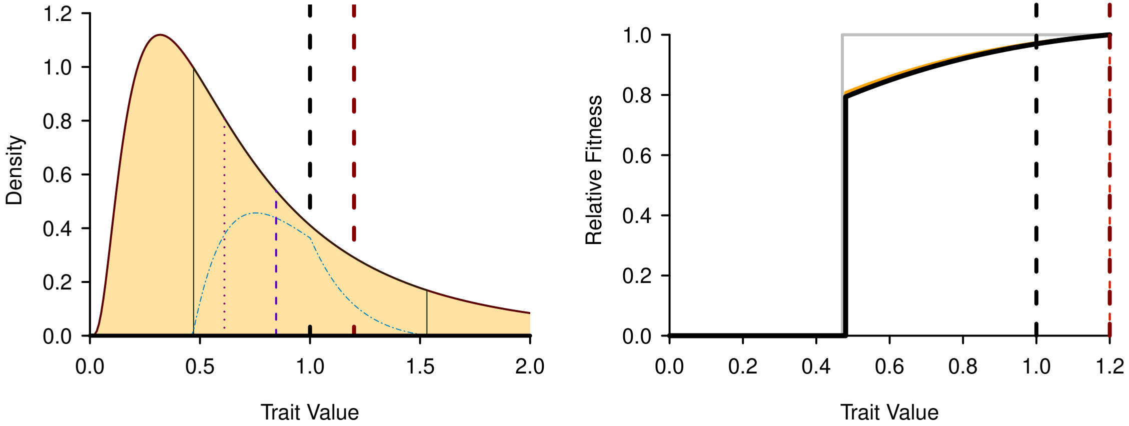


#### Results summary

**Mean:** 0.8461

**Median:** 0.611

**Optimum of** $W_R^1(x) = 1.2$

**Optimum of** $W_R^2(x) = 1.2$

**Optimum of** $W_R^3(x) = 1.2$

**Optimum of** $W_R(x) = 1.2$

### MPV normal  GFF selection  $\zeta = 0.9$  $\sigma_{sel} = 0.5$  $o = 1$

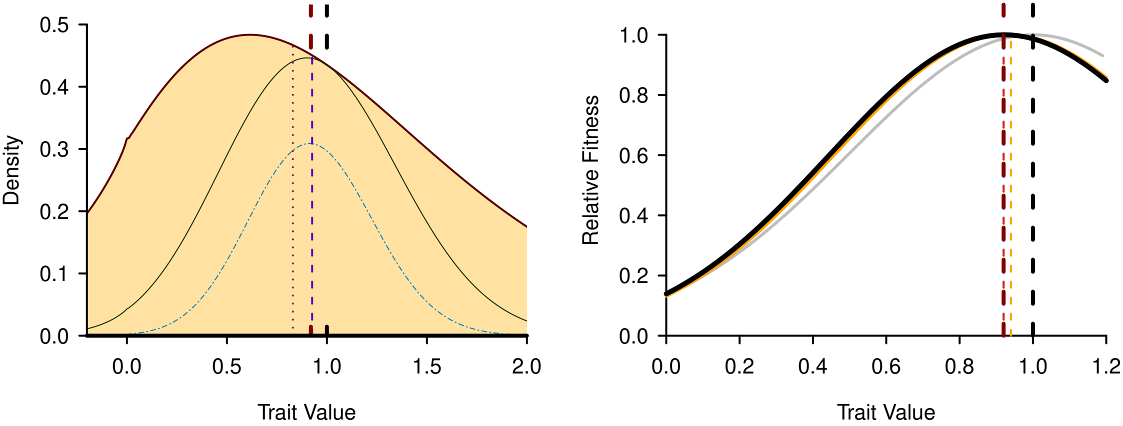


#### Results summary

**Mean:** 0.9263

**Median:** 0.83

**Optimum of** $W_R^1(x) = 0.94$

**Optimum of** $W_R^2(x) = 0.92$

**Optimum of** $W_R^3(x) = 0.92$

**Optimum of** $W_R(x) = 0.92$

### MPV normal  Soft selection  $\zeta = 0.9$  $m = 0.5$  $o = 1$

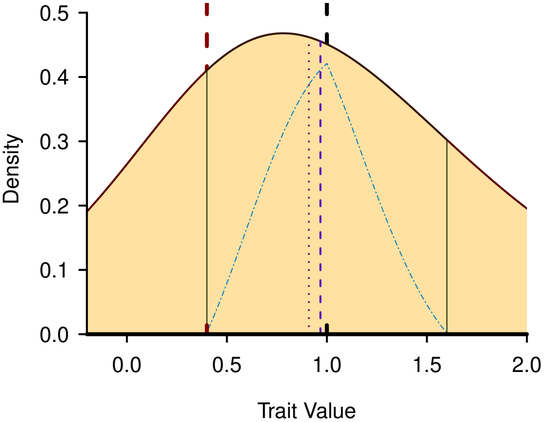


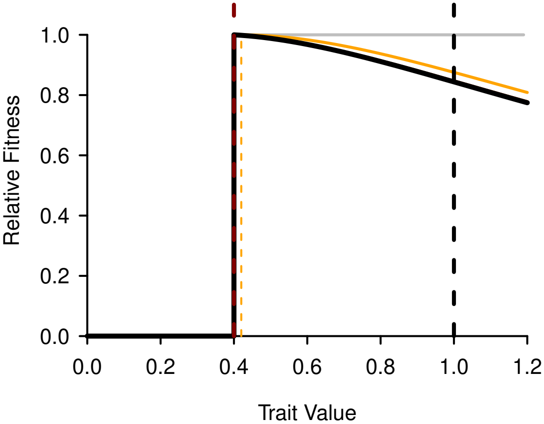


#### Results summary

**Mean:** 0.9677

**Median:** 0.91

**Optimum of** $W_R^1(x) = 0.42$

**Optimum of** $W_R^2(x) = 0.4$

**Optimum of** $W_R^3(x) = 0.4$

**Optimum of** $W_R(x) = 0.4$

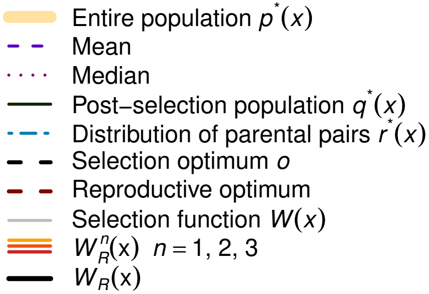

# GP–log    GFF selection    $\sigma_{\text{log}} = 0.9$    $\sigma_{\text{sel}} = 0.7$    $o = 1$

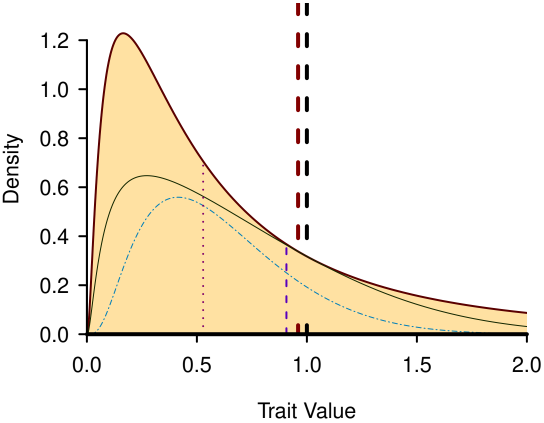


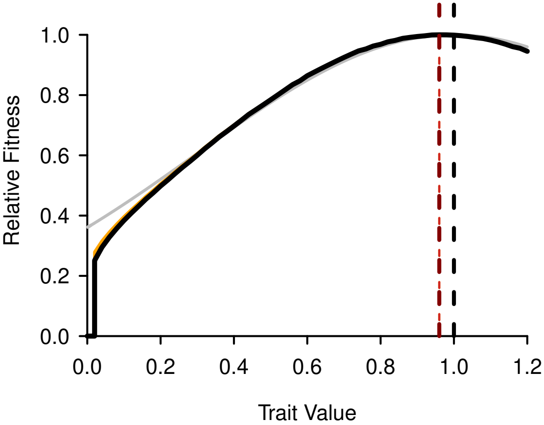


#### Results summary

**Mean:** 0.907

**Median:** 0.5285

**Optimum of** $W_R^1(x) = 0.96$

**Optimum of** $W_R^2(x) = 0.96$

**Optimum of** $W_R^3(x) = 0.96$

**Optimum of** $W_R(x) = 0.96$

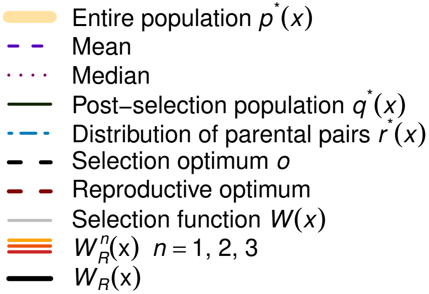

### GP−log Soft selection $\sigma_{\log} = 0.9$ $m = 0.7$ $o = 1$

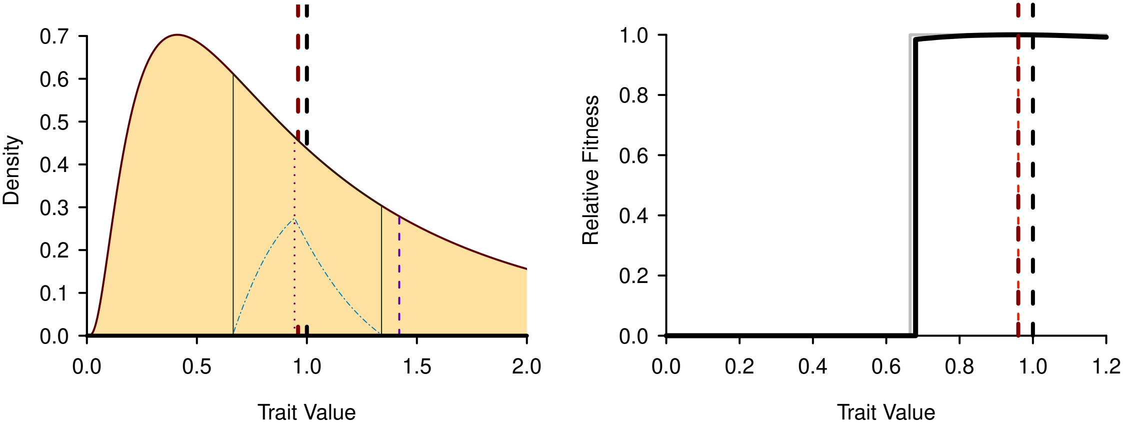


#### Results summary

**Mean:** 1.4199

**Median:** 0.9439

**Optimum of** $W_R^1(x) = 0.96$

**Optimum of** $W_R^2(x) = 0.96$

**Optimum of** $W_R^3(x) = 0.96$

**Optimum of** $W_R(x) = 0.96$

### MPV lognormal  GFF selection  $\zeta = 0.9$  $\sigma_{sel} = 0.7$  $o = 1$

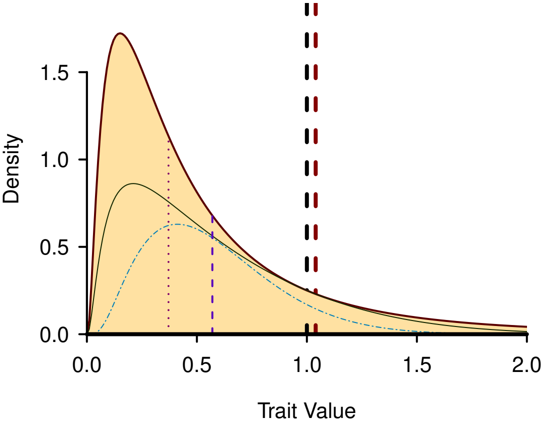


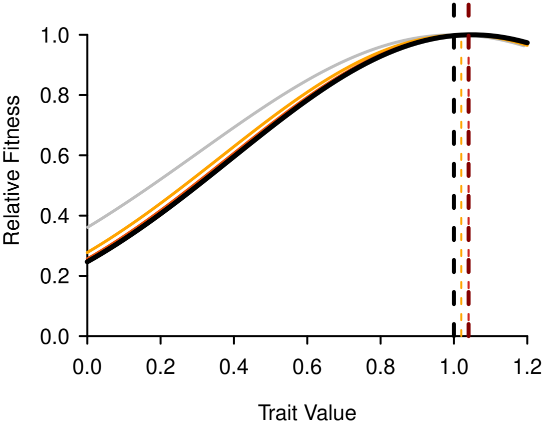


#### Results summary

**Mean:** 0.5702

**Median:** 0.371

**Optimum of** $W_R^1(x) = 1.02$

**Optimum of** $W_R^2(x) = 1.04$

**Optimum of** $W_R^3(x) = 1.04$

**Optimum of** $W_R(x) = 1.04$

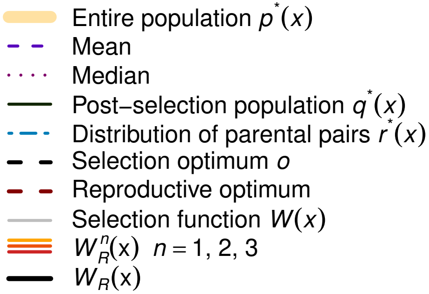

### MPV lognormal Soft selection $\zeta = 0.9$ $m = 0.7$ $o = 1$

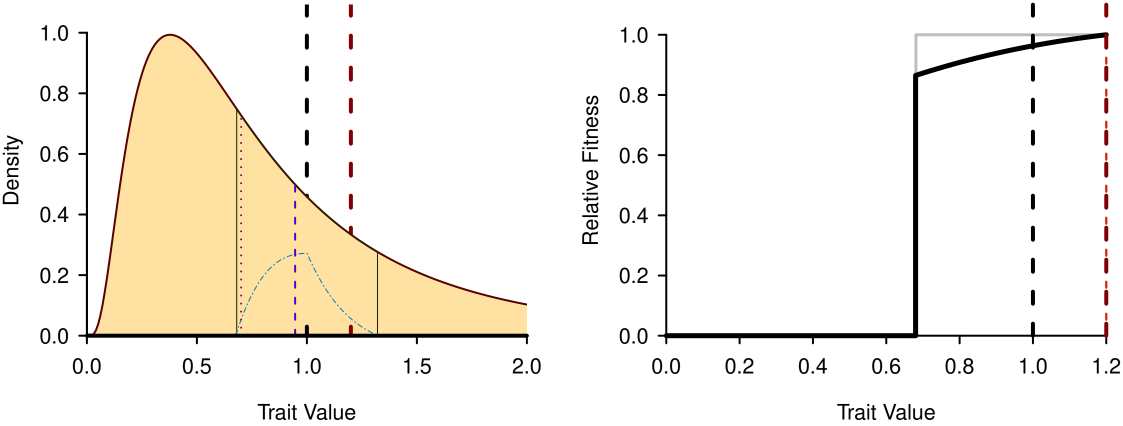



#### Results summary

**Mean:** 0.9466

**Median:** 0.701

**Optimum of** $W_R^1(x) = 1.2$

**Optimum of** $W_R^2(x) = 1.2$

**Optimum of** $W_R^3(x) = 1.2$

**Optimum of** $W_R(x) = 1.2$

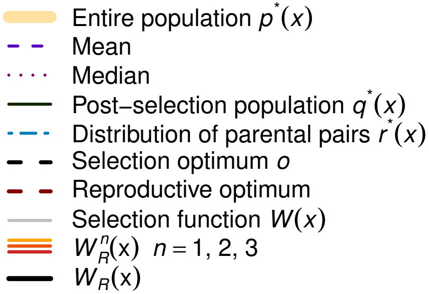

# MPV normal   GFF selection   $\zeta = 0.9$   $\sigma_{sel} = 0.7$   $o = 1$

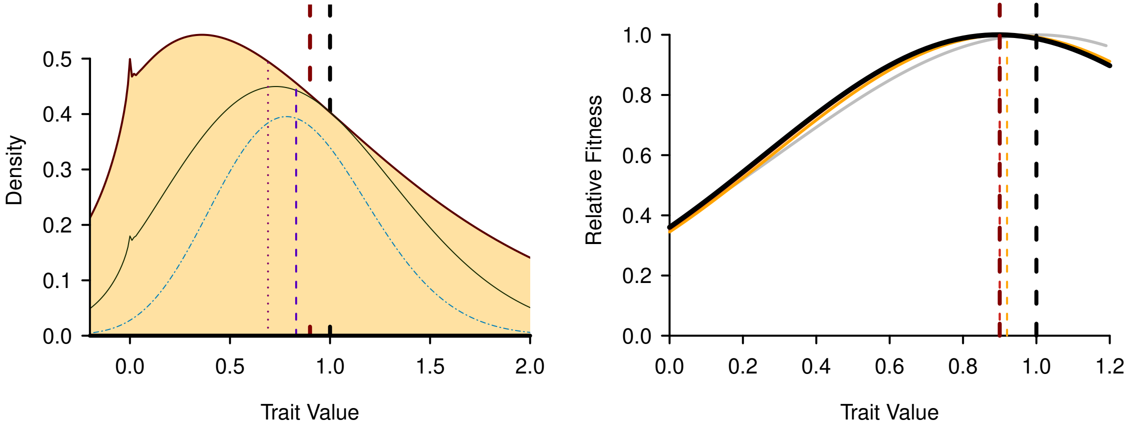


#### Results summary

**Mean:** 0.8306

**Median:** 0.69

**Optimum of** $W_R^1(x) = 0.92$

**Optimum of** $W_R^2(x) = 0.9$

**Optimum of** $W_R^3(x) = 0.9$

**Optimum of** $W_R(x) = 0.9$

# MPV normal   Soft selection   $\zeta = 0.9$   $m = 0.7$   $o = 1$

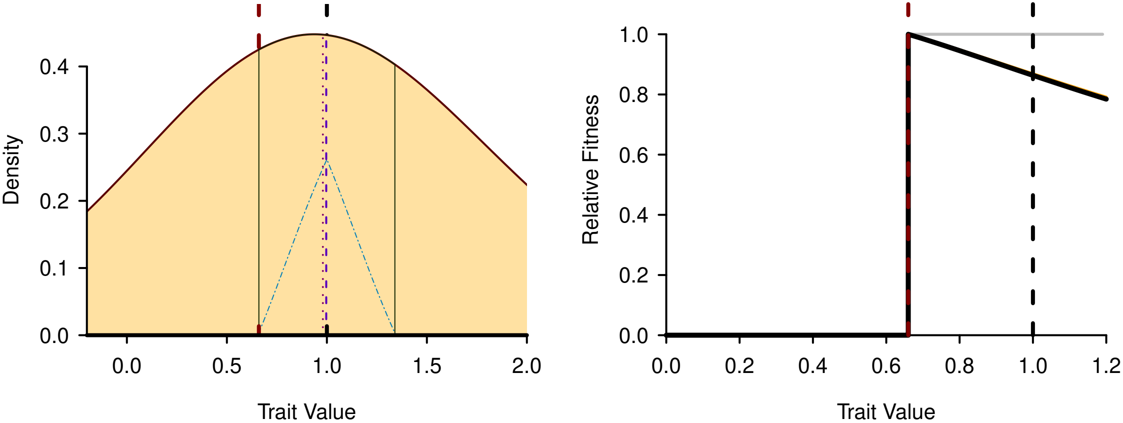


#### Results summary

**Mean:** 0.9969

**Median:** 0.98

**Optimum of** $W_R^1(x) = 0.66$

**Optimum of** $W_R^2(x) = 0.66$

**Optimum of** $W_R^3(x) = 0.66$

**Optimum of** $W_R(x) = 0.66$

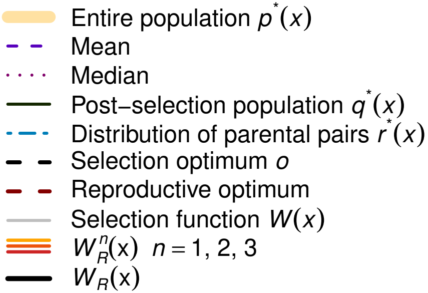

# GP–log   GFF selection   $\sigma_{\log} = 0.9$   $\sigma_{sel} = 0.9$   $o = 1$

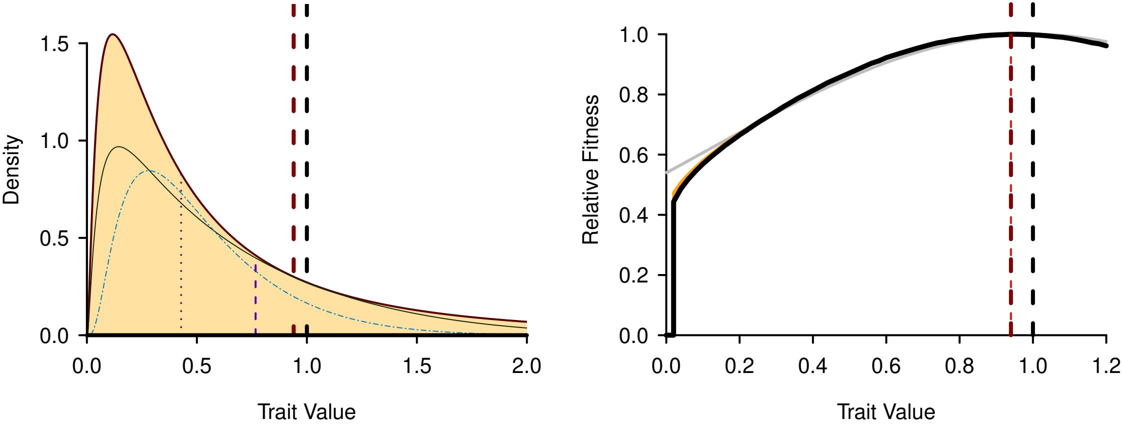


#### Results summary

**Mean:** 0.7669

**Median:** 0.4284

**Optimum of** $W_R^1(x) = 0.94$

**Optimum of** $W_R^2(x) = 0.94$

**Optimum of** $W_R^3(x) = 0.94$

**Optimum of** $W_R(x) = 0.94$

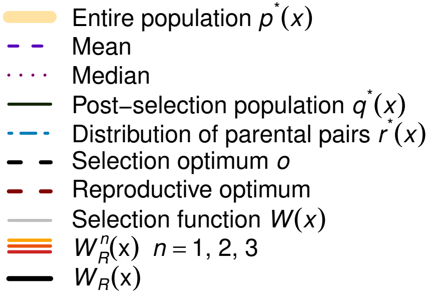

# GP–log    Soft selection    $\sigma_{\log} = 0.9$    $m = 0.9$    $o = 1$

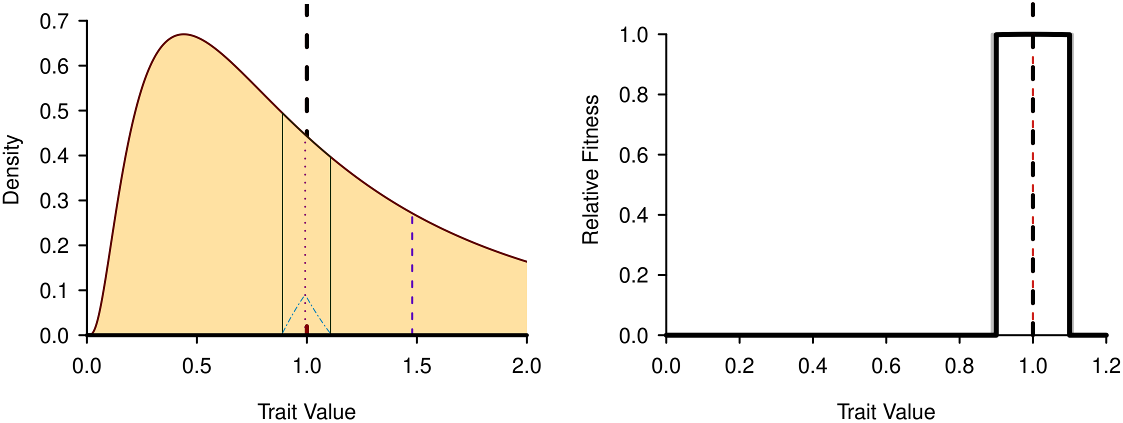


#### Results summary

**Mean:** 1.4789

**Median:** 0.9923

**Optimum of** $W_R^1(x) = 1$

**Optimum of** $W_R^2(x) = 1$

**Optimum of** $W_R^3(x) = 1$

**Optimum of** $W_R(x) = 1$

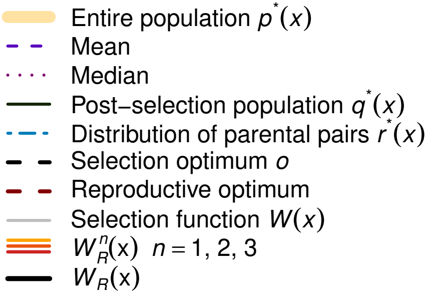

# MPV lognormal   GFF selection   $\zeta = 0.9$   $\sigma_{sel} = 0.9$   $o = 1$

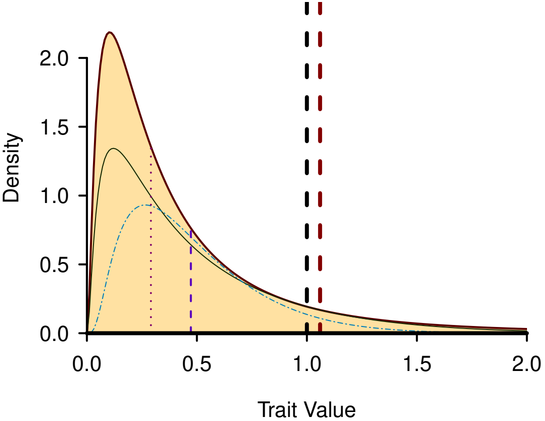


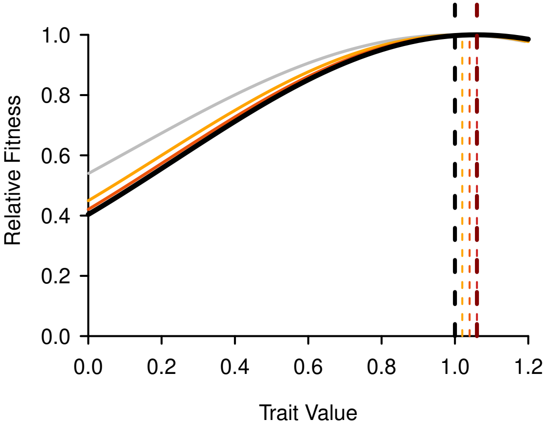


#### Results summary

**Mean:** 0.4726

**Median:** 0.291

**Optimum of** $W_R^1(x) = 1.02$

**Optimum of** $W_R^2(x) = 1.04$

**Optimum of** $W_R^3(x) = 1.06$

**Optimum of** $W_R(x) = 1.06$

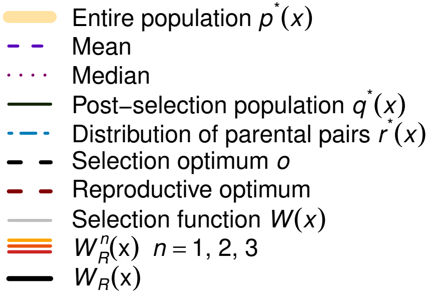

### MPV lognormal  Soft selection  $\zeta = 0.9$  $m = 0.9$  $o = 1$

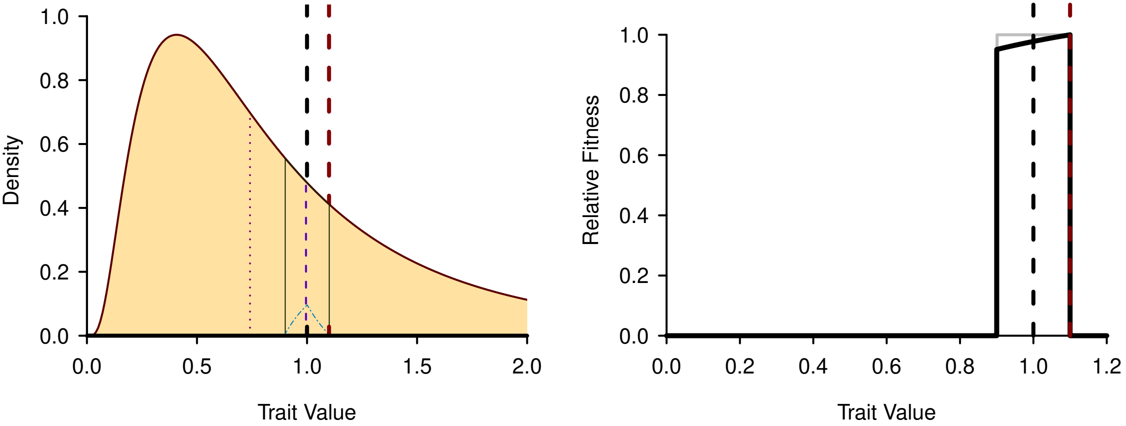



#### Results summary

**Mean:** 0.9952

**Median:** 0.741

**Optimum of** $W_R^1(x) = 1.1$

**Optimum of** $W_R^2(x) = 1.1$

**Optimum of** $W_R^3(x) = 1.1$

**Optimum of** $W_R(x) = 1.1$

### MPV normal  GFF selection  $\zeta = 0.9$  $\sigma_{sel} = 0.9$  $o = 1$

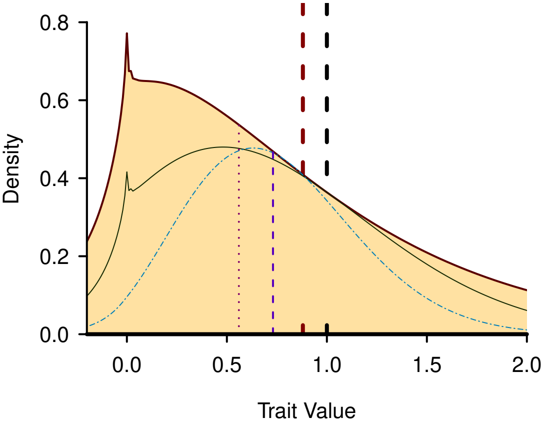


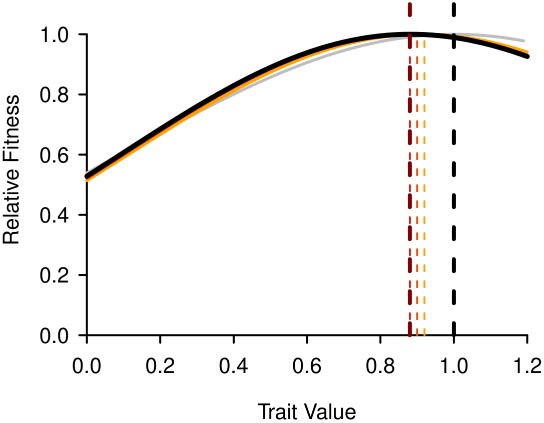


#### Results summary

**Mean:** 0.7305

**Median:** 0.56

**Optimum of** $W_R^1(x) = 0.92$

**Optimum of** $W_R^2(x) = 0.9$

**Optimum of** $W_R^3(x) = 0.88$

**Optimum of** $W_R(x) = 0.88$

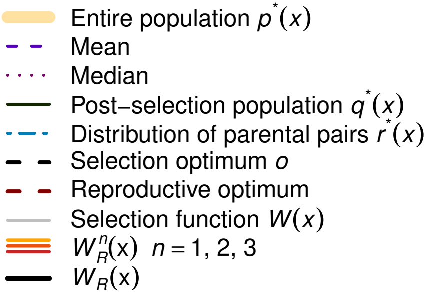

### MPV normal  Soft selection  $\zeta = 0.9$  $m = 0.9$  $o = 1$

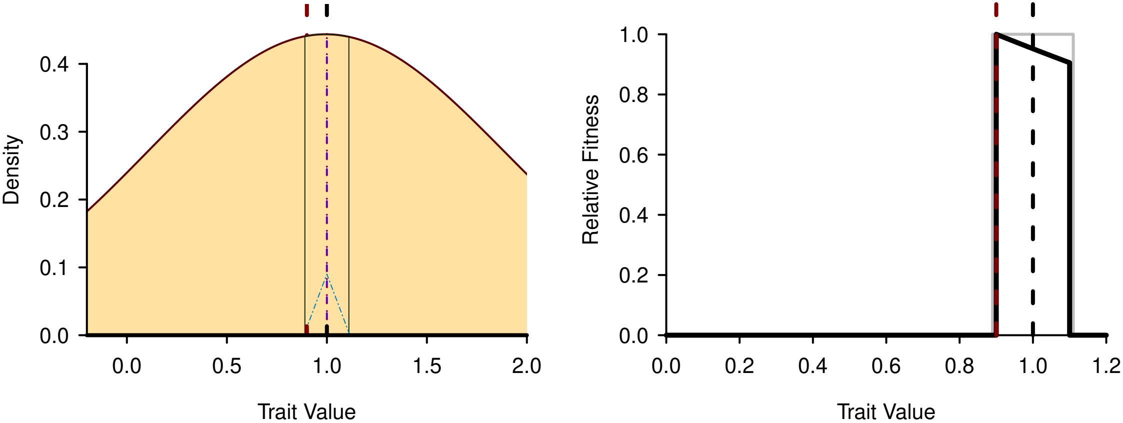


#### Results summary

**Mean:** 1

**Median:** 1

**Optimum of** $W_R^1(x) = 0.9$

**Optimum of** $W_R^2(x) = 0.9$

**Optimum of** $W_R^3(x) = 0.9$

**Optimum of** $W_R(x) = 0.9$

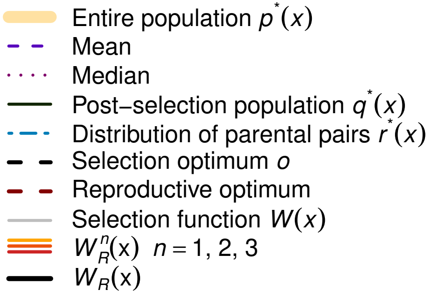

# MPV normal   Soft selection   $\zeta = 0.5$   $m = 0.3$   $o = 1$

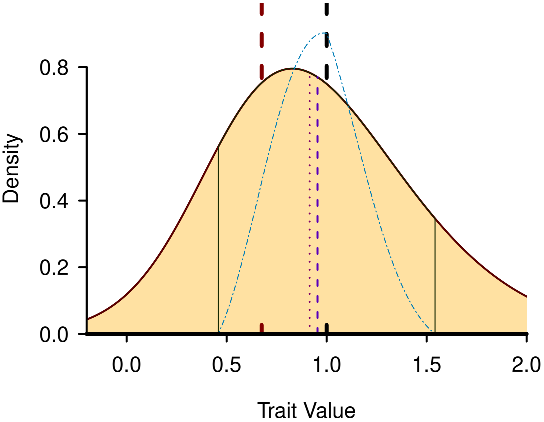


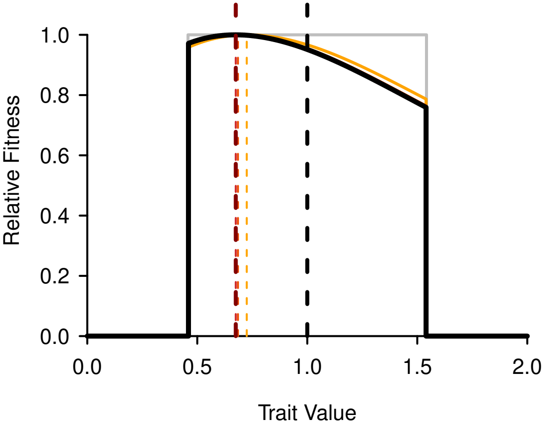


#### Results summary

**Mean:** 0.9544

**Median:** 0.915

**Optimum of** $W_R^1(x) = 0.725$

**Optimum of** $W_R^2(x) = 0.685$

**Optimum of** $W_R^3(x) = 0.675$

**Optimum of** $W_R(x) = 0.675$

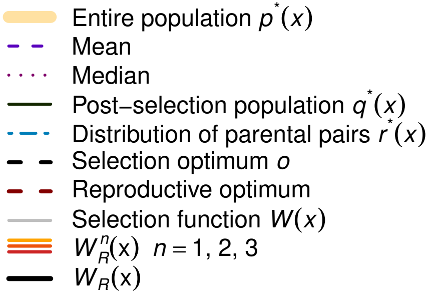

### MPV normal  GFF selection  $\zeta = 0.9$  $\sigma_{sel} = 0.7$  $o = 1$

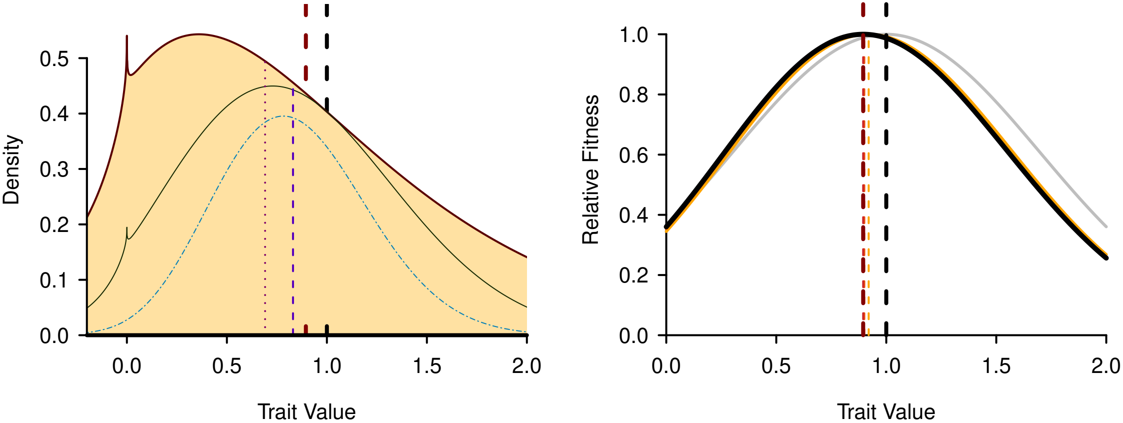


#### Results summary

**Mean:** 0.8306

**Median:** 0.691

**Optimum of** $W_R^1(x) = 0.92$

**Optimum of** $W_R^2(x) = 0.9$

**Optimum of** $W_R^3(x) = 0.895$

**Optimum of** $W_R(x) = 0.895$

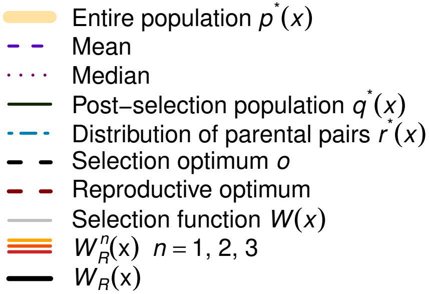

# MPV lognormal   Soft selection   $\zeta = 0.9$   $m = 0.1$   $o = 1$

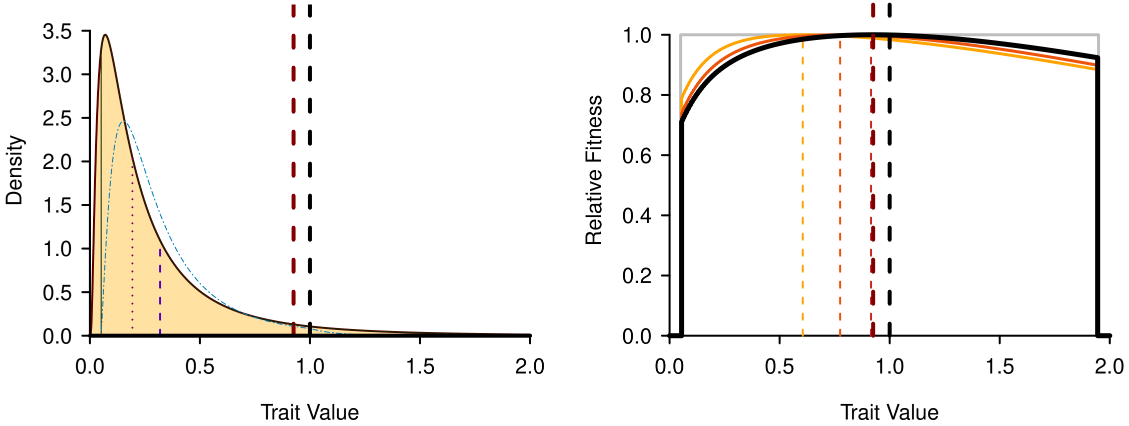


#### Results summary

**Mean:** 0.3189

**Median:** 0.193

**Optimum of** $W_R^1(x) = 0.605$

**Optimum of** $W_R^2(x) = 0.775$

**Optimum of** $W_R^3(x) = 0.865$

**Optimum of** $W_R(x) = 0.925$

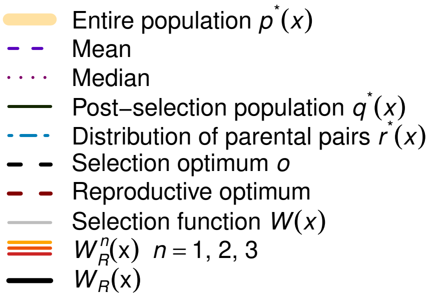

# MPV lognormal   Soft selection   $\zeta = 0.5$   $m = 0.7$   $o = 1$

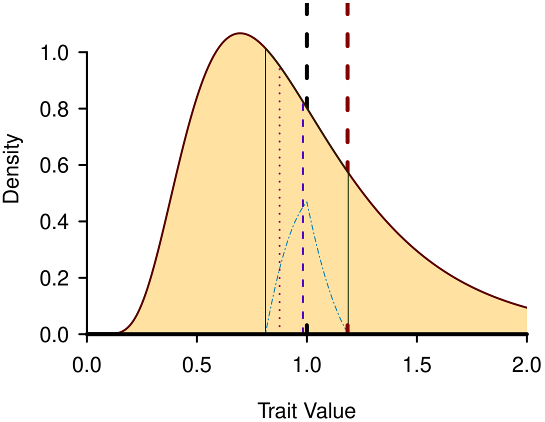


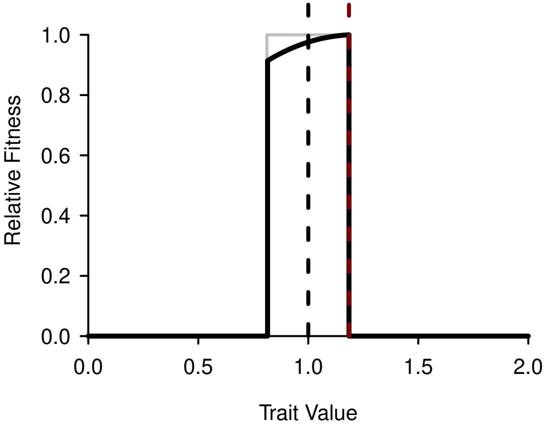


#### Results summary

**Mean:** 0.9821

**Median:** 0.876

**Optimum of** $W_R^1(x) = 1.185$

**Optimum of** $W_R^2(x) = 1.185$

**Optimum of** $W_R^3(x) = 1.185$

**Optimum of** $W_R(x) = 1.185$

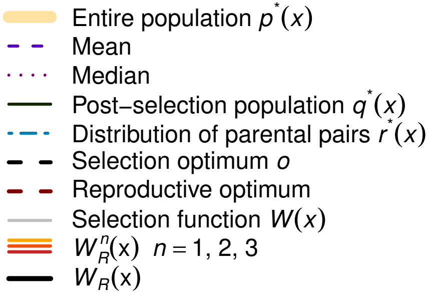

### MPV lognormal  GFF selection  $\zeta = 0.5$  $\sigma_{sel} = 0.3$  $o = 1$

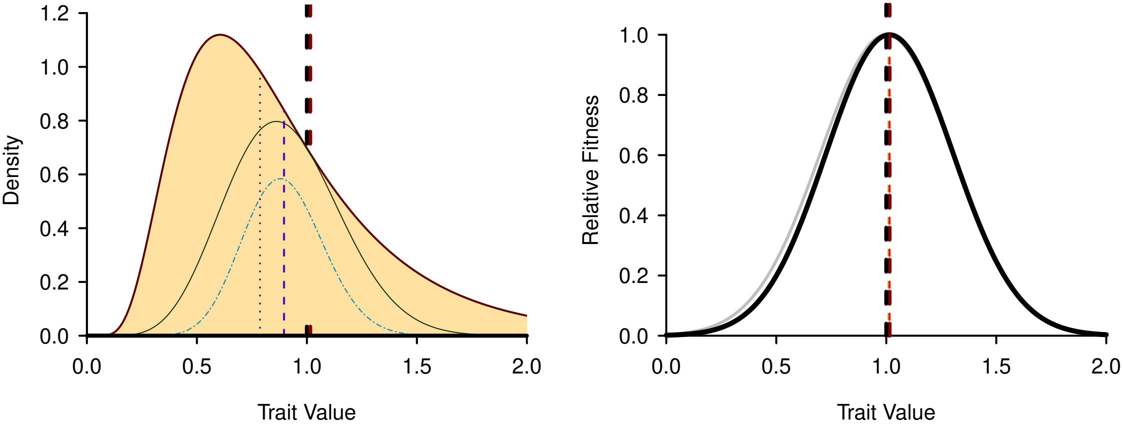


#### Results summary

**Mean:** 0.8962

**Median:** 0.787

**Optimum of** $W_R^1(x) = 1.01$

**Optimum of** $W_R^2(x) = 1.015$

**Optimum of** $W_R^3(x) = 1.015$

**Optimum of** $W_R(x) = 1.015$

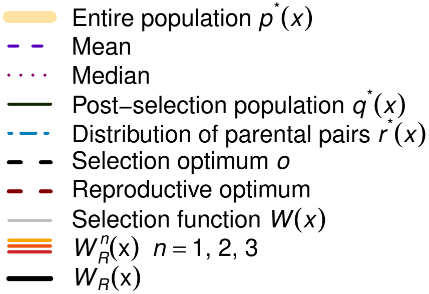

# GP–log   Soft selection   $\sigma_{\log} = 0.5$   $m = 0.5$   $o = 1$

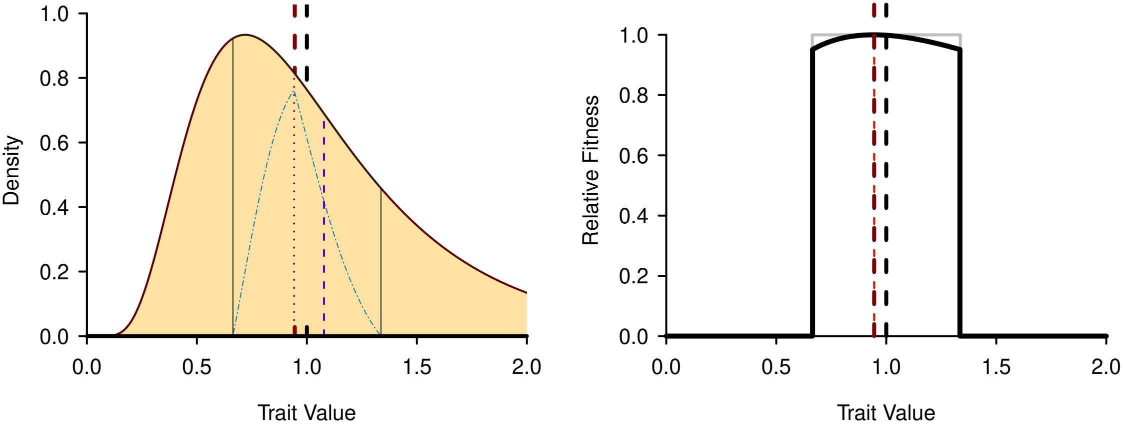



#### Results summary

**Mean:** 1.0777

**Median:** 0.942

**Optimum of** $W_R^1(x) = 0.945$

**Optimum of** $W_R^2(x) = 0.945$

**Optimum of** $W_R^3(x) = 0.945$

**Optimum of** $W_R(x) = 0.945$

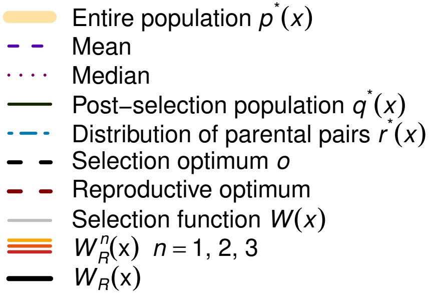

# GP–log    GFF selection    $\sigma_{\text{log}} = 0.5$    $\sigma_{\text{sel}} = 0.9$    $o = 1$

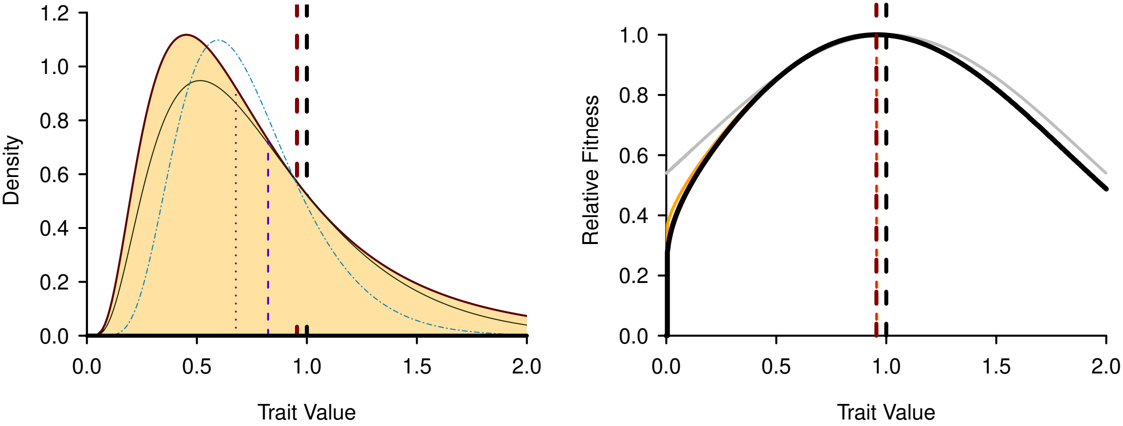


#### Results summary

**Mean:** 0.8237

**Median:** 0.6772

**Optimum of** $W_R^1(x) = 0.96$

**Optimum of** $W_R^2(x) = 0.955$

**Optimum of** $W_R^3(x) = 0.955$

**Optimum of** $W_R(x) = 0.955$

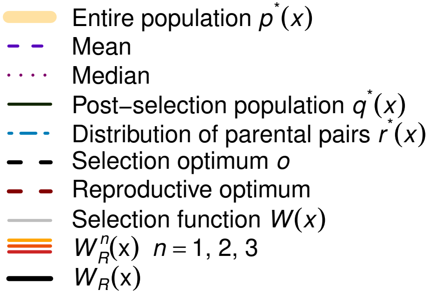

### GP Soft selection $\sigma = 0.2$ $m = 0.1$ $o = 1$

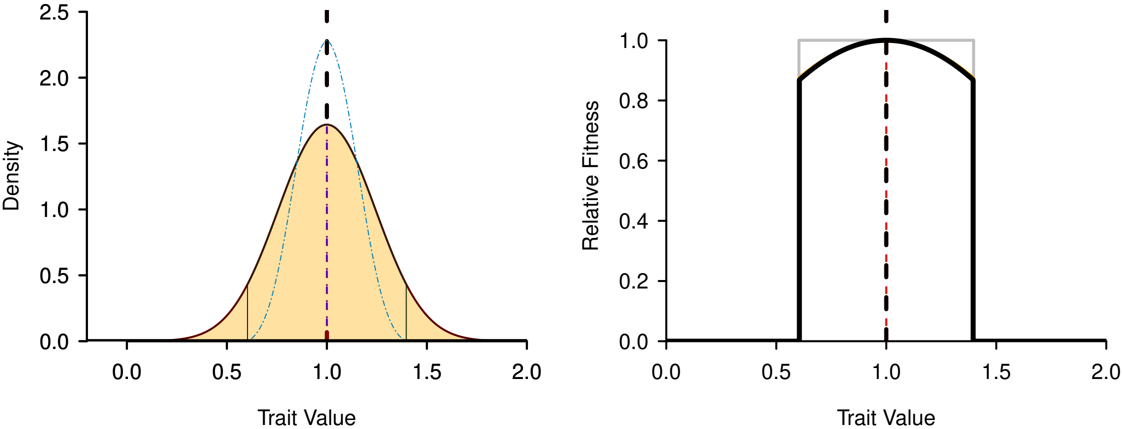


#### Results summary

**Mean:** 1

**Median:** 1

**Optimum of** $W_R^1(x) = 1$

**Optimum of** $W_R^2(x) = 1$

**Optimum of** $W_R^3(x) = 1$

**Optimum of** $W_R(x) = 1$

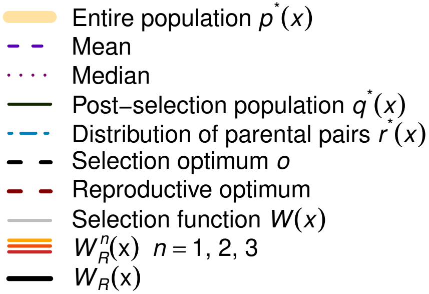

### GP LFF_sel_TDL $\sigma = 0.3$ $s = 0.3$ $o = 1$

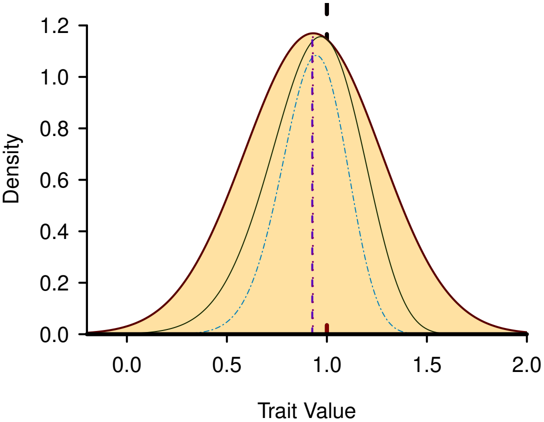


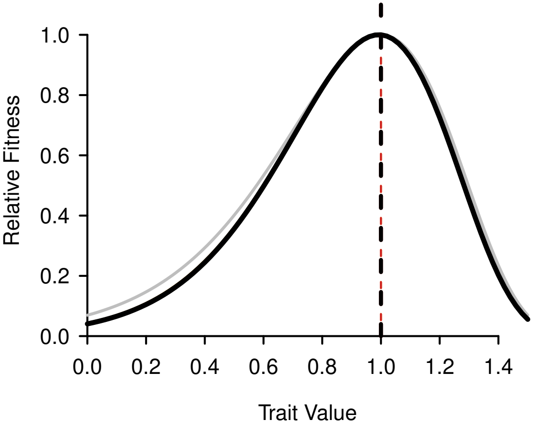


#### Results summary

**Mean:** 0.9269

**Median:** 0.93

**Optimum of** $W_R^1(x) = 1$

**Optimum of** $W_R^2(x) = 1$

**Optimum of** $W_R^3(x) = 1$

**Optimum of** $W_R(x) = 1$

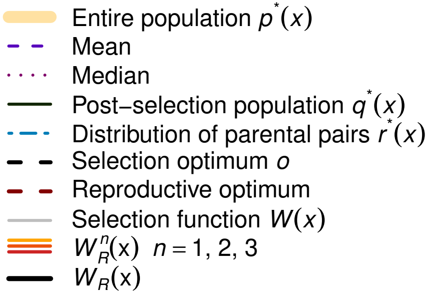

### GP LFF_sel_TDL $\sigma = 0.5$ $s = 0.5$ $o = 1$

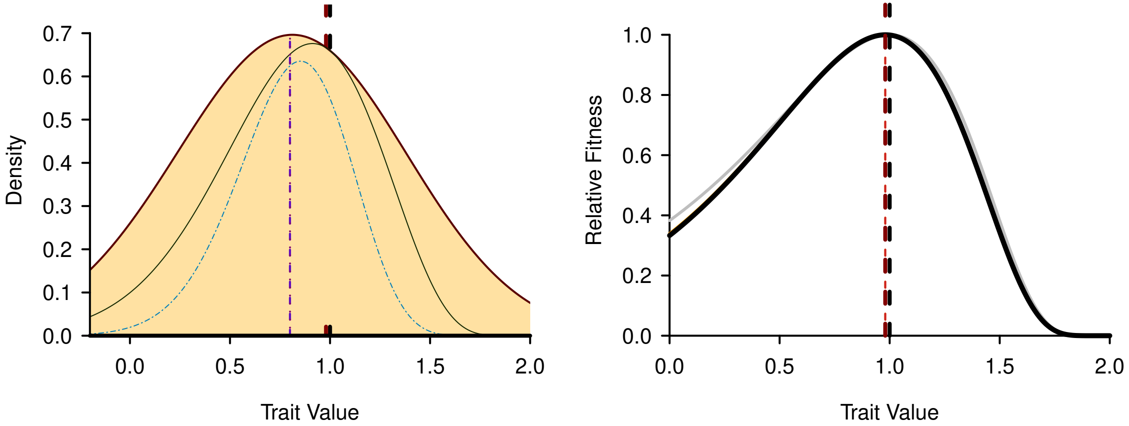


#### Results summary

**Mean:** 0.7998

**Median:** 0.8

**Optimum of** $W_R^1(x) = 0.98$

**Optimum of** $W_R^2(x) = 0.98$

**Optimum of** $W_R^3(x) = 0.98$

**Optimum of** $W_R(x) = 0.98$

- Entire population $p^*(x)$
- Mean
- Median
- Post–selection population $q^*(x)$
- Distribution of parental pairs $r^*(x)$
- Selection optimum $o$
- Reproductive optimum
- Selection function $W(x)$
- $W_R^n(\mathrm{x})$ $n = 1, 2, 3$
- $W_R(\mathrm{x})$

### GP LFF_sel_TDL $\sigma = 0.5$ $s = 0.9$ $o = 1$

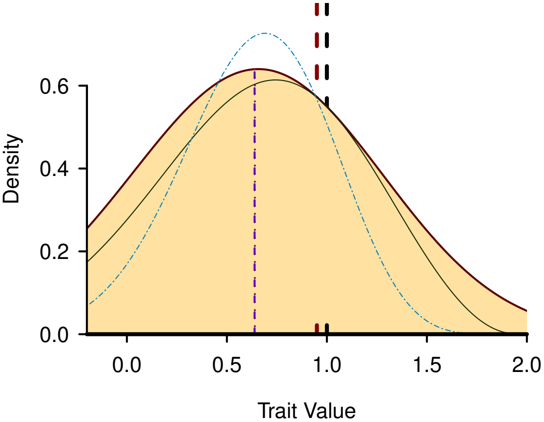


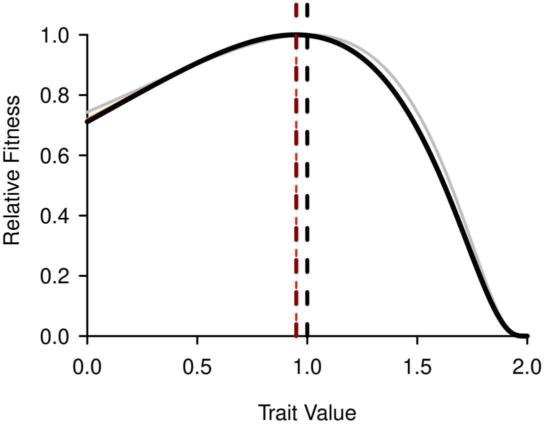


#### Results summary

**Mean:** 0.6386

**Median:** 0.64

**Optimum of** $W_R^1(x) = 0.95$

**Optimum of** $W_R^2(x) = 0.95$

**Optimum of** $W_R^3(x) = 0.95$

**Optimum of** $W_R(x) = 0.95$

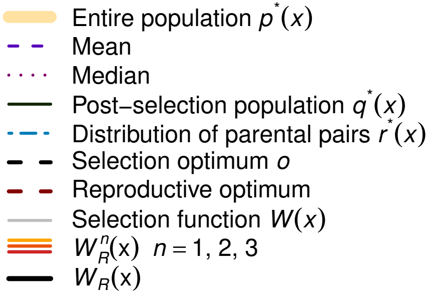

### GP LFF_sel_TDL $\sigma = 0.7$ $s = 1.5$ $o = 1$

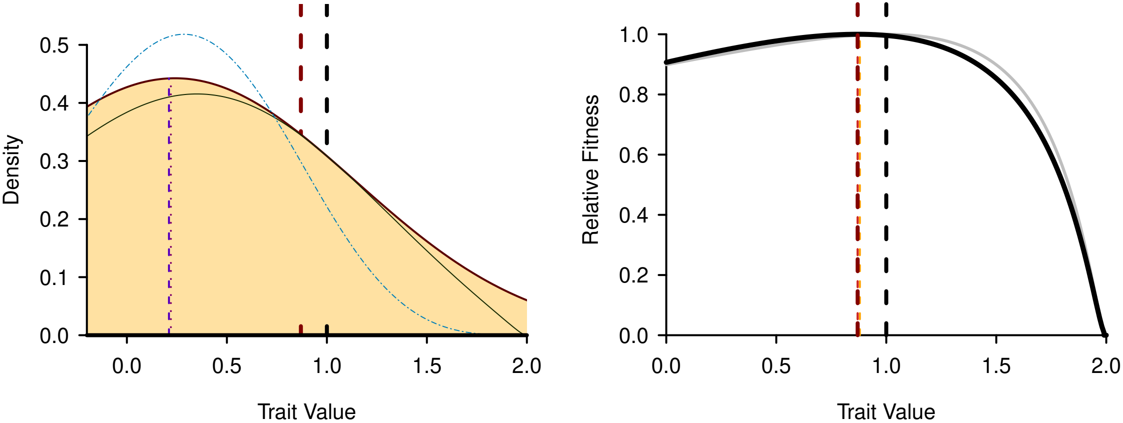


#### Results summary

**Mean:** 0.2104

**Median:** 0.22

**Optimum of** $W_R^1(x) = 0.88$

**Optimum of** $W_R^2(x) = 0.87$

**Optimum of** $W_R^3(x) = 0.87$

**Optimum of** $W_R(x) = 0.87$

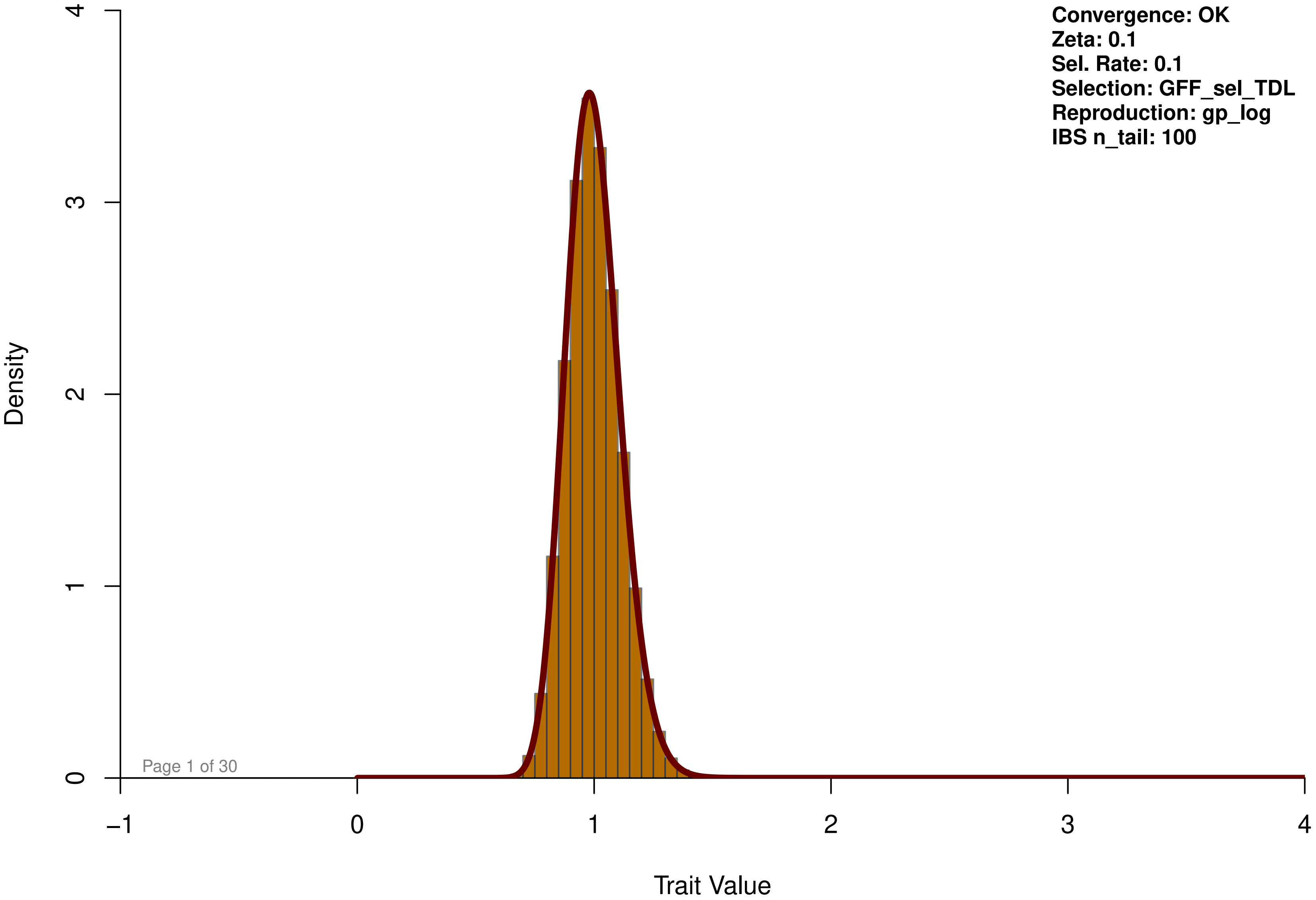

Convergence: OK
Zeta: 0.1
Sel. Rate: 0.1
Selection: GFF_sel_TDL
Reproduction: gp_log
IBS n_tail: 100
Density
0
1
2
3
4
−1
0
1
2
3
4
Trait Value
Page 1 of 30

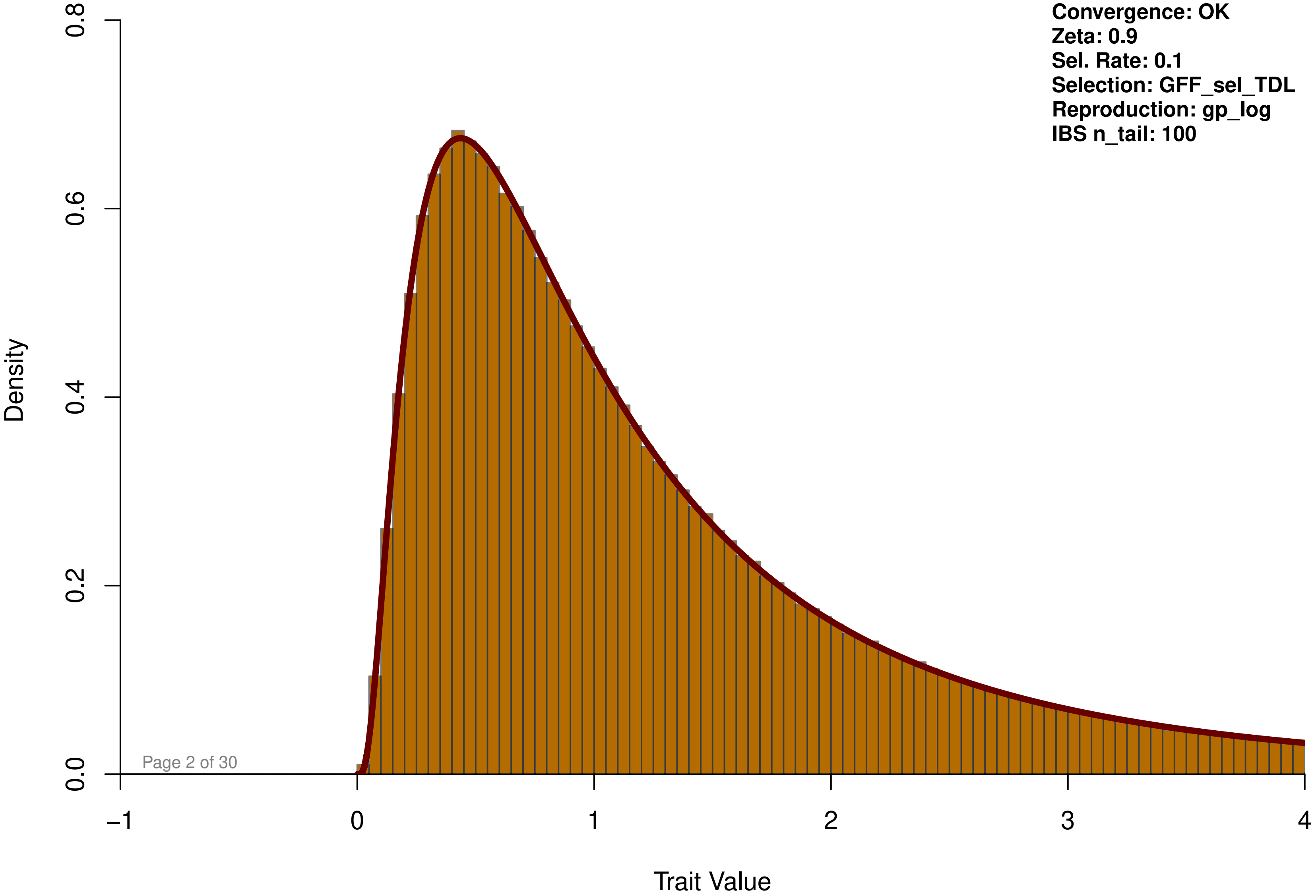

Convergence: OK
Zeta: 0.9
Sel. Rate: 0.1
Selection: GFF_sel_TDL
Reproduction: gp_log
IBS n_tail: 100
Density
0.0
0.2
0.4
0.6
0.8
−1
0
1
2
3
4
Trait Value

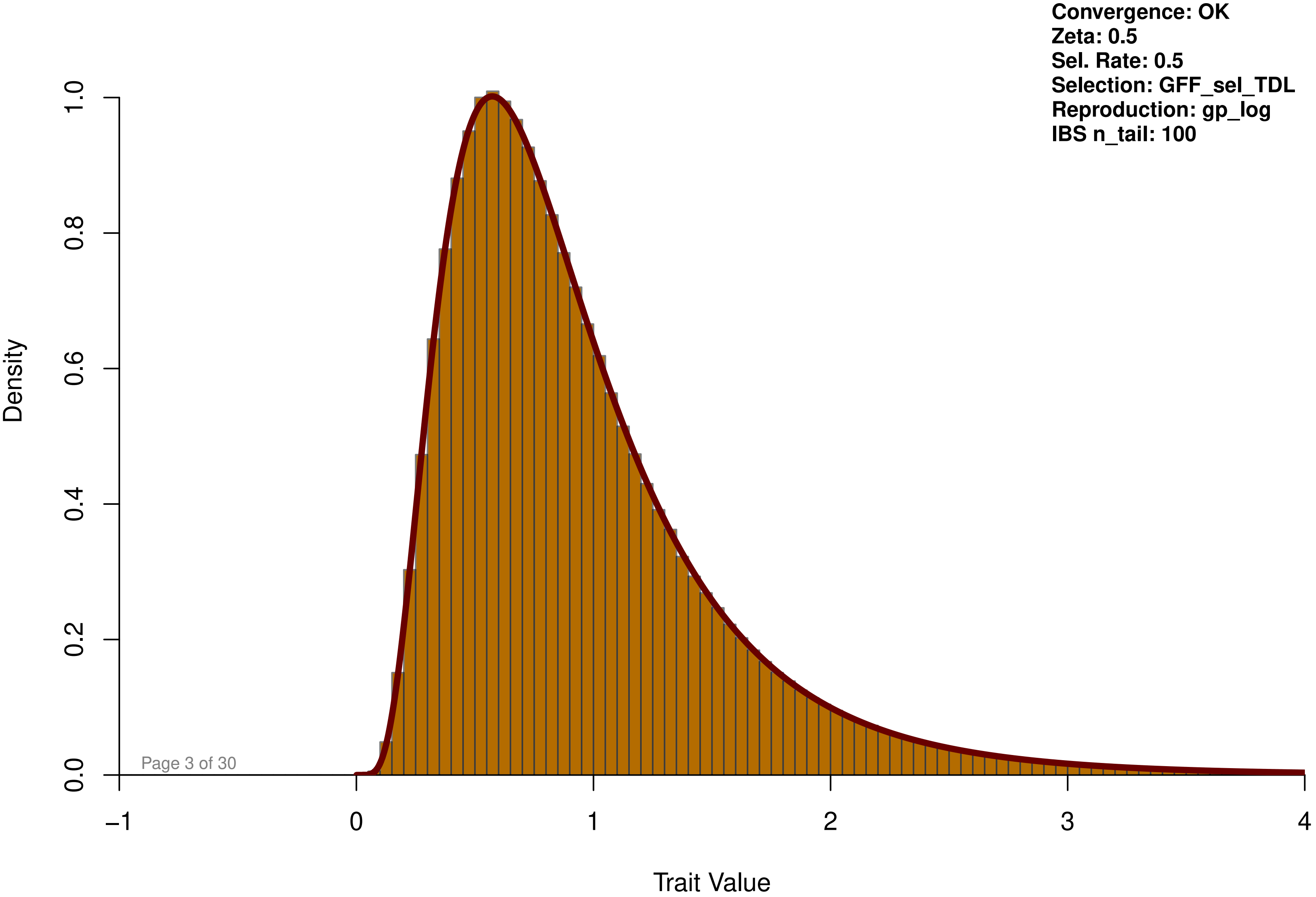

Convergence: OK
Zeta: 0.5
Sel. Rate: 0.5
Selection: GFF_sel_TDL
Reproduction: gp_log
IBS n_tail: 100
Density
0.0
0.2
0.4
0.6
0.8
1.0
−1
0
1
2
3
4
Trait Value

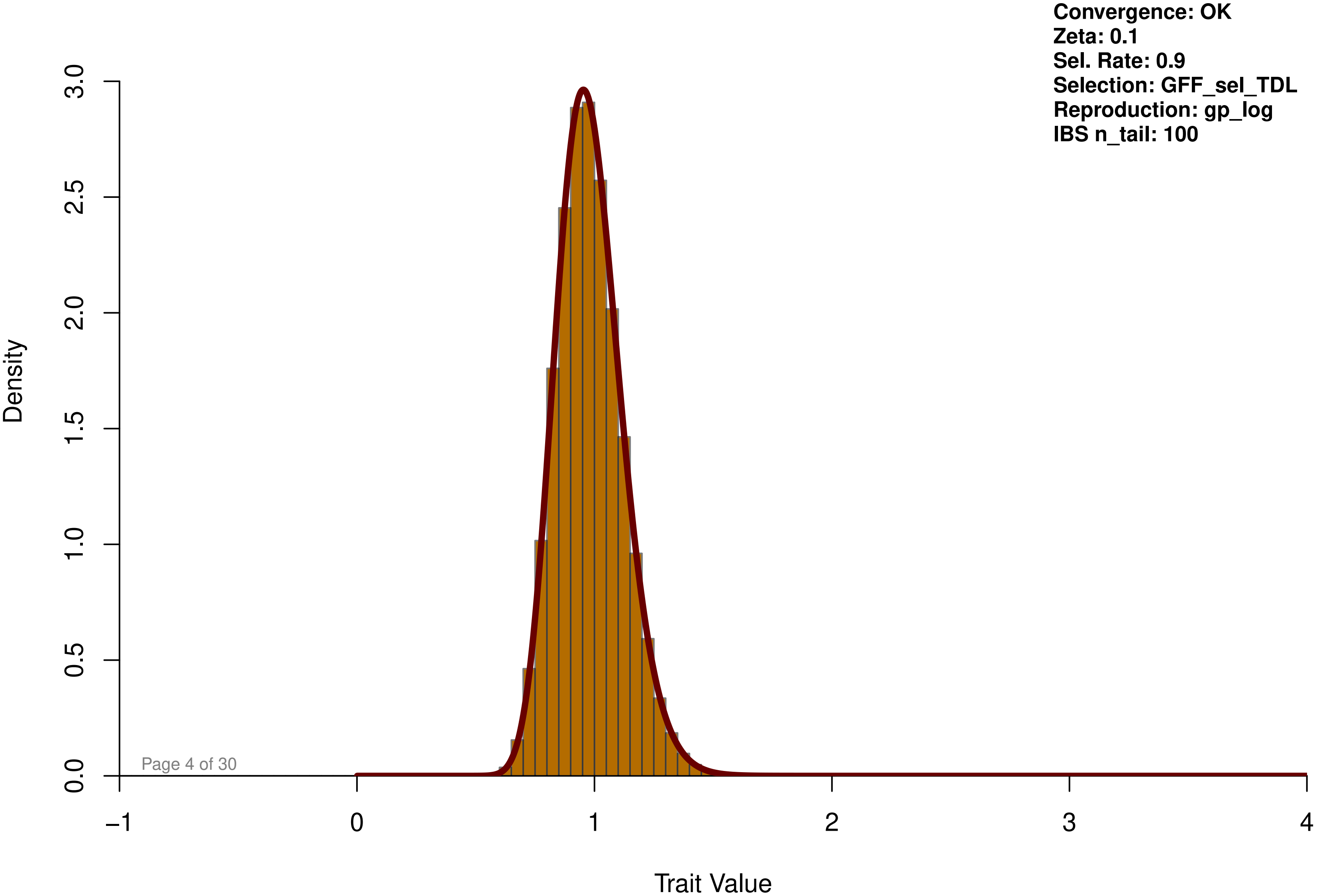

Convergence: OK
Zeta: 0.1
Sel. Rate: 0.9
Selection: GFF_sel_TDL
Reproduction: gp_log
IBS n_tail: 100
Density
3.0
2.5
2.0
1.5
1.0
0.5
0.0
−1
0
1
2
3
4
Trait Value

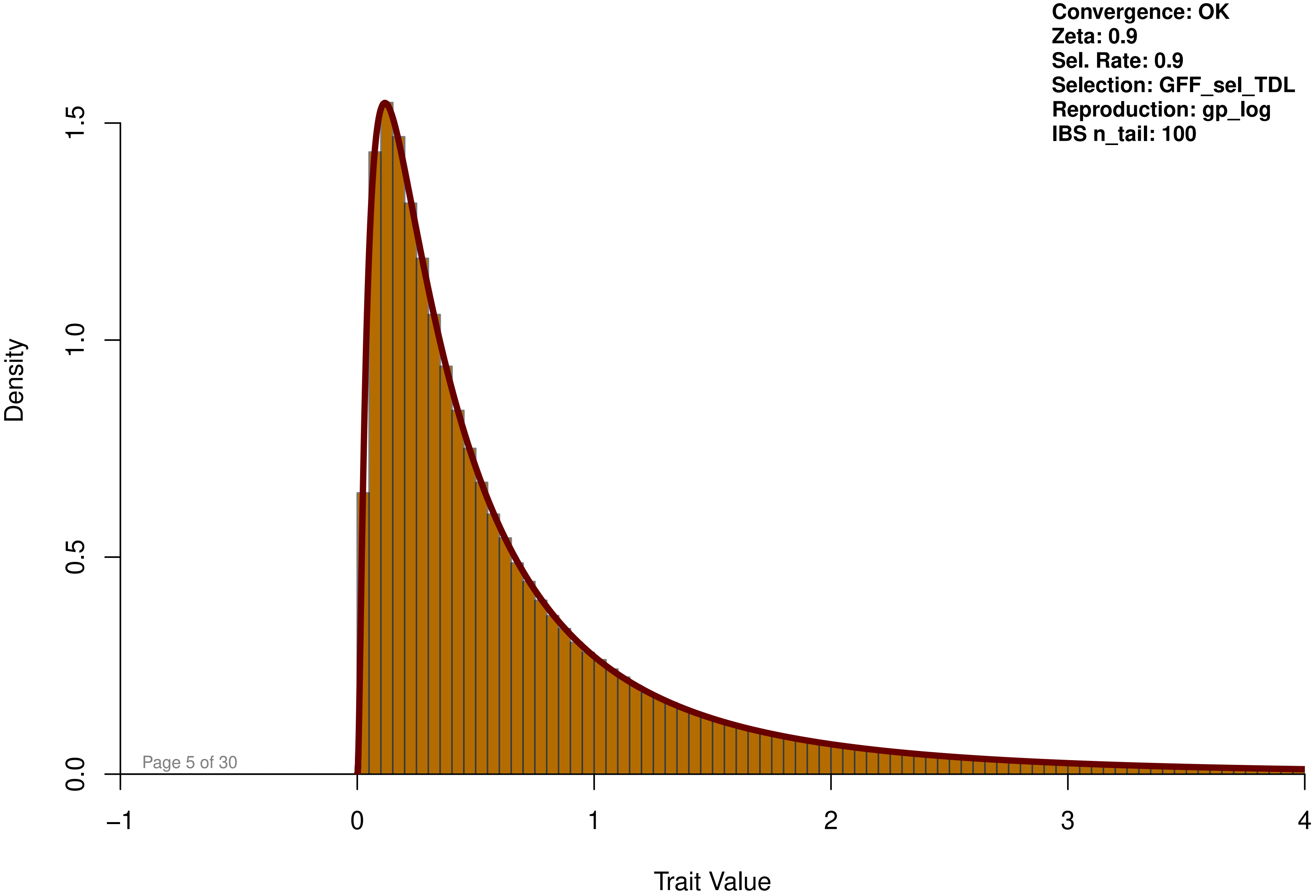

Convergence: OK
Zeta: 0.9
Sel. Rate: 0.9
Selection: GFF_sel_TDL
Reproduction: gp_log
IBS n_tail: 100
Density
0.0
0.5
1.0
1.5
−1
0
1
2
3
4
Trait Value
Page 5 of 30

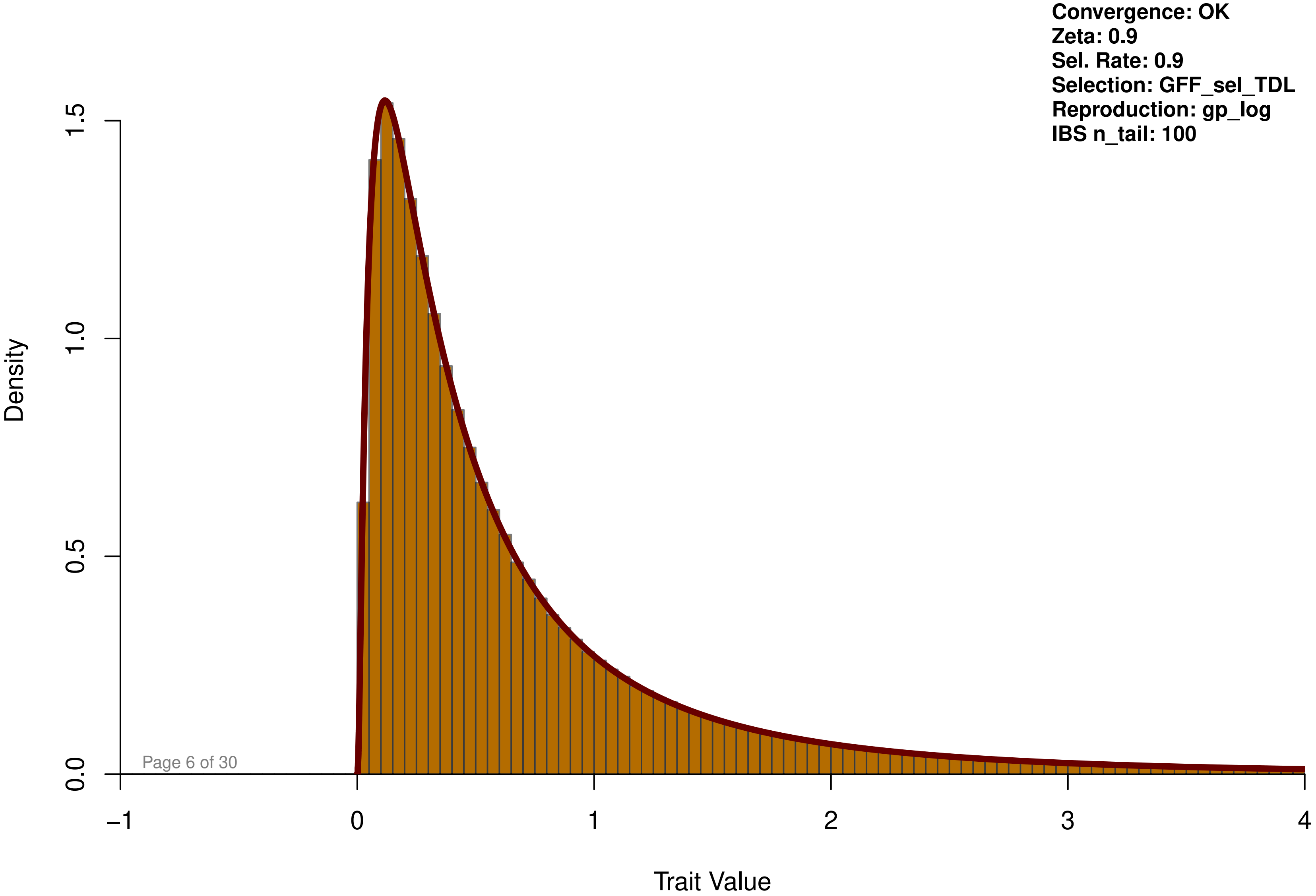

Convergence: OK
Zeta: 0.9
Sel. Rate: 0.9
Selection: GFF_sel_TDL
Reproduction: gp_log
IBS n_tail: 100
Density
0.0
0.5
1.0
1.5
−1
0
1
2
3
4
Trait Value

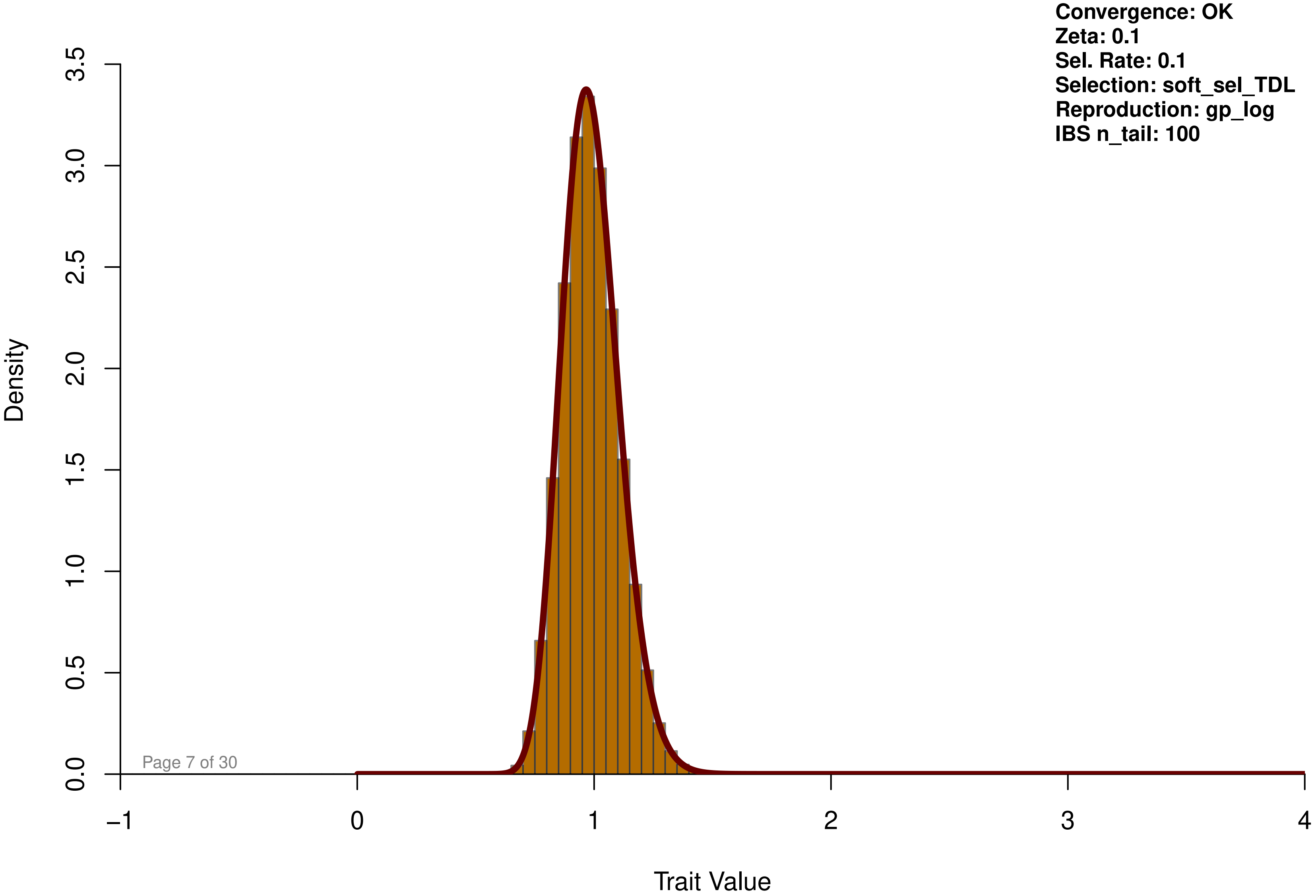

Convergence: OK
Zeta: 0.1
Sel. Rate: 0.1
Selection: soft_sel_TDL
Reproduction: gp_log
IBS n_tail: 100
Density
0.0
0.5
1.0
1.5
2.0
2.5
3.0
3.5
−1
0
1
2
3
4
Trait Value
Page 7 of 30

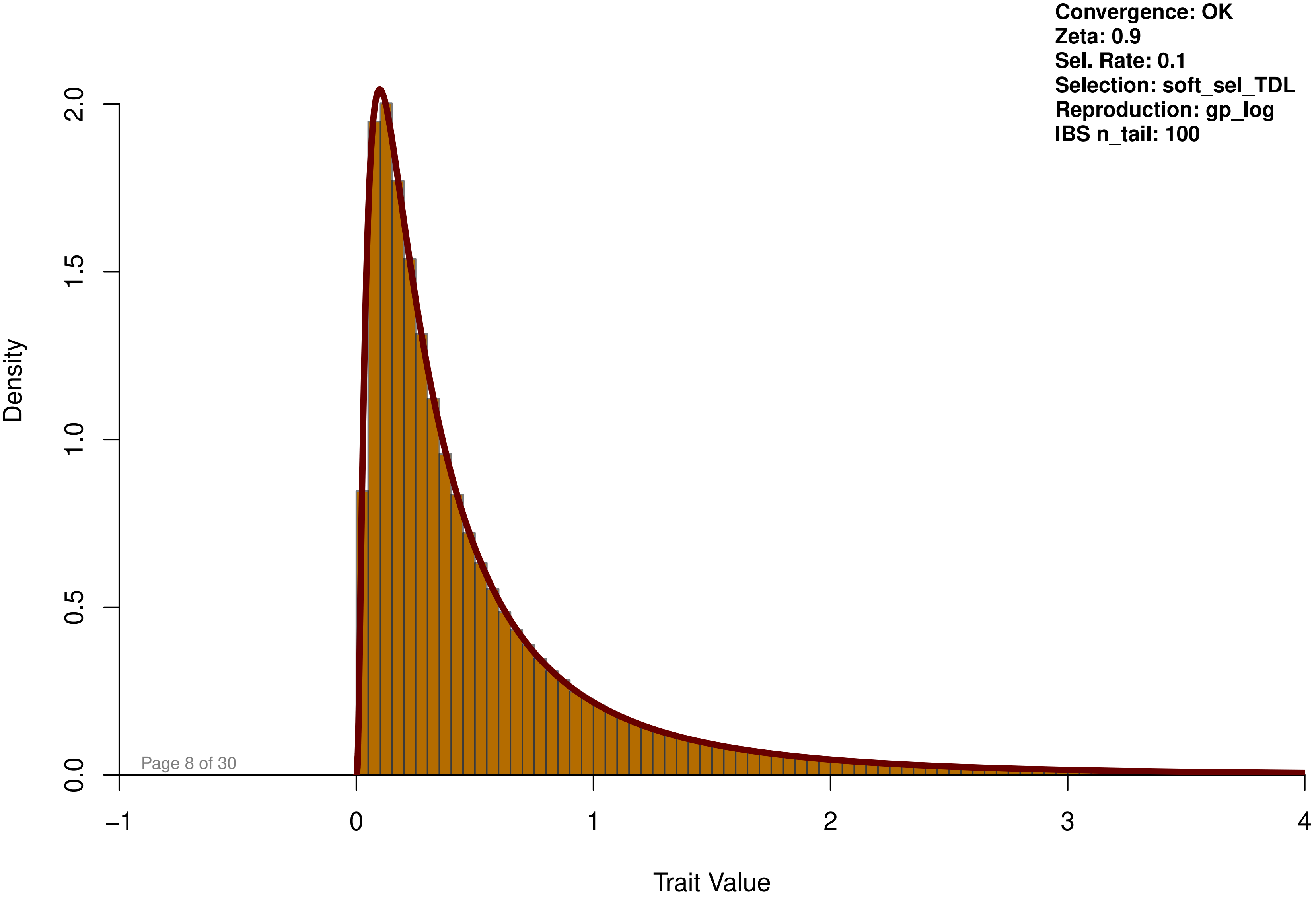

Convergence: OK
Zeta: 0.9
Sel. Rate: 0.1
Selection: soft_sel_TDL
Reproduction: gp_log
IBS n_tail: 100
Density
0.0
0.5
1.0
1.5
2.0
−1
0
1
2
3
4
Trait Value

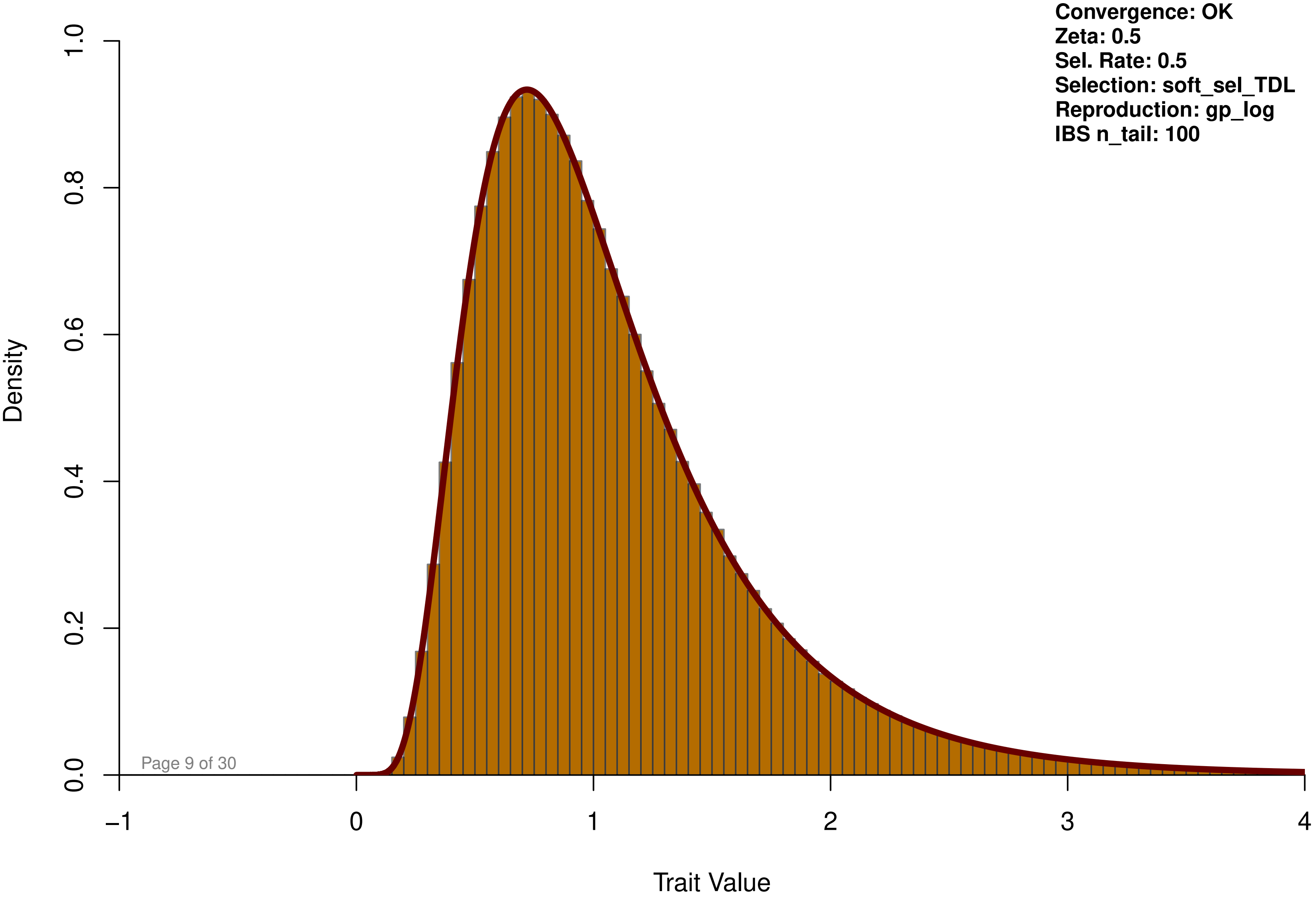

Convergence: OK
Zeta: 0.5
Sel. Rate: 0.5
Selection: soft_sel_TDL
Reproduction: gp_log
IBS n_tail: 100
Density
0.0
0.2
0.4
0.6
0.8
1.0
−1
0
1
2
3
4
Trait Value

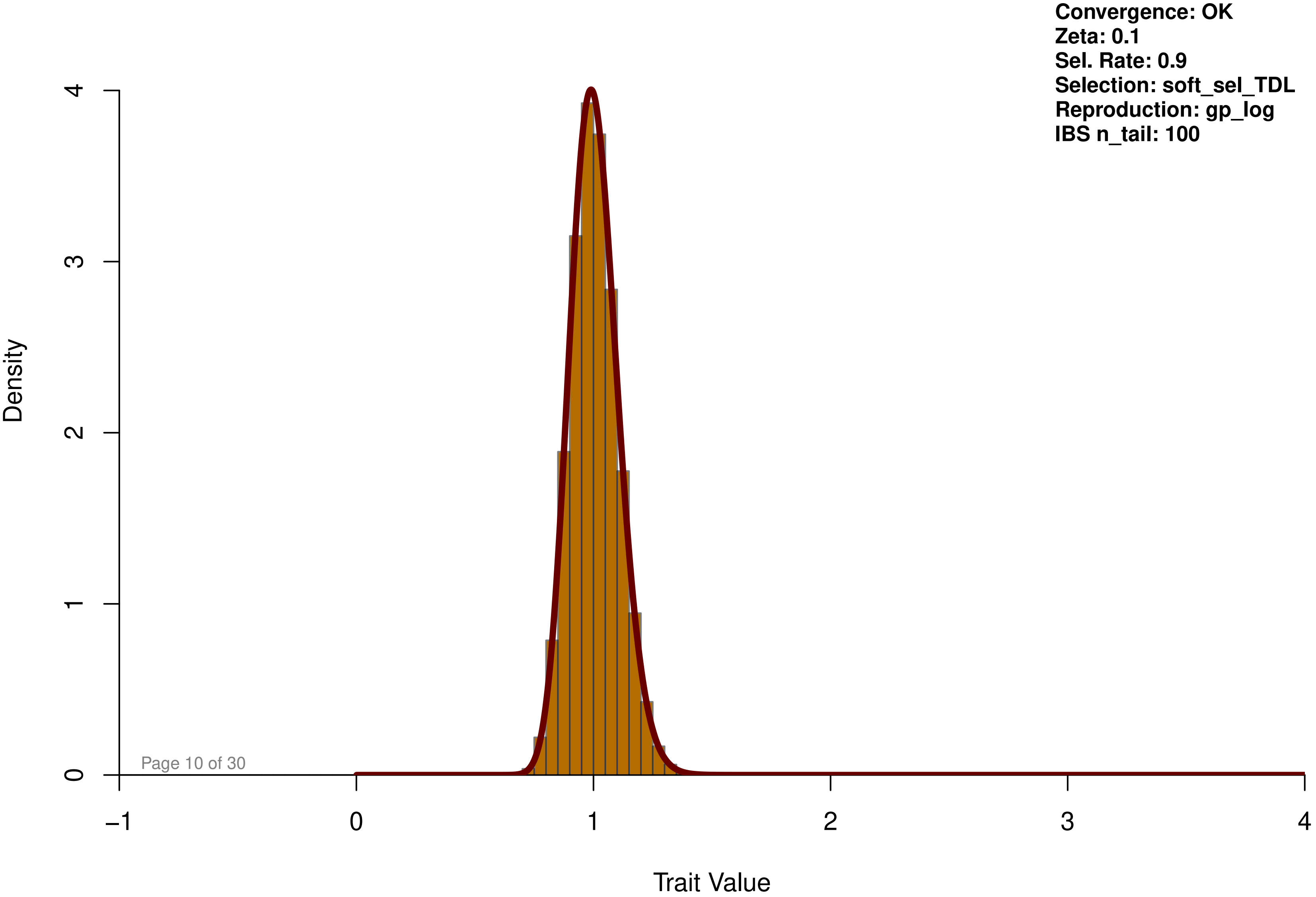

Convergence: OK
Zeta: 0.1
Sel. Rate: 0.9
Selection: soft_sel_TDL
Reproduction: gp_log
IBS n_tail: 100
Density
0
1
2
3
4
−1
0
1
2
3
4
Trait Value

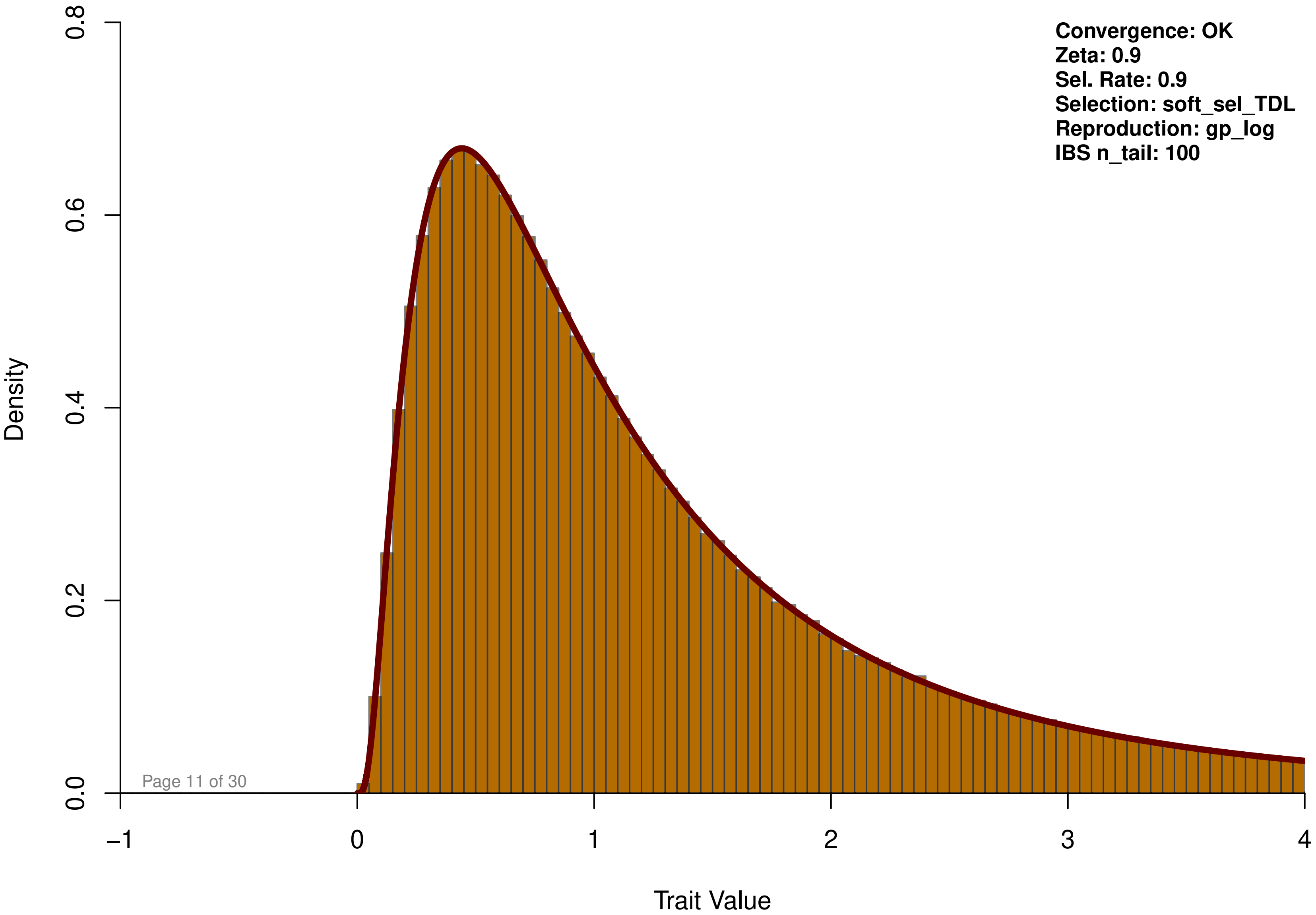

Convergence: OK
Zeta: 0.9
Sel. Rate: 0.9
Selection: soft_sel_TDL
Reproduction: gp_log
IBS n_tail: 100
Density
0.0
0.2
0.4
0.6
0.8
−1
0
1
2
3
4
Trait Value
Page 11 of 30

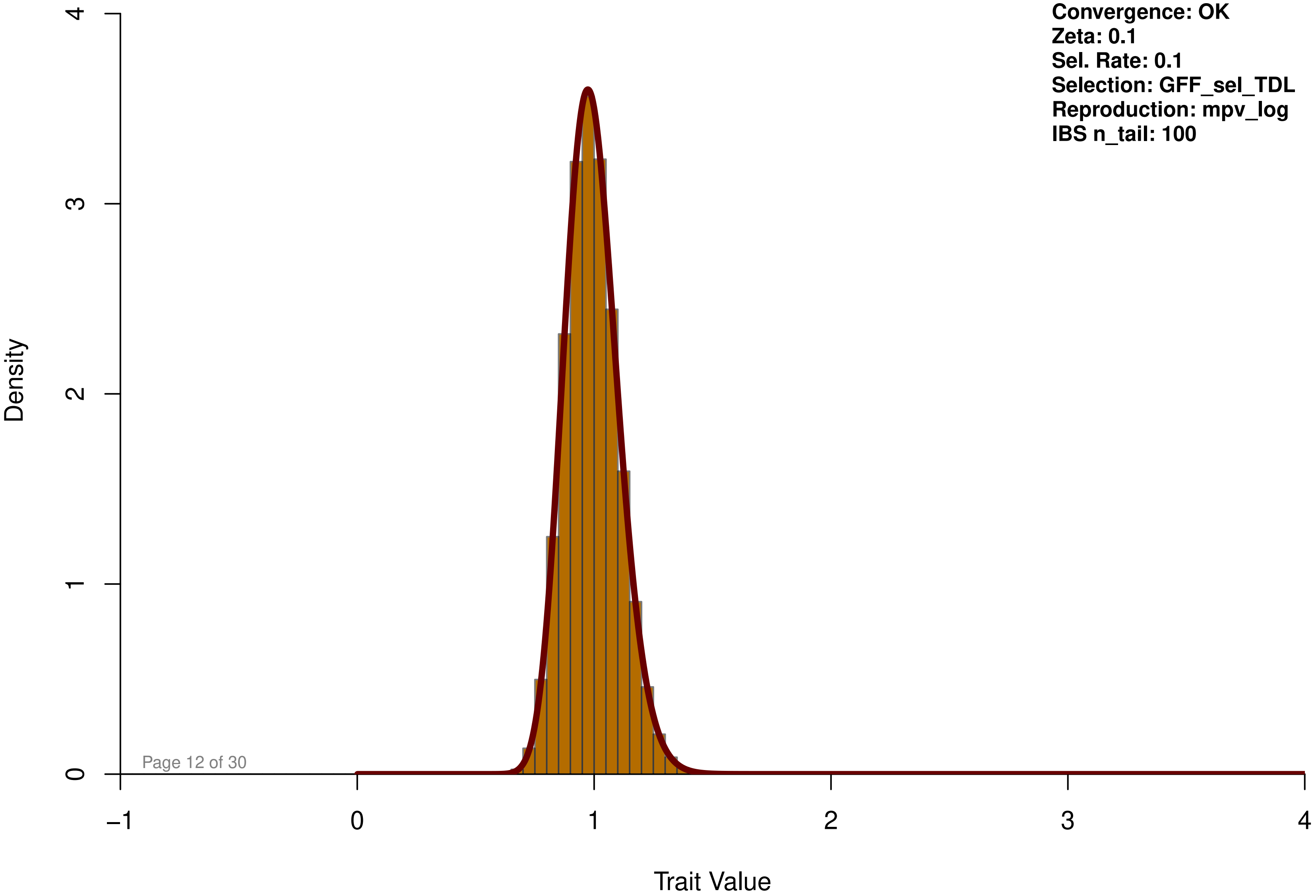

Convergence: OK
Zeta: 0.1
Sel. Rate: 0.1
Selection: GFF_sel_TDL
Reproduction: mpv_log
IBS n_tail: 100
Density
0
1
2
3
4
−1
0
1
2
3
4
Trait Value

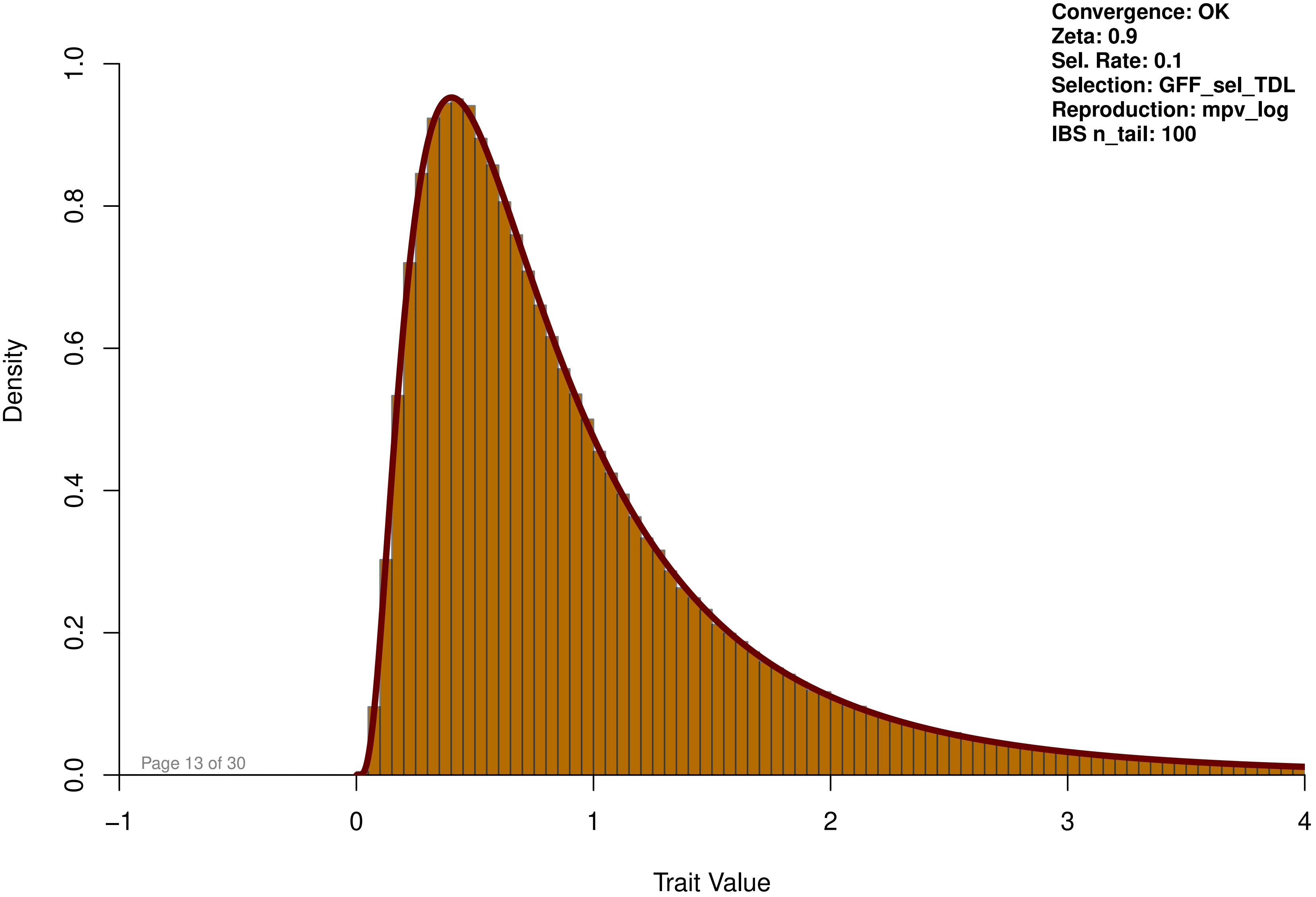

Convergence: OK
Zeta: 0.9
Sel. Rate: 0.1
Selection: GFF_sel_TDL
Reproduction: mpv_log
IBS n_tail: 100
Density
0.0
0.2
0.4
0.6
0.8
1.0
−1
0
1
2
3
4
Trait Value

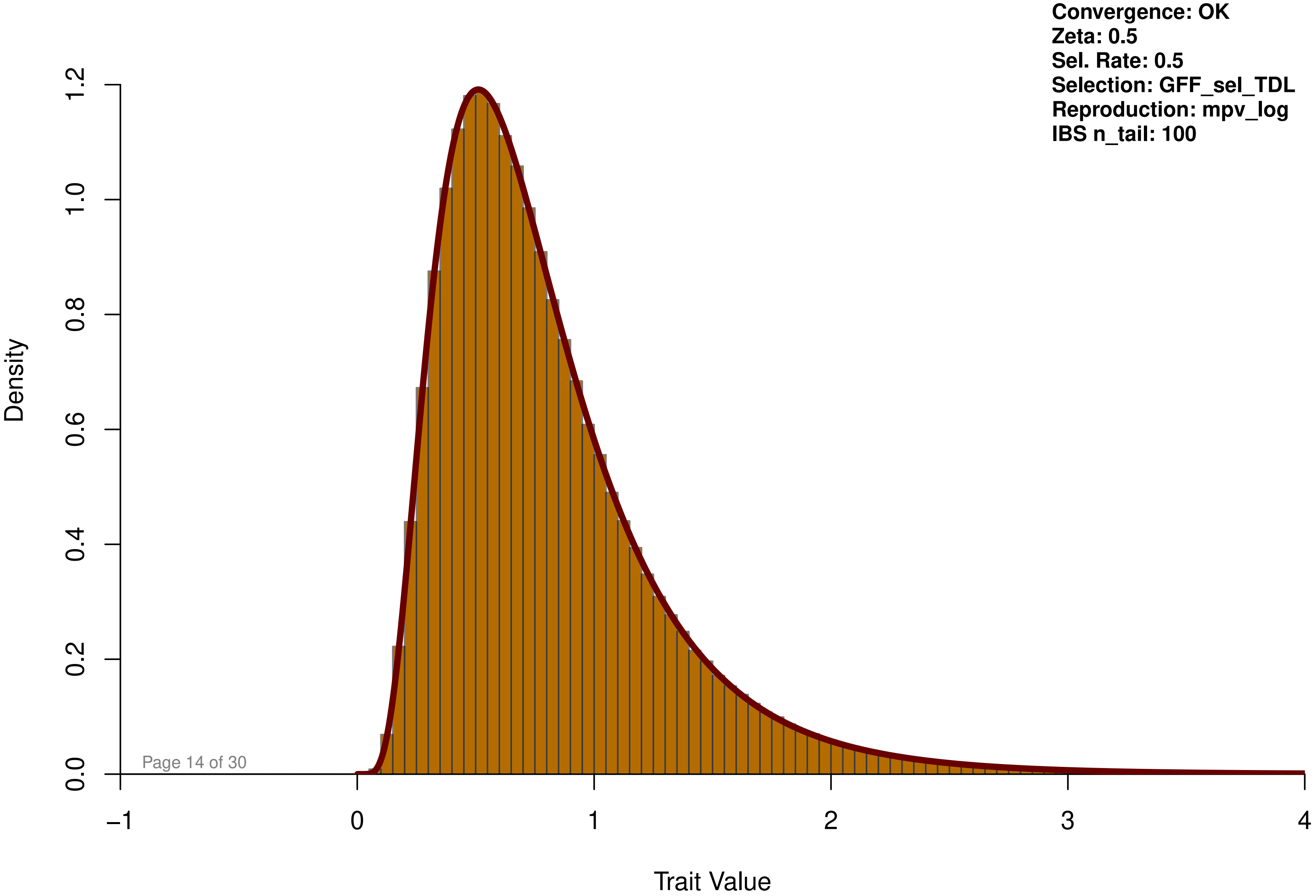

Convergence: OK
Zeta: 0.5
Sel. Rate: 0.5
Selection: GFF_sel_TDL
Reproduction: mpv_log
IBS n_tail: 100
Density
0.0
0.2
0.4
0.6
0.8
1.0
1.2
−1
0
1
2
3
4
Trait Value

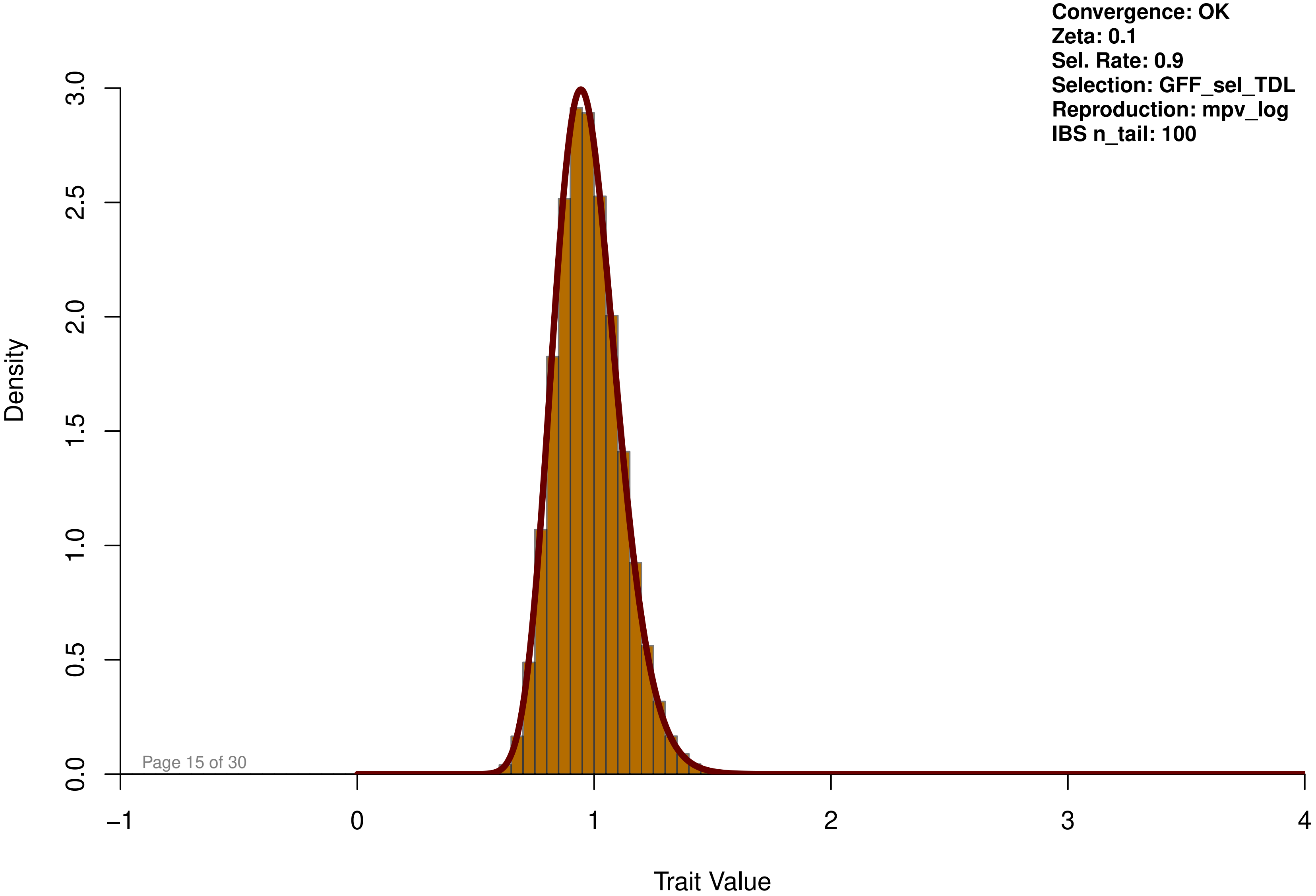

Convergence: OK
Zeta: 0.1
Sel. Rate: 0.9
Selection: GFF_sel_TDL
Reproduction: mpv_log
IBS n_tail: 100
Density
3.0
2.5
2.0
1.5
1.0
0.5
0.0
−1
0
1
2
3
4
Trait Value

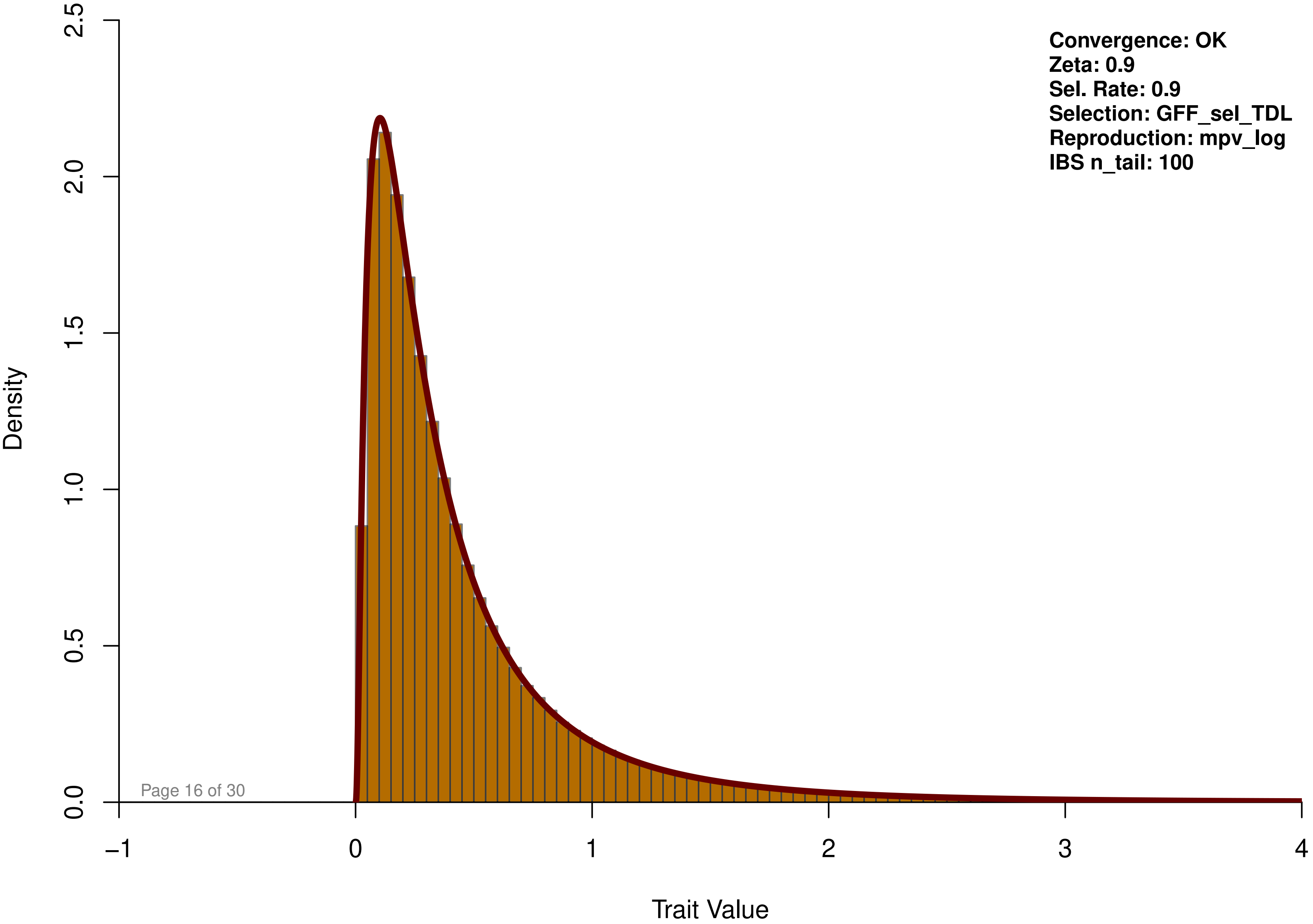

Convergence: OK
Zeta: 0.9
Sel. Rate: 0.9
Selection: GFF_sel_TDL
Reproduction: mpv_log
IBS n_tail: 100
Density
0.0
0.5
1.0
1.5
2.0
2.5
Trait Value
−1
0
1
2
3
4

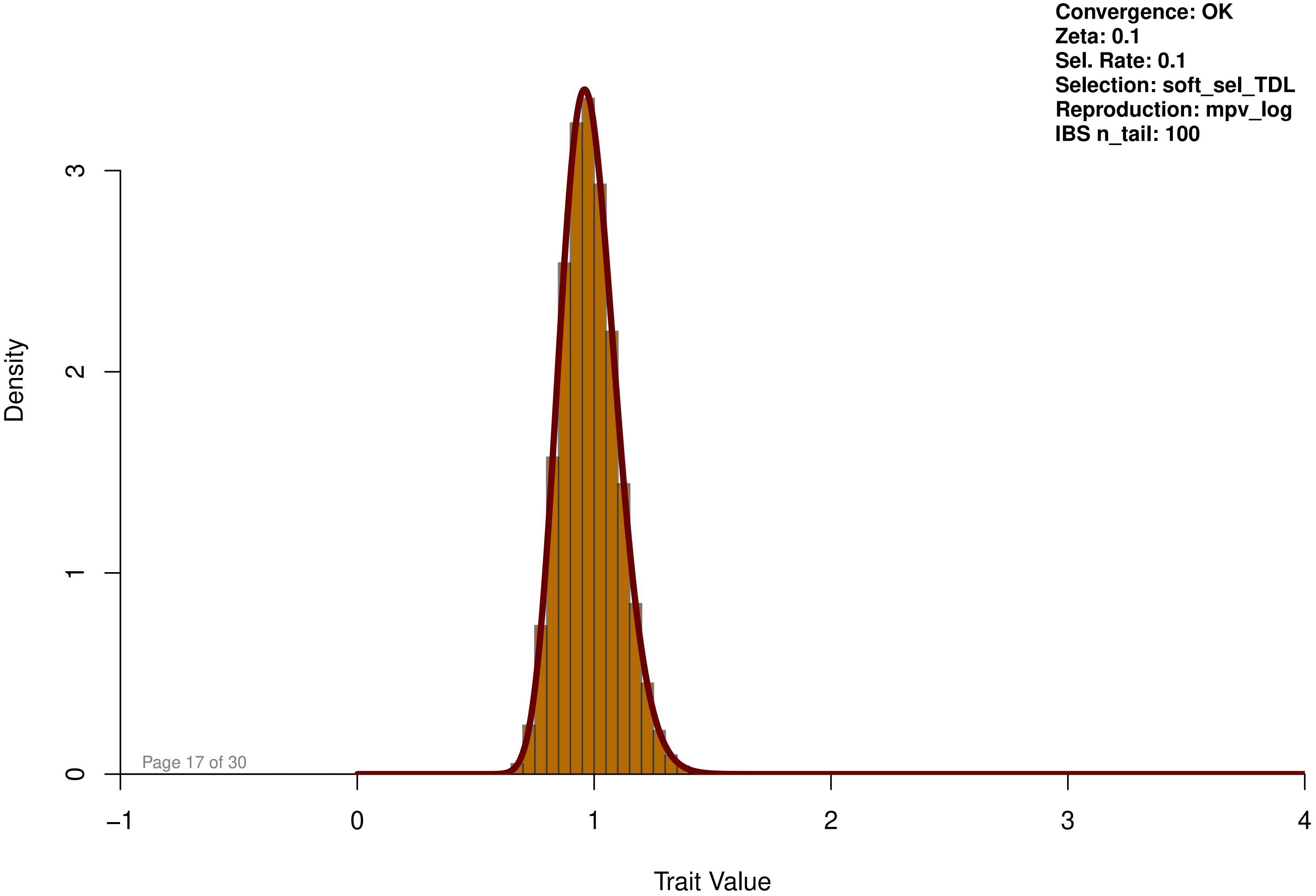

Convergence: OK
Zeta: 0.1
Sel. Rate: 0.1
Selection: soft_sel_TDL
Reproduction: mpv_log
IBS n_tail: 100
Density
0
1
2
3
−1
0
1
2
3
4
Trait Value

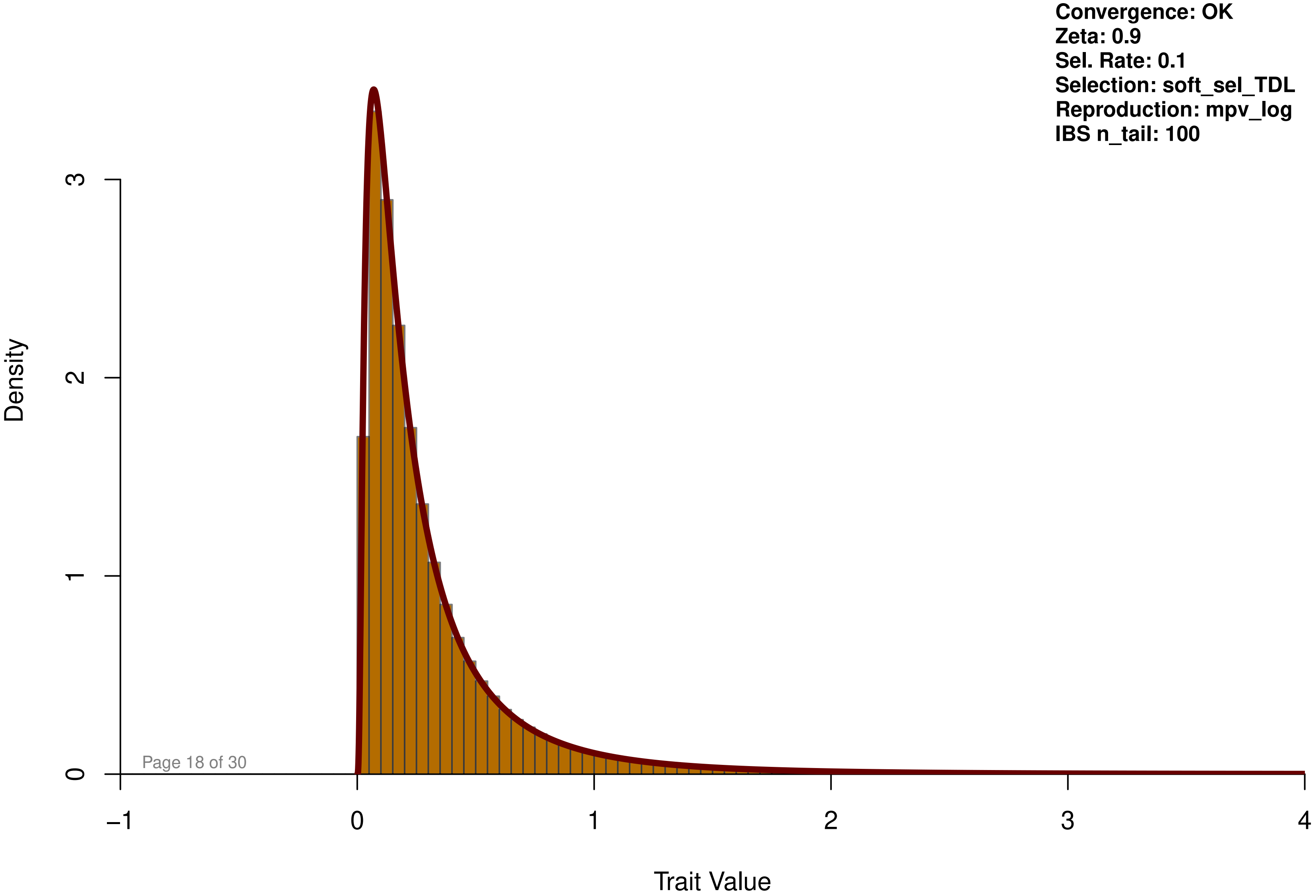

Convergence: OK
Zeta: 0.9
Sel. Rate: 0.1
Selection: soft_sel_TDL
Reproduction: mpv_log
IBS n_tail: 100
Density
0
1
2
3
−1
0
1
2
3
4
Trait Value

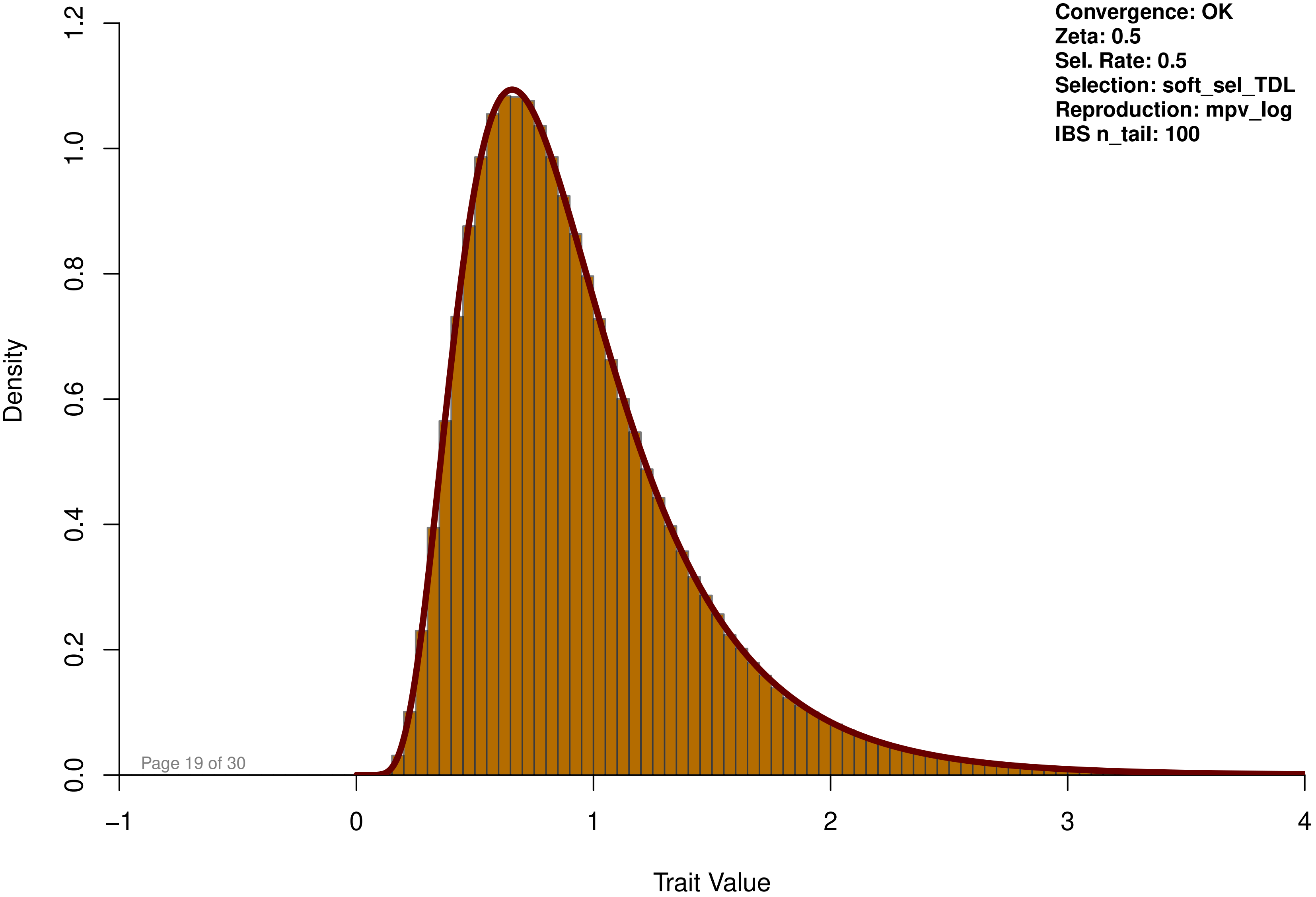

Convergence: OK
Zeta: 0.5
Sel. Rate: 0.5
Selection: soft_sel_TDL
Reproduction: mpv_log
IBS n_tail: 100
Density
0.0
0.2
0.4
0.6
0.8
1.0
1.2
−1
0
1
2
3
4
Trait Value

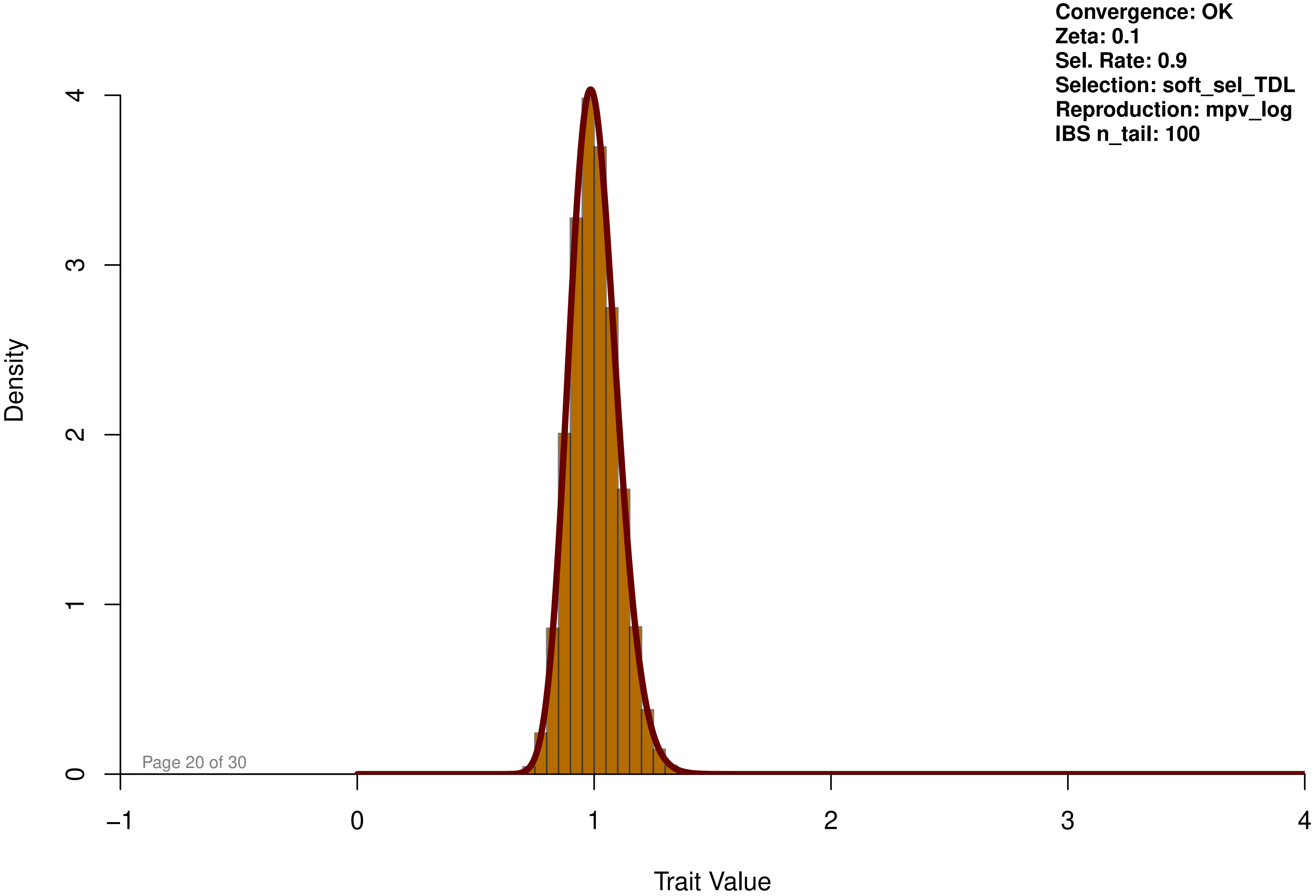

Convergence: OK
Zeta: 0.1
Sel. Rate: 0.9
Selection: soft_sel_TDL
Reproduction: mpv_log
IBS n_tail: 100
Density
0
1
2
3
4
−1
0
1
2
3
4
Trait Value

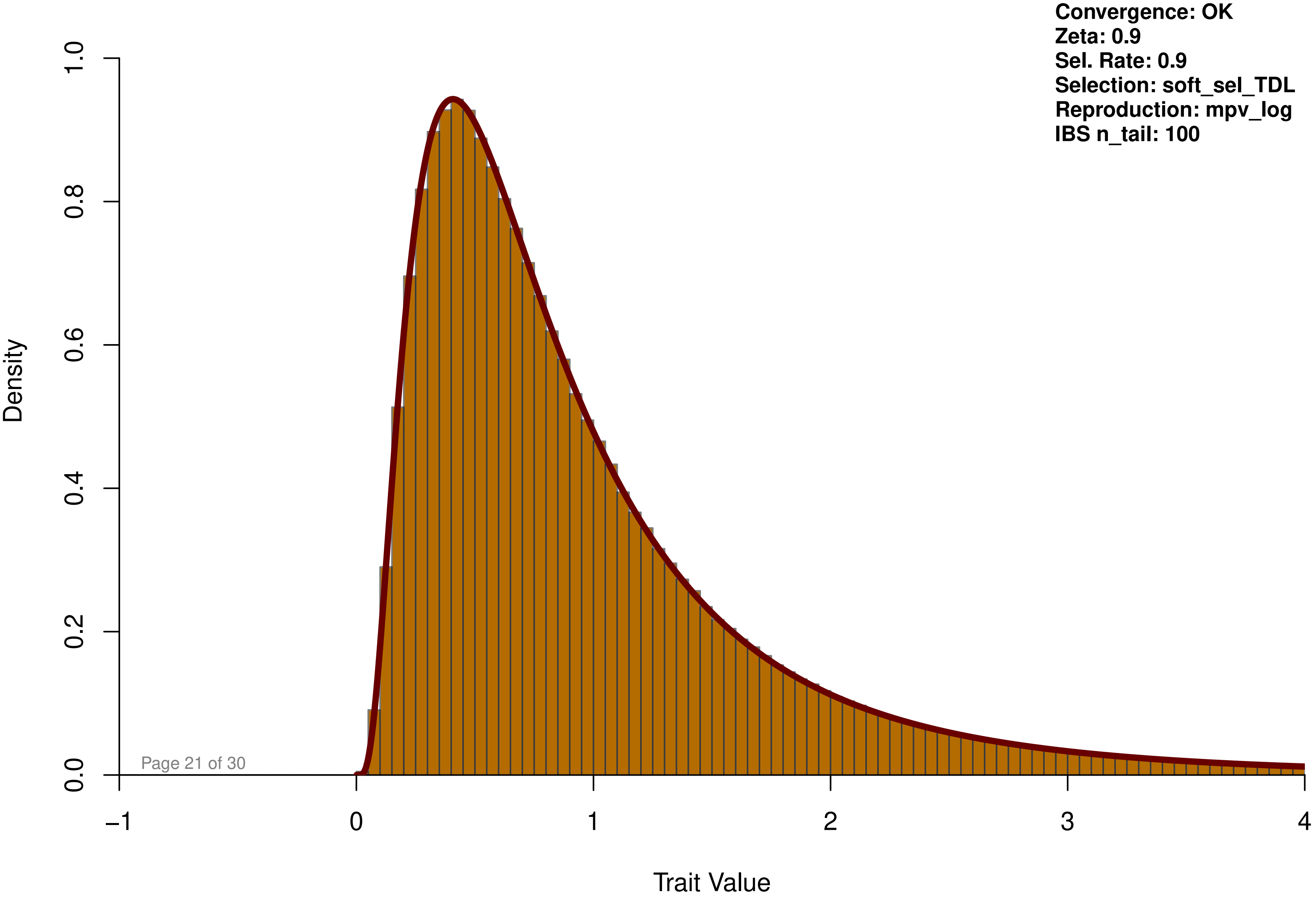

Convergence: OK
Zeta: 0.9
Sel. Rate: 0.9
Selection: soft_sel_TDL
Reproduction: mpv_log
IBS n_tail: 100
Density
0.0
0.2
0.4
0.6
0.8
1.0
−1
0
1
2
3
4
Trait Value
Page 21 of 30

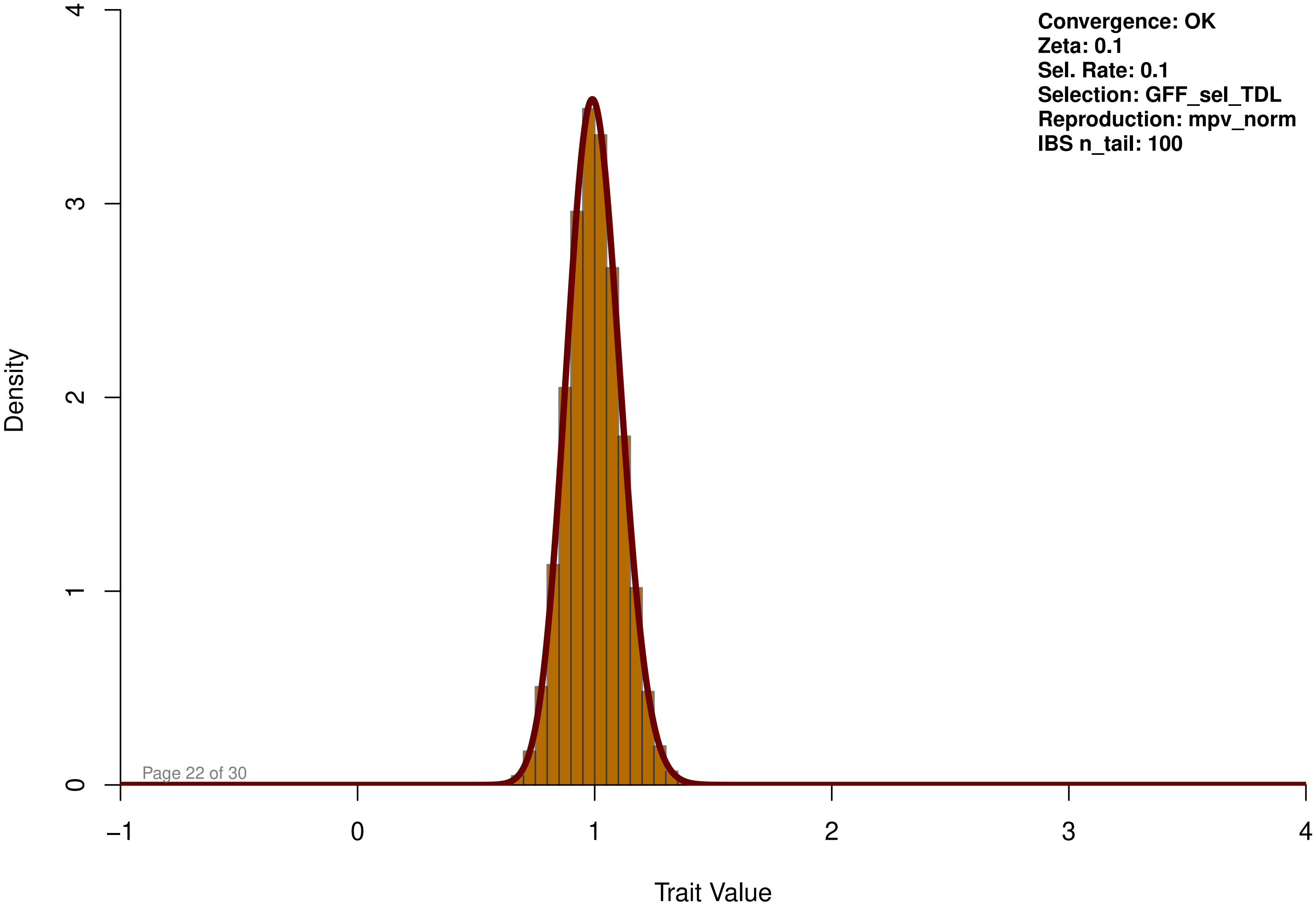

Convergence: OK
Zeta: 0.1
Sel. Rate: 0.1
Selection: GFF_sel_TDL
Reproduction: mpv_norm
IBS n_tail: 100
Density
0
1
2
3
4
−1
0
1
2
3
4
Trait Value

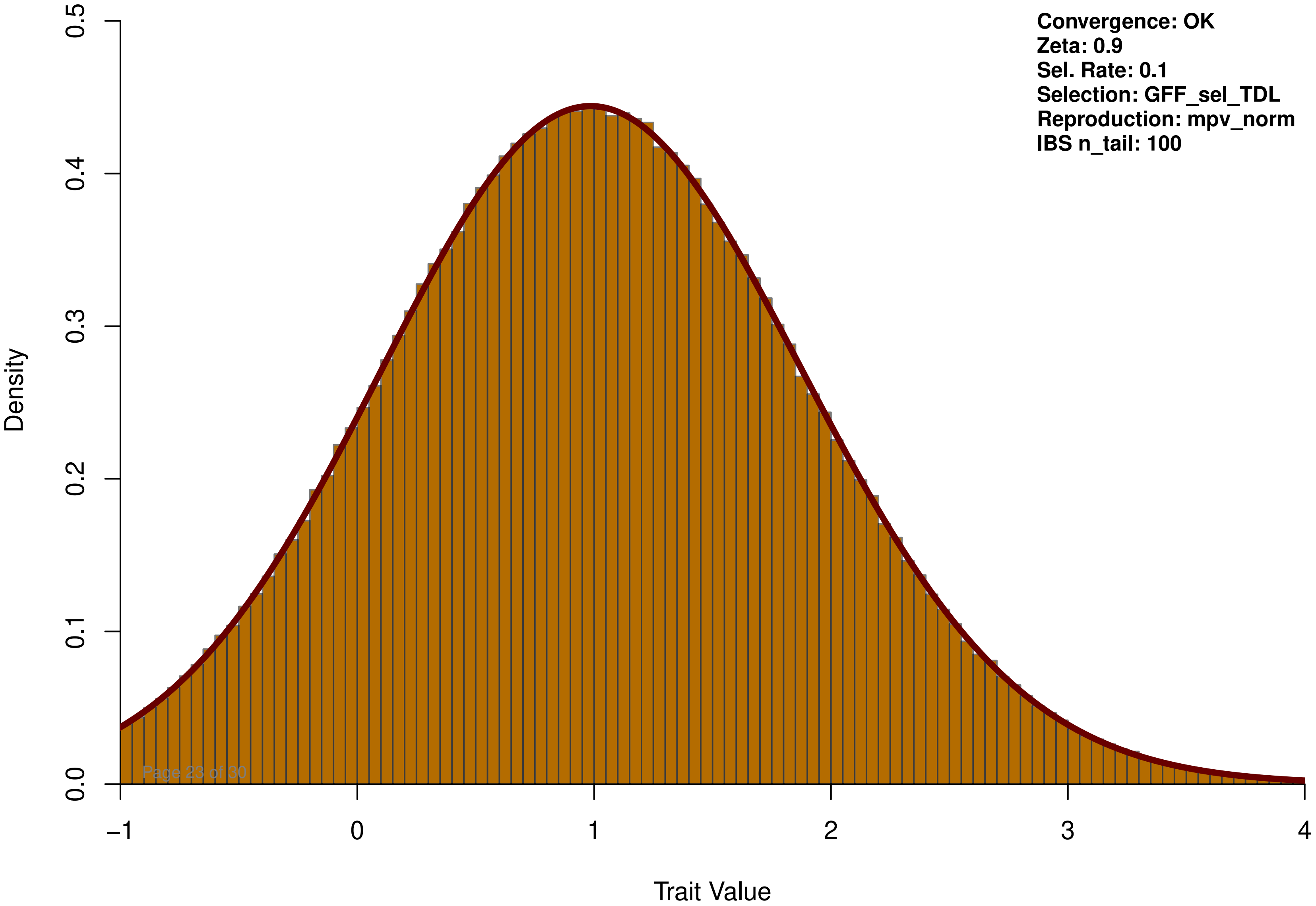

Convergence: OK
Zeta: 0.9
Sel. Rate: 0.1
Selection: GFF_sel_TDL
Reproduction: mpv_norm
IBS n_tail: 100
Density
0.0
0.1
0.2
0.3
0.4
0.5
−1
0
1
2
3
4
Trait Value

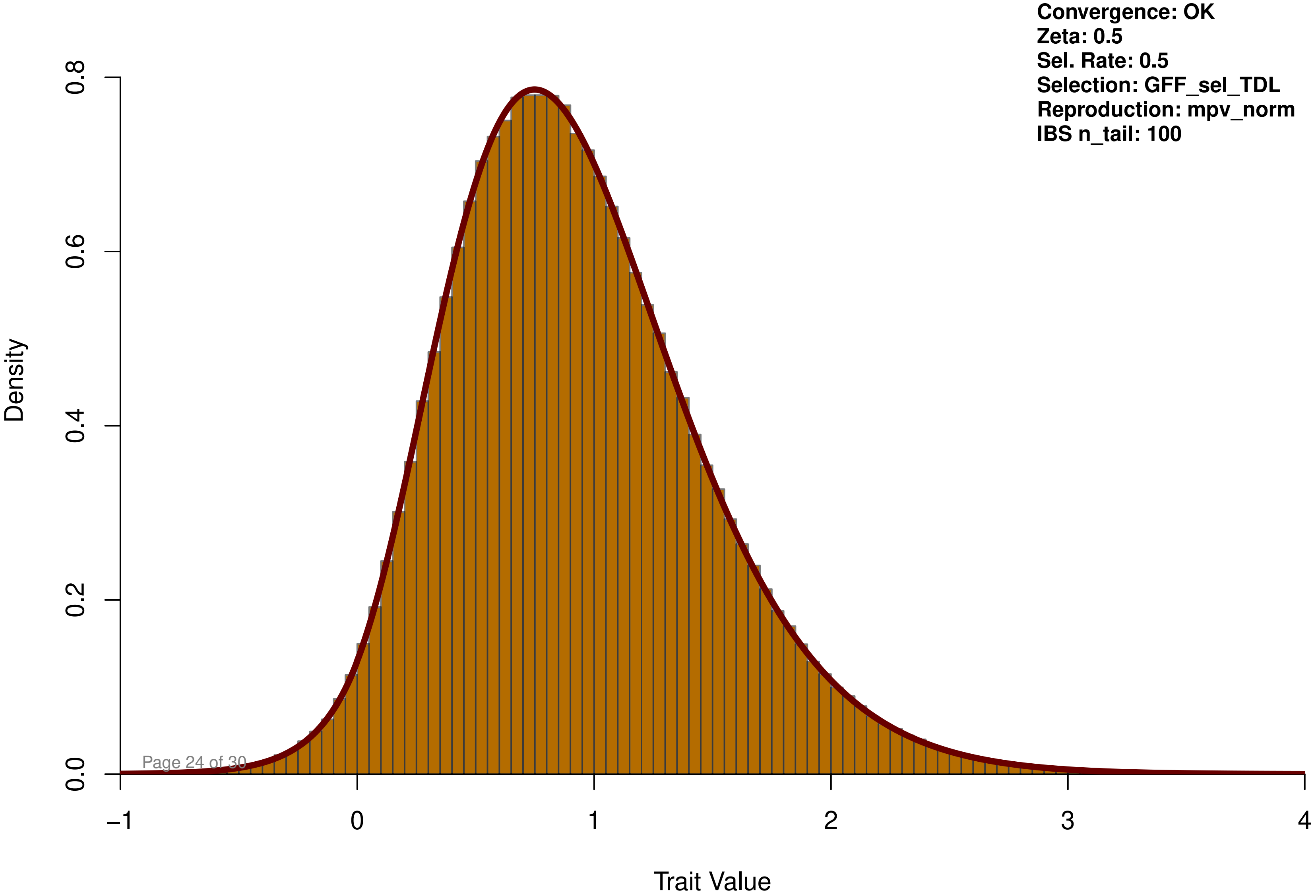

Convergence: OK
Zeta: 0.5
Sel. Rate: 0.5
Selection: GFF_sel_TDL
Reproduction: mpv_norm
IBS n_tail: 100
Density
0.0
0.2
0.4
0.6
0.8
−1
0
1
2
3
4
Trait Value

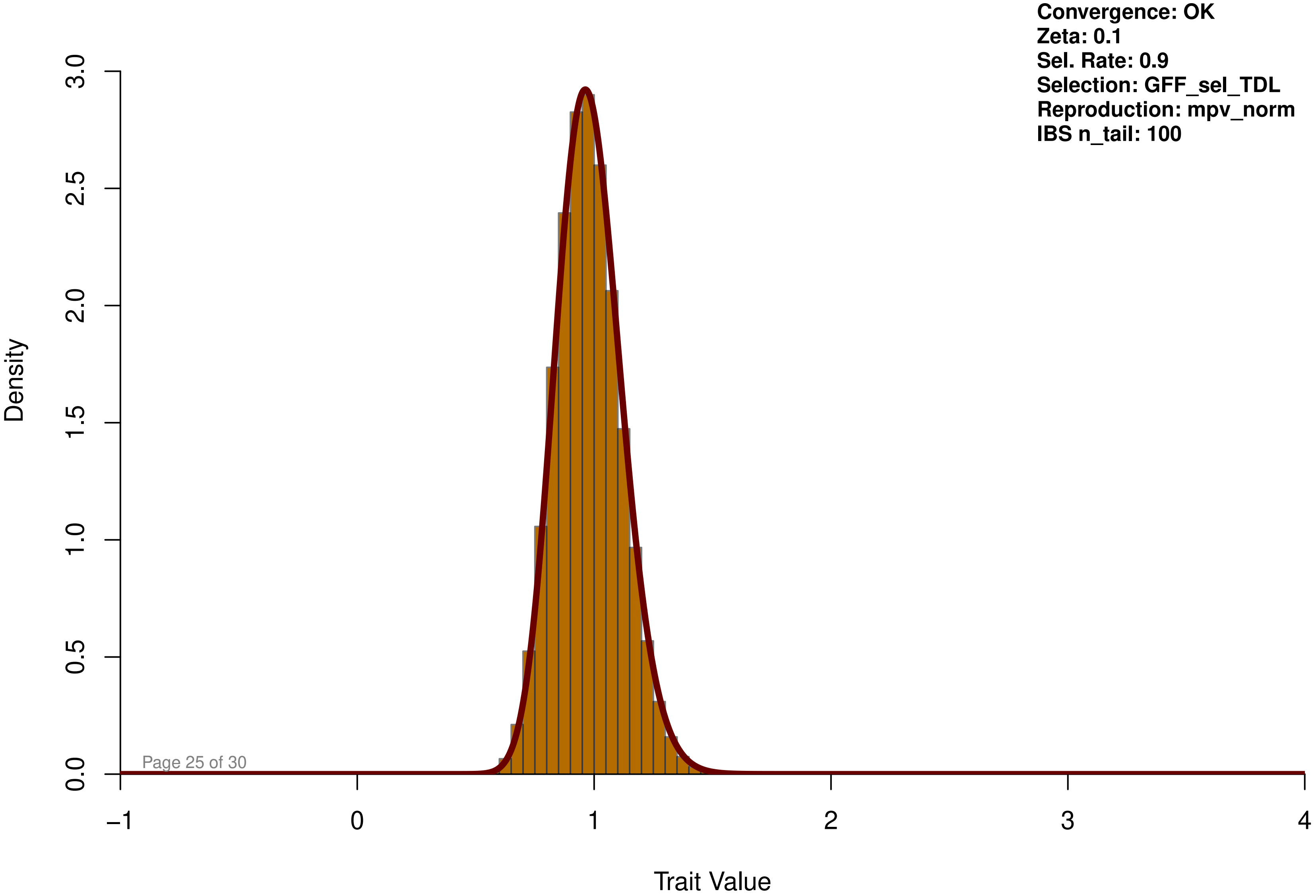

Convergence: OK
Zeta: 0.1
Sel. Rate: 0.9
Selection: GFF_sel_TDL
Reproduction: mpv_norm
IBS n_tail: 100
Density
3.0
2.5
2.0
1.5
1.0
0.5
0.0
−1
0
1
2
3
4
Trait Value

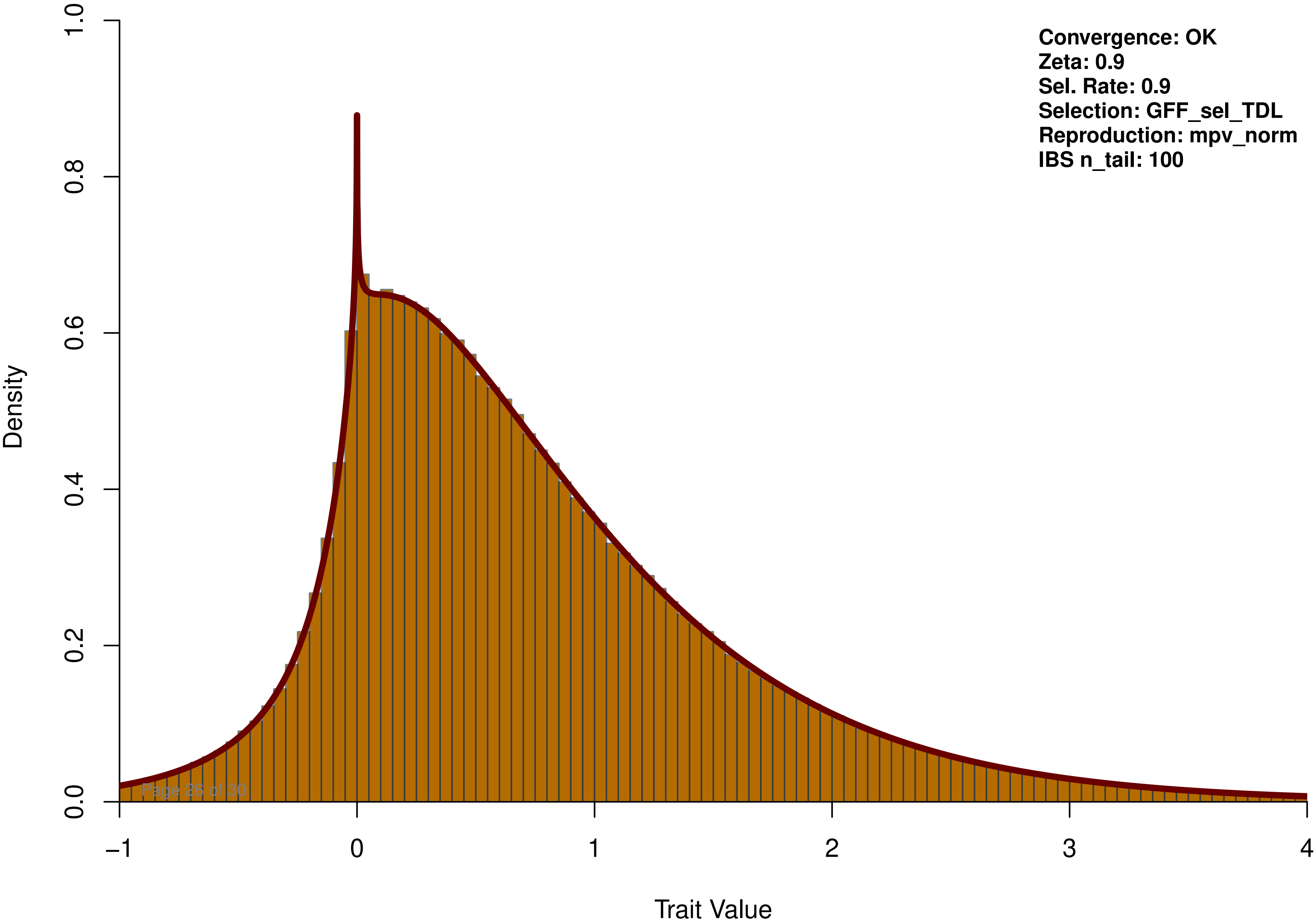

Density
1.0
0.8
0.6
0.4
0.2
0.0
Convergence: OK
Zeta: 0.9
Sel. Rate: 0.9
Selection: GFF_sel_TDL
Reproduction: mpv_norm
IBS n_tail: 100
−1
0
1
2
3
4
Trait Value

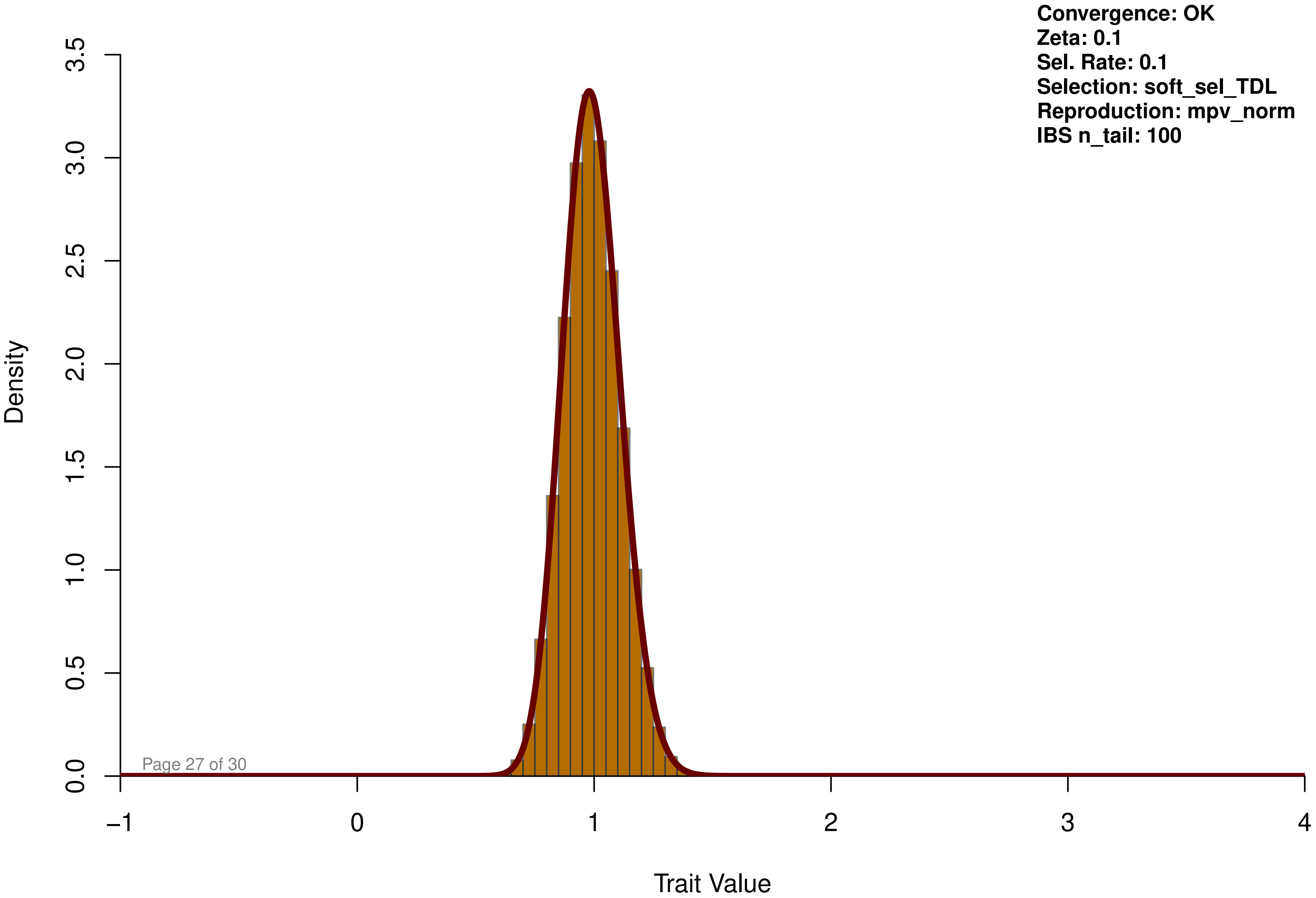

Convergence: OK
Zeta: 0.1
Sel. Rate: 0.1
Selection: soft_sel_TDL
Reproduction: mpv_norm
IBS n_tail: 100
Density
0.0
0.5
1.0
1.5
2.0
2.5
3.0
3.5
−1
0
1
2
3
4
Trait Value

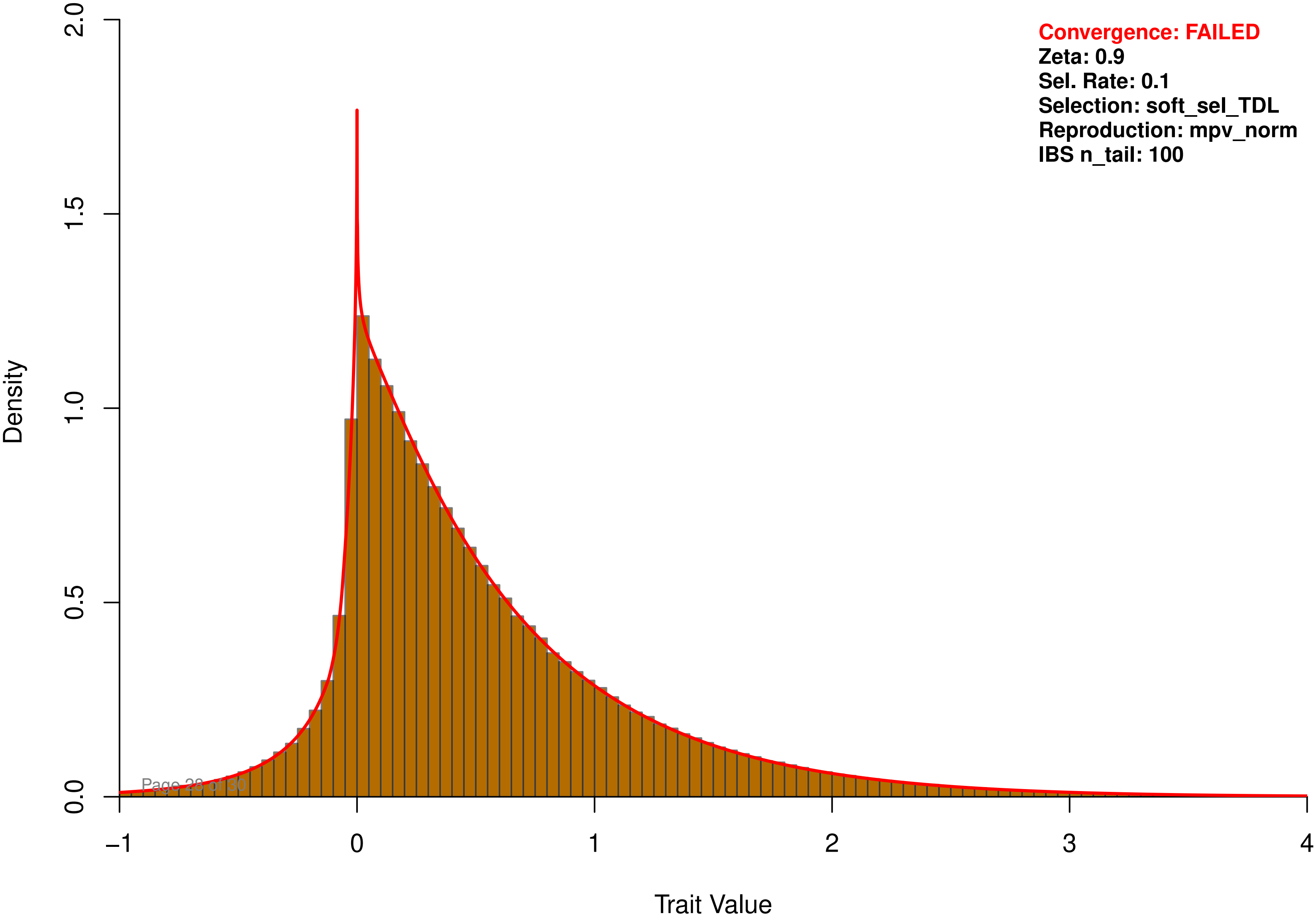

Convergence: FAILED
Zeta: 0.9
Sel. Rate: 0.1
Selection: soft_sel_TDL
Reproduction: mpv_norm
IBS n_tail: 100
Density
0.0
0.5
1.0
1.5
2.0
−1
0
1
2
3
4
Trait Value

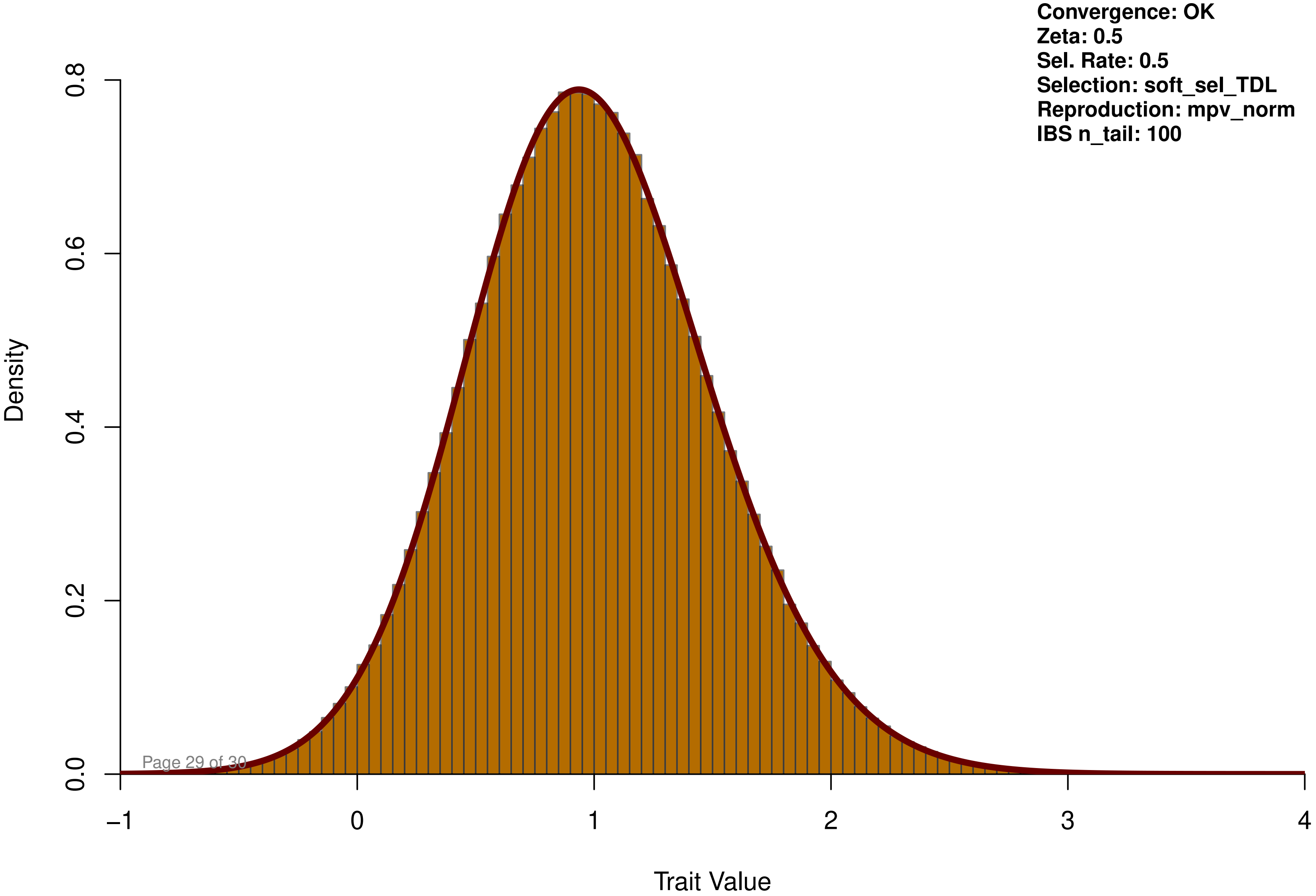

Convergence: OK
Zeta: 0.5
Sel. Rate: 0.5
Selection: soft_sel_TDL
Reproduction: mpv_norm
IBS n_tail: 100
Density
0.0
0.2
0.4
0.6
0.8
−1
0
1
2
3
4
Trait Value

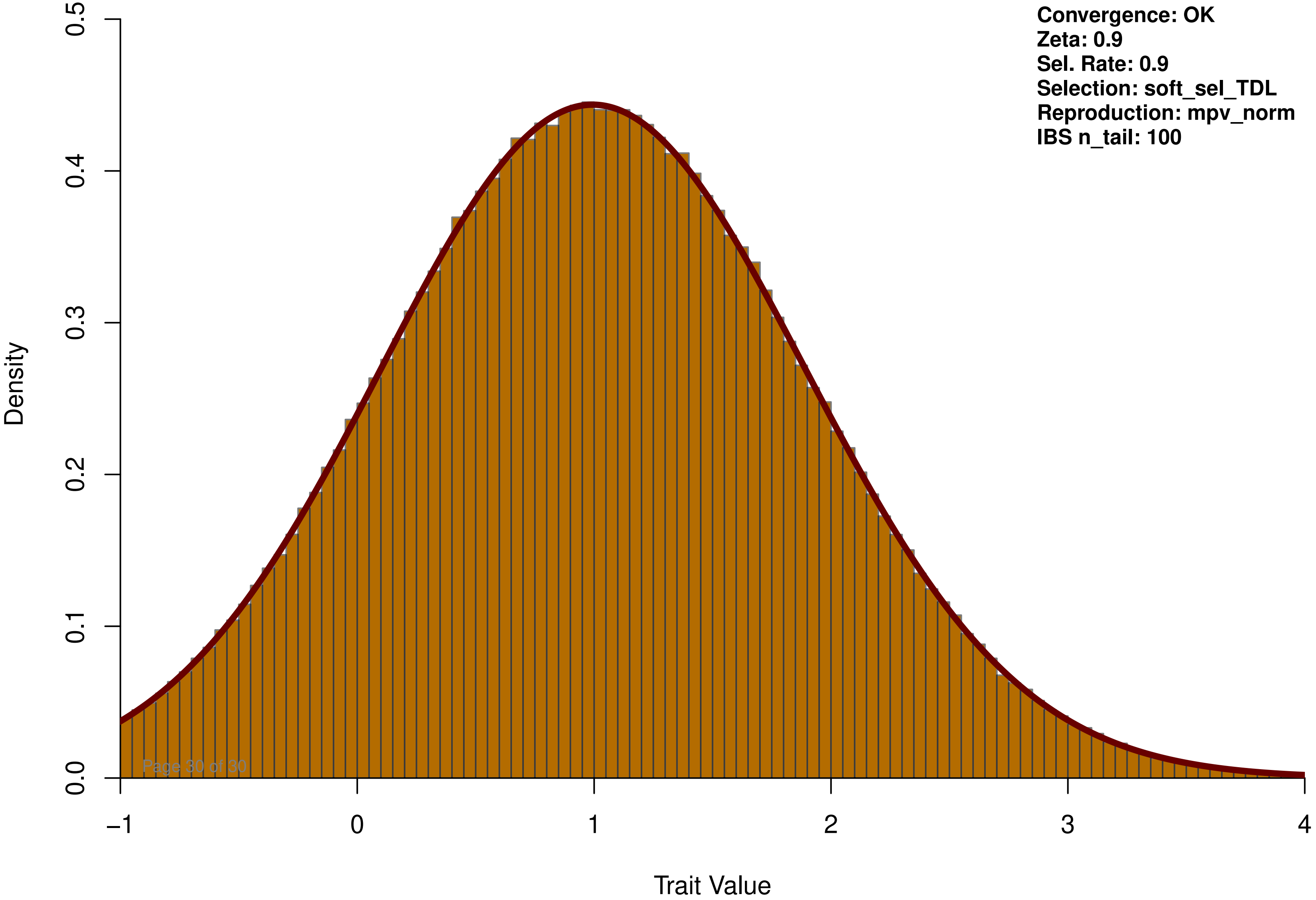

Convergence: OK
Zeta: 0.9
Sel. Rate: 0.9
Selection: soft_sel_TDL
Reproduction: mpv_norm
IBS n_tail: 100
Density
0.0
0.1
0.2
0.3
0.4
0.5
−1
0
1
2
3
4
Trait Value
